# ProteomeFlow: Interactive Visual Analysis of Multi-factor Proteomics Data

**DOI:** 10.64898/2026.12.17.771069

**Authors:** Yujia Zhang, Luís M A R Carvalho, J. Mark Skehel

## Abstract

In recent years, the proteomics field has experienced significant technical innovations, with modern instruments providing record numbers of protein identifications and a concomitant decrease in the chromatography gradient lengths needed to achieve them. This has shifted the bottleneck in the proteomics pipeline from data generation to data search and downstream processing. Here, we present ProteomeFlow, a free, open-source, local desktop application for visual exploration and analysis of post-search proteomics data, supporting most types of experimental settings used in modern proteomics. The software includes a node-tree-based pipeline editor, accessible and interactive data loading capabilities, a robust statistics toolset, and a diverse array of visualization options for data quality control and result visualization, all encompassed in a modern dynamic interface with a multitude of customization options. ProteomeFlow provides a low barrier of entry into proteomics data processing for non-proteomics experts, while simultaneously being able to handle complex, multi-layered datasets generated by experienced users, with the end goal of facilitating the sharing of biological findings from proteomics data with the wider scientific community in a more accessible and reproducible manner.

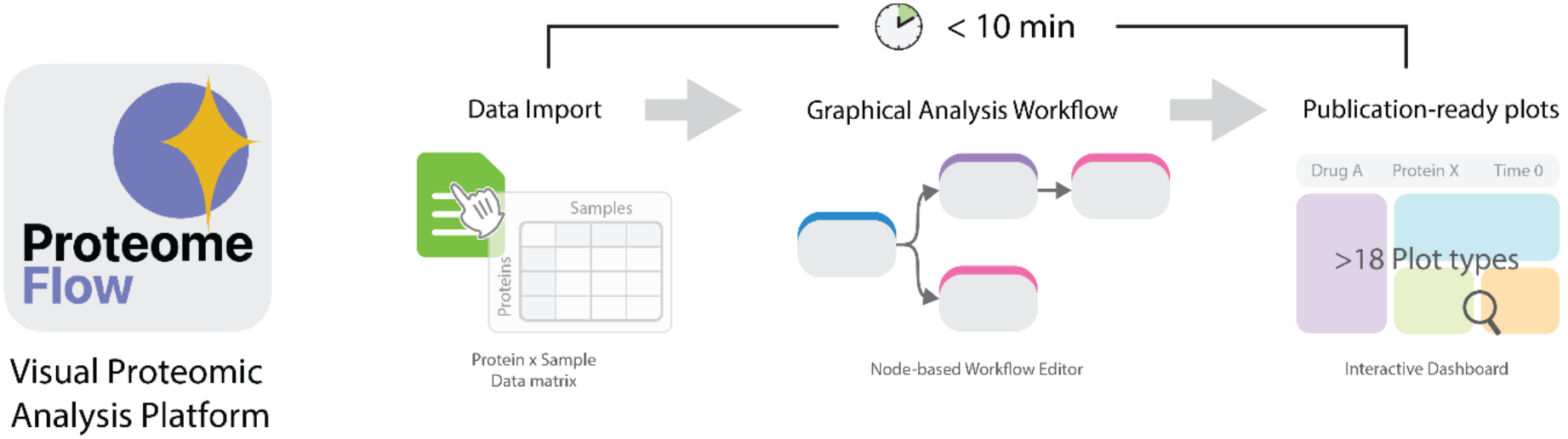

## Introduction

High-throughput proteomics is an increasingly important component of phenotypic drug discovery pipelines, systematic investigations of cellular mechanisms, biomarker discovery and analysis of clinical samples. The evolution of the proteomics field has led to increasingly complex datasets being generated at an equally growing pace, with modern mass spectrometers being capable of detecting over 10k proteins per proteomics run with short chromatography gradients of 20 min or less.^1–3^ For many labs, the bottleneck is no longer how many samples can be run, but rather data storage and processing times. Modern proteomics also encompasses a variety of specialized techniques, such as thermal proteome profiling (TPP),^4–6^ proteome integral solubility assessment (PISA),^7,8^ and dose-response studies,^9,10^ which increase experimental complexity by adding study factors like time, dosage and temperature. Processing these complex multi-factored datasets often requires specific software and specialized bioinformatic knowledge.

Post-search data processing can take many forms, depending on the experiment, available software and researcher skill. One common pipeline is using software like Perseus, which offers all the necessary downstream capabilities for filtering, normalization, imputation, statistical tests and visualization of the data.^11^ Alternatively, some researchers create their own scripts in python and R, which also allow greater customization of visualizations using packages like ggplot and matplotlib.^12,13^ Some popular proteomics software have also started developing and natively including their own downstream data processing and visualization tools, including FragPipe^14^ and more recently DIA-NN.^15^ While AI-assisted coding has lowered the barrier of entry to scripted analysis, appropriate selection of statistical methods and sensible choice of visualisation options remain challenging for non-experts.

The proteomics community has traditionally excelled in creating software solutions for these complex proteomics datasets and many outstanding tools are freely available in online repositories.^15–22^ Despite this, no existing data processing tool will ever answer all proteomics questions, adapt to all skill levels or fit all data types. The use of some tools may immediately fail during the data loading process, as unintuitive changes to data structure may be required to fit in with specific software formats, or additional experimental structure files needed to properly group conditions and set up comparisons. We’ve also often found that outputs are commonly not sufficiently customizable, and plots can be unappealing and not immediately suitable for publication, requiring the use of additional alternative software. In addition to this, while most software packages are accessible to proteomics experts, sharing pipelines and analysis results with non-expert collaborators can be difficult.

To address some of these challenges, we developed ProteomeFlow, a custom-built proteomics downstream data processing and visualization platform (Figure 1). Inspired by Blender’s geometry nodes,^23^ ProteomeFlow builds proteomic analyses as node-based workflows and produces inter-connected publication-quality plots in an interactive dashboard. ProteomeFlow was developed on five main principles: (1) analysis of multi-condition experiments, including dose- and time-response studies; (2) interactive data loading with none or minimal adjustment to search software outputs; (3) high quality, fully customizable, inter-connected plots that can be directly copied to documents, slides and manuscripts for scientific communication; and (4) creation of portable project files that can be easily shared and reproduced by another user on any operating system.

**Figure 1.**
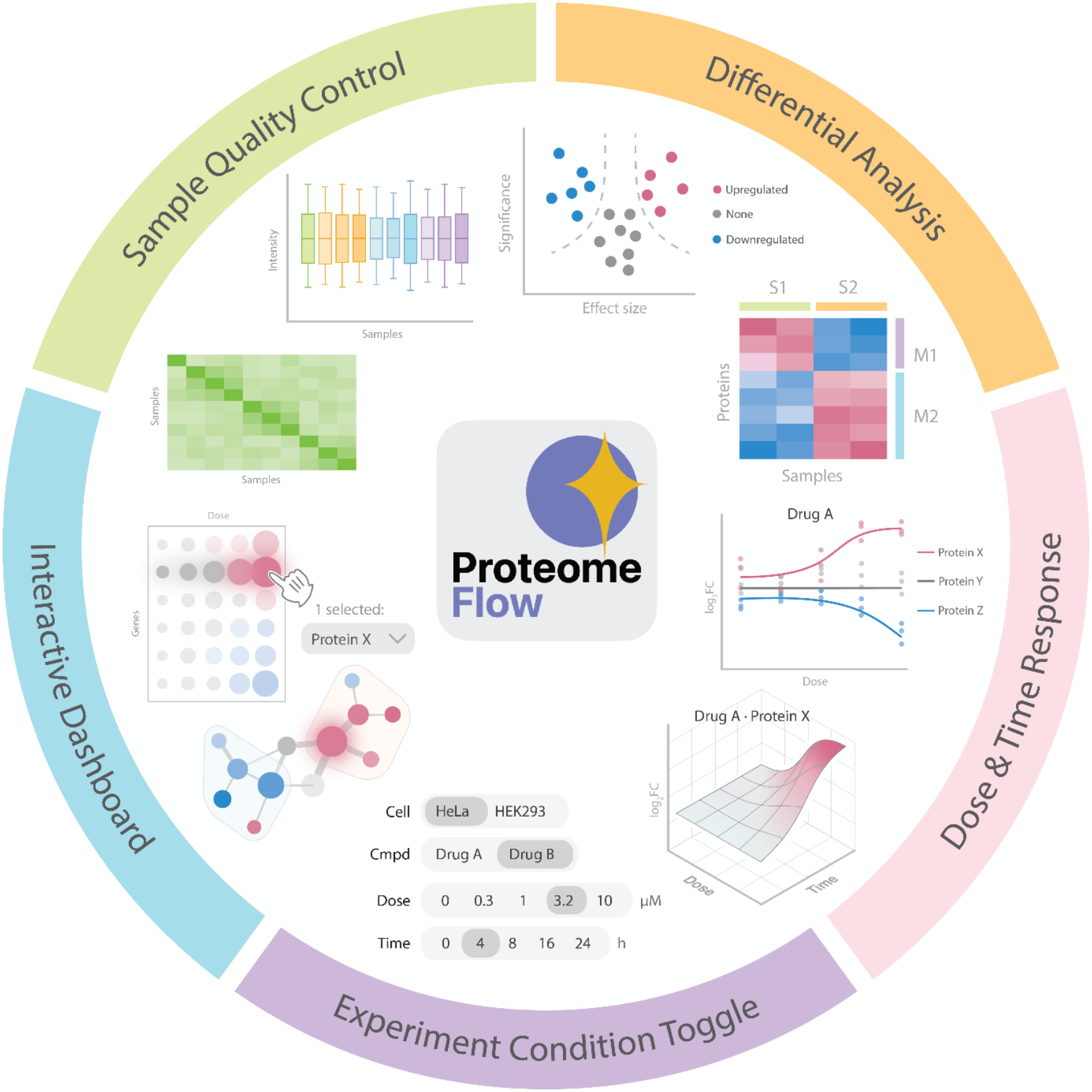
Overview of ProteomeFlow v1.0 features.

## Software Overview

### Adaptive Condition Mapping

Most analysis pipelines require explicit declaration of experimental conditions to properly define replicate mapping, as well as conditions like dose and time points. While sample names frequently encode this information, naming conventions and choice of delimiters often vary between users and no single regex pattern can be used as a catch-all solution for condition mapping. Most software require a separate experimental design file, which can become a significant barrier of entry for inexperienced users, as data formats are often strict.

ProteomeFlow incorporates an interactive data import tool that enables quick and systematic condition mapping to values encoded within sample names. The process involves switching on the conditions present in the data (cell line, drug treatment, replicate) and selecting the segment of the sample name that encodes it. This action will automatically propagate the assignment of that condition across all samples (Figure S1 – 1). If conditions have not been encoded in the sample names, or in the case of large, varied datasets where naming structure may change significantly across the cohort, a sample sheet can be loaded instead. Samples can be renamed within the same interface. Exports from DIA-NN, Spectronaut and MaxQuant load directly without reformatting.

Enrichment analysis is a common end point in proteomics studies. ProteomeFlow allows the user to select any combination of annotations from several common bioinformatic databases (Table S1) during data import (Figure S2). These annotations are added to the data and can then be used for over-representation analysis (ORA) and gene set enrichment analysis (GSEA).

### Graphical Workflow Editor

Downstream processing in proteomics involves many configurable settings that depend on the experimental setting, including data filtering parameters, normalisation and imputation. Traditional tools offer varying degrees of control over these variables, but multiple rounds of experimentation may be required for each dataset and project. Construction of these processing workflows can be tedious and regressive, as most analysis pipelines are linear with results generated independently.

ProteomeFlow addresses these issues by incorporating an intuitive, node-based editor for proteomic analysis workflows in a visually engaging and user-friendly interface. Each step in the pipeline is represented by a node, which can be independently configured and interconnected to other nodes to create a larger processing workflow (Figure 2).

**Figure 2.**
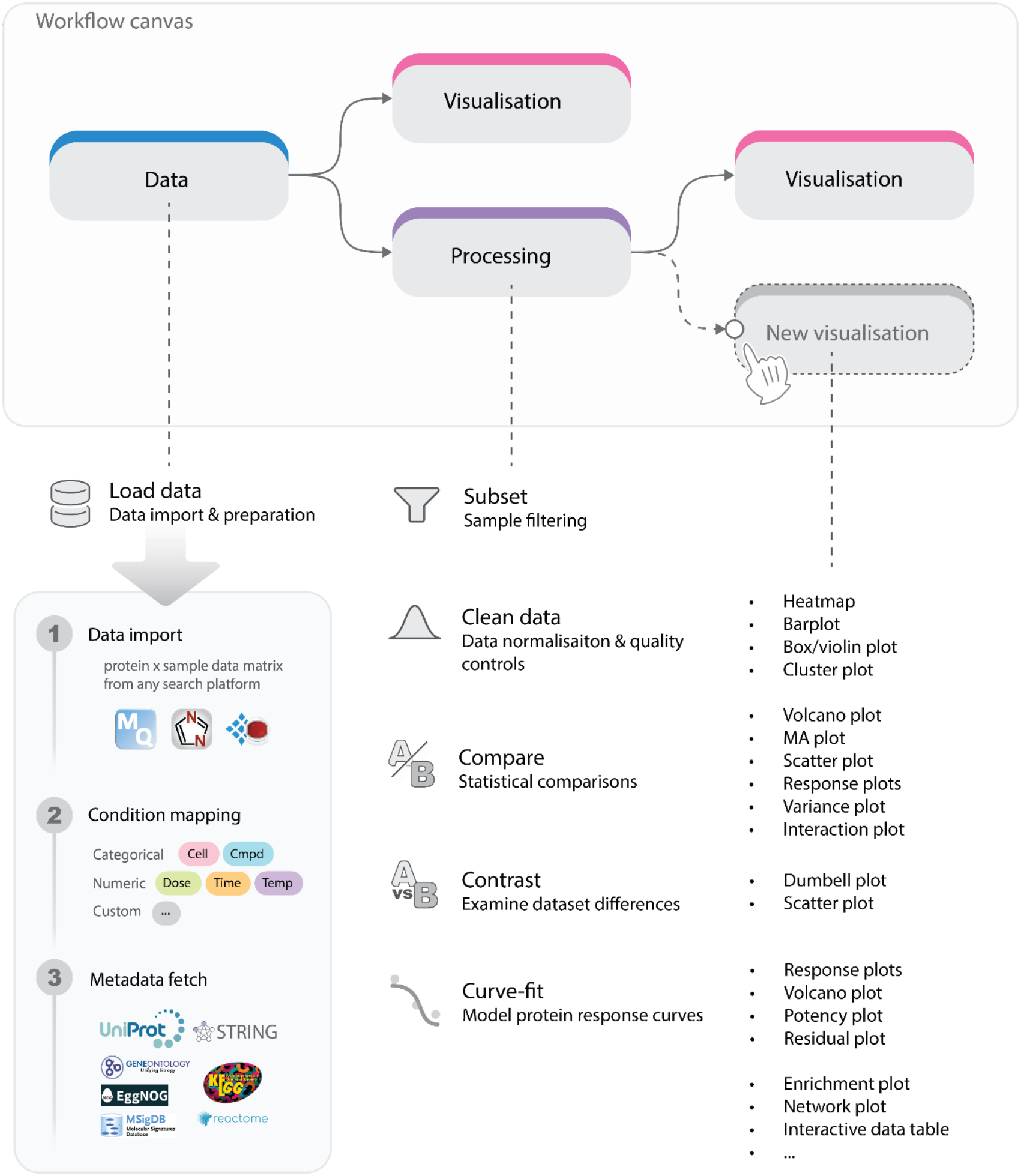
Node-based workflow editor in ProteomeFlow. Each node performs a specific type of processing, analysis or visualisation. Load Data node imports the data matrix file provided by the user and includes an interactive interface for condition mapping and direct protein annotation from a range of bioinformatic databases. Several processing nodes are currently supported, including Subset, Clean Data, Compare, Contrast and Curve-fit, covering most of the protein group level post-analysis workflow needs. Visualisation nodes provide a collection of common plots based on the results from upstream processing nodes.

Each node can represent one of three analysis steps: (1) data loading, (2) processing and (3) visualization. In the node-based editor, each node contains underlying settings and configuration menus which are revealed upon selection (Figure S3 and Table S2). As an example, a “Load Data” node will give access to an interactive data upload wizard that requires no modification of search output data, while a “Visualization” node can include the settings to define your volcano plot significance thresholds.

Connecting nodes together passes the output of one node to the next. ProteomeFlow is not limited to linear pipelines, allowing the construction of highly branched, multi-staged workflows which enable simultaneous exploration of different processing settings in parallel (Figure S4), like the impact of imputation or different normalization strategies in a dataset. To help manage complex workflows, the software includes several quality-of-life features allowing grouping of nodes, node-tree labelling and automatic workspace layout tidying. Depending on the complexity of the experimental setting, the full analysis can be done in under ten minutes.

A simplified node tree for a “treated versus control” LFQ experiment would involve a “Load Data” node to read and parse the data matrix, a “Clean Data” node to perform standard tasks like log transformation and removal of proteins with too many missing values, a “Comparison” node to define the conditions to compare and “visualization” nodes to produce plots for QC metrics and for comparison results like the volcano plots.

An alternative to the node-based pipeline builder is provided as a more traditional form-filling-pipeline. The two editor modes are instantly interchangeable, as they are mere visual representations of the same data processing logic (Figure S5).

### Statistics Engine for Multi-dimensional Data

ProteomeFlow includes statistical tools like two-sample tests, ANOVA and curve fitting methods to meet the demand of different experimental settings. Setting up a comparison only requires a “compare” node, the two conditions to compare, and the statistical parameters to apply.

In complex experimental settings where additional conditions are tested, ProteomeFlow uses these conditions as context when producing the statistical output and visualizations (Figure S6). As an example, if comparing compound treatment in two cell lines, where different timepoints were tested, ProteomeFlow will automatically set the comparisons at each time point. This system is scalable for multi-condition testing such as two-way ANOVA and fully controlled by the user.

Chemoproteomics experiments frequently test compounds in multiple dose experiments rather than a reference dose. Dose-response profiles may discriminate treatment-specific effects from background hits, but the increased number of samples required per treatment leads to experiments with fewer or no replicate samples. In such experimental settings, it is not possible to perform the classic pair-wise t-tests to discover differentially expressed proteins. ProteomeFlow includes a curve fitting node, with statistics following CurveCurator^17^. Dose-response curves are fitted for each protein and tested against a null hypothesis where the response remains constant across doses, as opposed to comparing protein expression levels at each dose point individually. Expanding on this concept, ProteomeFlow also includes a solution for higher-dimensional data containing, for example, both dose and time series. This is achieved by enabling 3D surface-fitting beyond just curve-fitting. A surface equation is constructed from response curves in both dimensions and the data is surface-fitted and compared against a flat surface to determine the significance of the response. The additional dimension is expected to reduce the effects of random variations on curve-fitting in either dimension alone.

### Interactive Result Dashboard

Proteomics data plots are often individual perspectives on a subset of a much larger inter-connected dataset. These can provide both proteome-wide information, like a volcano plot, or protein-specific information, like a bar-graph showing a protein’s intensity across multiple samples. ProteomeFlow includes 22 plot types, which adapt dynamically to user input, bridging the connection between different data levels (Table S3). Hovering over a protein in a volcano plot will highlight the same protein in the dose response plot, protein interaction network and enrichment plot simultaneously. A graph showing the abundance of this specific protein across the sample set will also be highlighted in the QC workspace. Selecting a protein cluster in the interaction network or an enrichment term in the enrichment analysis plot will highlight all proteins belonging to those subgroups across all visualizations.

Protein selections can be saved as gene groups. These groups can also be created by typing gene names, from known functional annotations and from data clusters. Multiple user-defined protein groups can be created and saved for interactive highlighting across the workspace with different appearance per group.

The data dashboard is fully customisable, with the ability to resize and rearrange each plot independently. For analysis with different context conditions, an intuitive built-in condition switch tab above the dashboard allows instant switching between different condition sets, with real-time update of the underlying plots.

Each plot can also be individually customized, including element sizes, colours, opacity, outlines, error bars, among others. Default themes that apply dynamic customization features based on experiment conditions are provided, with the option to create user-defined themes, which are remembered between ProteomeFlow sessions. ProteomeFlow visualizations can be exported in different high-quality formats or directly pasted from the workspace into documents and presentation slides.

### Result dissemination

ProteomeFlow aims to make workspaces and results easily sharable between collaborators. The analysis workflow and results dashboard can be saved as an “.proteomeflow” file. Researchers can share these files with their peers along with the source data, streamlining recreation of the entire workspace.

### Application examples

We used ProteomeFlow to analyse three datasets from peer-reviewed publications. All figures in the section below are direct outputs of ProteomeFlow with minimal adjustments like data labels and legends.

### Characterising Proteomic Profiles of PROTAC Degraders

The work of Klink and coworkers^24^ on Deubiquitinase USP7-targeting PROTACs can be used to highlight ProteomeFlow’s context-aware comparisons and the dynamic plot highlighting. The dataset was loaded into the software and after data clean-up, “compound” was set as the active compared condition. As this dataset also includes different incubation times, ProteomeFlow pairs each treatment with its control at the same time point with no additional setup. The volcano plots highlighted how treatment with NK266 reduced USP7 in a time-dependent manner (Fig. 4 – A). Selecting USP7 in the volcano plots highlighted the time-dependent response for this compound across the wider dataset (Fig. 4 – B). Alternatively, if a specific protein’s dose-response is selected, it will be highlighted in the volcano plots. Contrast plots compare the effects of both compounds, with USP7 decreasing with NK266, but not with NK192 (Fig. 4 – C, E, F). The dose-response effects can additionally be visualized in a bubble plot (Fig. 4 – D). The STRING network plot highlighted relevant PPIs (Fig. 4 – G) and enrichment plots show annotation categories overrepresented in significant proteins (Fig. 4 – H). These plots are also dynamically interconnected across the workspace and choosing a specific PPI or annotation will highlight its corresponding proteins in the other plots.

**Figure 3.**
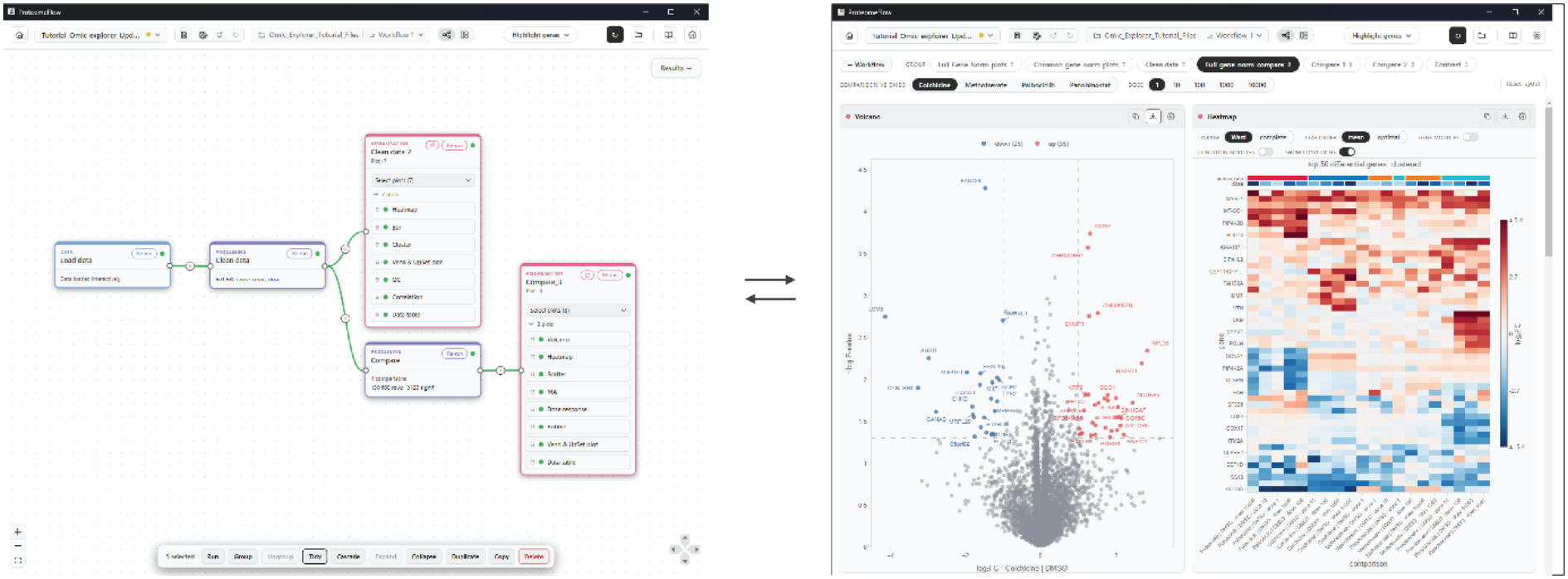
Workflow canvas (left) and results dashboard (right) host the node tree pipeline and the corresponding plots/tables, respectively. Changes to the node-tree pipeline are reflected in the generated plots after reprocessing the workflow.

**Figure 4.**
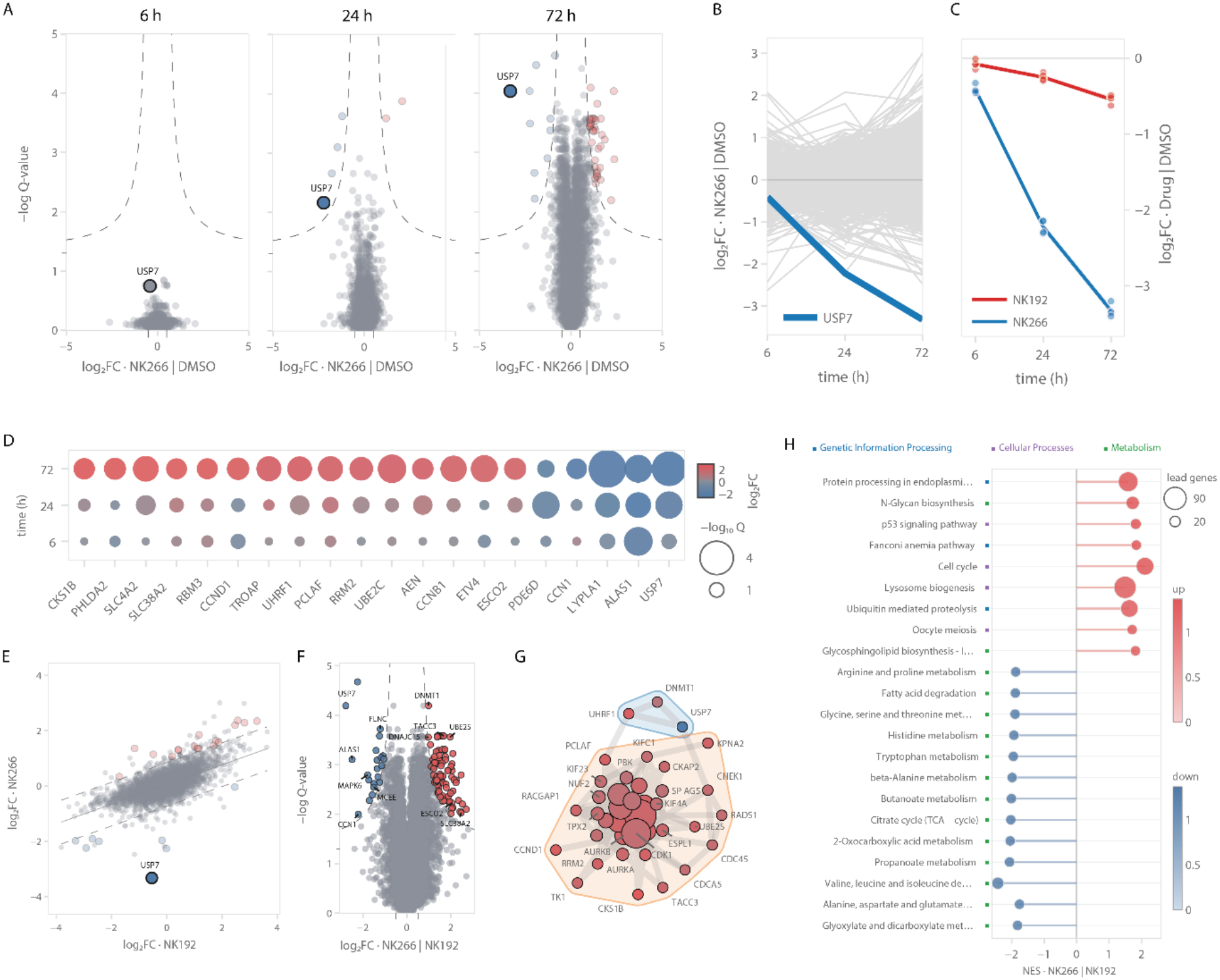
Analysis of USP7 degrader proteomic data in ProteomeFlow, source PRIDE: PXD063917 and PXD063920. A) Volcano plots of NK266/DMSO treatment at 3 timepoints, 6 h, 24 h, 72 h. B) Time-dependent changes in log_2_FC of USP7/DMSO (blue) compared with the proteome (grey). C) USP7 log_2_FC changes under NK266 (blue) and NK192 (red) over the 72 h window. D) Bubble plot of top 20 differential genes coloured by log_2_FC (NK266/NK192) sized by -log_10_q-value (Benjamini-Hochberg). E) Scatter plot (contrast) of NK266/NK192 log_2_FC with DMSO as the control. F) Volcano plot (contrast) of log_2_FC of NK266/NK192 at 72 h. Hyperbolic significance boundaries of all volcano plots were drawn with the thresholds of absolute log_2_FC ≥ 0.5, Q-value ≤ 0.05 (Benjamini-Hochberg) and b factor of 1. G) STRING network of selected proteins with interaction score > 0.9 and maximum 40 proteins. H) GSEA enrichment dot plot of KEGG pathways, sized by number of leading genes and coloured by the effect direction.

### Assessing selectivity of kinase inhibitors

Klaeger et. al. used kinobeads to perform non-specific pulldown of kinases in cell lysates and assess the target landscape of 243 kinase inhibitors.^10^ We used ProteomeFlow to visualize the effects of dasatinib, afatinib and gefitinib in a dose-series by using a curve fit node. A heatmap (log_2_FC of dose effect) immediately highlighted significant differences between the compounds and suggested a large effect for a small group of proteins specific to dasatinib treatment (Figure 5A). Potency plots and volcano plots of dasatinib and afatinib exhibited markedly distinct target profiles (Figure 5B). We created a gene group by selecting the top 5 dasatinib-specific downregulated targets in the volcano plot. These were dynamically highlighted in the afatinib volcano plot, revealing non-significant abundant changes for that compound (Figure 5B). The dose-response curves for the selected gene group were plotted from the curve fit node output. We observed a marked dose-response effect for dasatinib, while the abundances of the same group of proteins showed no dependence on treatment dose for afatinib, as expected (Figure 5C).

**Figure 5.**
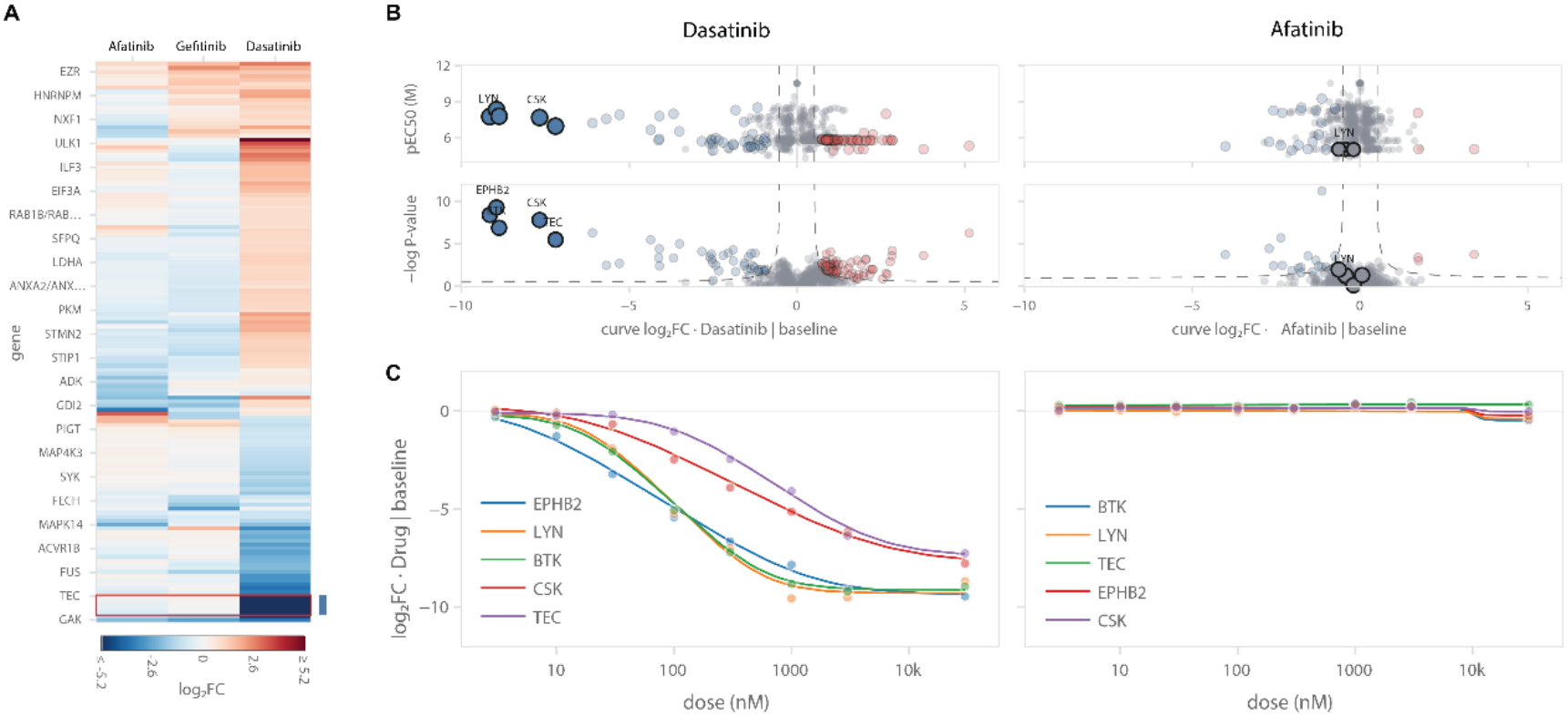
Analysis of kinobeads enrichment proteomic data in ProteomeFlow, source PRIDE: PXD005336. Data for Afatinib, Gefitinib and Dasatinib with 8 doses and 1 replicate was downloaded from PRIDE. A) Heatmap of log_2_FC from the minimum to the maximum of the fitted curves across the proteome. Low log_2_FC indicates drug binding. Dasatinib showed strong binding to at least 5 targets not bound by Afatinib and Gefitinib (boxed in red). B) Potency plots (top) and volcano plots (bottom) of fitted dose-response curves for Dasatinib (left) and Afatinib (right). Curve fitting p-values were obtained from recalibrated F-tests against the null response, and the significance boundaries were determined by CurveCurator relevance score with target FDR ≤ 0.2. C) Fitted binding curves of the 5 proteins as indicated in A) for Dasatinib (left) and Afatinib (right).and a 4-parameter logistic model was fitted to every protein following the CurveCurator method, which is integrated in ProteomeFlow.

### Capturing drug responses with dose- and time-resolved proteomics

ProteomeFlow incorporates plots specific to multidimensional data. We demonstrate this using the work of Zecha et. al., who characterised 31 drugs in 13 cell lines with dose and time series to capture cellular responses to drug treatments with temporal specificity.^9^ We used ProteomeFlow to plot the effects of the proteasome inhibitor Bortezomib, with the volcano plot quickly highlighting the disruptions on a host of proteins, including H2AC6, HMOX1 and BAX (Figure 6A). As the dataset contains both dose and time ranges, we visualized the response as a 3D surface plot by fitting each protein to a 2D dose and time grid. Changes is protein abundance can be modelled and visualized in either dimension, or combined with surface fitting, as shown for H2AC6 (Figure 6B). In the selected examples shown in figure 6C, surface fitting clearly demonstrates H2AC6 abundance to increase with both dose and time-dependence, a generally unchanged abundance for ACTB, and a time- and dose-dependence decrease in abundance for BAX. Surface fitting is presented in clear and intuitive 3D plots which highlight data dependence on multiple variables, which would not be immediately observed using a volcano plot.

**Figure 6.**
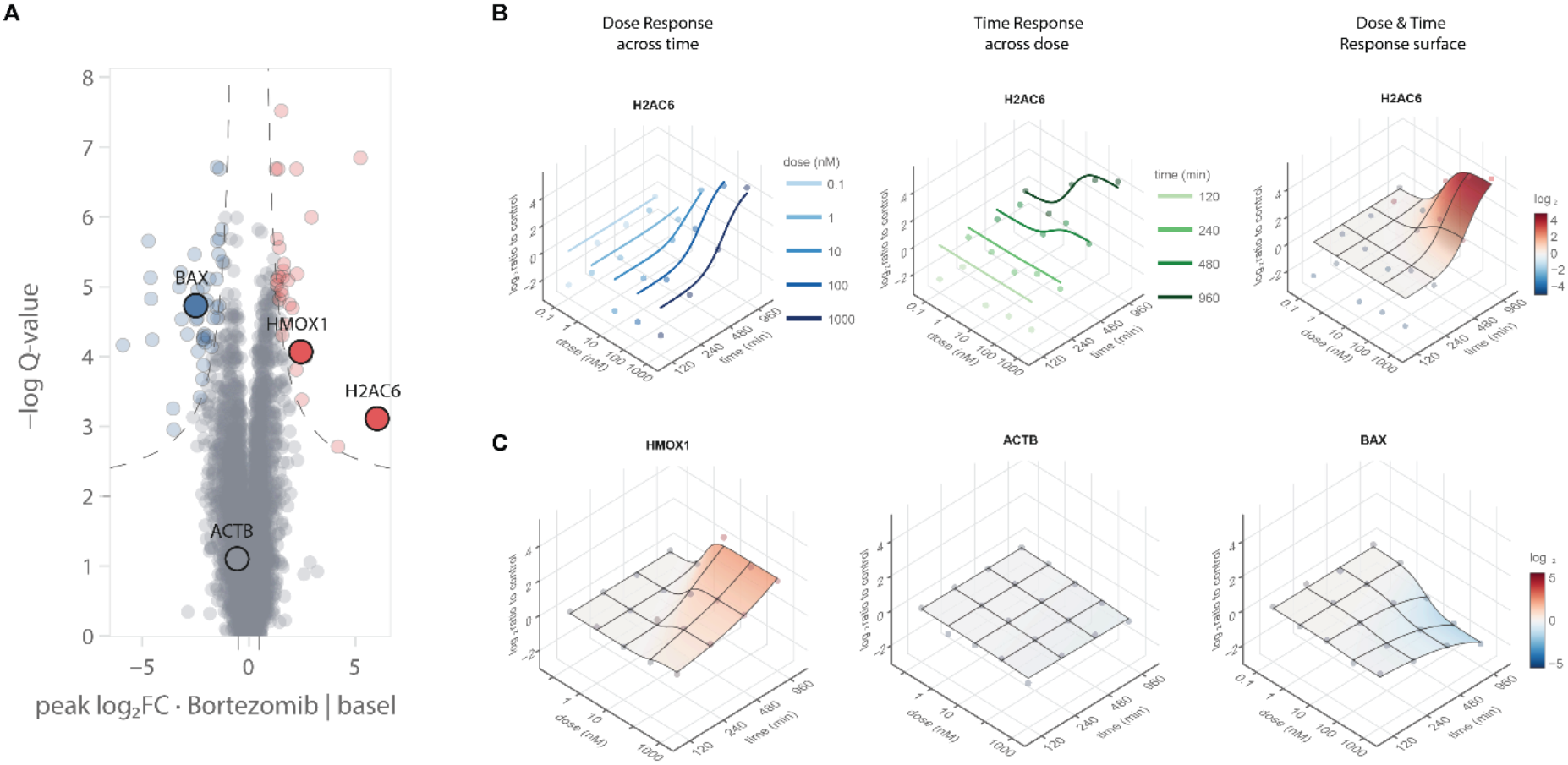
Analysis of DecryptM dose and time response proteomic data in ProteomeFlow, source PRIDE: PXD037285. Protein group abundance of RPMI8226 cells treated with 5 doses of Bortezomib at 4 timepoints were fitted with spline surface constructed from dose and time dimensions. Surface fits were tested against flat response with moderated F for presence of response, followed by 4-parameter logistic model to describe the response shape. A) Volcano plot of surface fits to all proteins in response to Bortezomib treatments compared to the baseline DMSO treatment at each timepoint. Hyperbolic boundary was determined with thresholds of peak log_2_FC across the surface ≥ 0.5, Q-value ≤ 0.01 (Benjamini-Hochberg) and b factor of 2.43. B) Dissection of the H2AC6 response in dose and time dimensions, where magnitude of the response curves over one dimension increased over the other dimension. C) Response surface plot of HMOX1 (upregulated), ACTB (no change) and BAX (downregulated).

## Conclusions

Modern proteomics datasets are complex and demand a high skill level to fully take advantage of the biological insights encoded in tens of thousands of protein identifications per sample of a multi-sample dataset. We built ProteomeFlow with the goal of making post-search data analysis accessible, focusing on low barrier of entry and intuitive data exploration, while simultaneously being a robust package capable of tackling complex and multidimensional datasets. ProteomeFlow produces easily sharable workflows, making it an excellent asset for multidisciplinary labs and collaborative teams. We hope to see ProteomeFlow welcomed by the community and having a positive impact in the field in the future.

## Methods

### Software Availability

ProteomeFlow is a free, open source, MIT license, desktop application for Windows and MacOS. The latest versions are available for download from the website (https://yjzhng.github.io/open-bioware/apps/proteomeflow/). The software is open source with MIT license, with source codes available in the github repository (https://github.com/yjzhng/ProteomeFlow). Bug reports, feature requests and contributions are welcomed.

### Software Architecture

ProteomeFlow is a free, local, desktop application written in TypeScript.^25^ The software uses React for the interface, Plotly.js for plots and Electron for the application. Analyses run locally, with no requirement for Python or R. Internet access is only needed to fetch protein annotations from online sources and to perform app updates. Workflows, settings and results are stored in a project file (.proteomeflow), and reopening it restores the workflow architecture and dashboards. Processing settings and the application version can be exported as a methods summary (.xlsx). AI coding tools including Claude Opus 4.8/5.2 and GPT-6.2-Sol were used for script generation, with code, functions and features reviewed and tested manually before version releases.

### Data Loading

Data matrixes with one protein group per row and one sample per column were imported from CSV, TSV or text files using the interactive data loading tool in the load data node. Search outputs from DIA-NN, Spectronaut and MaxQuant were loaded directly using the embedded option for each specific software. Datasets from additional software were loaded as a generic data matrix. Conditions were mapped using the interactive condition mapper or from a sample sheet. Annotations were fetched from public databases (Table S1).

### Data Clean-up

The clean data node was used to perform protein filtering based on missing values, sample normalisation, batch correction and imputation. The input scale (linear or log) is detected automatically, and the effect of log-transformation is provided in a visual cue.

Protein filtering based on missing values can be performed in one of four ways, with a threshold given as a percentage or as number of samples: (1) keep proteins identified in at least n samples of every condition group; (2) keep proteins identified in at least n samples of at least one group; (3) remove proteins identified in fewer than n of all samples; or (4) remove a protein’s values in groups where it is identified in fewer than n samples, leaving them to optional imputation. Condition groups can be any combination of conditions.

Sample were normalized based on the median or the distribution. Both can be set to use only proteins quantified in all samples (default) or all proteins. Alternatively, samples were normalised to the abundance of one or more reference proteins.

Batch effects can be removed with an additive linear model as performed by limma, with any combination of conditions as the batch.^26^

Missing values were imputed per sample from a normal distribution downshifted by 1.8 SD and compressed by 0.3 SD in width, relative to the observed log_2_ values, using methodology adapted from Perseus.^11^ Random draws are seeded to ensure imputation is reproducible.

### Differential Analysis

The Compare node tested two groups by Welch’s t-test^27^ or SAM^28^ (default s0 = 0.1, FDR from up to 250 permutations). Multi-factor designs were tested by N-way ANOVA, with a full-factorial linear model per protein, type II F-tests and empirical Bayes variance moderation with an abundance-dependent prior.^29^ Numeric conditions were modelled as slopes (default) or as factors. P-values were adjusted per comparison by the Benjamini–Hochberg^30^ (default) or Bonferroni method.^31^ Proteins were called significant by cut-offs on log_2_FC and p-value (q-value if adjusted), or by a hyperbolic boundary:

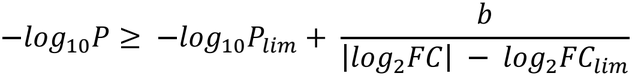

Where:

*P*: significance value, either P-value or Q-value (adjusted)

*FC*: effect size value, average fold change of the difference

*P*_*lim*_: significance threshold for P, default 0.05

*FC*_*lim*_: absolute effect size threshold for FC, default 0.3

*b*: curvature factor, default 0.2

The Contrast node was used to find proteins whose abundance differed between two conditions or whose log_2_FC differed between two comparisons. The log_2_FC of one comparison was regressed on the other by ordinary least squares, and proteins outside a two-sided prediction band (default 99%) that were significant in at least one comparison were called divergent.

### Curve and surface fitting

#### Single-condition curve-fit

The Curve fit node models responses to a numeric condition with a four-parameter log-logistic curve (4PL, default) or a Hybrid model. Numeric conditions are represented on either a linear or log_10_ scale. The 4PL is defined as:

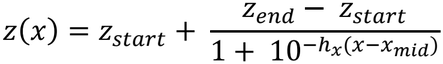

Where:

- *x* - transformed condition X value, with an offset applied where required to accommodate a zero-valued baseline on a logarithmic scale.
- *z*(*x*) - fitted response at *x*.
- *z*_start_ - response plateau at low X.
- *z*_end_ - response plateau at high X.
- *x*_mid_ - condition X value at the midpoint between the two plateaus.
- *h*_*x*_ - Hill slope along X.

Model parameters are estimated using bounded Levenberg–Marquardt optimisation. For 4PL detection, statistical testing is performed on response ratios, followed by parameter refinement through minimisation of squared log_2_ residuals where possible. 4PL fits use the recalibrated F-test and relevance score of CurveCurator,^17^ and curves are called by relevance score (default α = 0.05, |log_2_FC| ≥ 0.5) or by FDR estimated from decoy curves. The Hybrid model takes a two-stage approach separating response detection from parameter estimation, using limma-inspired variance moderation.^26^ Responses are detected with a natural cubic spline and a moderated F-test, and responders are described (default q ≤ 0.25) with a 4PL fit. Its q-values are Benjamini–Hochberg-adjusted, with Storey’s π_0_ correction^32^ when at least half of the fitted curves have usable replicate variance estimates. Otherwise, the unscaled Benjamini–Hochberg adjustment is used. Reported metrics include EC_50_ (pEC_50_ where applicable), slope, plateaus, curve log_2_FC, R^2^, *P*-value and *q*-value.

#### Two-condition curve-fit

For two numeric conditions, two fitting modes are available, **Capture shape** and **Test changes**. The “Capture shape” mode models each protein’s response relative to the control as a joint surface across conditions x and y. The 4PL surface is the product of two logistic functions, allowing the midpoint along either axis to shift linearly with the other:

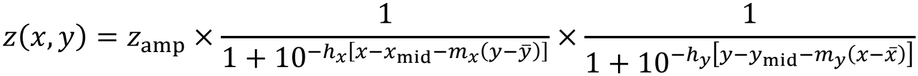

Where:

- *x, y* - transformed condition X and Y values.
- *z*(*x, y*) - fitted log_2_ fold change relative to the control.
- *z*_amp_ - signed response amplitude.
- *h*_*x*_, *h*_*y*_ - Hill slopes along X and Y, respectively.
- *x*_mid_ - midpoint along X at 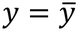.
- *y*_mid_ - midpoint along Y at 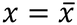.
- 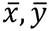- mean transformed X and Y values across fitted points.
- *m*_*x*_ - shift in the X midpoint per unit change in Y.
- *m*_*y*_ - shift in the Y midpoint per unit change in X.

The corresponding shift coefficient is fixed at zero for an uncoupled axis. When a single reference position is used, an additional additive term models the control response along the second axis.

Significance is assessed against a flat null surface using a moderated F-statistic calibrated with 4,000 simulated null surfaces for each of the four most frequent experimental designs, or fewer if fewer designs are present. Designs are defined by the pattern of observed condition combinations. Rarer designs are matched to the simulated design with the closest number of observed condition combinations. A generalised Pareto distribution is fitted to exceedances above the 90th percentile of the simulated null distribution.

The Hybrid model uses a tensor-product natural cubic spline and a moderated F-test, allowing the control baseline to vary along the matched condition axis, followed by joint 4PL characterisation. Effect size is defined as the signed fitted log_2_FC with the largest absolute magnitude across observed treated conditions. P-values for 4PL surfaces are adjusted using the Benjamini–Hochberg procedure. Hybrid surfaces use the same multiple-testing correction as single-condition Hybrid fits.

The “Test changes” mode assesses whether the response along one condition differs across levels of the other. The null model assumes a shared response curve, whereas the alternative allows condition-specific curve parameters:

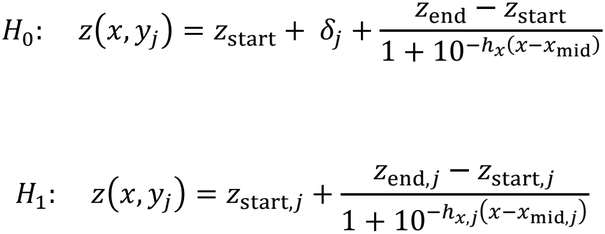

Where:

- *x* - transformed value of the response condition X.
- *y*_*j*_ - the *j*th level of the compared condition Y.
- *z*(*x, y*_*j*_) - fitted response on the log_2_ scale at *x* and *y*_*j*_.
- *δ*_*j*_ - condition-specific vertical offset in the null model, fixed at zero when baseline offsets are disabled.
- *z*_start_, *z*_end_ - shared response plateaus at low and high X.
- *x*_mid_ - shared midpoint along X.
- *h*_*x*_ - shared Hill slope along X.
- *z*_start,*j*_, *z*_end,*j*_ - condition-specific response plateaus at low and high X.
- *x*_mid,*j*_ - condition-specific midpoint along X.
- *h*_*x,j*_ - condition-specific Hill slope along X.
- *H*_0_ - null hypothesis of a shared response curve.
- *H*_1_ - alternative hypothesis of condition-specific response curves.

Independently fitted 4PL curves are compared against the shared curve using a simulation-calibrated or a NPARC-style F-test.^33^ The Hybrid model tests spline-based deviations from a shared response using a moderated F-test, followed by 4PL characterisation. Effect size is defined as the signed deviation from the shared fit with the largest absolute magnitude across non-reference conditions. Response changes are classified as vertical drift, shape change or both.

### Annotation and Enrichment

Annotations (Table S1) were fetched from UniProt, KEGG, Reactome, NCBI COG/KOG, MSigDB and STRING, or matched to a bundled copy of DEG, and cached locally. The release and fetch date of the UniProt, KEGG, Reactome, MSigDB and COG/KOG annotations is recorded in the project file. Over-representation analysis (ORA) tests report increased and decreased proteins/terms separately with a one-sided hypergeometric test against all annotated proteins in the comparison (minimum 2 proteins per term). Gene set enrichment analysis (GSEA)^34^ ranks proteins by mean log_2_FC and compares each weighted Kolmogorov–Smirnov score with 1,000 random gene sets of the same size (5–500 proteins). Both are Benjamini–Hochberg-adjusted within each direction.

### Clustering and Projection

Samples can be clustered/projected using PCA, UMAP (15 neighbours, minimum distance 0.1) or t-SNE (perplexity ≤ 30). Heatmaps are ordered by hierarchical clustering on Euclidean distance, with average linkage for abundances and Ward linkage for log_2_FC by default. All random steps use fixed seeds.

### Comparison with other Software

ProteomeFlow was compared with existing software like Perseus and CurveCurator. Detailed information is provided in the supporting information.

### Example Datasets

Example/benchmarking datasets were obtained from PRIDE. USP7 degraders data was obtained from pride datasets PXD063917 and PXD063920.^24^ A Welch t-test was performed between both compounds, NK266 and NK192, against DMSO at each time point and for NK266 against NK192, with Benjamini–Hochberg correction and using a hyperbolic boundary with |log_2_FC| ≥ 0.5, q ≤ 0.05 and b = 1. A contrast node was used to compare the log_2_FC of NK266 and NK192 against DMSO. Enrichment analysis was performed using GSEA on KEGG pathways. The STRING network plot was generated with interaction score > 0.9 and a maximum of 40 proteins. The kinobeads data was obtained from PRIDE dataset PXD0053a36.^10^ A subset of the data was obtained, including the results for afatinib, gefitinib and dasatinib. Each compound had data for eight doses, with one replicate per dose. Curve fitting of the dose response was performed using a 4PL method on dose and decoy FDR ≤ 0.2. The heatmap plot was generated by plotting the log_2_FC for the three compounds across the proteome. Fitted curves were visualized using a dose response plot. The decryptM data was obtained from PRIDE dataset PXD037285.^9^ Bortezomib in RPMI 8226 cells, 5 doses × 4 time points; Surface fitting plots were generated with q ≤ 0.01, peak |log_2_FC| ≥ 0.5 and b = 2.43.

## Supporting information

ProteomeFlow Tutorial

Example_datasets

## Acknowledgements

YZ acknowledges Cancer Research UK (https://ror.org/054225q67, CC2251), Wellcome Trust (https://ror.org/029chgv08, CC2251), Medical Research Council (https://ror.org/03x94j517, CC2251) and The Francis Crick Institute (https://ror.org/04tnbqb63, CC2251). The Proteomics STP at the Francis Crick Institute acknowledges core funding from Cancer Research UK (CC1063), the UK Medical Research Council (CC1063) and the Wellcome Trust (CC1063).

## Supporting Information

Supporting information is available and contains additional tables and figures with extended data on software scope, comparisons with established software tools, application example files and an informal tutorial.

