## Supplementary Information for "ProteomeFlow: Interactive Visual Analysis of Multi-factor Proteomics Data"


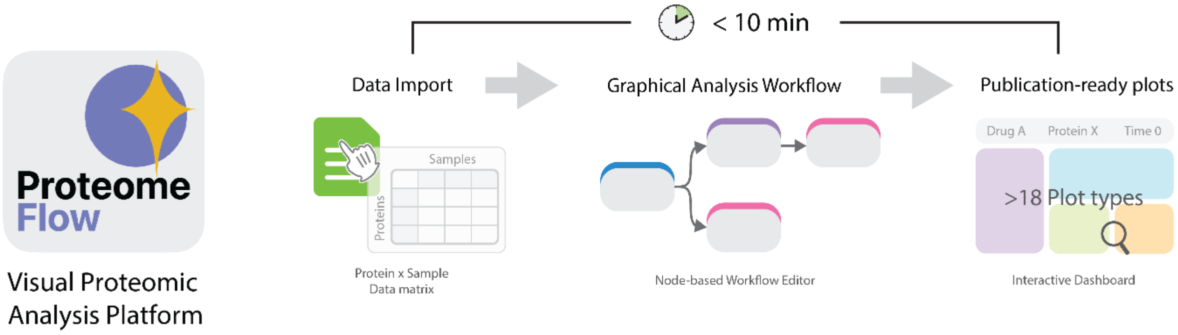

### Index

#### Contents



- Supplementary Information ... 1
  - Index ... 2
  - Table S1. Available annotations in ProteomeFlow. ... 3
  - Table S2. ProteomeFlow features available by node. ... 4
  - Table S3. Available visualizations in ProteomeFlow. ... 5
  - Supplementary Figure 1 ... 6
  - Supplementary Figure 2 ... 7
  - Supplementary Figure 3 ... 8
  - Supplementary Figure 4 ... 9
  - Supplementary Figure 5 ... 10
  - Supplementary Figure 6 ... 11
  - ProteomeFlow - Perseus Benchmarking ... 12
    - Parameter Setup ... 12
    - Outputs: ... 13
  - ProteomeFlow - Curve Curator Benchmarking ... 17
    - Parameter Setup ... 17
    - Outputs (Dasatinib): ... 19
    - Outputs (Afatinib): ... 23
- References ... 26

### Table S1. Available annotations in ProteomeFlow.

| Category | Annotation | Description | Organisms | Source | Reference |
|---|---|---|---|---|---|
| **Identifiers** | **Protein name** | UniProt recommended protein name | All | UniProt (rest.uniprot.org) | [1,2] |
| | **Gene name** | UniProt gene name | | | |
| | **Gene locus** | Ordered locus name | | | |
| **Function** | **GO** | Gene Ontology (biological process, molecular function, cellular component) | All | UniProt cross-references; hierarchy from purl.obolibrary.org/obo/go/go-basic.obo | [3,4] |
| | **COG** | Clusters of Orthologous Groups | Prokaryotes | UniProt eggNOG cross-reference; NCBI FTP (COG2020 definitions, COG2024 categories) | [5,6] |
| | **KOG** | Eukaryotic Orthologous Groups | Eukaryotes | UniProt eggNOG cross-reference; NCBI FTP (KOG) | [7] |
| | **MSigDB** | Molecular Signatures Database, hallmark collection | Human, mouse | Broad Institute (data.broadinstitute.org/gsea-msigdb) | [8–10] |
| **Pathway** | **KEGG** | Kyoto Encyclopedia of Genes and Genomes pathways | All | KEGG REST (rest.kegg.jp), BRITE br08901 | [11–13] |
| | **Reactome** | Reactome pathways | Human (curated); other species inferred | reactome.org downloads (UniProt2Reactome) | [14] |
| **Essentiality** | **DEG** | Database of Essential Genes: essential in at least one screened organism | Eukaryotes, prokaryotes | Copy of DEG (tubic.org/deg) bundled with the app, matched by UniProt accession | [15] |
| **Interactions** | **STRING** | Protein–protein interaction network | All | UniProt STRING cross-reference; per-organism network from STRING (stringdb-downloads.org) | [16] |

### Table S2. ProteomeFlow features available by node.

| Category | Process | Feature | Input | Output |
| --- | --- | --- | --- | --- |
| **Data** | **Load data** | Import protein data matrix | Protein × sample data matrix (.csv, .tsv or .txt), exported from search software | Dataset ready for cleaning |
| | | Define sample columns | Imported data matrix | Data matrix with column types defined |
| | | Data filtering | Data matrix (column type defined) | Data matrix with unwanted rows filtered |
| | | Condition mapping | Sample names embedded in data columns | Experimental condition mapped for every sample |
| | | | Sample sheet (.csv, .tsv, .txt or .xlsx), user-provided | Experimental condition mapped for every sample |
| | | Fetch protein annotations | Protein IDs in data rows | Protein metadata and functional annotation mapped |
| **Processing** | **Subset** | Reduce datasets | Imported or cleaned data, named samples or conditions | Data for selected samples only |
| | **Merge** | Combine datasets | Two or more cleaned datasets | One combined dataset |
| | **Clean data** | Missing-value filtering | Imported data | Proteins measured in enough samples |
| | | Normalisation | Imported data | Comparable abundances across samples |
| | | Batch correction | Imported or merged data with a batch condition | Batch-corrected abundances |
| | | Imputation | Cleaned data | Complete data matrix |
| | **Compare** | Two-group (t-test or SAM) | Cleaned data (two groups to compare) | Fold change and significance for every protein |
| | | ANOVA | Cleaned data (one or more factors) | Effect and significance of each factor and their interactions |
| | | P-value adjustment | Comparison results | Significance corrected for multiple testing |
| | | Significance calling | Comparison results | Increased, decreased and unchanged proteins |
| | **Curve fit** | 1D response curve | Cleaned data (≥1 numeric condition) | Response curve, potency and significance for every protein |
| | | 2D response surface | Cleaned data (≥2 numeric conditions) | Response surface and significance for every protein |
| | **Contrast** | Compare two results | Two comparison, curve or cleaned-data results, or two groups within one | Proteins that respond differently between them |

### Table S3. Available visualizations in ProteomeFlow.

| Plot | Clean data, Subset or Merge | Compare | | Curve fit | | | Contrast |
|---|---|---|---|---|---|---|---|
| | | Two groups (t-test, SAM) | N-factor (ANOVA) | 1D (4PL) | 1D (Hybrid) | 2D (Surface) | |
| **Data table** | ✓ | ✓ | ✓ | ✓ | ✓ | ✓ | ✓ |
| **Sample QC** | ✓ | | | | | | |
| **Clustering (PCA, UMAP, t-SNE)** | ✓ | | | | | | |
| **Sample correlation** | ✓ | | | | | | |
| **Bar plot** | ✓ | | | | | | ✓ |
| **Heatmap** | ✓ | ✓ | ✓ | ✓ | ✓ | ✓ | |
| **Venn & UpSet** | ✓ | ✓ | ✓ | ✓ | ✓ | ✓ | |
| **Volcano** | | ✓ | ✓ | ✓ | ✓ | ✓ | |
| **MA** | | ✓ | | | | | |
| **Scatter plot** | | ✓ | | | | | ✓ |
| **Dumbbell plot** | | | | | | | ✓ |
| **Variance plot** | | | ✓ | | | | |
| **Interaction plot** | | | ✓ | | | | |
| **Bubble plot** | | ✓[1] | ✓[1] | | | | |
| **1D response** | | ✓[1] | ✓[1] | ✓ | ✓ | | ✓[1] |
| **2D response** | | ✓[2] | ✓[2] | | | ✓ | |
| **Potency plot** | | | | ✓ | ✓ | ✓ | |
| **Curve metrics** | | | | ✓[4] | ✓[4] | ✓ | |
| **Curve QC** | | | | ✓ | | | |
| **Enrichment plot** | | ✓[3] | ✓[3] | ✓[3] | ✓[3] | ✓[3] | |
| **Enrichment map** | | ✓[3] | ✓[3] | ✓[3] | ✓[3] | ✓[3] | |
| **Pathway map** | | ✓[3] | ✓[3] | ✓[3] | ✓[3] | ✓[3] | |
| **STRING network** | | ✓[3] | ✓[3] | ✓[3] | ✓[3] | ✓[3] | |

✓ Available after the processing step. Blank: not available.
[1] Requires a numeric condition, such as dose, with two or more levels.
[2] Requires two numeric conditions, such as dose and time.
[3] Requires protein annotations fetched during data import.
[4] Requires two or more curves per protein.

### Supplementary Figure 1

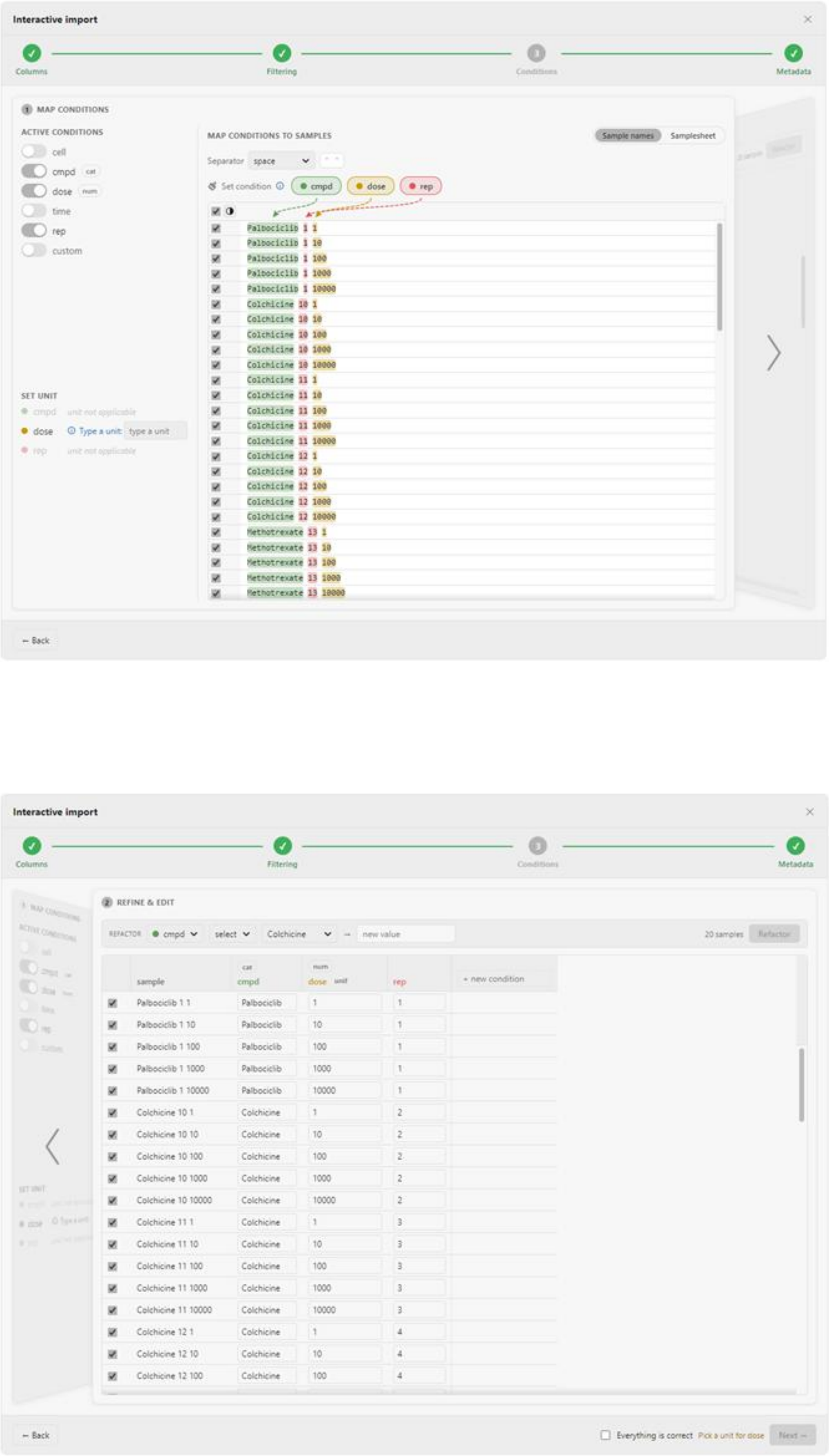



| sample | cat cmpd | num dose unit | rep | + new condition |
| --- | --- | --- | --- | --- |
| Palbociclib 1 1 | Palbociclib | 1 | 1 | |
| Palbociclib 1 10 | Palbociclib | 10 | 1 | |
| Palbociclib 1 100 | Palbociclib | 100 | 1 | |
| Palbociclib 1 1000 | Palbociclib | 1000 | 1 | |
| Palbociclib 1 10000 | Palbociclib | 10000 | 1 | |
| Colchicine 10 1 | Colchicine | 1 | 2 | |
| Colchicine 10 10 | Colchicine | 10 | 2 | |
| Colchicine 10 100 | Colchicine | 100 | 2 | |
| Colchicine 10 1000 | Colchicine | 1000 | 2 | |
| Colchicine 10 10000 | Colchicine | 10000 | 2 | |
| Colchicine 11 1 | Colchicine | 1 | 3 | |
| Colchicine 11 10 | Colchicine | 10 | 3 | |
| Colchicine 11 100 | Colchicine | 100 | 3 | |
| Colchicine 11 1000 | Colchicine | 1000 | 3 | |
| Colchicine 11 10000 | Colchicine | 10000 | 3 | |
| Colchicine 12 1 | Colchicine | 1 | 4 | |
| Colchicine 12 10 | Colchicine | 10 | 4 | |
| Colchicine 12 100 | Colchicine | 100 | 4 | |



Fig. S1. Interactive condition mapping (top) and refinement page (bottom). Sample grouping can be performed by picking a category (compound, dose, time, cell, etc) and then selecting the corresponding portion of the sample name, which propagates that category across the dataset. The refinement page allows corrections to this assignment and sample renaming.

### Supplementary Figure 2

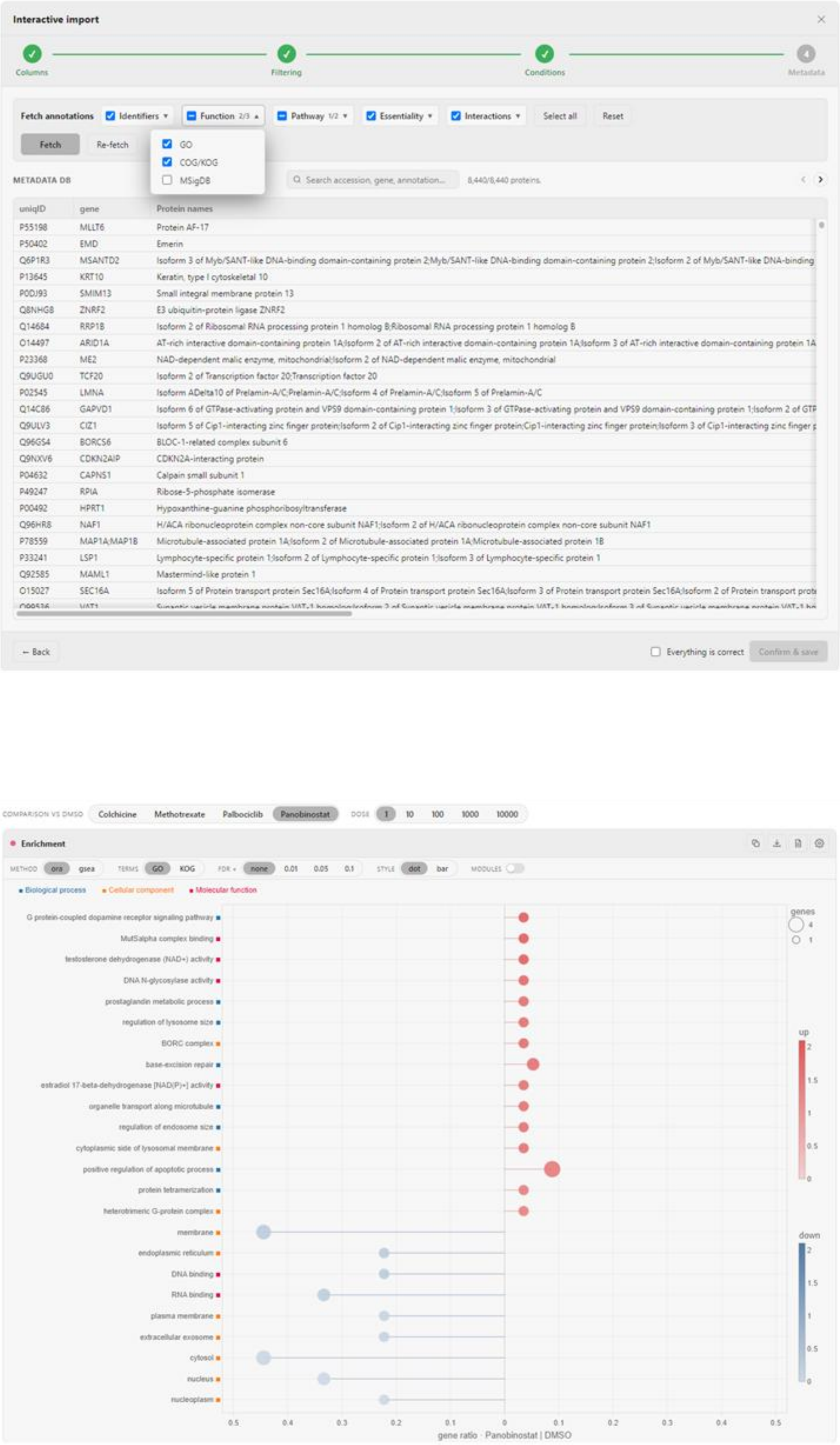



| uniqID | gene | Protein names |
|---|---|---|
| P55198 | MLLT6 | Protein AF-17 |
| P50402 | EMD | Emerin |
| Q6P1R3 | MSANTD2 | Isoform 3 of Myb/SANT-like DNA-binding domain-containing protein 2;Myb/SANT-like DNA-binding domain-containing protein 2;Isoform 2 of Myb/SANT-like DNA-binding |
| P13645 | KRT10 | Keratin, type I cytoskeletal 10 |
| P0DJ93 | SMIM13 | Small integral membrane protein 13 |
| Q8NHG8 | ZNRF2 | E3 ubiquitin-protein ligase ZNRF2 |
| Q14684 | RRP1B | Isoform 2 of Ribosomal RNA processing protein 1 homolog B;Ribosomal RNA processing protein 1 homolog B |
| O14497 | ARID1A | AT-rich interactive domain-containing protein 1A;Isoform 2 of AT-rich interactive domain-containing protein 1A;Isoform 3 of AT-rich interactive domain-containing protein 1A |
| P23368 | ME2 | NAD-dependent malic enzyme, mitochondrial;Isoform 2 of NAD-dependent malic enzyme, mitochondrial |
| Q9UGU0 | TCF20 | Isoform 2 of Transcription factor 20;Transcription factor 20 |
| P02545 | LMNA | Isoform ADelta10 of Prelamin-A/C;Prelamin-A/C;Isoform 4 of Prelamin-A/C;Isoform 5 of Prelamin-A/C |
| Q14C86 | GAPVD1 | Isoform 6 of GTPase-activating protein and VPS9 domain-containing protein 1;Isoform 3 of GTPase-activating protein and VPS9 domain-containing protein 1;Isoform 2 of GTP |
| Q9ULV3 | CIZ1 | Isoform 5 of Cip1-interacting zinc finger protein;Isoform 2 of Cip1-interacting zinc finger protein;Cip1-interacting zinc finger protein;Isoform 3 of Cip1-interacting zinc finger p |
| Q96GS4 | BORCS6 | BLOC-1-related complex subunit 6 |
| Q9NXV6 | CDKN2AIP | CDKN2A-interacting protein |
| P04632 | CAPNS1 | Calpain small subunit 1 |
| P49247 | RPIA | Ribose-5-phosphate isomerase |
| P00492 | HPRT1 | Hypoxanthine-guanine phosphoribosyltransferase |
| Q96HR8 | NAF1 | H/ACA ribonucleoprotein complex non-core subunit NAF1;Isoform 2 of H/ACA ribonucleoprotein complex non-core subunit NAF1 |
| P78559 | MAP1A;MAP1B | Microtubule-associated protein 1A;Isoform 2 of Microtubule-associated protein 1A;Microtubule-associated protein 1B |
| P33241 | LSP1 | Lymphocyte-specific protein 1;Isoform 2 of Lymphocyte-specific protein 1;Isoform 3 of Lymphocyte-specific protein 1 |
| Q92585 | MAML1 | Mastermind-like protein 1 |
| O15027 | SEC16A | Isoform 5 of Protein transport protein Sec16A;Isoform 4 of Protein transport protein Sec16A;Isoform 3 of Protein transport protein Sec16A;Isoform 2 of Protein transport prote |
| Q99536 | VAT1 | Synaptic vesicle membrane protein VAT-1 homolog;Isoform 2 of Synaptic vesicle membrane protein VAT-1 homolog;Isoform 3 of Synaptic vesicle membrane protein VAT-1 ho |



Fig. S2. Fetching of protein annotations during interactive data loading (top) and enrichment analysis plot and options (bottom).

### Supplementary Figure 3

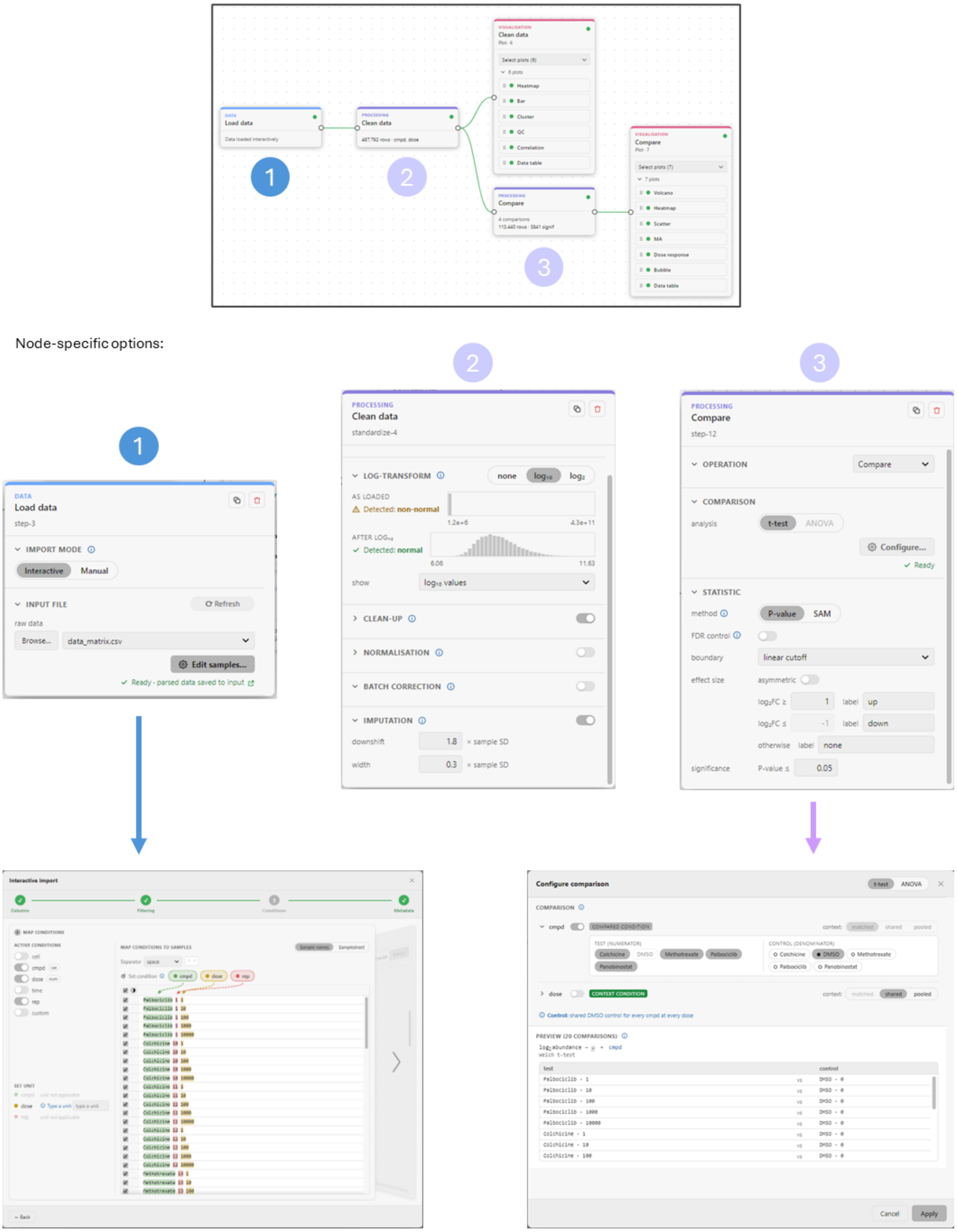


Figure S3. Basic node tree architecture and examples of detailed options available when selecting a node: 1. Load data and interactive condition mapping; 2. Clean data; 3. Compare node and comparison configuration.

### Supplementary Figure 4

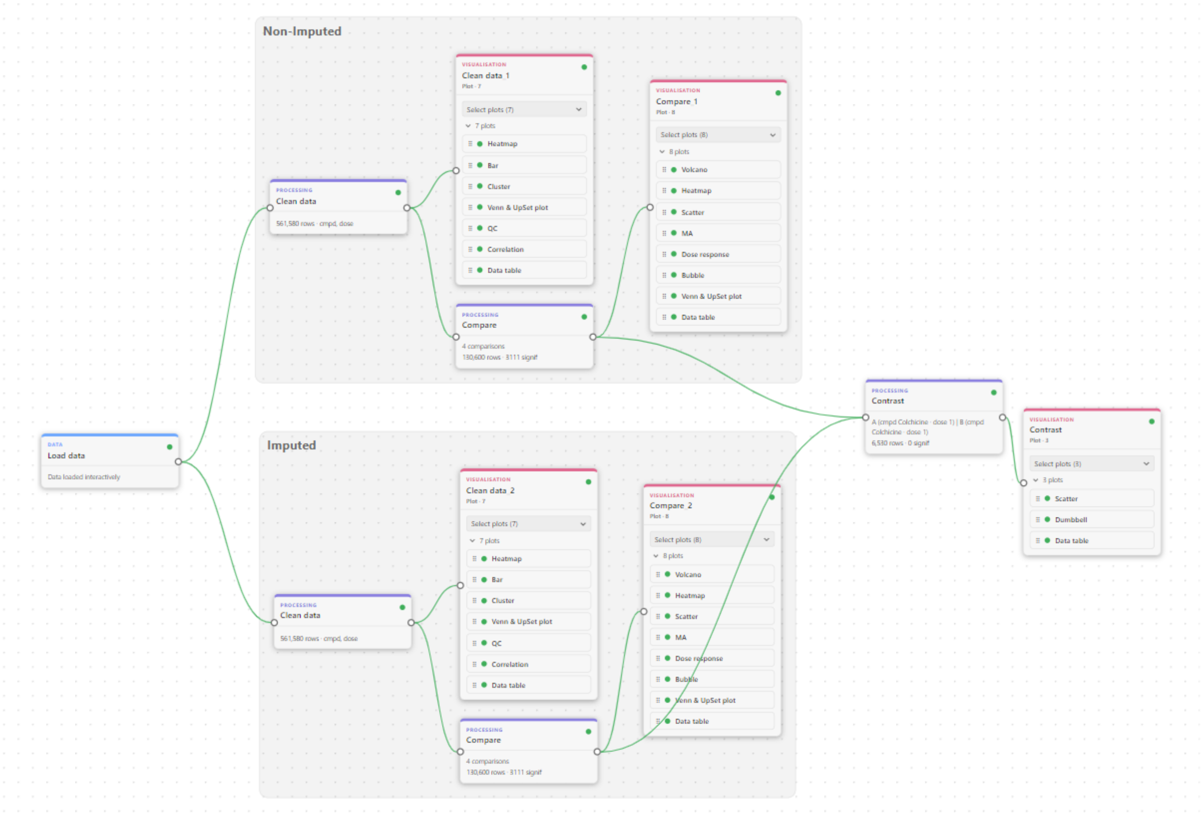



Fig. S4. Example of a branched node tree. The load data is split between two groups, each containing nodes to clean data, comparisons and visualizations. The two branches differ on whether imputation was used or not. The second branch can be created by duplicating nodes after building one half of the pipeline and adjusting imputation parameters. Both node tree branches converge in a contrast node, which provides a direct comparison between the two different workflows.

### Supplementary Figure 5

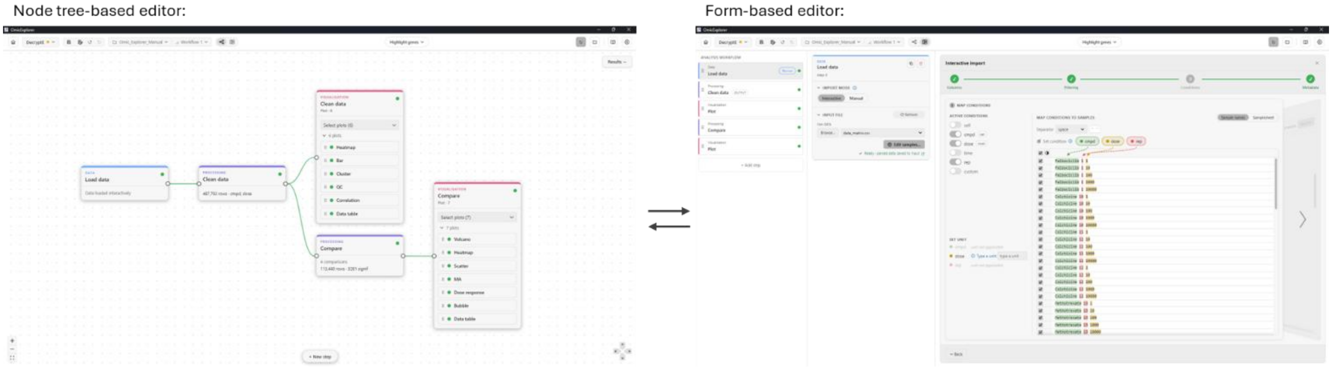


Fig. S5. Node tree-based editor (left) and Form-based editor (right). Both are interchangeable at any moment during the analysis.

### Supplementary Figure 6

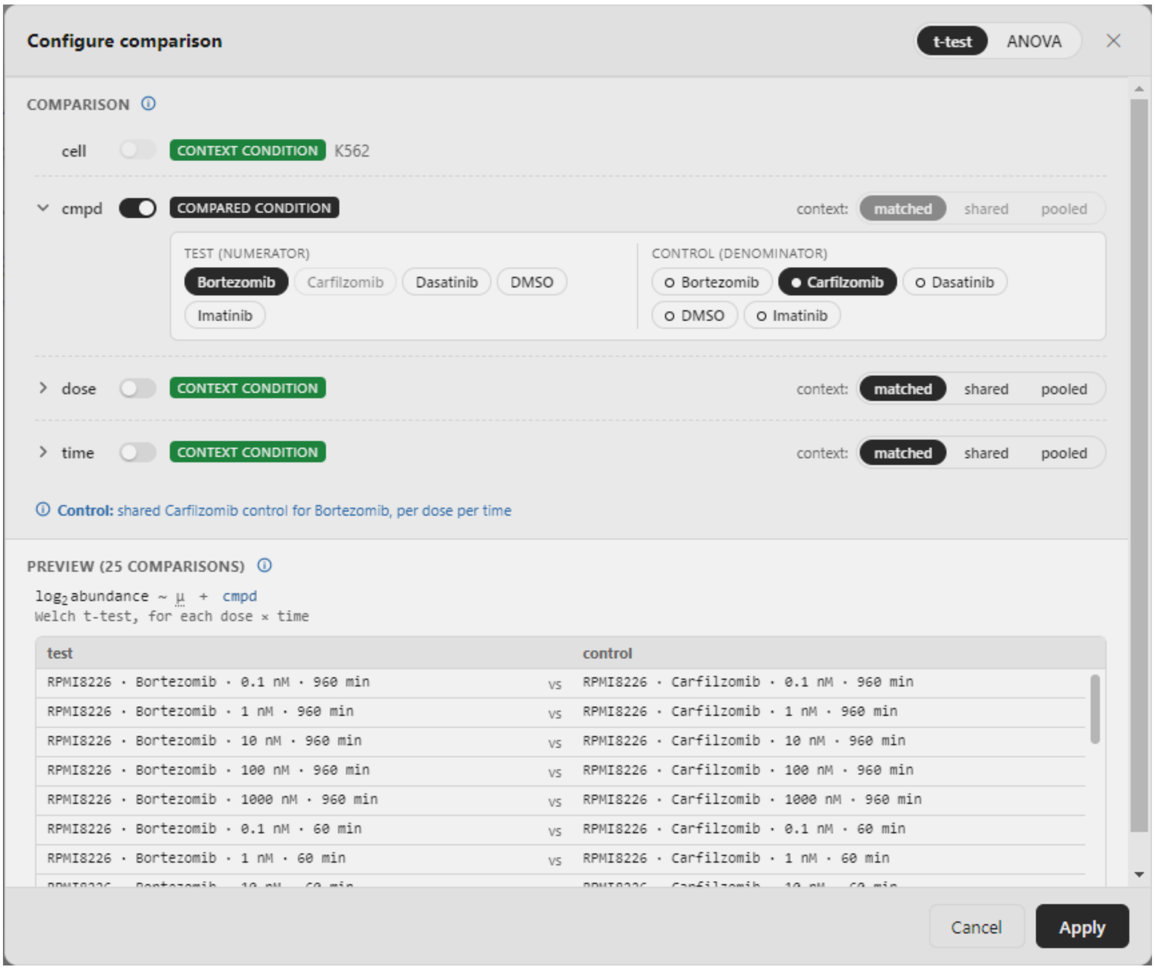


Fig. S6. Comparison configuration. The comparison was set for “cmpd” and two compounds were picked to be compared. The other conditions were left untoggled as a context conditions. ProteomeFlow automatically pairs the context conditions for the two compounds with no extra input from the user.

### ProteomeFlow - Perseus Benchmarking

#### Parameter Setup

| | **ProteomeFlow Processing** | **Perseus (2.1.5.0)** |
|---|---|---|
| **Data Loading** | - Used the interactive data loading tool;<br>- mapped cell type, compound, time and replicates;<br>- loaded data for 10907 proteins | - Used the Perseus data loading interface<br>- columns with intensity values loaded into the “main” category;<br>- grouping done through “categorical annotation rows”; |
| **Log transform** | -> log2(x) | ->log2(x) |
| **Missing value removal** | Keep proteins that have at least three valid values in at least one group;<br><br>(dropped 87/10907 proteins) | Filter rows based on valid values; min. number of values “3” in at least one group;<br><br>(dropped 87/10907 proteins) |
| **Normalization** | -> Normalization by median of all genes; | -> Normalization, subtract, median (default parameters) |
| **Imputation** | No Imputation | No Imputation |
| **Comparison Settings** | t-test, statistic method: SAM<br>FDR: $q \leq 0.05$, S0=0.1<br>Comparisons performed on compounds versus DMSO. Cell and time kept as context conditions. | Misc. -> Volcano Plot<br>First group: Panc89_NK192_360<br>Second group: Panc89_DMSO_360<br>t-test, both sides, FDR 0.05, S0=0.1<br>(additional groups were tested and will be presented below) |
| **Visualization** | ProteomeFlow built in Volcano Plot. Proteins highlighted using the highlight genes function. | Automatically created from settings above. Proteins manually annotated. |

Outputs:

#### ***PCA Plot (default)***

##### **ProteomeFlow**

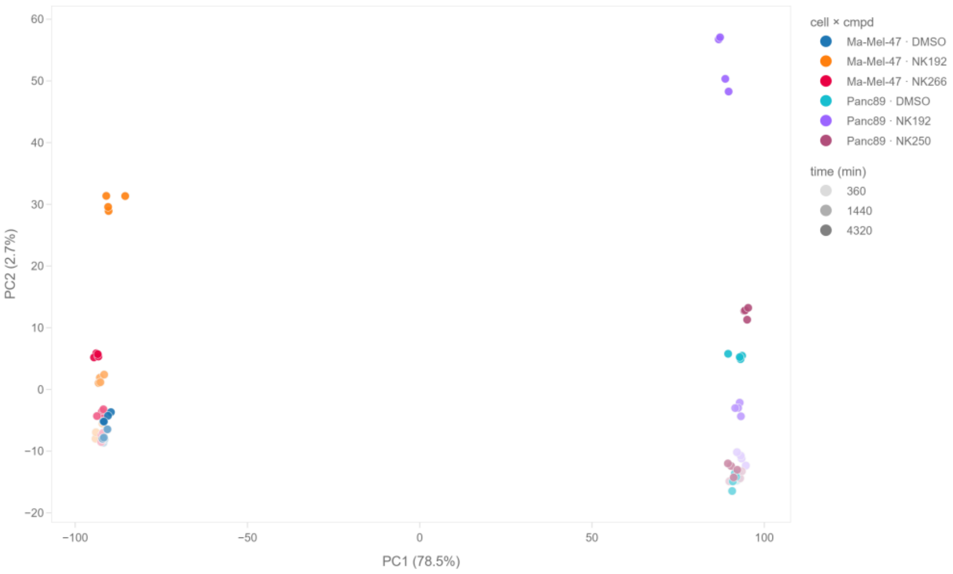



##### **Perseus (manually added colours per category)**

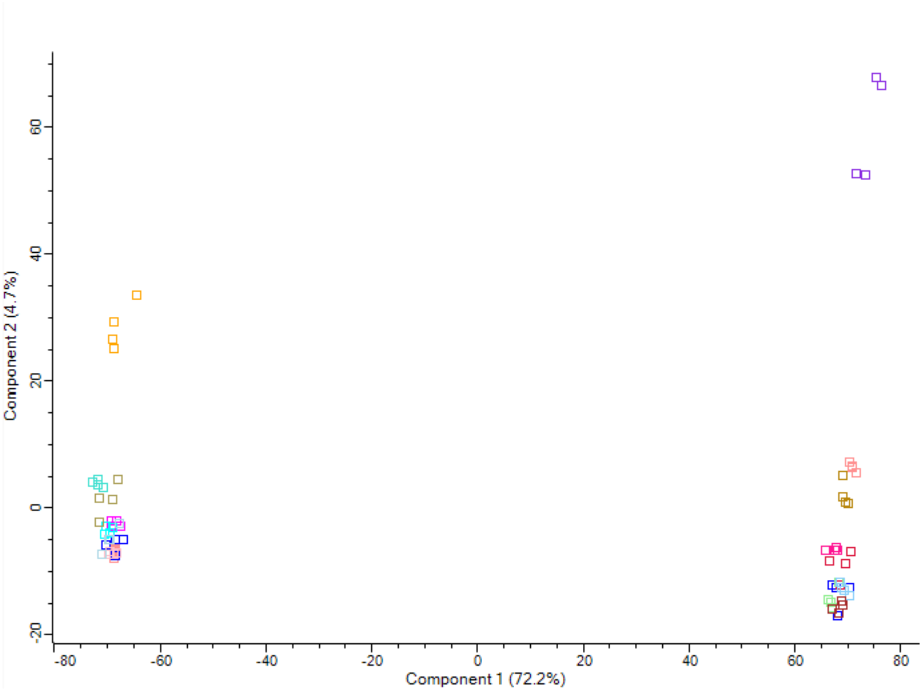

***Volcano Plots***

Comparison: Panc89_NK192_360 VS Panc89_DMSO_360

Perseus:

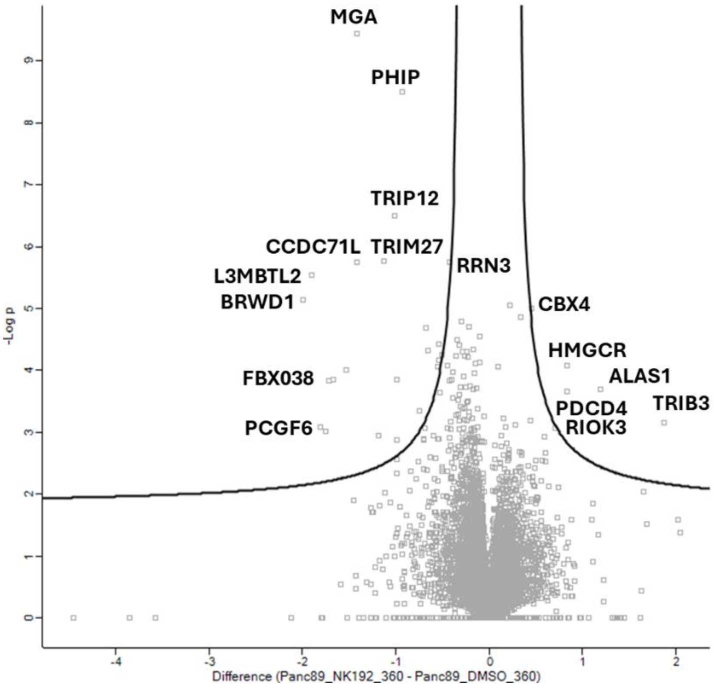


ProteomeFlow:

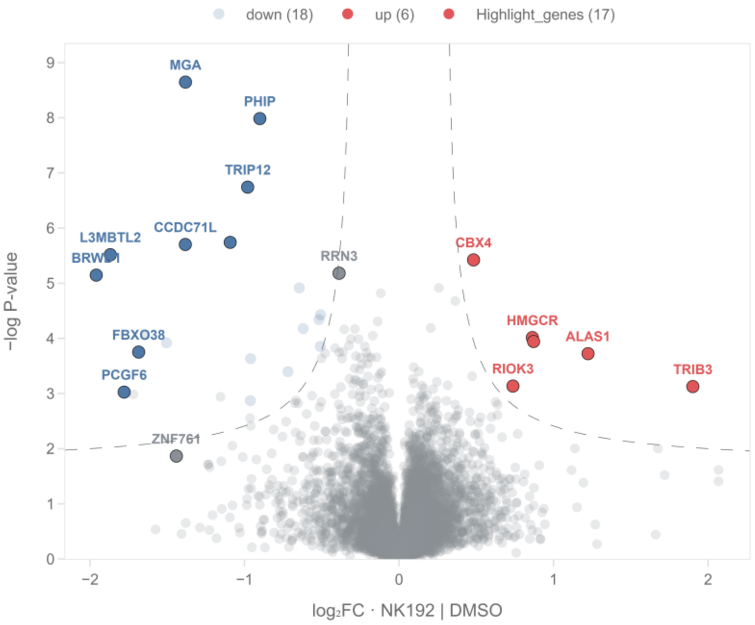

### Comparison: Panc89_NK192_1440 VS Panc89_DMSO_1440

#### Perseus:

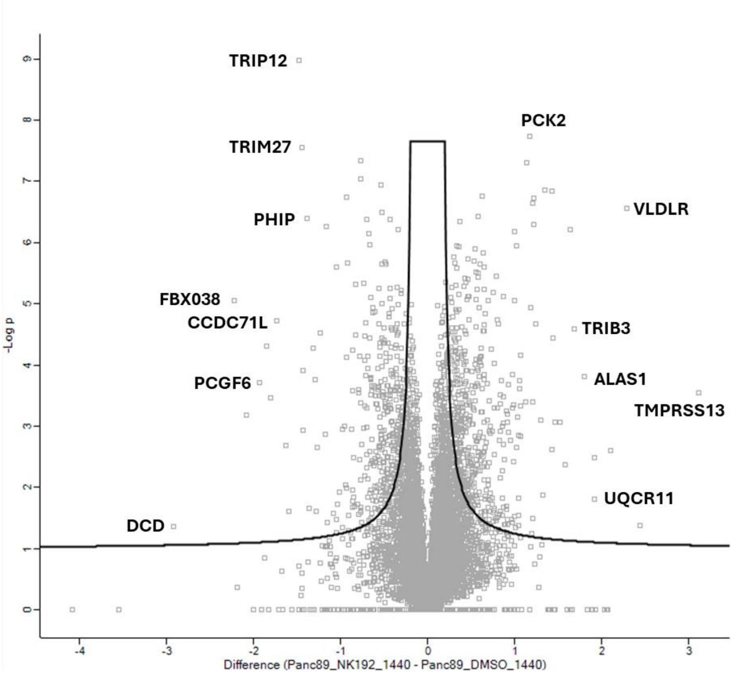


#### ProteomeFlow:

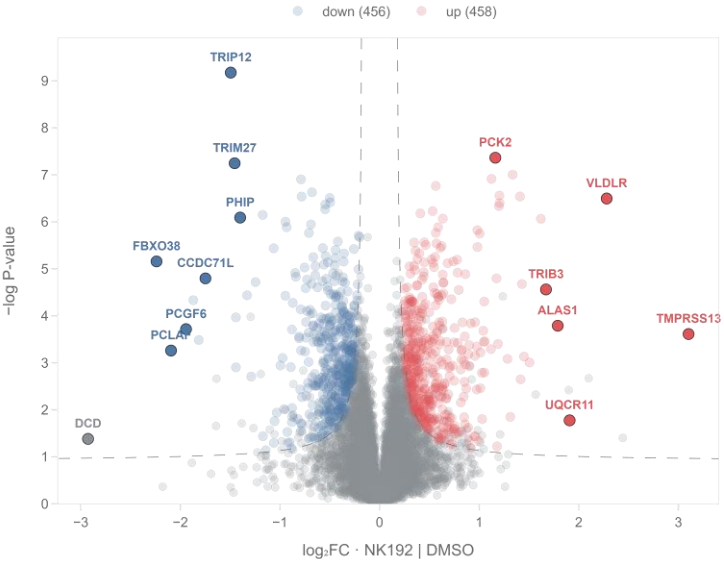

### Comparison: Panc89_NK250_1440 VS Panc89_DMSO_1440

#### Perseus:

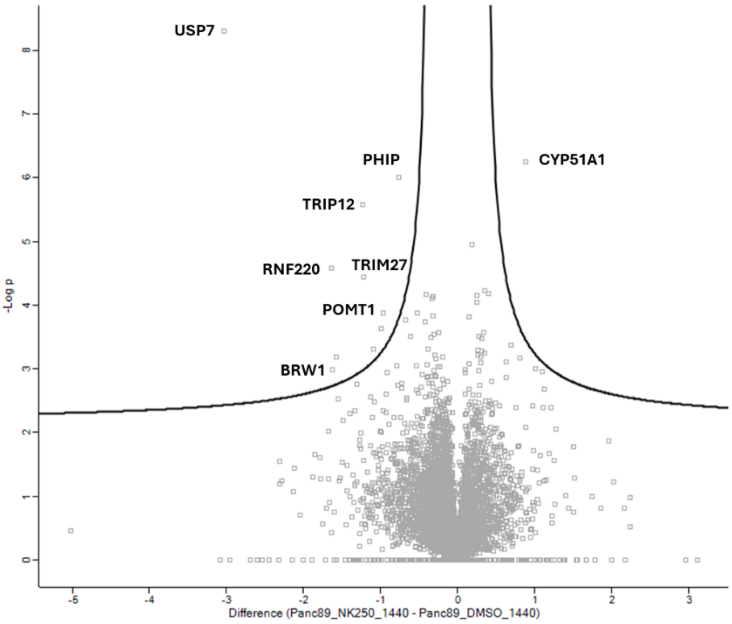


#### ProteomeFlow:

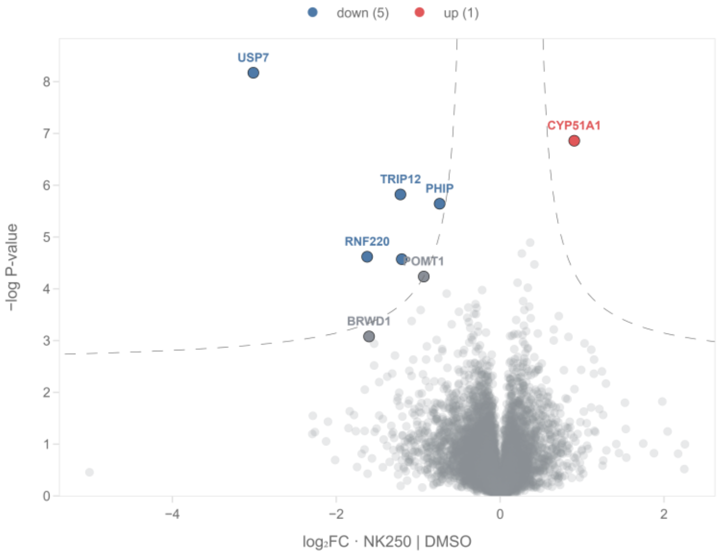

### ProteomeFlow - Curve Curator Benchmarking

To benchmark the curve fitting in ProteomeFlow we used data from Klaeger et. al., who used kinobeads to perform non-specific pulldown of kinases in cell lysates and assess the target landscape of 243 kinase inhibitors.[17] The data tested a library of compounds in a range of doses: 3, 10, 30, 100, 300, 1000, 3000, 30000 nM. We used a subset of this data, specifically the data for two compounds, dasatinib and afatinib, to compare the outputs of CurveCurator and ProteomeFlow.

#### Parameter Setup

##### *CurveCurator:*

A “minimal parameters” toml file was prepared for each compound. Options were kept mostly at their defaults. Some specific parameters are mentioned below.

```
doses = [3, 10, 30, 100, 300, 1000, 3000, 30000, 0]
dose_scale = 1e-9
dose_unit = "M"
control_experiment = ["Dasatinib_0nM"]
measurement_type = "OTHER"
data_type = "OTHER"
search_engine = "OTHER"
max_missing = 6
imputation = true
imputation_pct = 0.005
normalization = true
['Curve Fit']
type = "OLS"
speed = "standard"
control_fold_change = true
['F Statistic']
alpha = 0.05
fc_lim = 0.45
optimized_dofs = true
```

***ProteomeFlow:***

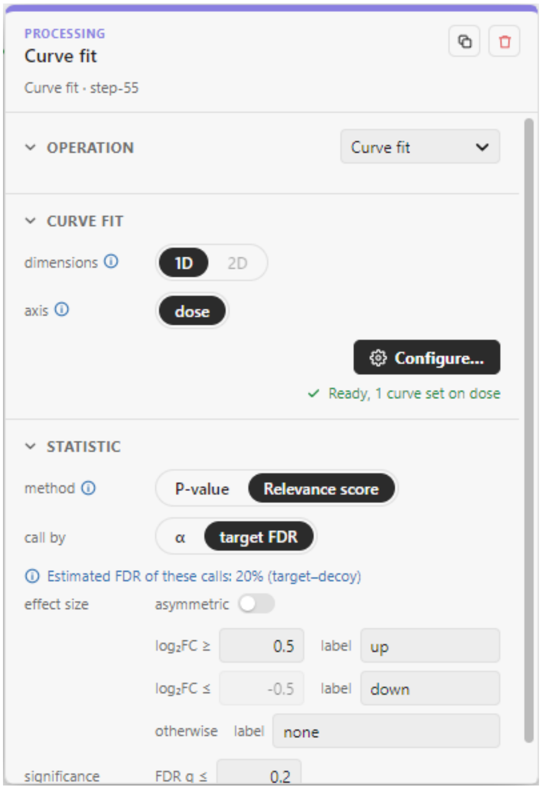



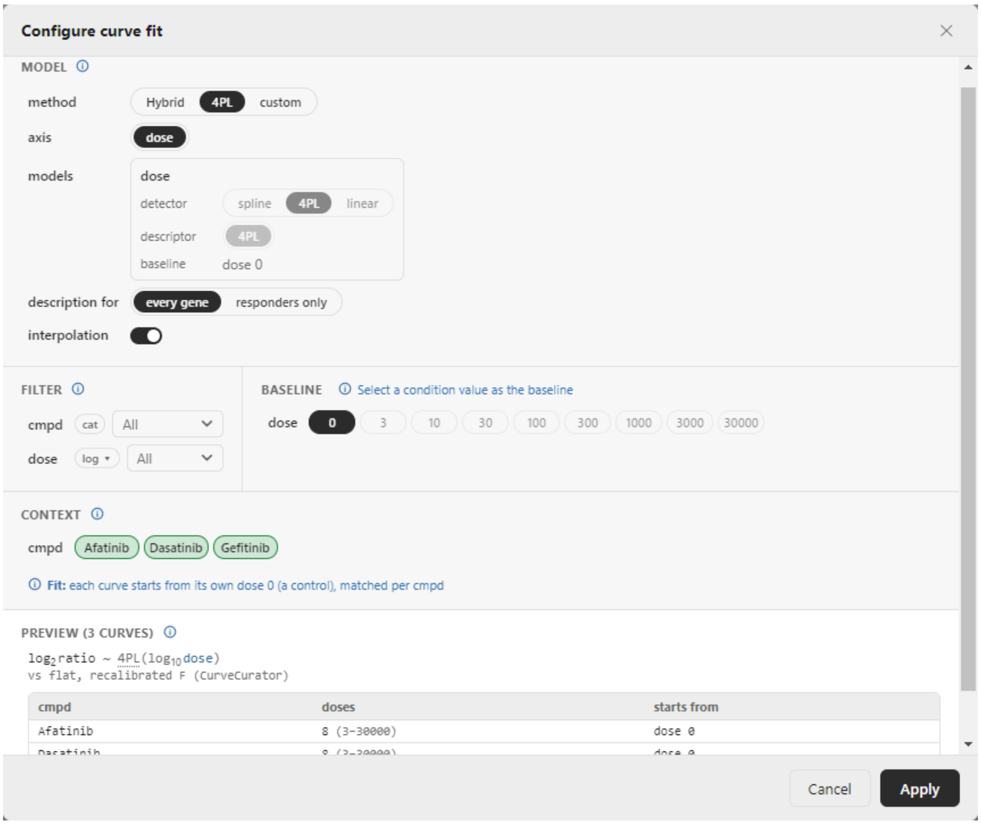

#### Outputs (Dasatinib):

We selected 5 proteins that showed good dose-response in the dasatinib treatment to compare parameters.

##### *Curve parameters:*

| | Uniprot Assession | Gene | Curve pEC50 | Slope | Fold Change | AUC | R2 |
|---|---|---|---|---|---|---|---|
| CC | P29323 | EPHB2 | 8.142 | 1.808 | -6.676 | 0.116 | 0.999 |
| PF | P29323 | EPHB2 | 8.329 | 1.19 | -8.954 | | 1 |
| CC | P07948 | LYN | 7.794 | 1.276 | -12.538 | 0.196 | 0.987 |
| PF | P07948 | LYN | 7.742 | 1.88 | -9.154 | | 0.999 |
| CC | Q06187 | BTK | 7.969 | 1.38 | -8.407 | 0.157 | 0.993 |
| PF | Q06187 | BTK | 7.773 | 1.78 | -8.876 | | 0.998 |
| CC | P41240 | CSK | 7.372 | 1.633 | -6.98 | 0.286 | 0.994 |
| PF | P41240 | CSK | 7.669 | 1.02 | -7.669 | | 0.999 |
| CC | P42680 | TEC | 7.207 | 0.765 | -6.919 | 0.319 | 0.949 |
| PF | P42680 | TEC | 6.949 | 1.37 | -7.193 | | 0.992 |

***Plots:***

#### P29323 - EPHB2_HUMAN - Ephrin type-B receptor 2 - CurveCurator

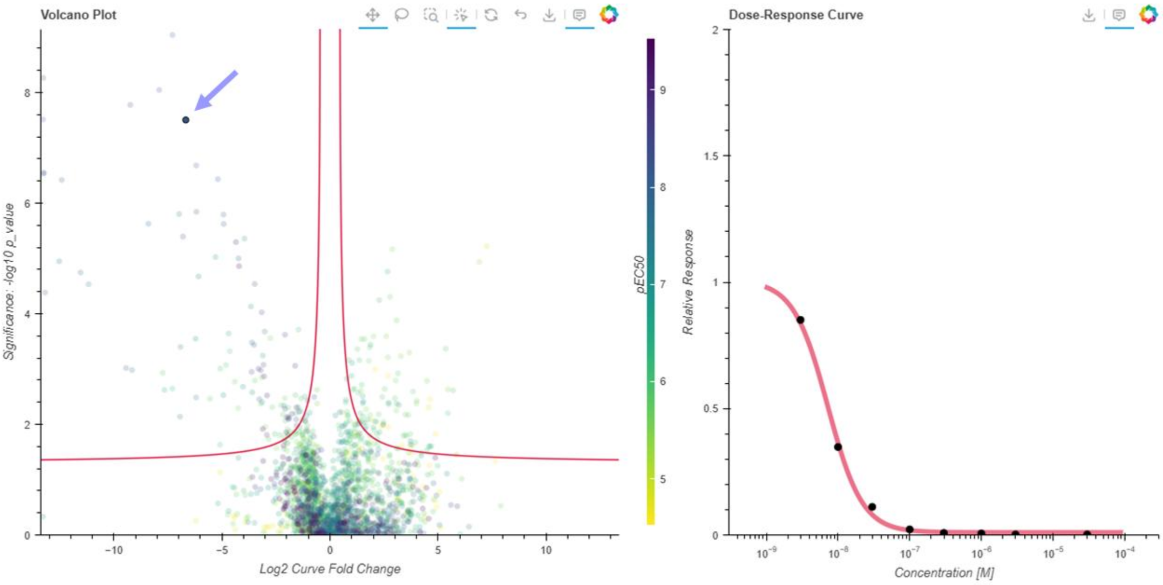



#### P07948 - LYN_HUMAN – Protein Tyrosine-protein kinase Lyn - CurveCurator

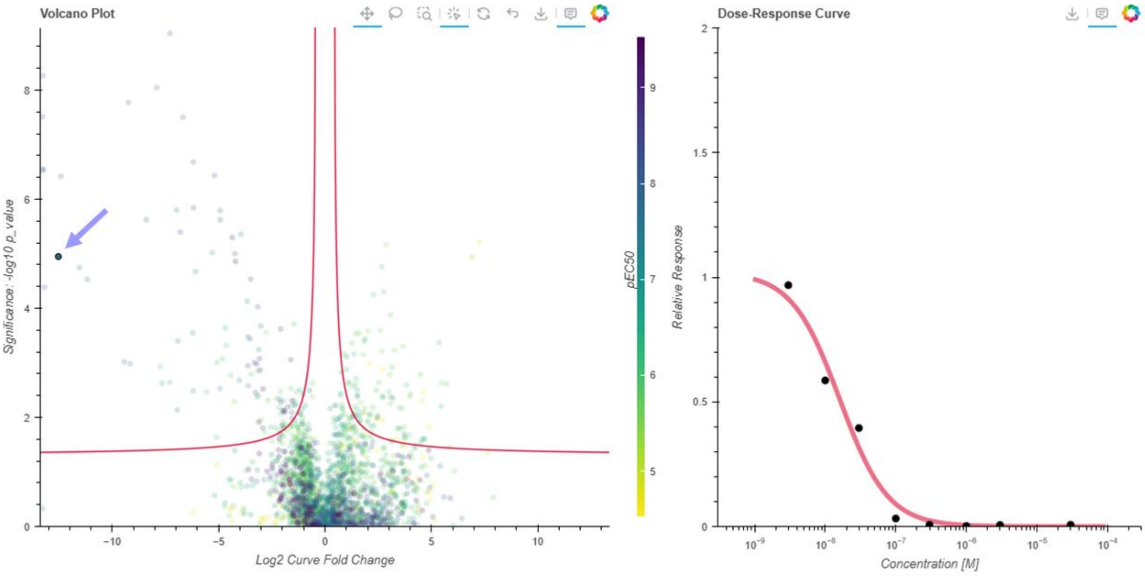

### Q06187 - BTK_HUMAN - Protein Tyrosine-protein kinase BTK - CurveCurator

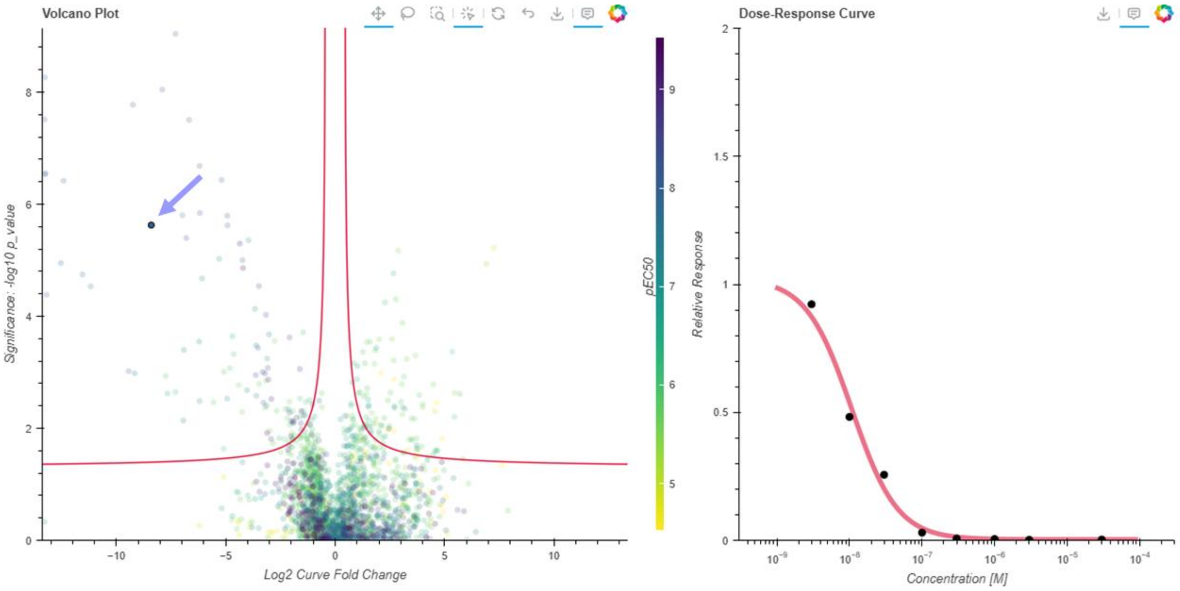


### P41240 - CSK_HUMAN – Protein Tyrosine-protein kinase CSK - CurveCurator

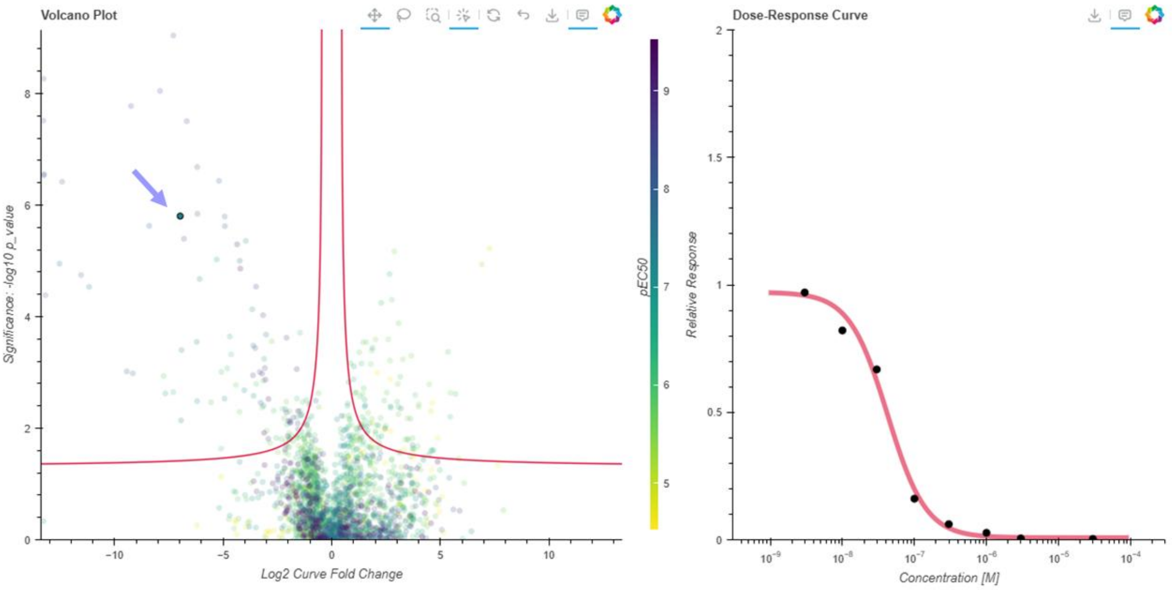

### P42680 - TEC_HUMAN – Protein Tyrosine-protein kinase Tec - CurveCurator

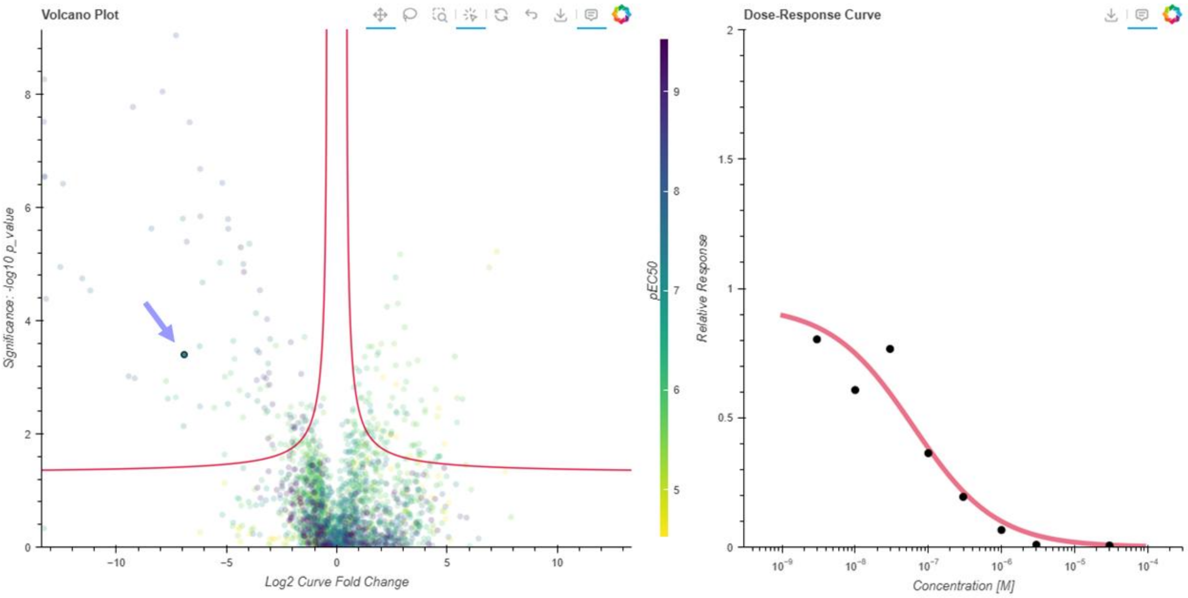



### EPHB2, LYN, BTK, CSK, TEC - ProteomeFlow

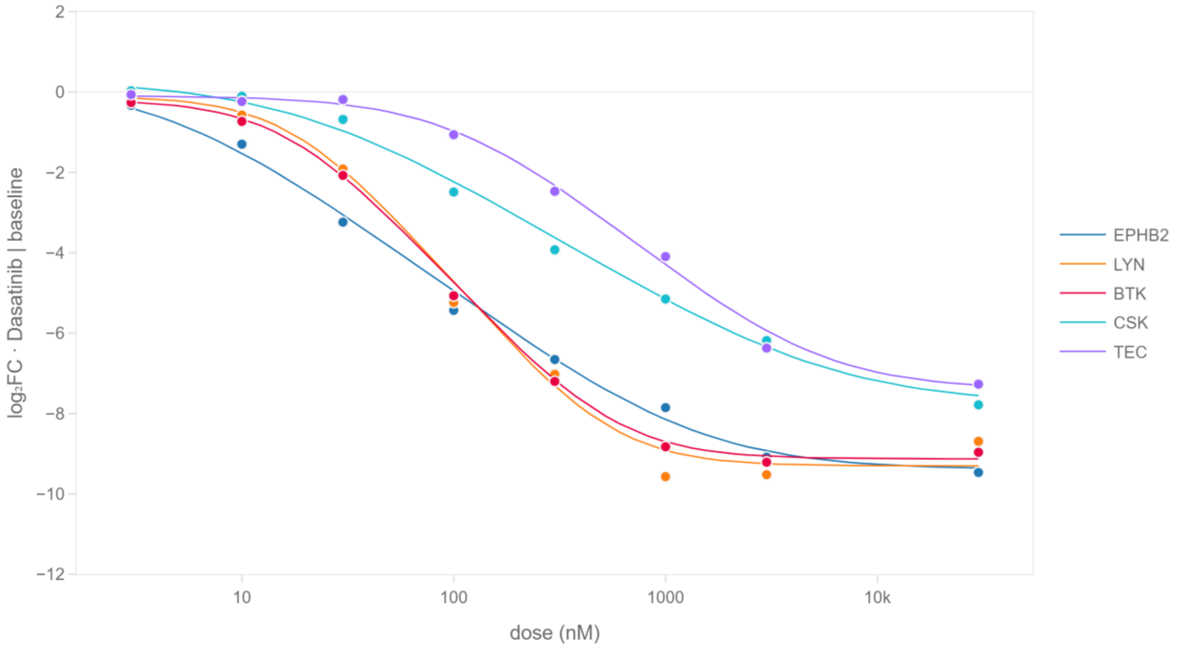

**Outputs (Afatinib):**

The same 5 proteins did not show dose-response in Afatinib treatment.

P29323 - EPHB2_HUMAN - Ephrin type-B receptor 2 – CurveCurator

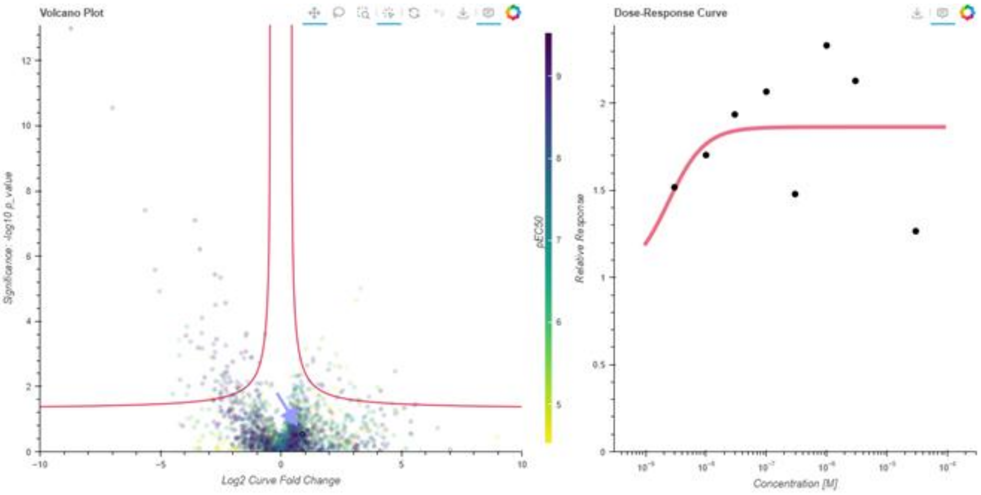


P07948 - LYN_HUMAN – Protein Tyrosine-protein kinase Lyn – CurveCurator~

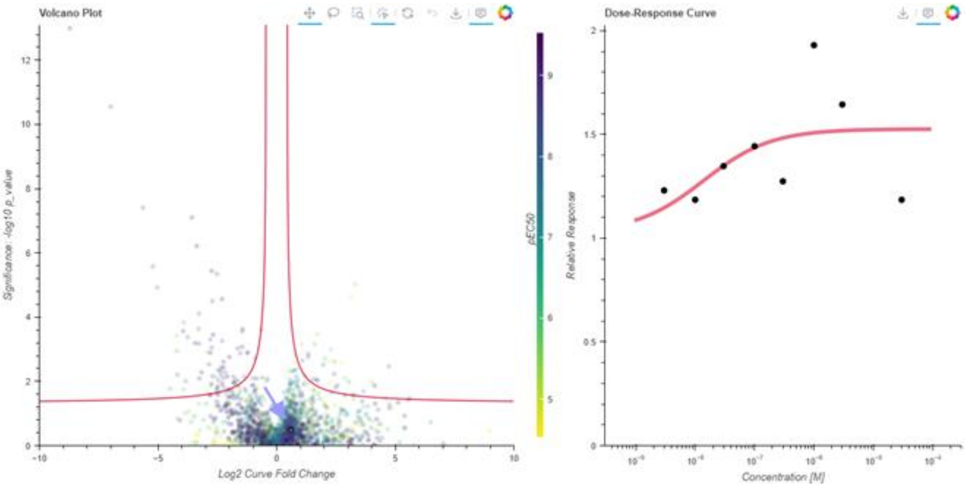

### Q06187 - BTK_HUMAN - Protein Tyrosine-protein kinase BTK – CurveCurator

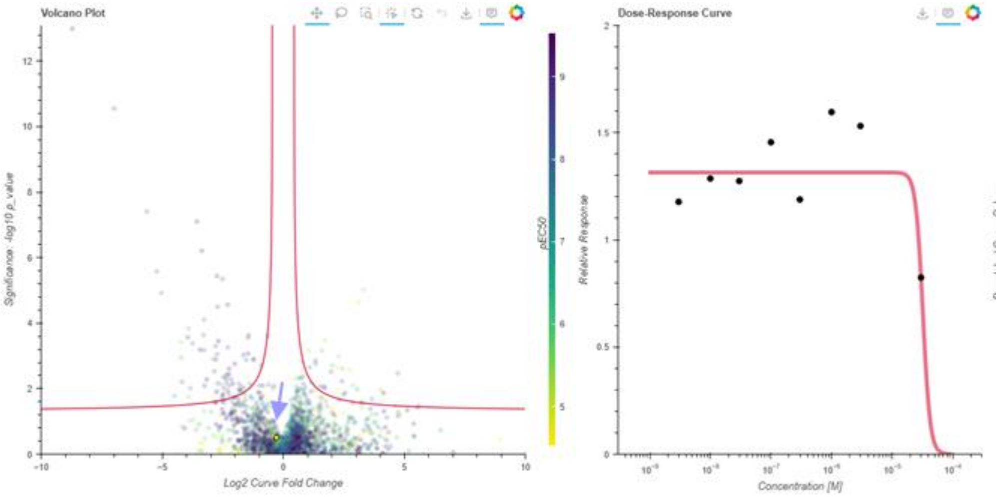



### P41240 - CSK_HUMAN – Protein Tyrosine-protein kinase CSK – CurveCurator

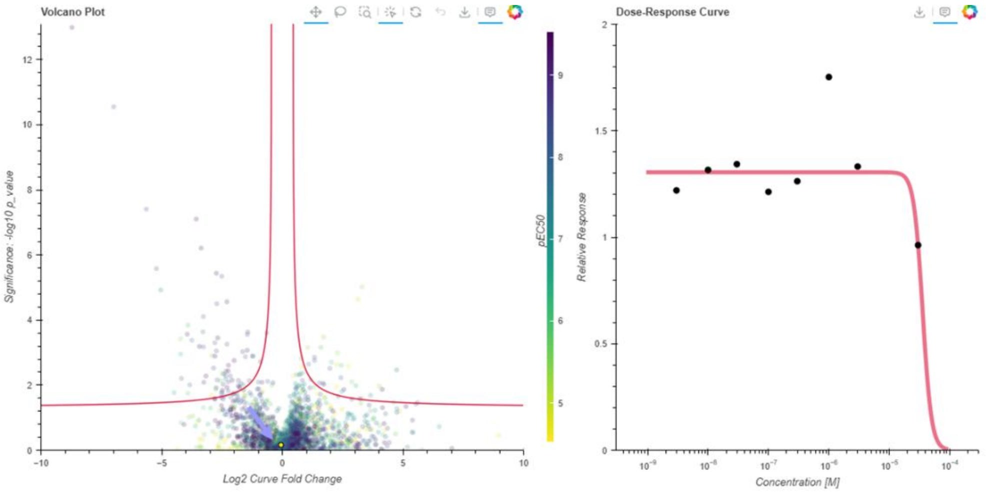

### P42680 - TEC_HUMAN – Protein Tyrosine-protein kinase Tec – CurveCurator

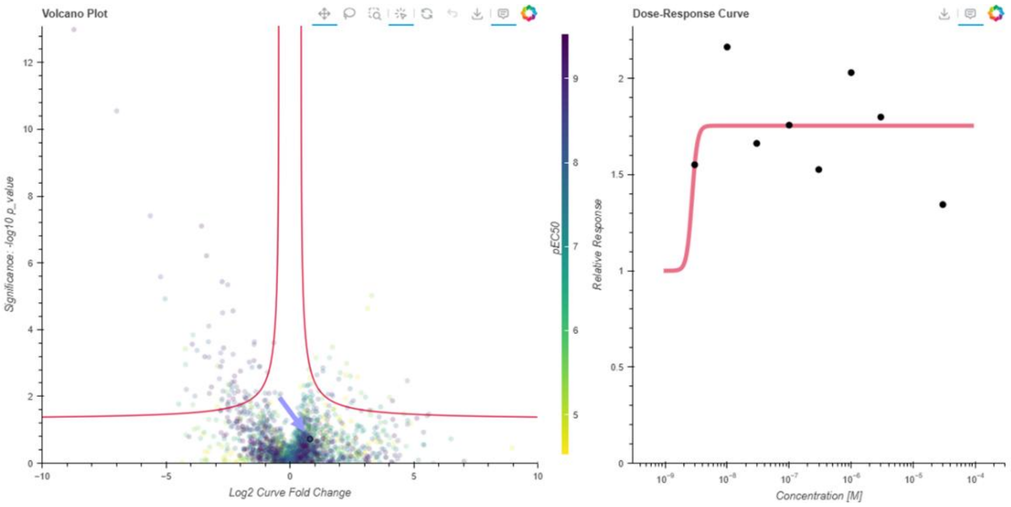



### EPHB2, LYN, BTK, CSK, TEC - ProteomeFlow

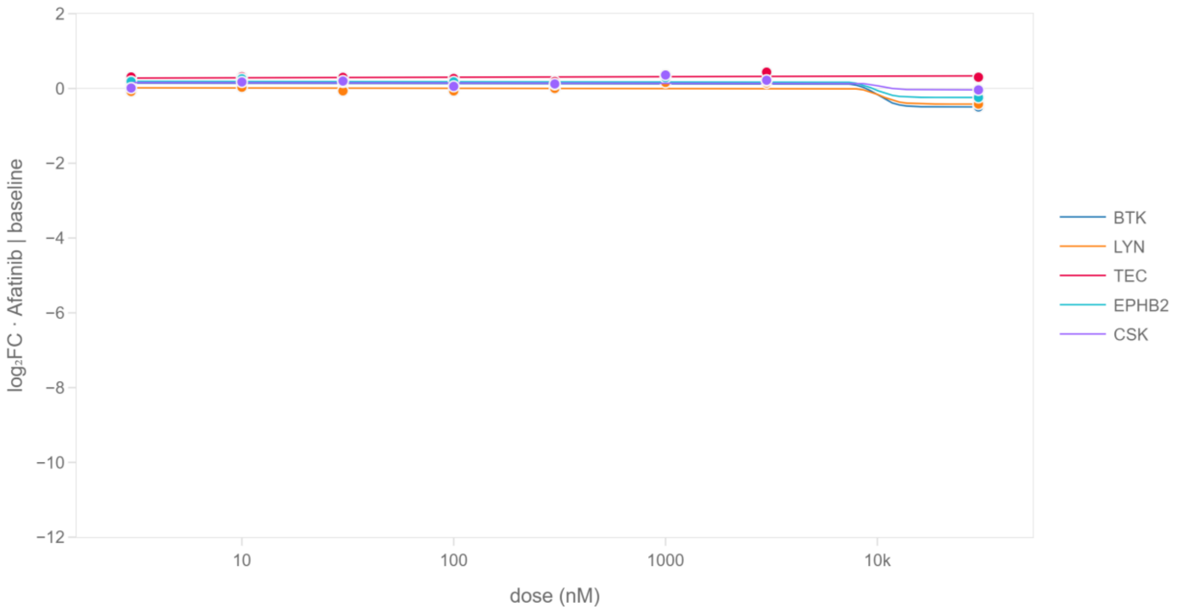

### References


(1) The UniProt Consortium; Bateman, A.; Martin, M.-J.; Orchard, S.; Magrane, M.; Adesina, A.; Ahmad, S.; Bowler-Barnett, E. H.; Bye-A-Jee, H.; Carpentier, D.; Denny, P.; Fan, J.; Garmiri, P.; Gonzales, L. J. D. C.; Hussein, A.; Ignatchenko, A.; Insana, G.; Ishtiaq, R.; Joshi, V.; Jyothi, D.; Kandasaamy, S.; Lock, A.; Luciani, A.; Luo, J.; Lussi, Y.; Marin, J. S. M.; Raposo, P.; Rice, D. L.; Santos, R.; Speretta, E.; Stephenson, J.; Totoo, P.; Tyagi, N.; Urakova, N.; Vasudev, P.; Warner, K.; Wijerathne, S.; Yu, C. W.-H.; Zaru, R.; Bridge, A. J.; Aimo, L.; Argoud-Puy, G.; Auchincloss, A. H.; Axelsen, K. B.; Bansal, P.; Baratin, D.; Batista Neto, T. M.; Blatter, M.-C.; Bolleman, J. T.; Boutet, E.; Breuza, L.; Gil, B. C.; Casals-Casas, C.; Echioukh, K. C.; Coudert, E.; Cuche, B.; De Castro, E.; Estreicher, A.; Famiglietti, M. L.; Feuermann, M.; Gasteiger, E.; Gaudet, P.; Gehant, S.; Gerritsen, V.; Gos, A.; Gruaz, N.; Hulo, C.; Hyka-Nouspikel, N.; Jungo, F.; Kerhornou, A.; Mercier, P. L.; Lieberherr, D.; Masson, P.; Morgat, A.; Paesano, S.; Pedruzzi, I.; Pilbout, S.; Pourcel, L.; Poux, S.; Pozzato, M.; Pruess, M.; Redaschi, N.; Rivoire, C.; Sigrist, C. J. A.; Sonesson, K.; Sundaram, S.; Sveshnikova, A.; Wu, C. H.; Arighi, C. N.; Chen, C.; Chen, Y.; Huang, H.; Laiho, K.; Lehvaslaiho, M.; McGarvey, P.; Natale, D. A.; Ross, K.; Vinayaka, C. R.; Wang, Y.; Zhang, J. UniProt: The Universal Protein Knowledgebase in 2025. *Nucleic Acids Res.* **2025**, *53* (D1), D609–D617. https://doi.org/10.1093/nar/gkae1010

(2) Schoch, C. L.; Ciufo, S.; Domrachev, M.; Hotton, C. L.; Kannan, S.; Khovanskaya, R.; Leipe, D.; Mcveigh, R.; O’Neill, K.; Robbertse, B.; Sharma, S.; Soussov, V.; Sullivan, J. P.; Sun, L.; Turner, S.; Karsch-Mizrachi, I. NCBI Taxonomy: A Comprehensive Update on Curation, Resources and Tools. *Database* **2020**, *2020*, baaa062. https://doi.org/10.1093/database/baaa062

(3) Ashburner, M.; Ball, C. A.; Blake, J. A.; Botstein, D.; Butler, H.; Cherry, J. M.; Davis, A. P.; Dolinski, K.; Dwight, S. S.; Eppig, J. T.; Harris, M. A.; Hill, D. P.; Issel-Tarver, L.; Kasarskis, A.; Lewis, S.; Matese, J. C.; Richardson, J. E.; Ringwald, M.; Rubin, G. M.; Sherlock, G. Gene Ontology: Tool for the Unification of Biology. *Nat. Genet.* **2000**, *25* (1), 25–29. https://doi.org/10.1038/75556

(4) The Gene Ontology Consortium; Aleksander, S. A.; Balhoff, J.; Carbon, S.; Cherry, J. M.; Drabkin, H. J.; Ebert, D.; Feuermann, M.; Gaudet, P.; Harris, N. L.; Hill, D. P.; Lee,

R.; Mi, H.; Moxon, S.; Mungall, C. J.; Muruganugan, A.; Mushayahama, T.; Sternberg, P. W.; Thomas, P. D.; Van Auken, K.; Ramsey, J.; Siegele, D. A.; Chisholm, R. L.; Fey, P.; Aspromonte, M. C.; Nugnes, M. V.; Quaglia, F.; Tosatto, S.; Giglio, M.; Nadendla, S.; Antonazzo, G.; Attrill, H.; Dos Santos, G.; Marygold, S.; Strelets, V.; Tabone, C. J.; Thurmond, J.; Zhou, P.; Ahmed, S. H.; Asanitthong, P.; Luna Buitrago, D.; Erdol, M. N.; Gage, M. C.; Ali Kadhum, M.; Li, K. Y. C.; Long, M.; Michalak, A.; Pesala, A.; Pritazahra, A.; Saverimuttu, S. C. C.; Su, R.; Thurlow, K. E.; Lovering, R. C.; Logie, C.; Oliferenko, S.; Blake, J.; Christie, K.; Corbani, L.; Dolan, M. E.; Drabkin, H. J.; Hill, D. P.; Ni, L.; Sitnikov, D.; Smith, C.; Cuzick, A.; Seager, J.; Cooper, L.; Elser, J.; Jaiswal, P.; Gupta, P.; Jaiswal, P.; Naithani, S.; Lera-Ramirez, M.; Rutherford, K.; Wood, V.; De Pons, J. L.; Dwinell, M. R.; Hayman, G. T.; Kaldunski, M. L.; Kwitek, A. E.; Laulederkind, S. J. F.; Tutaj, M. A.; Vedi, M.; Wang, S.-J.; D’Eustachio, P.; Aimo, L.; Axelsen, K.; Bridge, A.; Hyka-Nouspikel, N.; Morgat, A.; Aleksander, S. A.; Cherry, J. M.; Engel, S. R.; Karra, K.; Miyasato, S. R.; Nash, R. S.; Skrzypek, M. S.; Weng, S.; Wong, E. D.; Bakker, E.; Berardini, T. Z.; Reiser, L.; Auchincloss, A.; Axelsen, K.; Argoud-Puy, G.; Blatter, M.-C.; Boutet, E.; Breuza, L.; Bridge, A.; Casals-Casas, C.; Coudert, E.; Estreicher, A.; Livia Famiglietti, M.; Feuermann, M.; Gos, A.; Gruaz-Gumowski, N.; Hulo, C.; Hyka-Nouspikel, N.; Jungo, F.; Le Mercier, P.; Lieberherr, D.; Masson, P.; Morgat, A.; Pedruzzi, I.; Pourcel, L.; Poux, S.; Rivoire, C.; Sundaram, S.; Bateman, A.; Bowler-Barnett, E.; Bye-A-Jee, H.; Denny, P.; Ignatchenko, A.; Ishtiaq, R.; Lock, A.; Lussi, Y.; Magrane, M.; Martin, M. J.; Orchard, S.; Raposo, P.; Speretta, E.; Tyagi, N.; Warner, K.; Zaru, R.; Diehl, A. D.; Lee, R.; Chan, J.; Diamantakis, S.; Raciti, D.; Zarowiecki, M.; Fisher, M.; James-Zorn, C.; Ponferrada, V.; Zorn, A.; Ramachandran, S.; Ruzicka, L.; Westerfield, M.; Aleksander, S. A.; Balhoff, J.; Carbon, S.; Cherry, J. M.; Drabkin, H. J.; Ebert, D.; Feuermann, M.; Gaudet, P.; Harris, N. L.; Hill, D. P.; Lee, R.; Mi, H.; Moxon, S.; Mungall, C. J.; Muruganugan, A.; Mushayahama, T.; Sternberg, P. W.; Thomas, P. D.; Van Auken, K.; Ramsey, J.; Siegele, D. A.; Chisholm, R. L.; Fey, P.; Aspromonte, M. C.; Nugnes, M. V.; Quaglia, F.; Tosatto, S.; Giglio, M.; Nadendla, S.; Antonazzo, G.; Attrill, H.; Dos Santos, G.; Marygold, S.; Strelets, V.; Tabone, C. J.; Thurmond, J.; Zhou, P.; Ahmed, S. H.; Asanitthong, P.; Luna Buitrago, D.; Erdol, M. N.; Gage, M. C.; Ali Kadhum, M.; Li, K. Y. C.; Long, M.; Michalak, A.; Pesala, A.; Pritazahra, A.; Saverimuttu, S. C. C.; Su, R.; Thurlow, K. E.; Lovering, R. C.; Logie, C.; Oliferenko, S.; Blake, J.; Christie, K.; Corbani, L.; Dolan, M. E.; Drabkin, H. J.; Hill, D. P.; Ni, L.; Sitnikov,

D.; Smith, C.; Cuzick, A.; Seager, J.; Cooper, L.; Elser, J.; Jaiswal, P.; Gupta, P.; Jaiswal, P.; Naithani, S.; Lera-Ramirez, M.; Rutherford, K.; Wood, V.; De Pons, J. L.; Dwinell, M. R.; Hayman, G. T.; Kaldunski, M. L.; Kwitek, A. E.; Laulederkind, S. J. F.; Tutaj, M. A.; Vedi, M.; Wang, S.-J.; D’Eustachio, P.; Aimo, L.; Axelsen, K.; Bridge, A.; Hyka-Nouspikel, N.; Morgat, A.; Aleksander, S. A.; Cherry, J. M.; Engel, S. R.; Karra, K.; Miyasato, S. R.; Nash, R. S.; Skrzypek, M. S.; Weng, S.; Wong, E. D.; Bakker, E.; Berardini, T. Z.; Reiser, L.; Auchincloss, A.; Axelsen, K.; Argoud-Puy, G.; Blatter, M.-C.; Boutet, E.; Breuza, L.; Bridge, A.; Casals-Casas, C.; Coudert, E.; Estreicher, A.; Livia Famiglietti, M.; Feuermann, M.; Gos, A.; Gruaz-Gumowski, N.; Hulo, C.; Hyka-Nouspikel, N.; Jungo, F.; Le Mercier, P.; Lieberherr, D.; Masson, P.; Morgat, A.; Pedruzzi, I.; Pourcel, L.; Poux, S.; Rivoire, C.; Sundaram, S.; Bateman, A.; Bowler-Barnett, E.; Bye-A-Jee, H.; Denny, P.; Ignatchenko, A.; Ishtiaq, R.; Lock, A.; Lussi, Y.; Magrane, M.; Martin, M. J.; Orchard, S.; Raposo, P.; Speretta, E.; Tyagi, N.; Warner, K.; Zaru, R.; Diehl, A. D.; Lee, R.; Chan, J.; Diamantakis, S.; Raciti, D.; Zarowiecki, M.; Fisher, M.; James-Zorn, C.; Ponferrada, V.; Zorn, A.; Ramachandran, S.; Ruzicka, L.; Westerfield, M. The Gene Ontology Knowledgebase in 2023. *GENETICS* **2023**, *224* (1), iyad031. https://doi.org/10.1093/genetics/iyad031

(5) Galperin, M. Y.; Wolf, Y. I.; Makarova, K. S.; Vera Alvarez, R.; Landsman, D.; Koonin, E. V. COG Database Update: Focus on Microbial Diversity, Model Organisms, and Widespread Pathogens. *Nucleic Acids Res.* **2021**, *49* (D1), D274–D281. https://doi.org/10.1093/nar/gkaa1018

(6) Galperin, M. Y.; Vera Alvarez, R.; Karamycheva, S.; Makarova, K. S.; Wolf, Y. I.; Landsman, D.; Koonin, E. V. COG Database Update 2024. *Nucleic Acids Res.* **2025**, *53* (D1), D356–D363. https://doi.org/10.1093/nar/gkae983

(7) Tatusov, R. L.; Fedorova, N. D.; Jackson, J. D.; Jacobs, A. R.; Kiryutin, B.; Koonin, E. V.; Krylov, D. M.; Mazumder, R.; Mekhedov, S. L.; Nikolskaya, A. N.; Rao, B. S.; Smirnov, S.; Sverdlov, A. V.; Vasudevan, S.; Wolf, Y. I.; Yin, J. J.; Natale, D. A. The COG Database: An Updated Version Includes Eukaryotes. *BMC Bioinformatics* **2003**, *4* (1), 41. https://doi.org/10.1186/1471-2105-4-41

(8) Subramanian, A.; Tamayo, P.; Mootha, V. K.; Mukherjee, S.; Ebert, B. L.; Gillette, M. A.; Paulovich, A.; Pomeroy, S. L.; Golub, T. R.; Lander, E. S.; Mesirov, J. P. Gene Set Enrichment Analysis: A Knowledge-Based Approach for Interpreting Genome-Wide

Expression Profiles. *Proc. Natl. Acad. Sci.* **2005**, *102* (43), 15545–15550. https://doi.org/10.1073/pnas.0506580102

(17) Klaeger, S.; Heinzlmeir, S.; Wilhelm, M.; Polzer, H.; Vick, B.; Koenig, P.-A.; Reinecke, M.; Ruprecht, B.; Petzoldt, S.; Meng, C.; Zecha, J.; Reiter, K.; Qiao, H.; Helm, D.; Koch, H.; Schoof, M.; Canevari, G.; Casale, E.; Depaolini, S. R.; Feuchtinger, A.; Wu, Z.; Schmidt, T.; Rueckert, L.; Becker, W.; Huenges, J.; Garz, A.-K.; Gohlke, B.-O.; Zolg, D.

P.; Kayser, G.; Vooder, T.; Preissner, R.; Hahne, H.; Tõnisson, N.; Kramer, K.; Götze, K.; Bassermann, F.; Schlegl, J.; Ehrlich, H.-C.; Aiche, S.; Walch, A.; Greif, P. A.; Schneider, S.; Felder, E. R.; Ruland, J.; Médard, G.; Jeremias, I.; Spiekermann, K.; Kuster, B. The Target Landscape of Clinical Kinase Drugs. *Science* **2017**, *358* (6367), eaan4368. https://doi.org/10.1126/science.aan4368
