## Supplementary material for "ProteomeFlow: Interactive Visual Analysis of Multi-factor Proteomics Data": ProteomeFlow Tutorial

Version 1.0

Proteome Flow

### Index



- Index ... 1
- 1. Introduction and Overview ... 3
- 2. Download and Installation ... 5
- 3. GUI Overview ... 6
  - 3.1. Landing page ... 6
  - 3.2. Workflow Canvas (Data Processing and Clean-up) ... 6
  - 3.3. Results Dashboard ... 8
- 4. Loading Data ... 9
- 5. Processing Nodes ... 22
  - 5.1. Processing – Clean Data ... 22
  - 5.2. Processing – Comparison ... 29
- 6. Visualization Nodes ... 33
  - 6.1. QC Visualizations ... 33
    - 6.1.1. Visualizing the plots ... 36
    - 6.1.2. Heatmap ... 43
    - 6.1.3. Bar ... 44
    - 6.1.4. Cluster (PCA) ... 44
    - 6.1.5. QC ... 45
    - 6.1.6. Correlation ... 45
    - 6.1.7. Venn Diagram and UpSet Plot ... 46
    - 6.1.8. Data Table ... 46
  - 6.2. Comparison Visualizations ... 47
    - 6.2.1. Volcano ... 50
    - 6.2.2. Heatmap ... 52
    - 6.2.3. Scatter ... 53
    - 6.2.4. MA Plot ... 53
    - 6.2.5. Dose-response ... 54
    - 6.2.6. Bubble ... 56
    - 6.2.7. Enrichment and Enrichment Map ... 57
    - 6.2.8. Venn Diagram and UpSet Plot ... 58
    - 6.2.9. STRING Network ... 59
    - 6.2.10. Data table ... 59

- 7. Contrasts ... 60
  - 7.1. Contrasts – Processing Node ... 60
  - 7.2. Contrasts – Visualization Node ... 62
    - 7.2.1. Scatter ... 62
    - 7.2.2. Dose-response ... 62
    - 7.2.3. Dumbbell ... 63
    - 7.2.4. Data table ... 64
- 8. Highlight Genes ... 65
  - 8.1. Directly type your proteins of interest ... 66
  - 8.2. Picking directly from a plot ... 70
  - 8.3. Selecting from Go terms ... 73
- 9. Additional Tools and Tips ... 77
  - 9.1. Alternative to Node-based Pipeline ... 77
  - 9.2. Node Grouping and Workspace Tidying ... 81
  - 9.3. Workspace Customization ... 84
  - 9.4. Defining default customization for new plots ... 88
  - 9.5. User Guide ... 89
  - 9.6. Interactive Tutorial ... 91
  - 9.7. Export Settings ... 92
  - 9.8. Keeping up with the latest version of ProteomeFlow ... 93

### 1. Introduction and Overview

ProteomeFlow is proteomics tool that allows you visualize your data, perform downstream “post-search” data processing and create “ready-to-publish” figures.

The software presents a clean and intuitive interface split into two main workspaces, the workflow canvas and the Results dashboard.

The workflow canvas is where you build your pipeline of loading data, setting up your downstream processing options and visualization preferences. It is built like a node tree, where most nodes will guide you through the process with visual prompts. The picture below shows an example of a node tree in the workflow canvas.

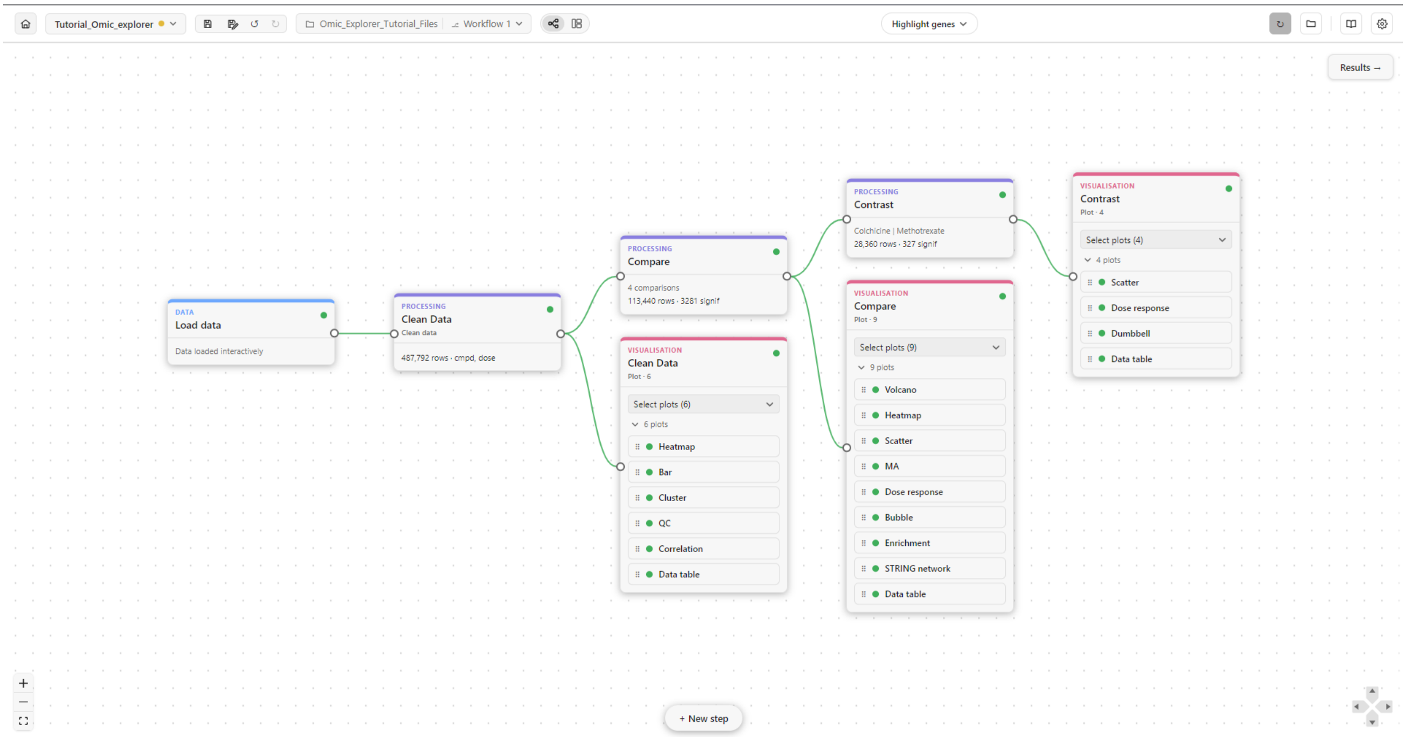

The Results dashboard is where you will find the visualization of the data you prepared in your node tree. You will have your visualizations split into tabs, separating your data exploration and QC plots from the differential analysis and contrast plots. The plots are fully customizable and offer many of the common options used in the proteomics field.

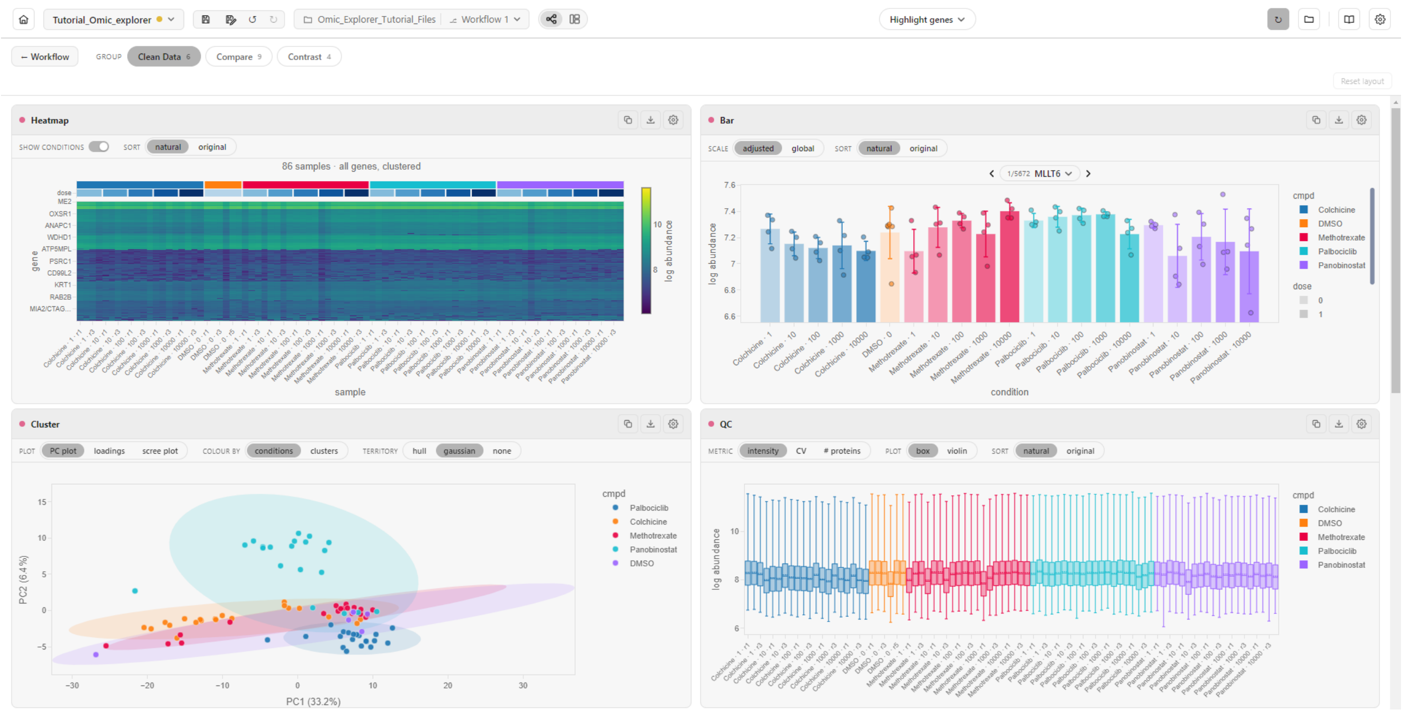


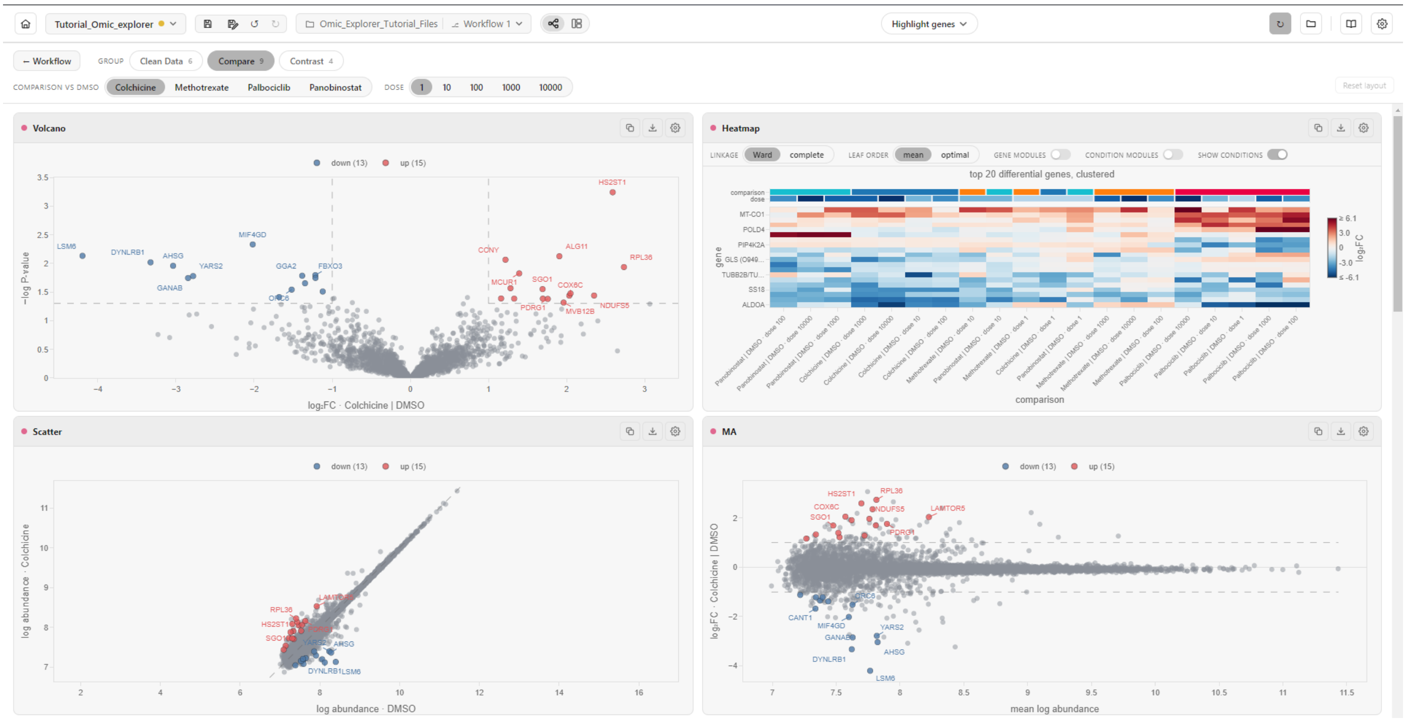

### 2. Download and Installation

You can find ProteomeFlow either on its website (https://yjzhng.github.io/open-bioware/apps/ProteomeFlow/) or in its Github directory (https://github.com/yjzhng/ProteomeFlow).

The “About” section within ProteomeFlow provides direct links to both websites.

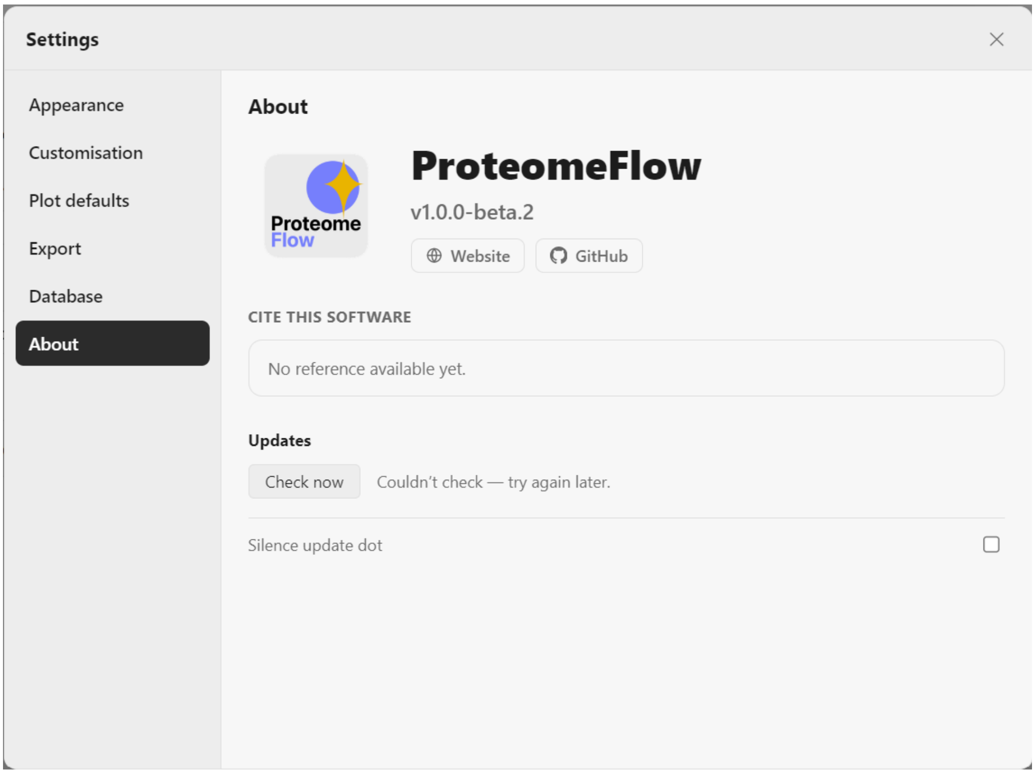

### 3. GUI Overview

ProteomeFlow has a simple and intuitive GUI which encompasses the many useful features present in the software. In this section we describe an overview of how the different windows look and how you can navigate the different panels. We will use an example that already has the data loaded. We will dive further into how to perform the data loading and analysis in the following sections. The software can be used mainly in three distinct windows: (1) the landing page, (1) the workflow canvas, and (3) the results dashboard.

#### 3.1. Landing page

This is the landing page of ProteomeFlow. Here you can create a new project or load previous projects. You last project will be highlighted, together with other previous projects underneath (not present in the screenshot above). In addition to this a few other options as shown below:

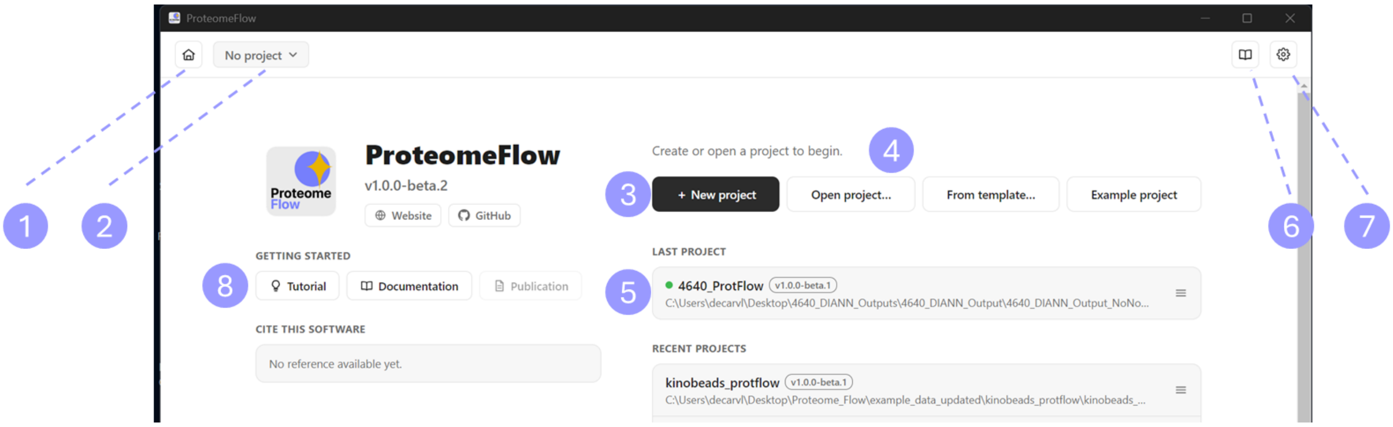


1. Home button: click to return to the home screen
2. Project Selection
3. Create new project
4. Open existing project
5. Quick access to recent projects
6. In-sofware user guide and quick-start tutorial
7. Settings (includes changes in layout, default plot customization choices, export options, appearance, including dark mode and an “About” section).
8. Quick access to tutorial, documentation and publication information.

#### 3.2. Workflow Canvas (Data Processing and Clean-up)

This is where you will set up and perform the bulk of data processing and clean-up. This includes loading the data and configuring sample grouping, performing basic data clean-up steps like log-transform, removal of missing data and imputation. Comparisons can be setup for differential analysis, in addition to many other visualization options covering QC and data exploration.

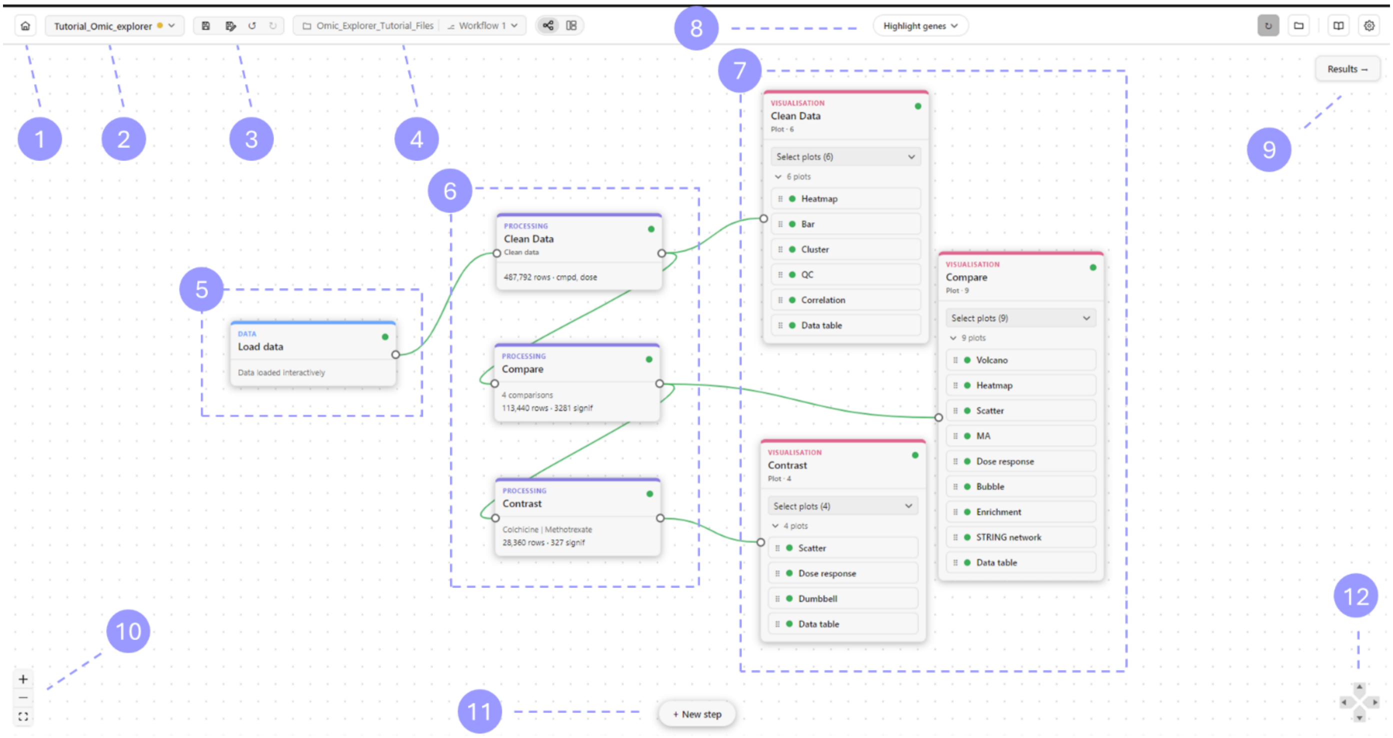


1. Home Button
2. Project Selection
3. Save options/return to previous step/move to next step
4. Selection of project and input data folder
5. Load Data Node
6. Processing/Comparison/Contrast Nodes
7. Visualization Nodes
8. Highlight genes – selection of genes of interest for visualization highlighting
9. Change to Results Window
10. Zoom In/Out/Reset
11. Add new step/node
12. Move buttons

##### 3.3. Results Dashboard

The visualizations you select in the workflow canvas will be displayed in the Results dashboard. These are split between QC/data exploration visualizations and comparison-based visualizations (like volcano plots):

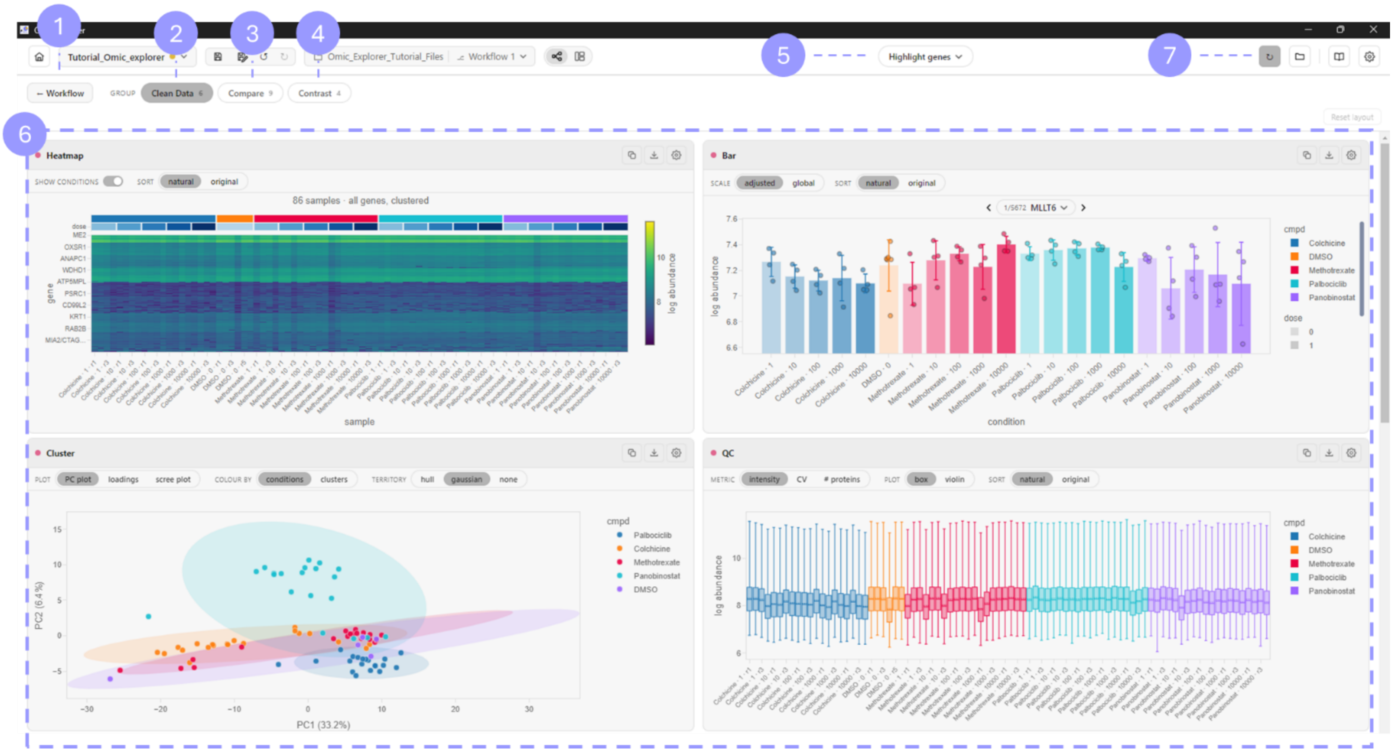


1. Return to Workflow canvas
2. “Clean Data” section shows the QC and data exploration visualizations;
3. “Compare” section shows the visualizations related to a specific set-up comparison;
4. “Contrast” section shows the visualizations related to a specific set-up contrast;
5. Highlight genes – selection of genes of interest for visualization highlighting;
6. Visualizations
7. Refresh button/Reprocessing – updates the visualizations if changes are made in the workflow window;

### 4. Loading Data

One of the main features of ProteomeFlow is the interactive data loading interface. This functionality allows you to quickly load your data from diverse proteomics search software and define grouping of samples easily, without requiring separate experimental design files or coding knowledge.

In this tutorial, we will use a truncated dataset from the DecryptE publication (https://doi.org/10.1038/s41587-024-02218-y).

This truncated dataset has 86 samples. These samples represent 4 compounds, tested in 5 doses, with each compound-dose sample having 4 replicates. In addition to these 80 samples, there are 6 DMSO control samples. Importantly, this data was searched using MaxQuant. Below, a snapshot of part of this data is shown. In this section we will explore the different ways to import data into ProteomeFlow.

| Majority p | Peptide cc | Protein na | Gene nam | Reverse | LFQ Intens | LFQ Intens | LFQ Intens | LFQ Intens | LFQ Intens | LFQ Intens | LFQ Intens | LFQ Intens | LFQ Intens | LFQ Intens | LFQ Intens | LFQ Intens | LFQ Intens | LFQ Intens | LFQ Intens |
|---|---|---|---|---|---|---|---|---|---|---|---|---|---|---|---|---|---|---|---|
| P55198 | 4 | Protein AF | MLLT6 | | 20840488 | 22417988 | 25543375 | 22936810 | 0 | 23441298 | 11043636 | 0 | 8198856 | 15994385 | 17496150 | 17660753 | 10561284 | 16416590 | 11136729 |
| P50402 | 8 | Emerin | EMD | | 4.98E+08 | 5.74E+08 | 5.61E+08 | 7.04E+08 | 6.65E+08 | 5.12E+08 | 3.07E+08 | 2.66E+08 | 3.06E+08 | 3.6E+08 | 4.15E+08 | 3.49E+08 | 2.84E+08 | 3.44E+08 | 2.76E+08 |
| Q6P1R3-3; | 2;2;1 | Isoform 3 | MSANTD2 | | 0 | 0 | 0 | 0 | 0 | 0 | 0 | 0 | 0 | 0 | 0 | 0 | 0 | 0 | 0 |
| P13645 | 8 | Keratin, ty | KRT10 | | 27856105 | 0 | 38570115 | 46677580 | 0 | 31077071 | 13694534 | 36668848 | 87167182 | 22295094 | 44821311 | 28622598 | 18781013 | 93327502 | 23793103 |
| P0DJ93 | 1 | Small inte | SMIM13 | | 0 | 0 | 0 | 0 | 0 | 0 | 0 | 0 | 0 | 0 | 0 | 0 | 0 | 0 | 0 |
| Q8NHG8 | 3 | E3 ubiquit | ZNRF2 | | 0 | 72268775 | 0 | 0 | 0 | 0 | 55329697 | 0 | 0 | 67946143 | 63391330 | 62028169 | 0 | 0 | 0 |
| Q14684-2; | 18;18 | Isoform 2 | RRP1B | | 7.04E+08 | 7.61E+08 | 7.83E+08 | 8.67E+08 | 6.47E+08 | 8.39E+08 | 3.47E+08 | 3.46E+08 | 2.51E+08 | 4.81E+08 | 6.66E+08 | 5.14E+08 | 3.68E+08 | 4.66E+08 | 2.74E+08 |
| O14497;O | 36;33;31 | AT-rich int | ARID1A | | 1.31E+09 | 1.33E+09 | 1.29E+09 | 1.46E+09 | 1.48E+09 | 1.4E+09 | 9.45E+08 | 9.73E+08 | 7.48E+08 | 1.2E+09 | 1.3E+09 | 1.16E+09 | 9.15E+08 | 1.23E+09 | 8.17E+08 |
| P23368;P2 | 13;11 | NAD-depe | ME2 | | 4.32E+09 | 4.27E+09 | 4.19E+09 | 4.74E+09 | 4.52E+09 | 4.45E+09 | 2.83E+09 | 3.2E+09 | 2.29E+09 | 3.84E+09 | 4.21E+09 | 4.06E+09 | 2.74E+09 | 3.72E+09 | 2.57E+09 |
| Q9UGU0-2 | 23;23 | Isoform 2 | TCF20 | | 1.57E+08 | 1.63E+08 | 1.41E+08 | 1.68E+08 | 1.69E+08 | 1.9E+08 | 82328650 | 85019413 | 68023428 | 1.31E+08 | 1.58E+08 | 1.3E+08 | 1.12E+08 | 1.25E+08 | 76694555 |
| P02545-3; | 2;2;2;2 | Isoform A | LMNA | | 0 | 0 | 0 | 0 | 0 | 0 | 0 | 0 | 0 | 0 | 0 | 0 | 0 | 0 | 0 |
| Q14C86-6; | 23;23;23;2 | Isoform 6 | GAPVD1 | | 8E+08 | 9.27E+08 | 8.64E+08 | 1.01E+09 | 8.94E+08 | 8.8E+08 | 4.67E+08 | 5.28E+08 | 4.26E+08 | 6.28E+08 | 8.14E+08 | 7.24E+08 | 5.19E+08 | 6.72E+08 | 4.43E+08 |
| Q9ULV3-5; | 12;12;12;1 | Isoform 5 | CIZ1 | | 1.84E+08 | 1.83E+08 | 1.61E+08 | 2.01E+08 | 1.85E+08 | 1.82E+08 | 96597887 | 1.02E+08 | 68588678 | 1.2E+08 | 1.66E+08 | 1.29E+08 | 83878306 | 1.29E+08 | 86982038 |
| P02545-2 | 1 | Isoform C | LMNA | | 0 | 0 | 0 | 0 | 0 | 0 | 0 | 0 | 0 | 0 | 0 | 0 | 0 | 0 | 0 |
| Q96GS4 | 7 | BLOC-1-re | BORCS6 | | 1.26E+08 | 1.29E+08 | 1.4E+08 | 2.17E+08 | 1.67E+08 | 1.42E+08 | 51494732 | 86979592 | 88684830 | 1.21E+08 | 1.27E+08 | 1.23E+08 | 85835656 | 1.07E+08 | 1.01E+08 |
| Q9NXV6 | 4 | CDKN2A-i | CDKN2AIP | | 2.17E+08 | 2.21E+08 | 2.19E+08 | 2.73E+08 | 2.31E+08 | 2.12E+08 | 1.16E+08 | 1.44E+08 | 1.18E+08 | 1.63E+08 | 2.04E+08 | 1.73E+08 | 1.33E+08 | 1.79E+08 | 1.09E+08 |
| P04632 | 4 | Calpain s | CAPNS1 | | 6.21E+08 | 6.59E+08 | 6.79E+08 | 7.59E+08 | 7.87E+08 | 6.05E+08 | 5.33E+08 | 5.32E+08 | 4.06E+08 | 6.32E+08 | 5.88E+08 | 5.98E+08 | 4.14E+08 | 5.95E+08 | 4.63E+08 |
| P49247 | 10 | Ribose-5- | RPIA | | 1.74E+09 | 1.77E+09 | 1.69E+09 | 1.7E+09 | 1.7E+09 | 1.62E+09 | 1.01E+09 | 1.06E+09 | 8.28E+08 | 1.11E+09 | 1.53E+09 | 1.21E+09 | 9.45E+08 | 1.21E+09 | 8.58E+08 |
| P00492 | 5 | Hypoxant | HPRT1 | | 9.22E+08 | 9.59E+08 | 9.79E+08 | 1.34E+09 | 1.15E+09 | 1.16E+09 | 8.15E+08 | 7.71E+08 | 4.84E+08 | 1.05E+09 | 1.11E+09 | 9.77E+08 | 7.29E+08 | 8.15E+08 | 6.36E+08 |
| Q96HR8;Q | 2;1 | H/ACA rib | NAF1 | | 0 | 0 | 0 | 0 | 0 | 0 | 0 | 0 | 0 | 0 | 0 | 2.44E+08 | 0 | 0 | 0 |
| P78559;P7 | 58;57;1 | Microtubu | MAP1A;MAP1B | | 2.91E+09 | 2.97E+09 | 2.78E+09 | 3.31E+09 | 3.07E+09 | 2.91E+09 | 1.22E+09 | 1.25E+09 | 8.56E+08 | 1.56E+09 | 2.59E+09 | 1.84E+09 | 1.16E+09 | 1.51E+09 | 1.03E+09 |
| P33241;P3 | 9;7;8 | Lymphocy | LSP1 | | 3.64E+08 | 3.6E+08 | 3.82E+08 | 3.95E+08 | 3.9E+08 | 3.86E+08 | 2.02E+08 | 2.14E+08 | 1.59E+08 | 3.61E+08 | 2.72E+08 | 2.52E+08 | 1.93E+08 | 3.79E+08 | 1.81E+08 |
| Q92585 | 7 | Mastermi | MAML1 | | 52471943 | 0 | 73976019 | 75913651 | 55652868 | 56120311 | 32806270 | 32311737 | 24642163 | 38073537 | 65010280 | 39251039 | 37485045 | 55766864 | 25934779 |
| O15027-5; | 29;29;29;2 | Isoform 5 | SEC16A | | 7.72E+08 | 7.84E+08 | 7.33E+08 | 8.45E+08 | 9.14E+08 | 9.07E+08 | 4.28E+08 | 4.55E+08 | 2.86E+08 | 5.69E+08 | 7.45E+08 | 6.24E+08 | 3.83E+08 | 5.74E+08 | 4E+08 |
| Q99536;Q | 12;5;7 | Synaptic v | VAT1 | | 3.39E+09 | 3.35E+09 | 3.35E+09 | 4.16E+09 | 4.47E+09 | 3.33E+09 | 1.68E+09 | 2.08E+09 | 1.64E+09 | 2.6E+09 | 2.89E+09 | 2.43E+09 | 2.16E+09 | 2.83E+09 | 1.77E+09 |
| P61244-2; | 4;4;2;2;1;1 | Isoform 2 | MAX | | 66073511 | 66414447 | 50510153 | 53094598 | 46062903 | 63312221 | 40568139 | 26623614 | 0 | 39842404 | 47396849 | 0 | 30058113 | 0 | 0 |
| Q9P0U4-2 | 11;11 | Isoform 2 | CXXC1 | | 1.53E+08 | 1.64E+08 | 1.52E+08 | 1.87E+08 | 1.55E+08 | 1.91E+08 | 1.21E+08 | 1.2E+08 | 86654920 | 1.48E+08 | 1.55E+08 | 1.57E+08 | 1.22E+08 | 1.49E+08 | 1.18E+08 |

Start a new project. You will be prompted by the software to “Select a data folder”. Click the “Select folder…” button, navigate your computer folders and select the location of your input files.

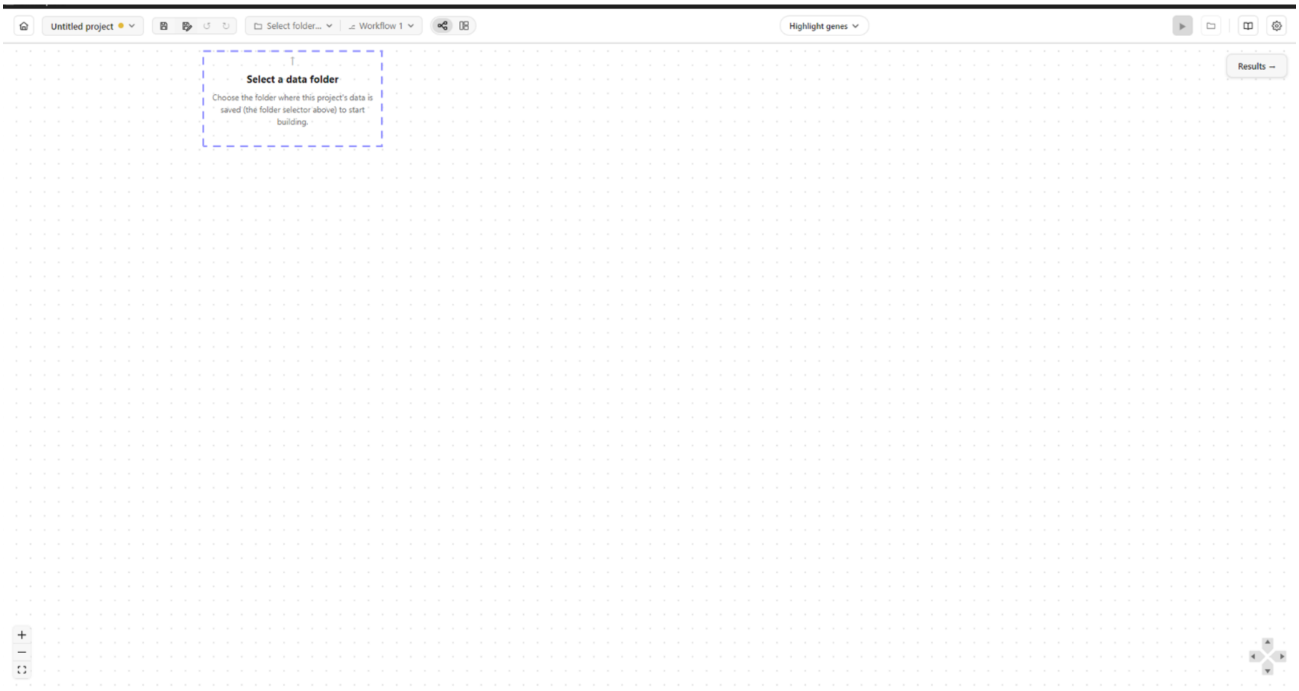

After you select your folder, the software will prompt you to start your node workflow by adding your first step. Click the new step button and then click anywhere in the workspace to add your first node.

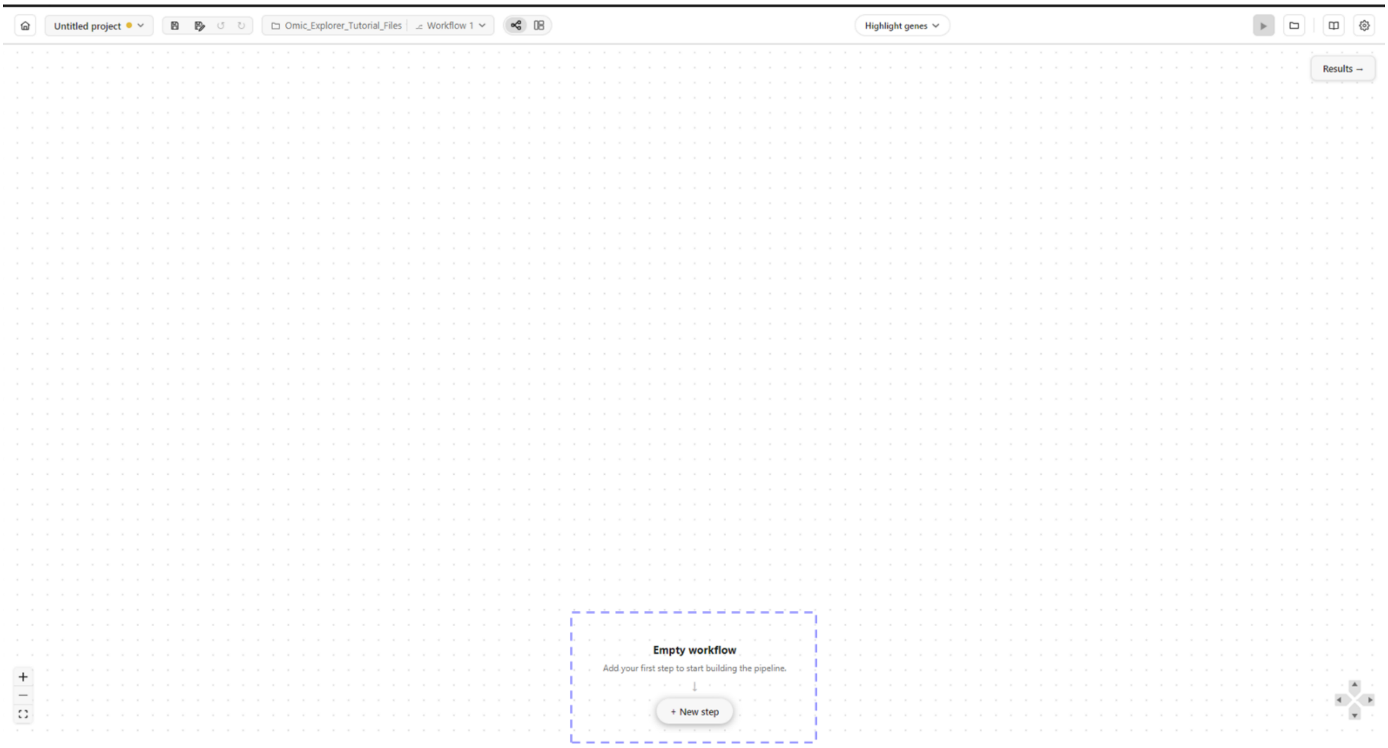


In the newly created node, click on “Data” to turn it into a “Data Load” node.

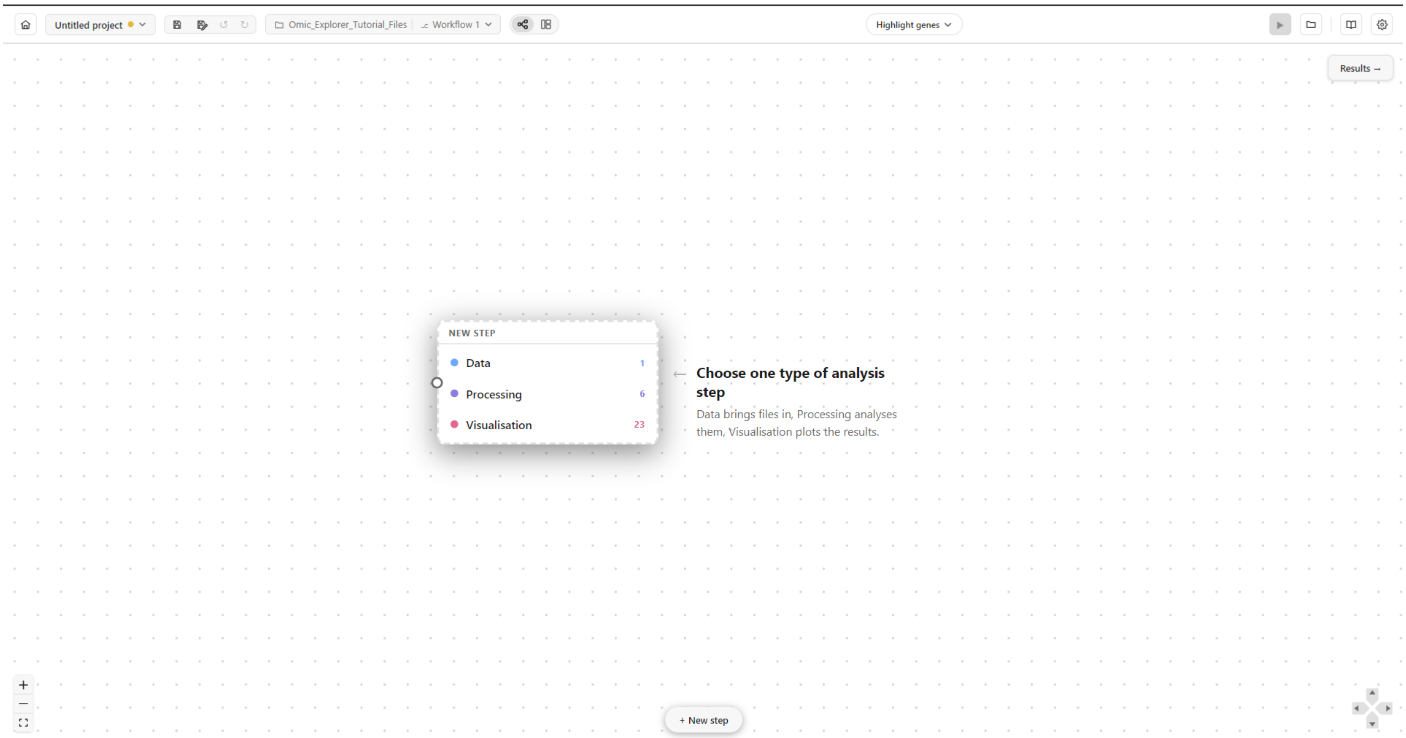

Click the new Load Data node to open a pop-up set-up window. Two import modes will be available, interactive and manual. For the sake of this tutorial, select “interactive”.

In the “input file” select your data file. It should show up if it was in the folder you selected above. If not, you can browse for your file using the “Browse…” button.

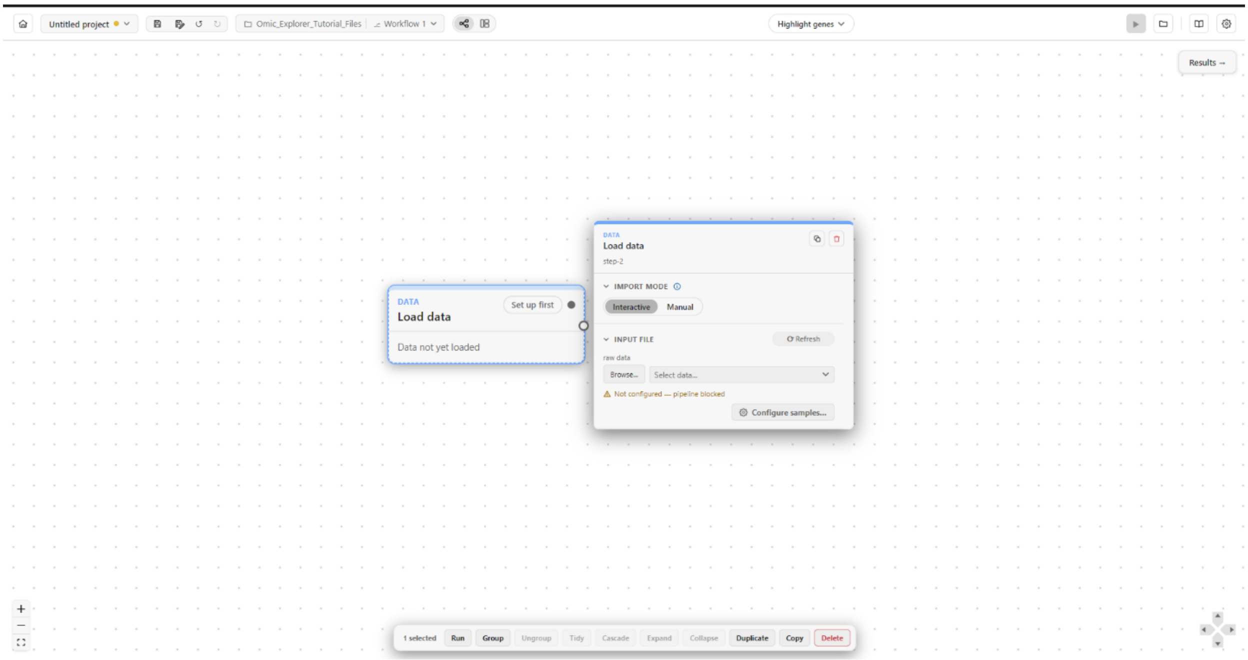


Click on “Configure Samples…”. The interactive import window should show up, giving you a preview of your data. You once again have the opportunity here to switch files in the “Data file” option.

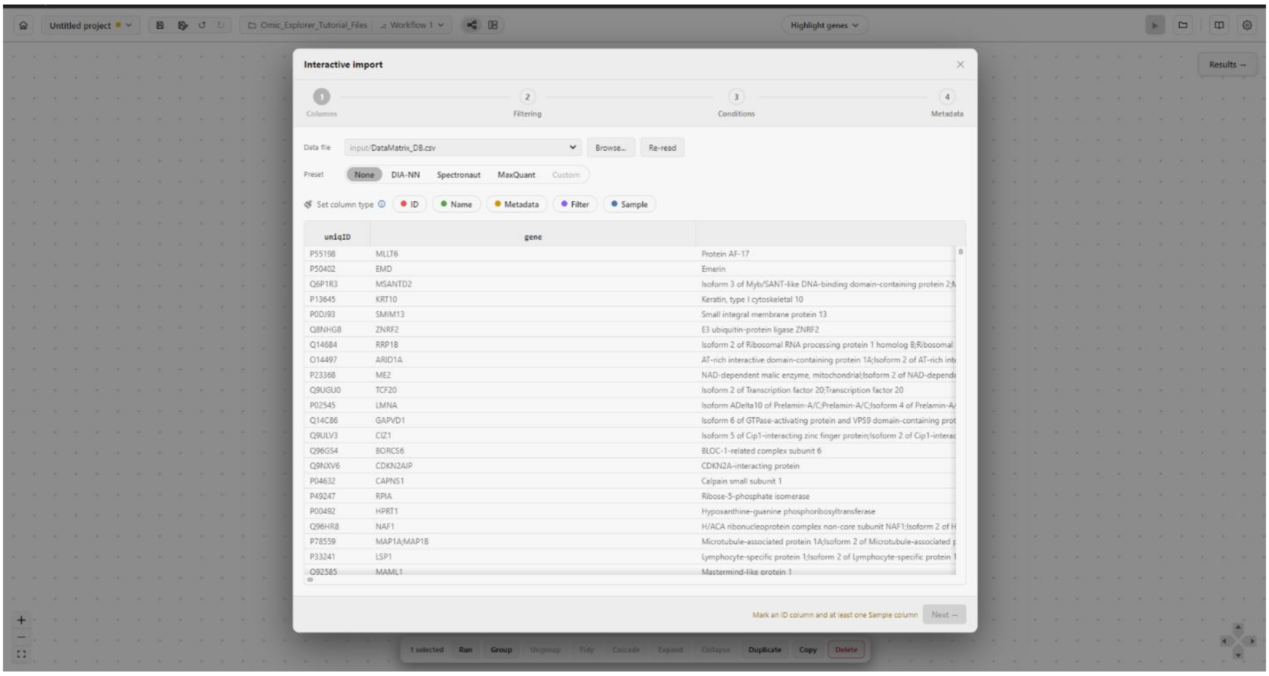


| uniqID | gene | |
| --- | --- | --- |
| P55198 | MLLT6 | Protein AF-17 |
| P50402 | EMD | Emerin |
| Q6P1R3 | MSANTD2 | Isoform 3 of Myb/SANT-like DNA-binding domain-containing protein 2;[illegible] |
| P13645 | KRT10 | Keratin, type I cytoskeletal 10 |
| P0DJ93 | SMIM13 | Small integral membrane protein 13 |
| Q8NHG8 | ZNRF2 | E3 ubiquitin-protein ligase ZNRF2 |
| Q14684 | RRP1B | Isoform 2 of Ribosomal RNA processing protein 1 homolog B;Ribosomal [illegible] |
| O14497 | ARID1A | AT-rich interactive domain-containing protein 1A;Isoform 2 of AT-rich [illegible] |
| P23368 | ME2 | NAD-dependent malic enzyme, mitochondrial;Isoform 2 of [illegible] |
| Q9UGU0 | TCF20 | Isoform 2 of Transcription factor 20;Transcription factor 20 |
| P02545 | LMNA | Isoform ADelta10 of Prelamin-A/C;Prelamin-A/C;Isoform 4 of Prelamin-A/[illegible] |
| Q14C86 | GAPVD1 | Isoform 6 of GTPase-activating protein and VPS9 domain-containing [illegible] |
| Q9ULV3 | CIZ1 | Isoform 5 of Cip1-interacting zinc finger protein;Isoform 2 of [illegible] |
| Q96GS4 | BORCS6 | BLOC-1-related complex subunit 6 |
| Q9NXV6 | CDKN2AIP | CDKN2A-interacting protein |
| P04632 | CAPNS1 | Calpain small subunit 1 |
| P49247 | RPIA | Ribose-5-phosphate isomerase |
| P00492 | HPRT1 | Hypoxanthine-guanine phosphoribosyltransferase |
| Q96HR8 | NAF1 | H/ACA ribonucleoprotein complex non-core subunit NAF1;Isoform 2 of [illegible] |
| P78559 | MAP1A;MAP1B | Microtubule-associated protein 1A;Isoform 2 of Microtubule-associated [illegible] |
| P33241 | LSP1 | Lymphocyte-specific protein 1;Isoform 2 of Lymphocyte-specific protein [illegible] |
| Q92585 | MAML1 | Mastermind-like protein 1 |

ProteomeFlow includes a few convenient presets for commonly used proteomics software like DIA-NN, Spectronaut and MaxQuant. You can also use a generic matrix of proteins and intensities and define the columns yourself. In this case, we know the data comes from a MaxQuant Output. Click the MaxQuant button in the Preset option. You should see your columns being automatically identified as “ID”, “Name”, “Metadata”, “Filter” and “Sample”.

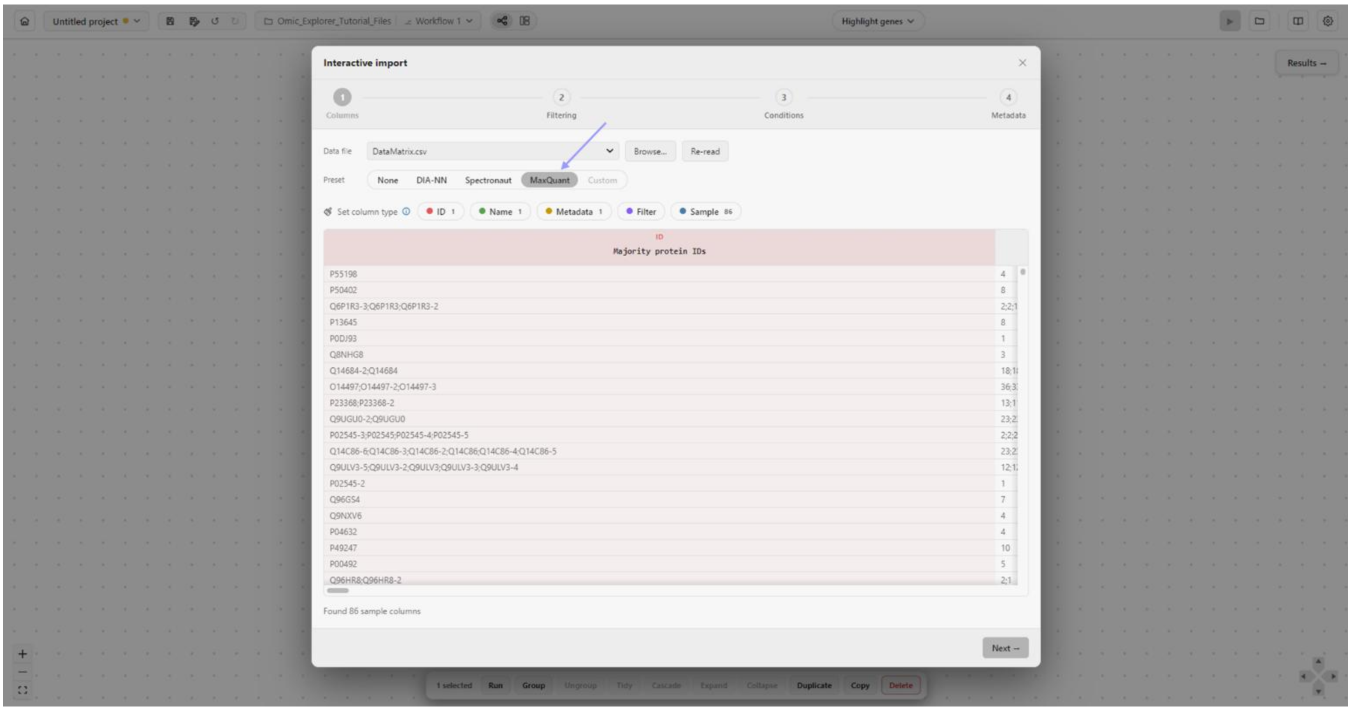


In our case, a good sanity check is noticing that the “Sample” button above the table (and the note in the bottom left corner) shows that 86 samples were identified as “Sample”, meaning 86 columns contain intensity values. After doing a quick check to see if all important information was correctly identified, click “Next” at the bottom right.

We will now define the sample grouping. The software needs to know which samples are replicates, which correspond to different doses within the same compound, among other grouping parameters. ProteomeFlow contains a tool to make this process easy. It is important that the grouping is encoded in the sample name and the different elements in the sample name to be delimited by a separator (by default, an underscore “_” is used, but this can also be a space “ “ or other symbol, which can be set up in the “separator” option).

In our current dataset, the authors used spaces as delimiters in the sample name. Start by changing the separator from an underscore (the default value) to a space if using this dataset. Otherwise, use the separator included in your sample names.

You will notice the sample names will now be divided into the different elements between the spaces.

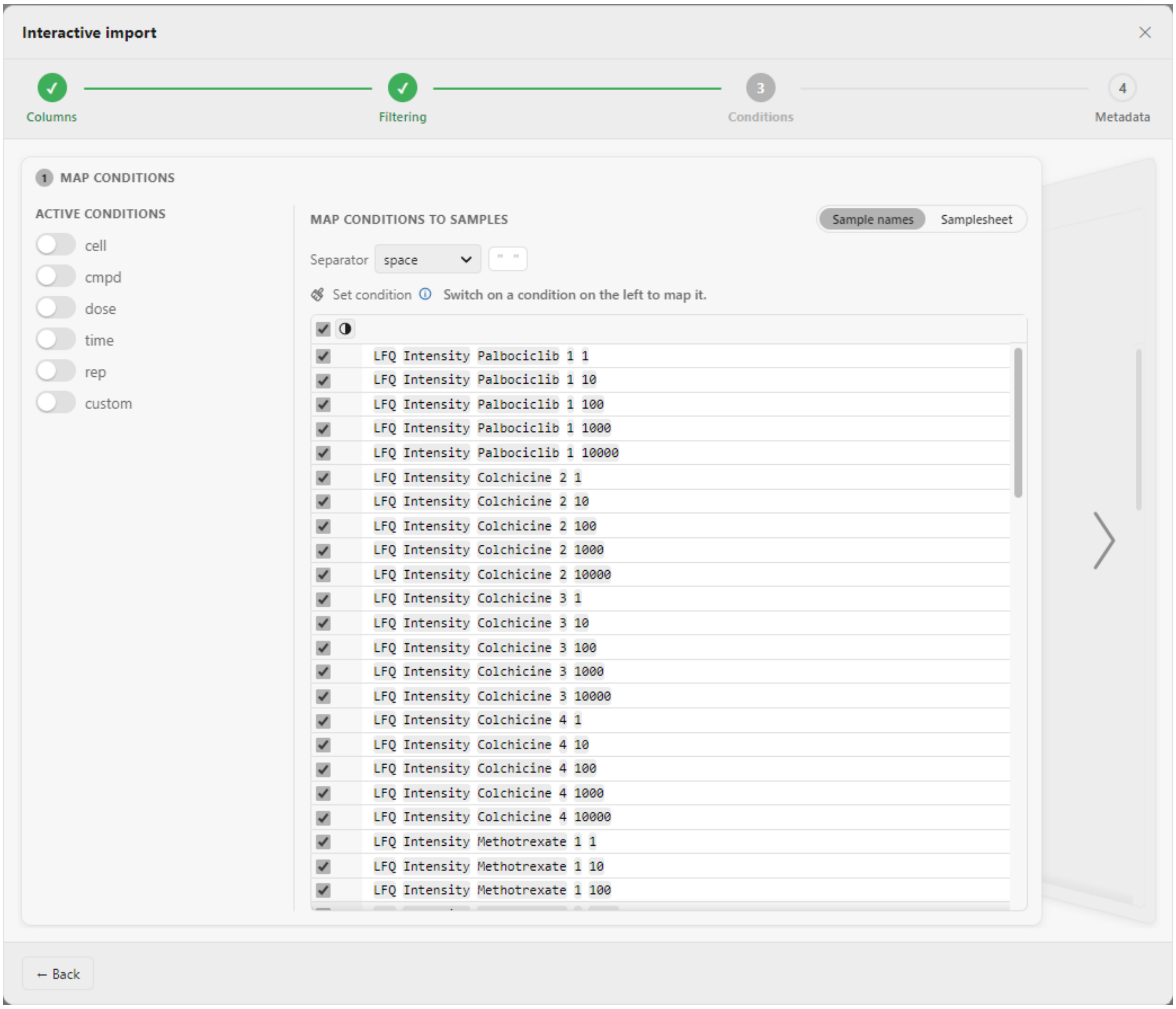

Interactive import
Columns
Filtering
3 Conditions
4 Metadata
1 MAP CONDITIONS
ACTIVE CONDITIONS
cell
cmpd
dose
time
rep
custom
MAP CONDITIONS TO SAMPLES
Sample names
Samplesheet
Separator
space
" "
Set condition
Switch on a condition on the left to map it.
LFQ Intensity Palbociclib 1 1
LFQ Intensity Palbociclib 1 10
LFQ Intensity Palbociclib 1 100
LFQ Intensity Palbociclib 1 1000
LFQ Intensity Palbociclib 1 10000
LFQ Intensity Colchicine 2 1
LFQ Intensity Colchicine 2 10
LFQ Intensity Colchicine 2 100
LFQ Intensity Colchicine 2 1000
LFQ Intensity Colchicine 2 10000
LFQ Intensity Colchicine 3 1
LFQ Intensity Colchicine 3 10
LFQ Intensity Colchicine 3 100
LFQ Intensity Colchicine 3 1000
LFQ Intensity Colchicine 3 10000
LFQ Intensity Colchicine 4 1
LFQ Intensity Colchicine 4 10
LFQ Intensity Colchicine 4 100
LFQ Intensity Colchicine 4 1000
LFQ Intensity Colchicine 4 10000
LFQ Intensity Methotrexate 1 1
LFQ Intensity Methotrexate 1 10
LFQ Intensity Methotrexate 1 100
← Back


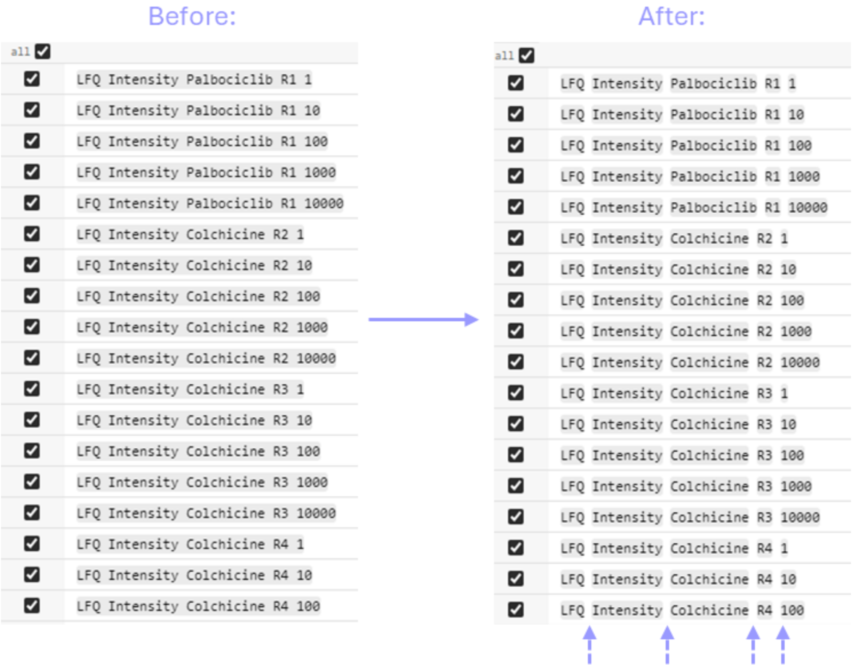

Before:
all
LFQ Intensity Palbociclib R1 1
LFQ Intensity Palbociclib R1 10
LFQ Intensity Palbociclib R1 100
LFQ Intensity Palbociclib R1 1000
LFQ Intensity Palbociclib R1 10000
LFQ Intensity Colchicine R2 1
LFQ Intensity Colchicine R2 10
LFQ Intensity Colchicine R2 100
LFQ Intensity Colchicine R2 1000
LFQ Intensity Colchicine R2 10000
LFQ Intensity Colchicine R3 1
LFQ Intensity Colchicine R3 10
LFQ Intensity Colchicine R3 100
LFQ Intensity Colchicine R3 1000
LFQ Intensity Colchicine R3 10000
LFQ Intensity Colchicine R4 1
LFQ Intensity Colchicine R4 10
LFQ Intensity Colchicine R4 100
After:
all
LFQ Intensity Palbociclib R1 1
LFQ Intensity Palbociclib R1 10
LFQ Intensity Palbociclib R1 100
LFQ Intensity Palbociclib R1 1000
LFQ Intensity Palbociclib R1 10000
LFQ Intensity Colchicine R2 1
LFQ Intensity Colchicine R2 10
LFQ Intensity Colchicine R2 100
LFQ Intensity Colchicine R2 1000
LFQ Intensity Colchicine R2 10000
LFQ Intensity Colchicine R3 1
LFQ Intensity Colchicine R3 10
LFQ Intensity Colchicine R3 100
LFQ Intensity Colchicine R3 1000
LFQ Intensity Colchicine R3 10000
LFQ Intensity Colchicine R4 1
LFQ Intensity Colchicine R4 10
LFQ Intensity Colchicine R4 100

Now we will define the grouping. Start by activating the conditions present in the experiment in the left section of the window. In this case we have different compounds, different doses, and several replicates, so let’s toggle those three buttons.

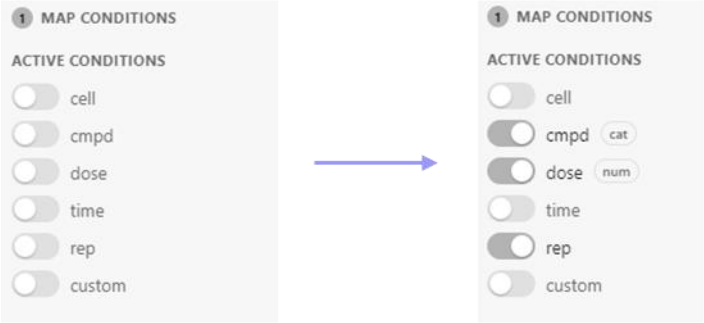


These conditions will now be available to map into our samples.

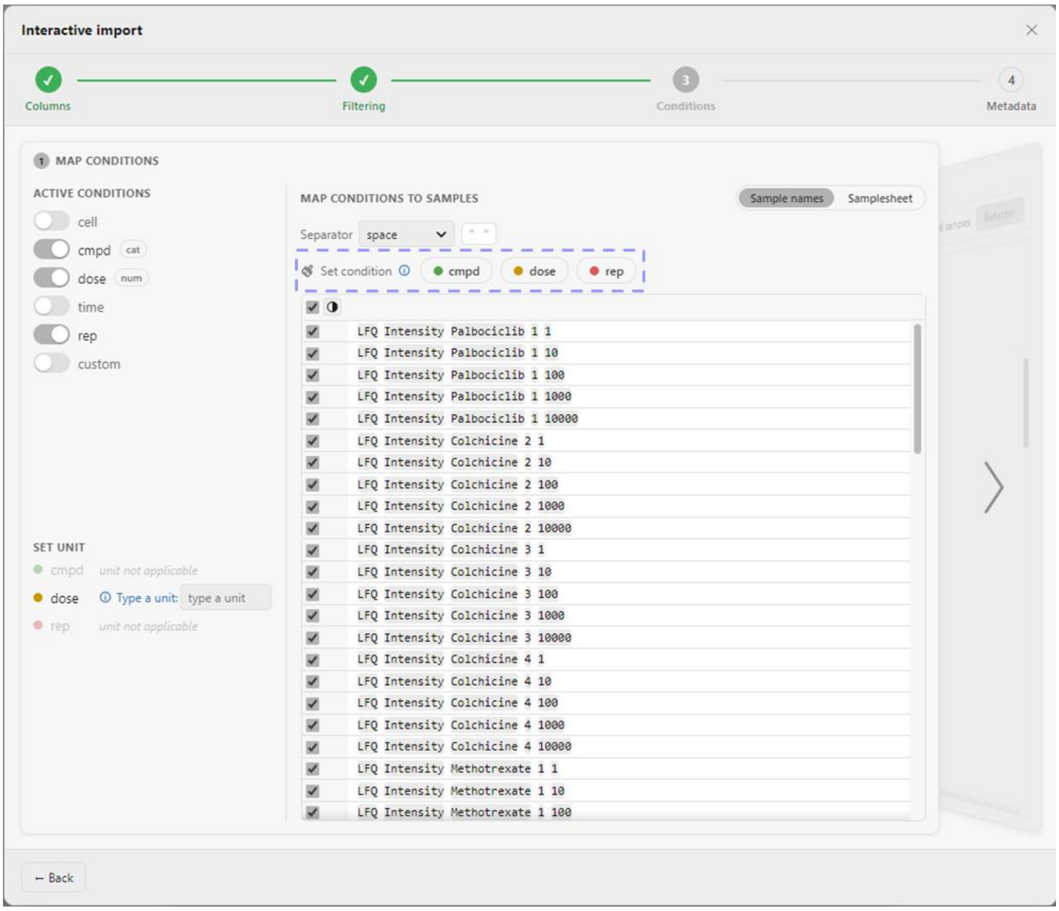

Click the “cmpd” (compound) condition and then clicking on “Palbociclib” on the first sample line. You will notice that the condition will be propagated to all compounds in the experiment. Remember that the different elements will need to be correctly delimited in the sample name for this to work.

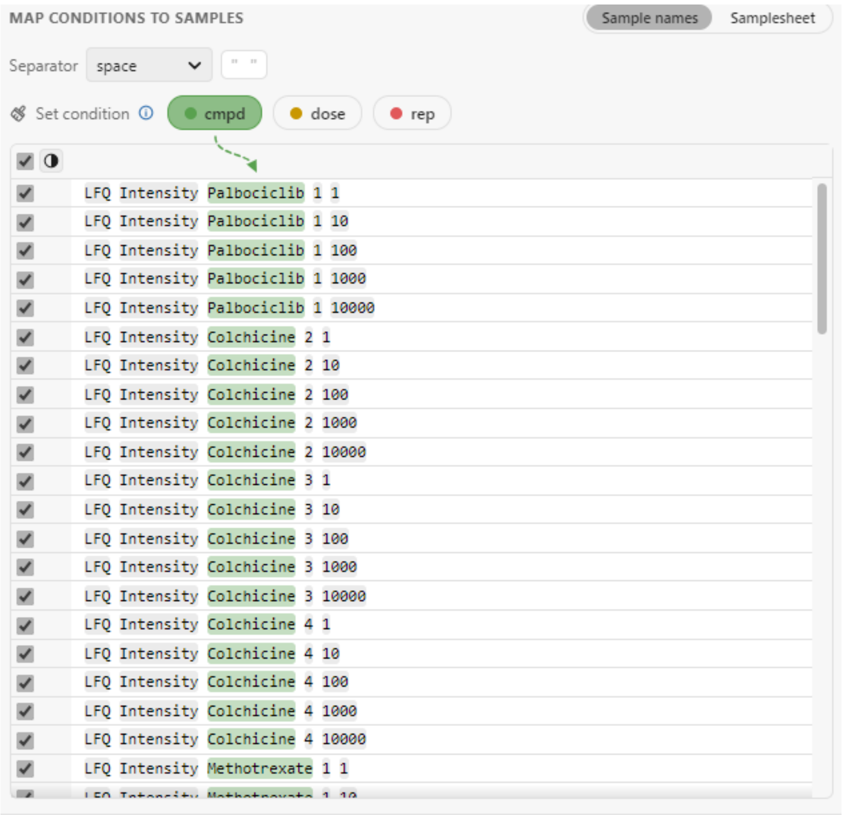


After this, select the “dose” button and click on the dose in the first sample (in this case it is the last “1” in the sample names, which varies between 1 and 10000 across the samples). Then click “rep” (replicate) and select the number between the compound name and the dose. You should see both these conditions being correctly highlighted across the samples. We will not highlight the “LFQ” and “Intensity” since these do not matter for our analysis and are just present in MaxQuant column naming conventions for Intensity columns. If all selections were made correctly, you should see something like this:

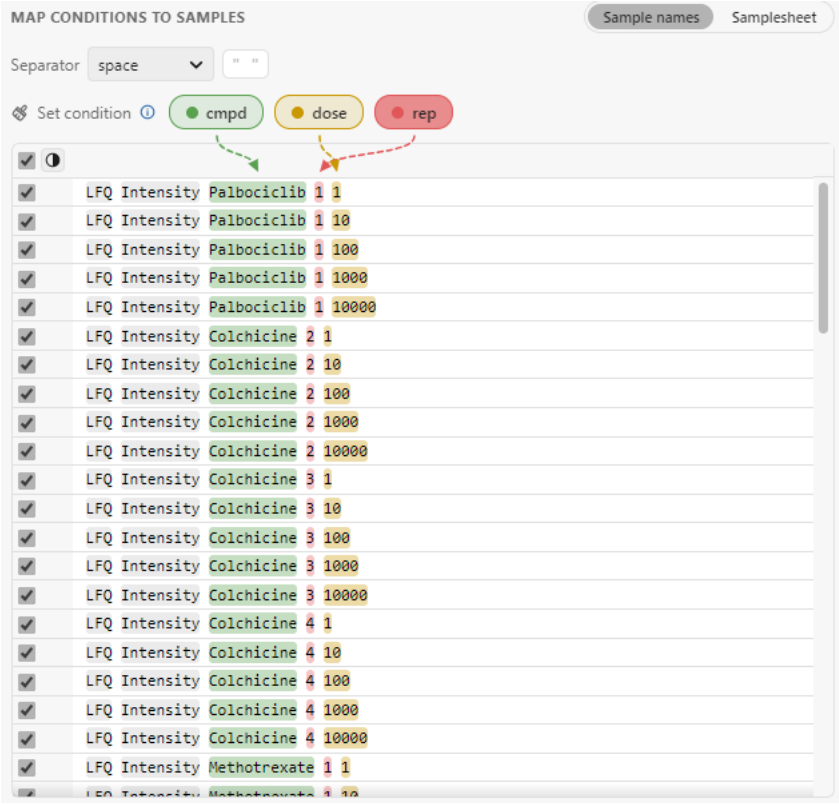


The success of this tool depends on the naming you give to your samples. Aim to separate each element consistently within each sample and across all samples. You will have an opportunity to correct mistakes or “outliers” in the next step. This is relevant in our present case. In addition to the compound-treated samples, our data also has 6 DMSOs. These 6 samples do not have a “dose” condition mapped in their names, just the replicate number. Since we mapped dose first, ProteomeFlow mapped these numbers to dose, instead of replicate.

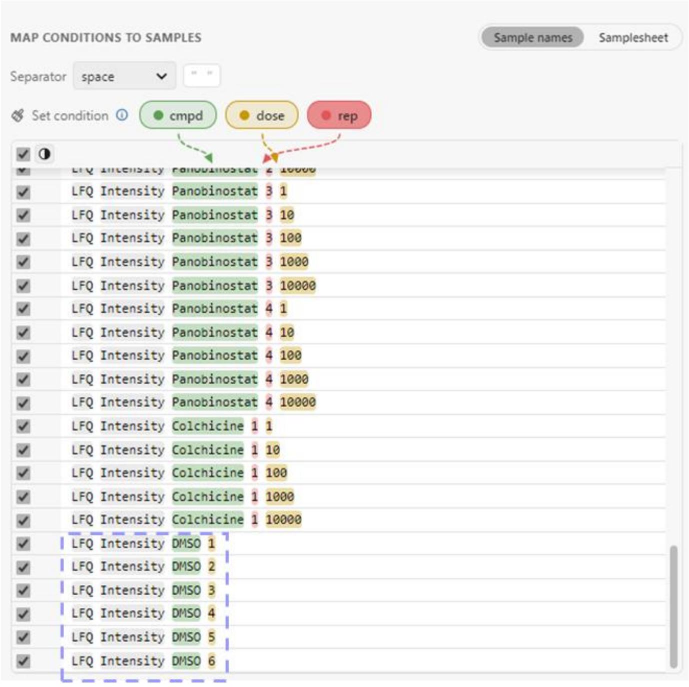

We will use this opportunity to demonstrate how to fix mistakes in the next step. Click the arrow on the right to move on to the next step.

You will be your condition mapping in a window which allows precise corrections to be made.

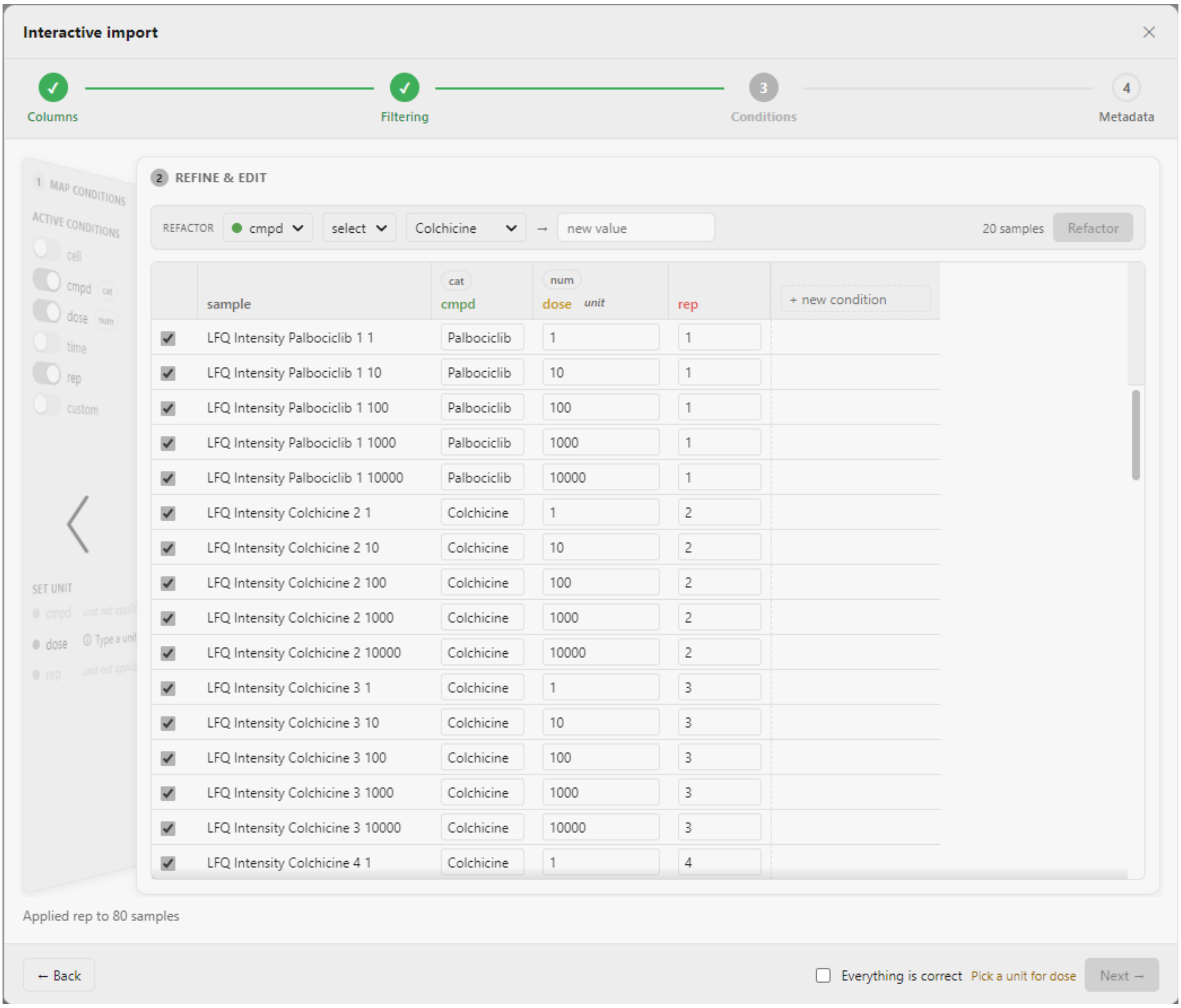



Check that all your data was correctly mapped before proceeding. In this case we will correct the DMSO samples. After correcting the replicate and dose mapping you will notice that modified values will be highlighted to help guide the process.

Before:

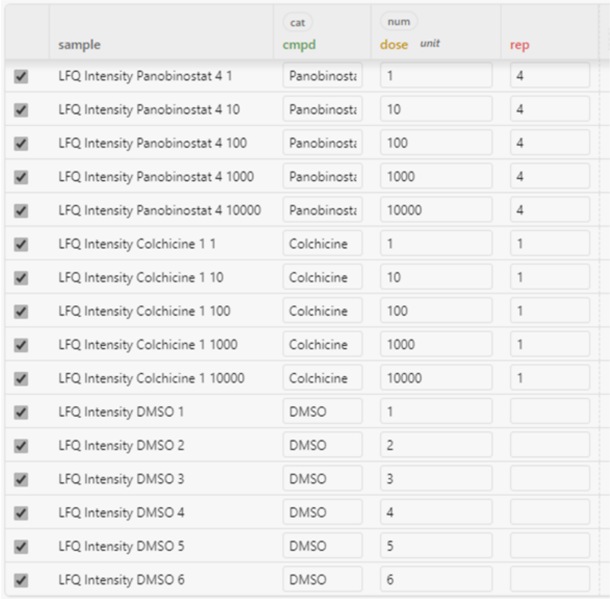

| | sample | cat<br>cmpd | num<br>dose *unit* | rep |
| --- | --- | --- | --- | --- |
| ☑ | LFQ Intensity Panobinostat 4 1 | Panobinosta | 1 | 4 |
| ☑ | LFQ Intensity Panobinostat 4 10 | Panobinosta | 10 | 4 |
| ☑ | LFQ Intensity Panobinostat 4 100 | Panobinosta | 100 | 4 |
| ☑ | LFQ Intensity Panobinostat 4 1000 | Panobinosta | 1000 | 4 |
| ☑ | LFQ Intensity Panobinostat 4 10000 | Panobinosta | 10000 | 4 |
| ☑ | LFQ Intensity Colchicine 1 1 | Colchicine | 1 | 1 |
| ☑ | LFQ Intensity Colchicine 1 10 | Colchicine | 10 | 1 |
| ☑ | LFQ Intensity Colchicine 1 100 | Colchicine | 100 | 1 |
| ☑ | LFQ Intensity Colchicine 1 1000 | Colchicine | 1000 | 1 |
| ☑ | LFQ Intensity Colchicine 1 10000 | Colchicine | 10000 | 1 |
| ☑ | LFQ Intensity DMSO 1 | DMSO | 1 | |
| ☑ | LFQ Intensity DMSO 2 | DMSO | 2 | |
| ☑ | LFQ Intensity DMSO 3 | DMSO | 3 | |
| ☑ | LFQ Intensity DMSO 4 | DMSO | 4 | |
| ☑ | LFQ Intensity DMSO 5 | DMSO | 5 | |
| ☑ | LFQ Intensity DMSO 6 | DMSO | 6 | |

After:

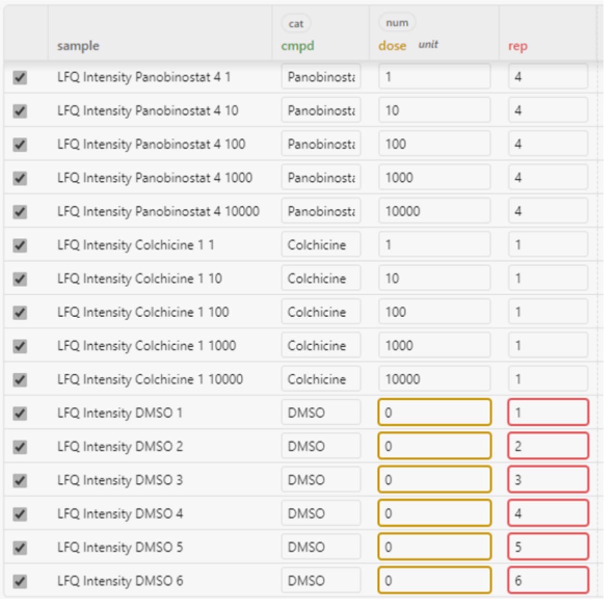

| | sample | cat<br>cmpd | num<br>dose *unit* | rep |
| --- | --- | --- | --- | --- |
| ☑ | LFQ Intensity Panobinostat 4 1 | Panobinosta | 1 | 4 |
| ☑ | LFQ Intensity Panobinostat 4 10 | Panobinosta | 10 | 4 |
| ☑ | LFQ Intensity Panobinostat 4 100 | Panobinosta | 100 | 4 |
| ☑ | LFQ Intensity Panobinostat 4 1000 | Panobinosta | 1000 | 4 |
| ☑ | LFQ Intensity Panobinostat 4 10000 | Panobinosta | 10000 | 4 |
| ☑ | LFQ Intensity Colchicine 1 1 | Colchicine | 1 | 1 |
| ☑ | LFQ Intensity Colchicine 1 10 | Colchicine | 10 | 1 |
| ☑ | LFQ Intensity Colchicine 1 100 | Colchicine | 100 | 1 |
| ☑ | LFQ Intensity Colchicine 1 1000 | Colchicine | 1000 | 1 |
| ☑ | LFQ Intensity Colchicine 1 10000 | Colchicine | 10000 | 1 |
| ☑ | LFQ Intensity DMSO 1 | DMSO | 0 | 1 |
| ☑ | LFQ Intensity DMSO 2 | DMSO | 0 | 2 |
| ☑ | LFQ Intensity DMSO 3 | DMSO | 0 | 3 |
| ☑ | LFQ Intensity DMSO 4 | DMSO | 0 | 4 |
| ☑ | LFQ Intensity DMSO 5 | DMSO | 0 | 5 |
| ☑ | LFQ Intensity DMSO 6 | DMSO | 0 | 6 |

Before proceeding, we have one final input to pick. Since we selected dose as a condition, we will need to define the unit. In this case, we will select micromolar from the dropdown menu.

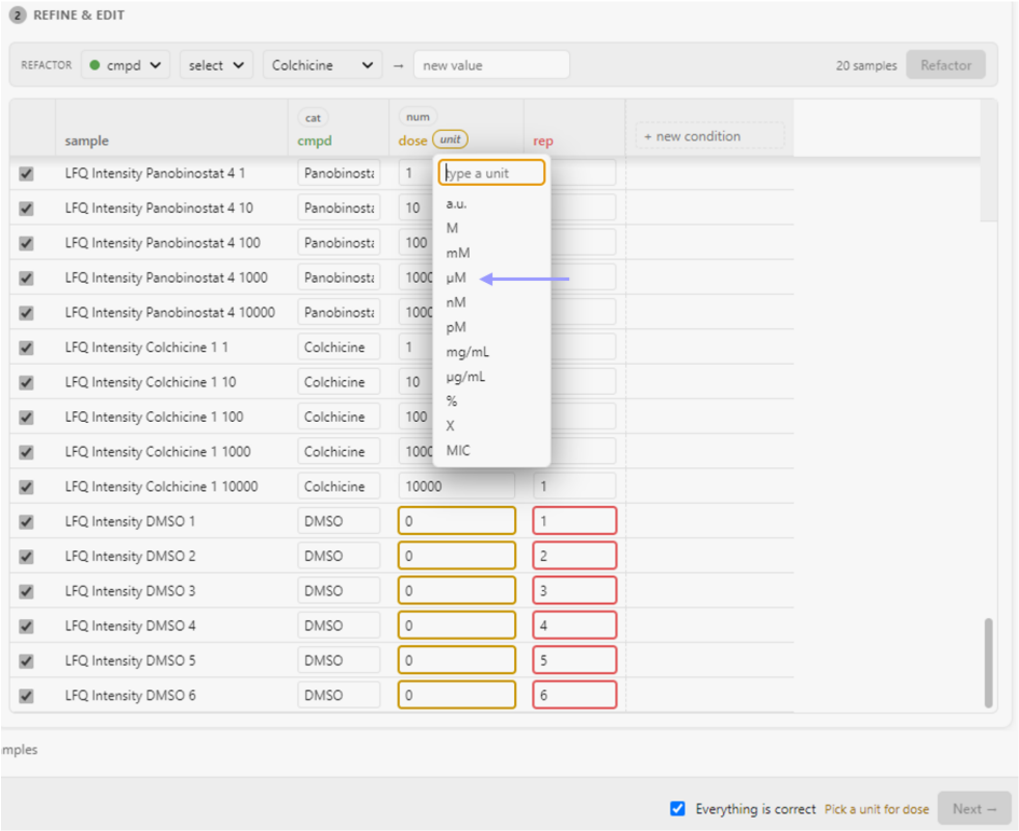



| | sample | cat<br>cmpd | num<br>dose *unit* | rep | + new condition |
| --- | --- | --- | --- | --- | --- |
| ☑ | LFQ Intensity Panobinostat 4 1 | Panobinosta | 1 | [illegible] | |
| ☑ | LFQ Intensity Panobinostat 4 10 | Panobinosta | 10 | [illegible] | |
| ☑ | LFQ Intensity Panobinostat 4 100 | Panobinosta | 100 | [illegible] | |
| ☑ | LFQ Intensity Panobinostat 4 1000 | Panobinosta | 1000[illegible] | [illegible] | |
| ☑ | LFQ Intensity Panobinostat 4 10000 | Panobinosta | 1000[illegible] | [illegible] | |
| ☑ | LFQ Intensity Colchicine 1 1 | Colchicine | 1 | [illegible] | |
| ☑ | LFQ Intensity Colchicine 1 10 | Colchicine | 10 | [illegible] | |
| ☑ | LFQ Intensity Colchicine 1 100 | Colchicine | 100 | [illegible] | |
| ☑ | LFQ Intensity Colchicine 1 1000 | Colchicine | 1000[illegible] | [illegible] | |
| ☑ | LFQ Intensity Colchicine 1 10000 | Colchicine | 10000 | 1 | |
| ☑ | LFQ Intensity DMSO 1 | DMSO | 0 | 1 | |
| ☑ | LFQ Intensity DMSO 2 | DMSO | 0 | 2 | |
| ☑ | LFQ Intensity DMSO 3 | DMSO | 0 | 3 | |
| ☑ | LFQ Intensity DMSO 4 | DMSO | 0 | 4 | |
| ☑ | LFQ Intensity DMSO 5 | DMSO | 0 | 5 | |
| ☑ | LFQ Intensity DMSO 6 | DMSO | 0 | 6 | |



Check the box confirming that everything is correct in the bottom right and click “Next”.

Here, you will be able to fetch a diverse set of identifiers for pathway analysis like go terms and interactor information. Check the boxes for the annotations you want and click “Fetch”. You should be information on the process showing how many of the total annotations have been downloaded. Note you will need an active internet connection to fetch annotations. This process will take from a few seconds to a couple of minutes, depending on how many annotations you request. Here we will select “GO” in “Function”, “KEGG” in “Pathway” and “STRING” in “Interactors”.

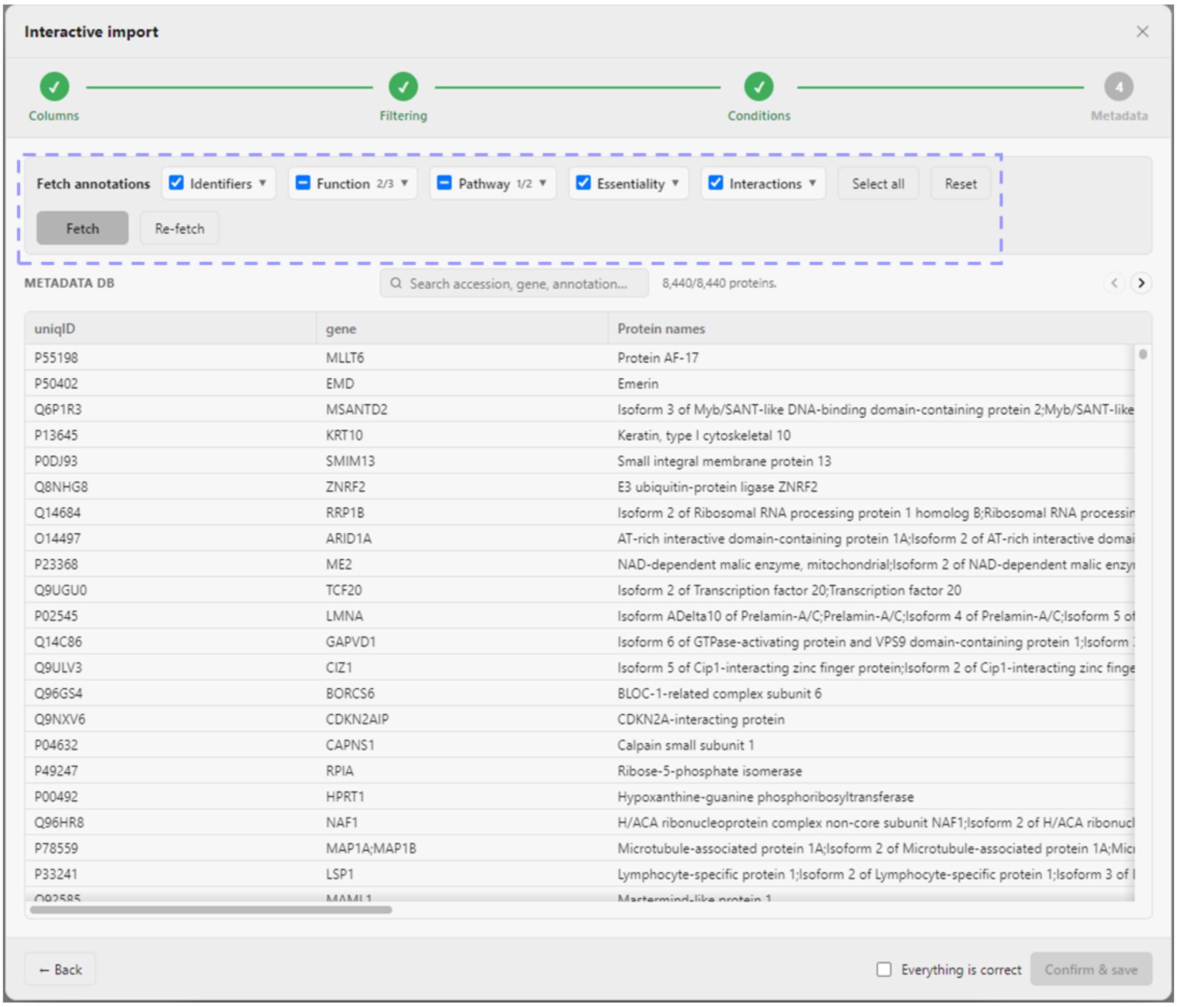


When completed, you will see a confirmation message in green, with information on the number of annotations obtained for your specific number of proteins.

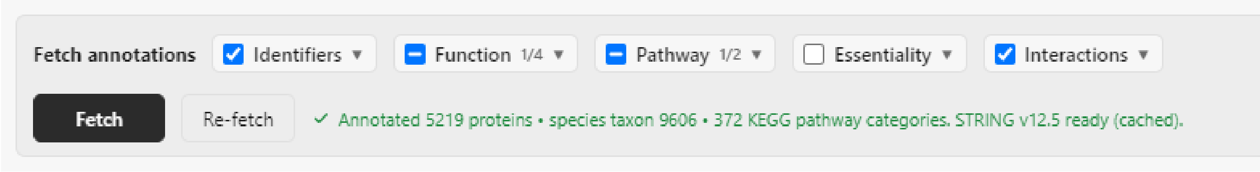

You can browse the table to see the newly added columns:

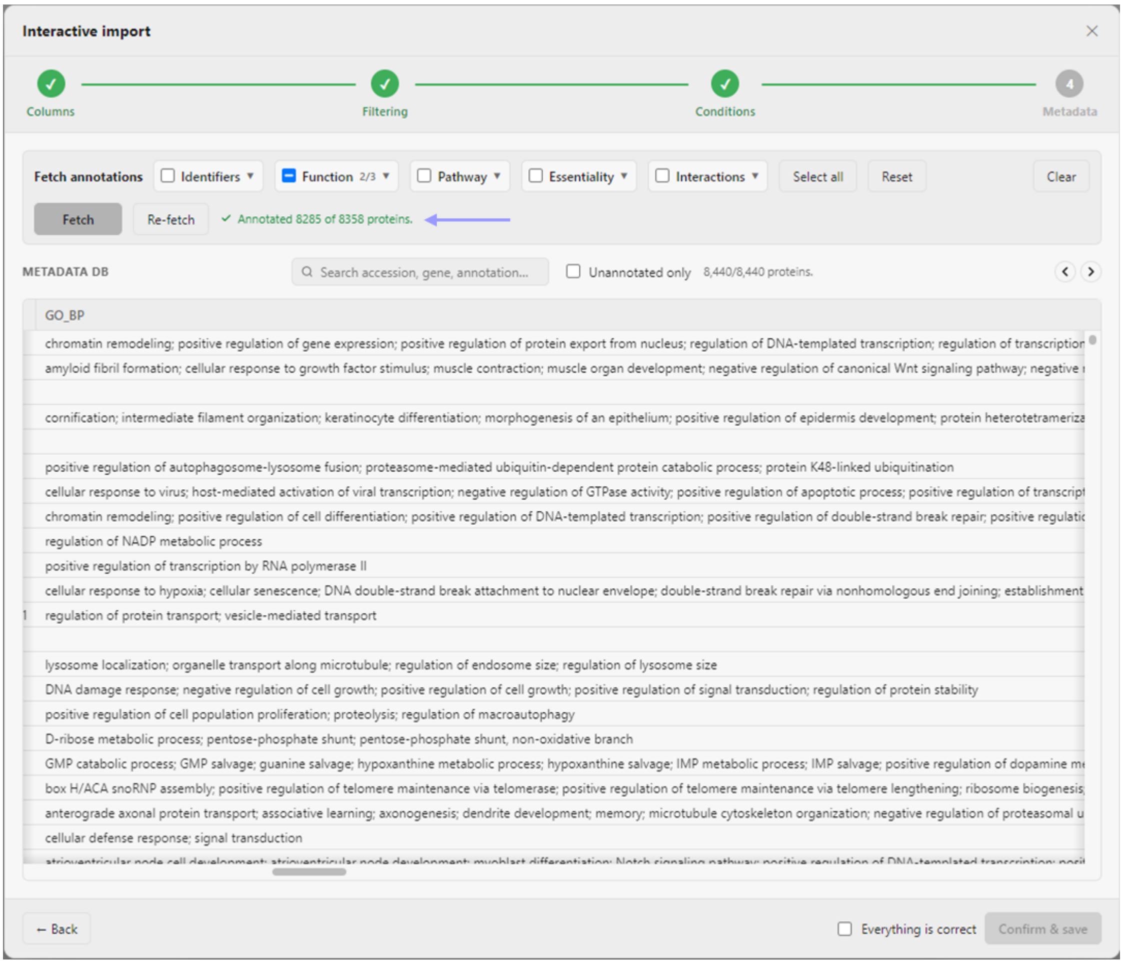


If everything loaded correctly, click “Everything is correct” at the bottom right of the import window and then click on “Confirm and Save”.

Your Data node’s load data pop-up window should now show a confirmation that the data is ready for further processing. You will also notice the Data node now has a green indicator meaning data loading was successfully done.

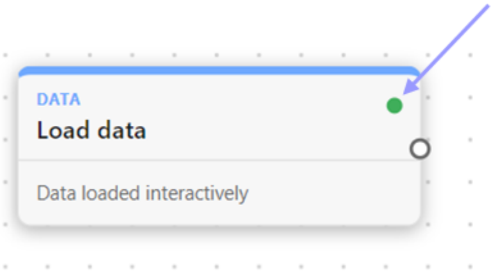

To use this data for further processing, drag from the white circle on the right of the node and drop anywhere in the workspace. You will create a new node dependent on this one. In this case, the two options will be “Clean data” to perform tasks like removing samples with too many missing values, or “Subset”, which will allow you to filter part of your data for downstream processing. The available nodes will depend on the node you dragged the new node from.

Importantly, the entire structure of ProteomeFlow was intended to work with these node trees. You can create branching nodes coming from the data node, allowing you to quickly test different parameters of downstream data processing.

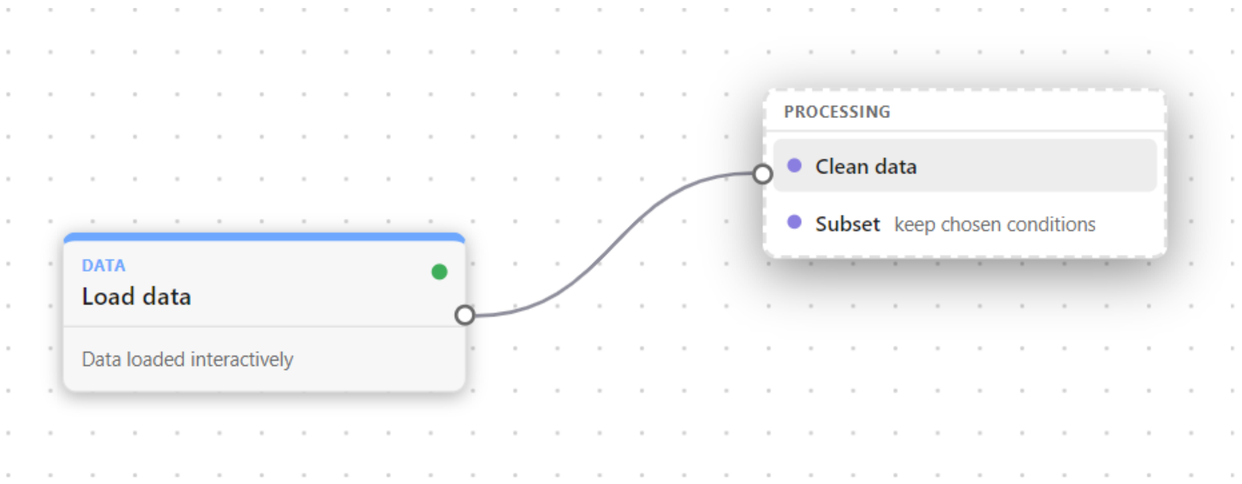

### 5. Processing Nodes

#### 5.1. Processing – Clean Data

By dragging a new node from the data node, you will create a processing node. By default, dragging and dropping from a “Data” node will create a “Processing”, which can be either “clean data” or “subset”. Subset allows you to select only a portion of the data for further processing, as shown in the example below, where specific compounds can be selected or deselected.

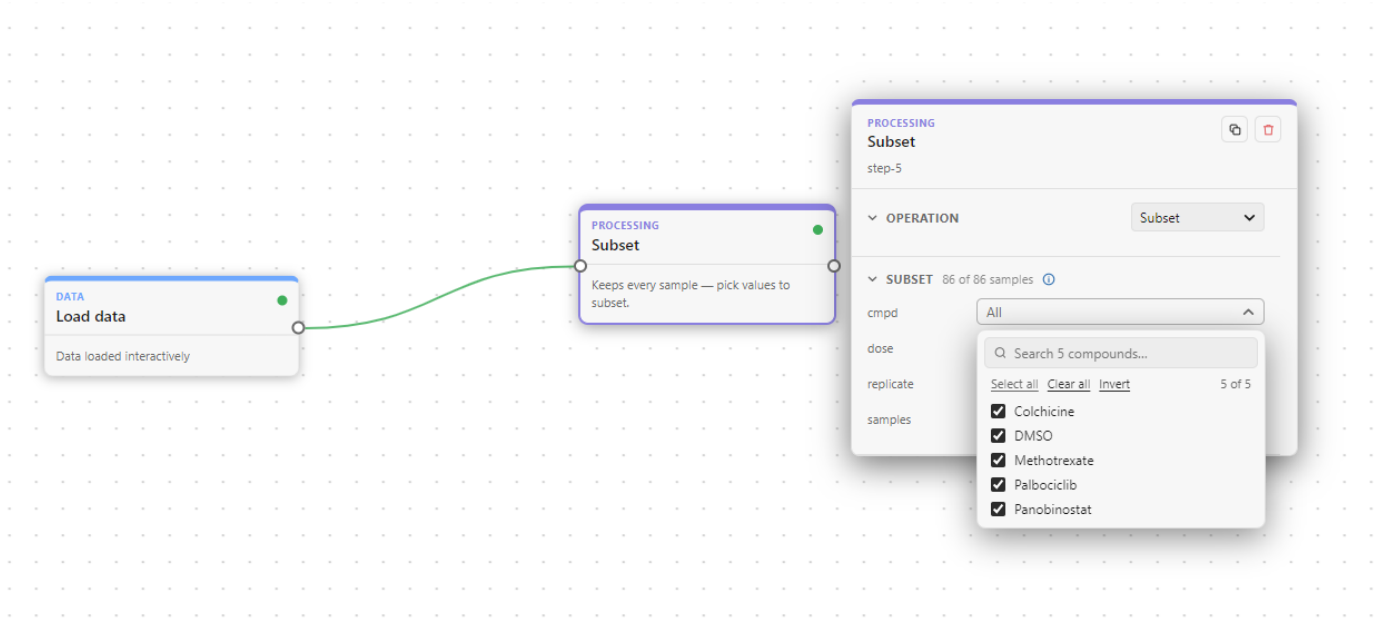


For the purpose of this tutorial we will pick “clean data”. This node will allow you to perform operations like log-transform, removal of samples with too many missing values and imputation, the typical first steps you perform in your raw protein intensities matrix.

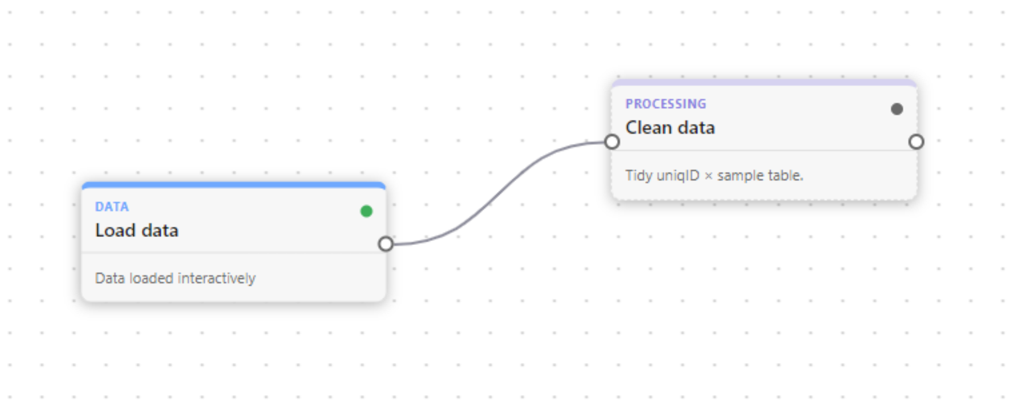

Selecting the node will show several options for data cleanup. We can immediately see that out data was identified as being “non-normal”, so the first step we will perform if to log-transform the data.

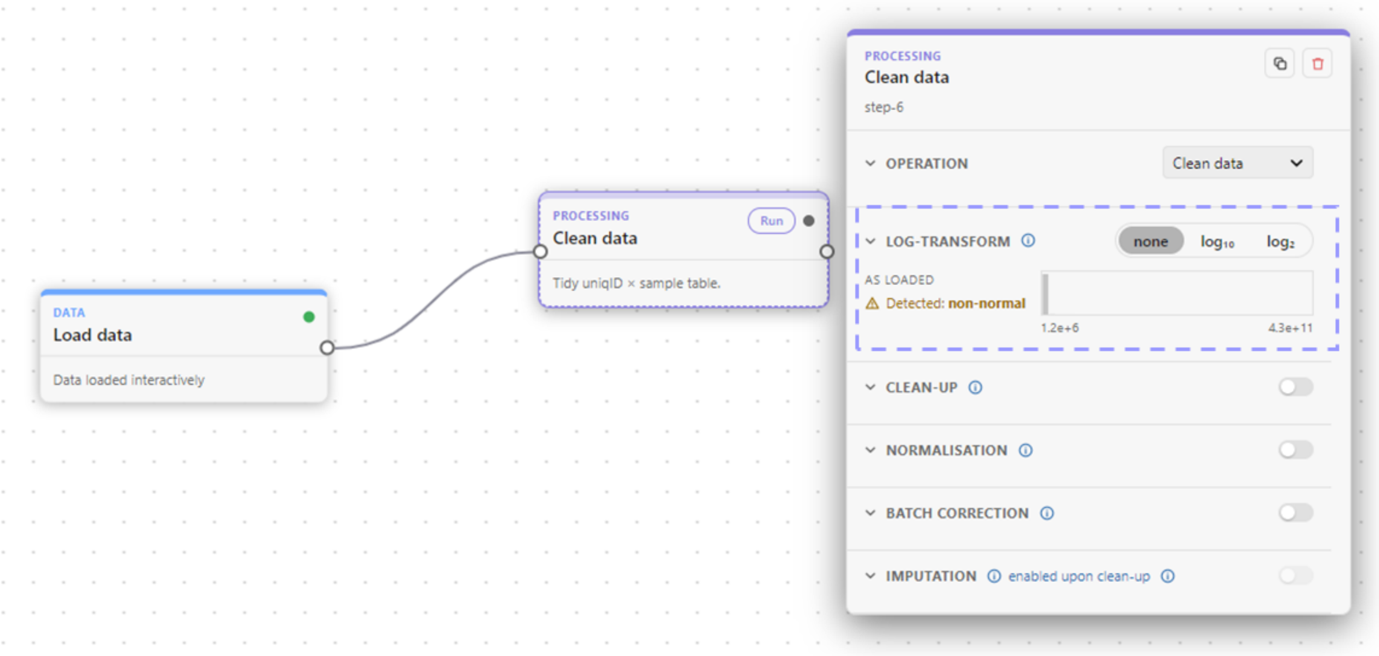


Selecting “log10” will perform this action and small visualization of the data will show up, which should look like a normal distribution. The data is not detected as “normal”.

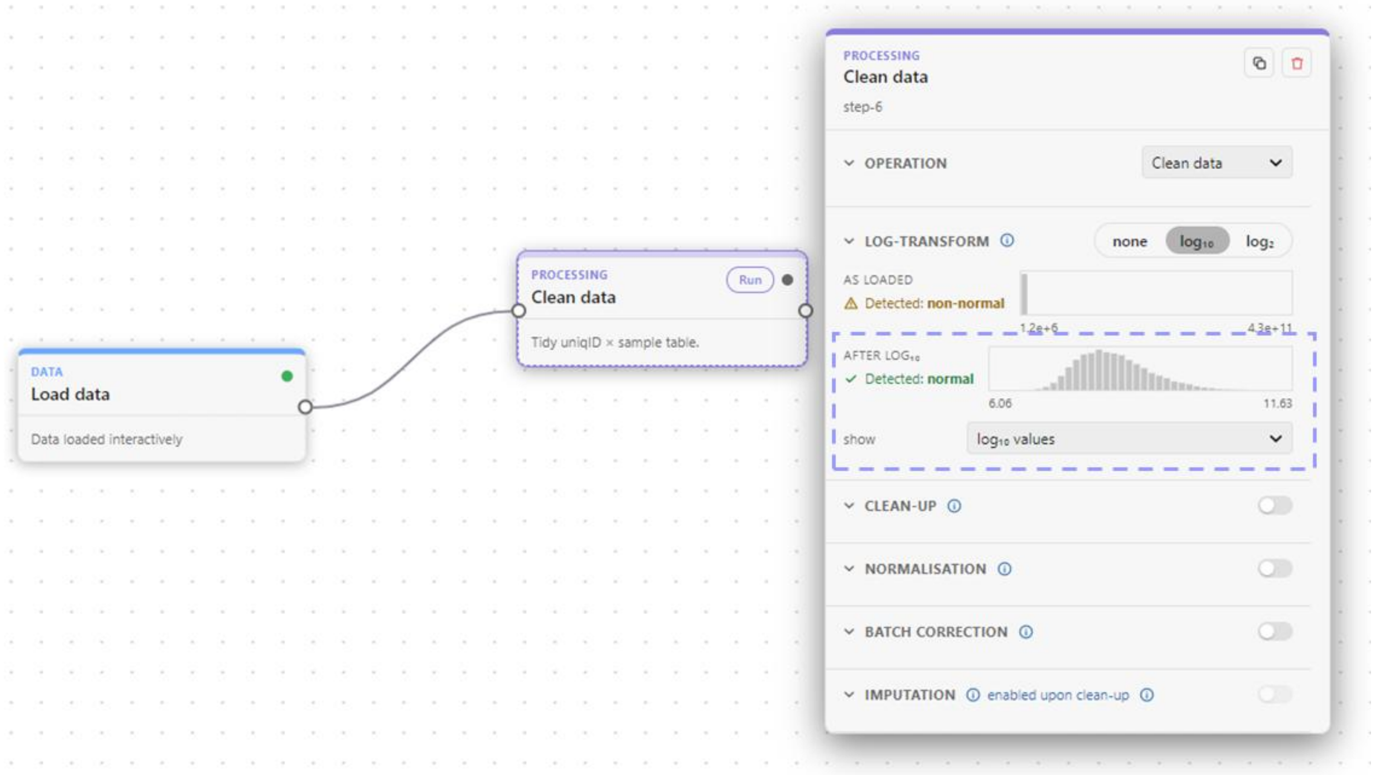

After log transformation we want to get rid of proteins that have a high number of missing values. We can do this in the “clean-up” option. Toggle the option and select how you want missing values to be handled. There are a few options to control this. The options and values will depend on how strict you want to be or on your experimental setting. You can read a preview of what the action will do to your data below the clean-up function panel (highlighted with an arrow in the picture below).

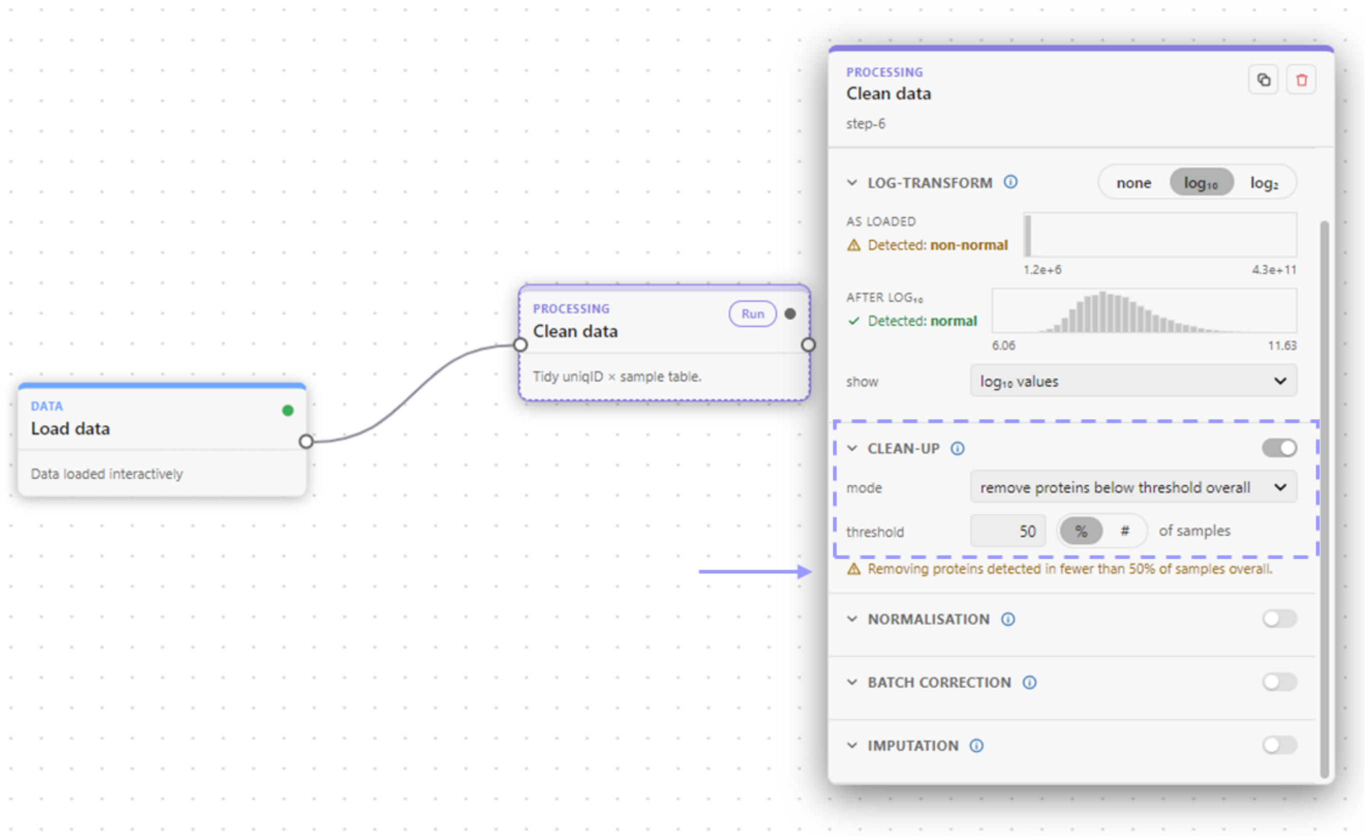



For the purpose of this tutorial we will use the following settings:

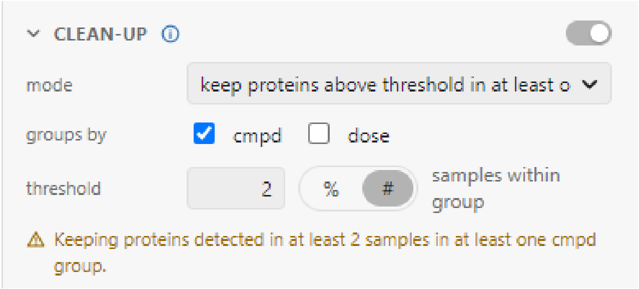

“Keep proteins above threshold in at least one group” – as long as at least one of the groups respects the condition, that protein will be kept in the dataset.

“groups by” -> “cmpd” – we want the rule to be applied by compound.

“threshold” -> “2” (#) – at least two samples with valid values per compound.

Now run the missing value removal by clicking the “Run” button at the top right of the node.

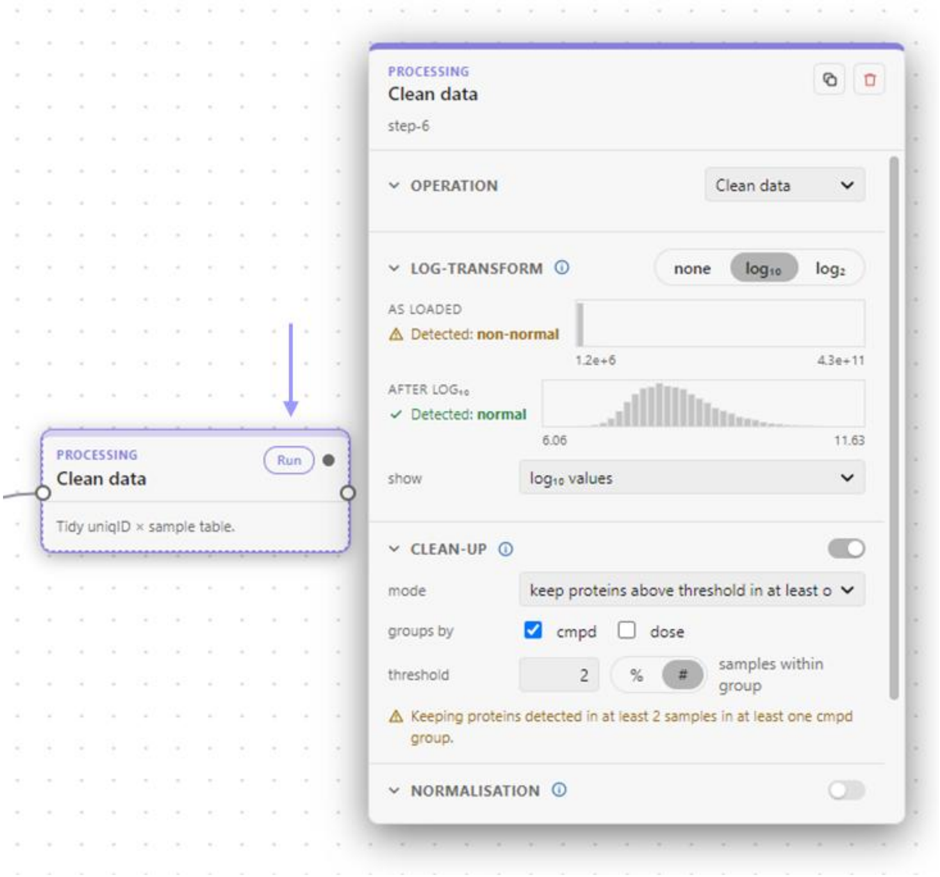


After running missing value removal, the panel will display a text reporting on how the data has changed.

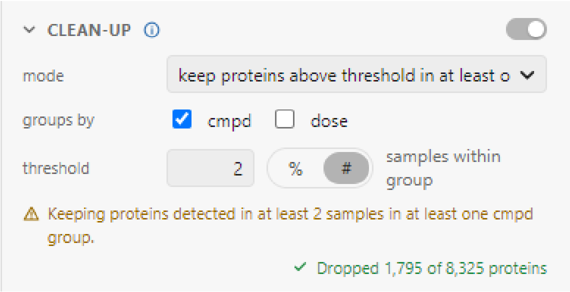

~

Despite the somewhat lax filtering, 1795 proteins were removed from the dataset.

Clean-up of missing values does not have a strict rule and you can be as strict as you want with your data. In a lot of cases, using a global filtering criteria across all samples is not ideal. For example, if in your experiment you expect a protein to decrease in abundance or even be totally gone (like the case of a knockout or effects of a PROTAC drug) the presence of missing values could be your desired outcome and broadly deleting proteins containing missing data should not be done.

This is a case where ProteomeFlow node trees can be useful. Since node trees can be branched, we can copy the current processing node and tweak filtering settings. The effect of these different settings can then be seen by using visualization nodes for each clean data node or contrast nodes, which will be described later.

The copied node in the image below used a stricter approach, requiring at least one sample to have three valid values. You can see that a slightly larger set of proteins were removed and that each clean data node now reports a different number of rows in the data matrix

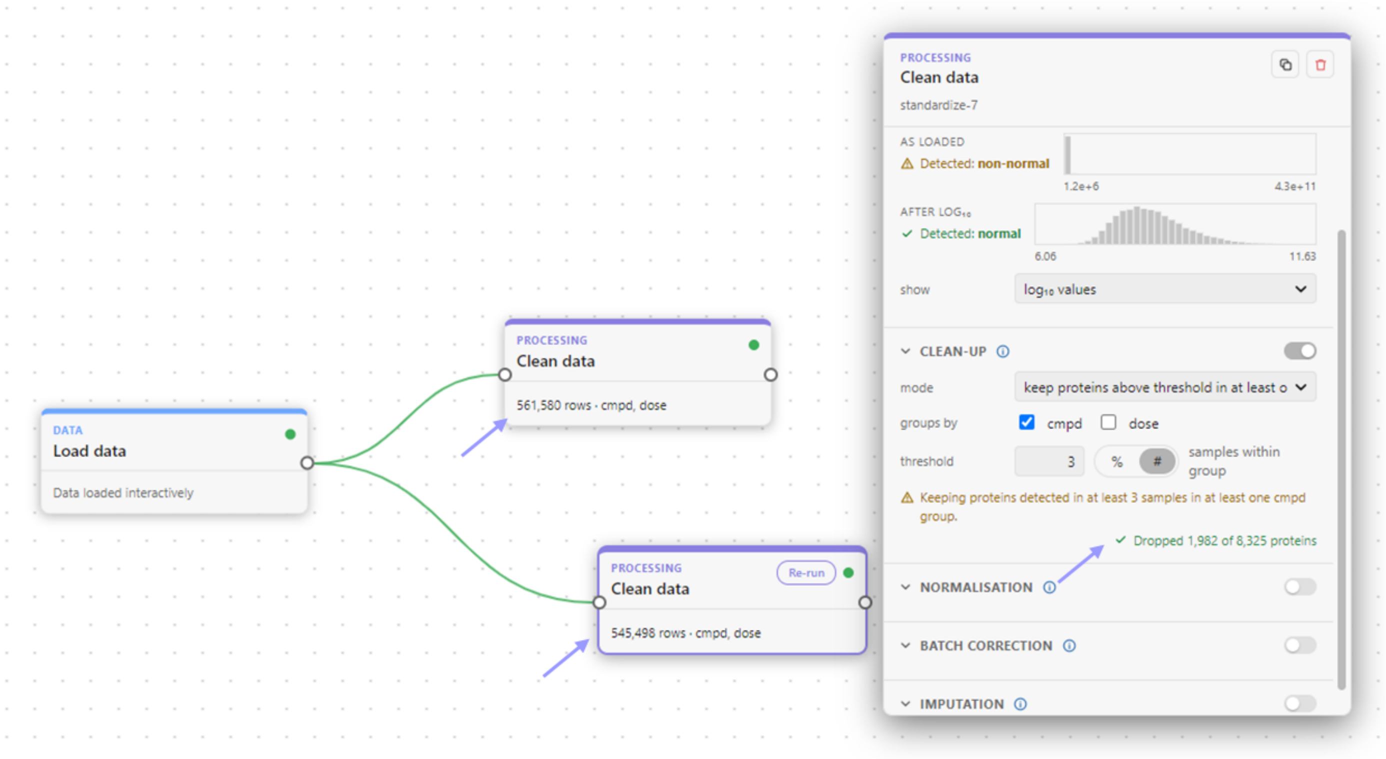


Further to these steps, we will turn on normalization of data and imputation of missing values. We will leave these at their default settings, which will be normalization based on the median of proteins measured in every sample and imputation of missing values using a “perseus-like” imputation.

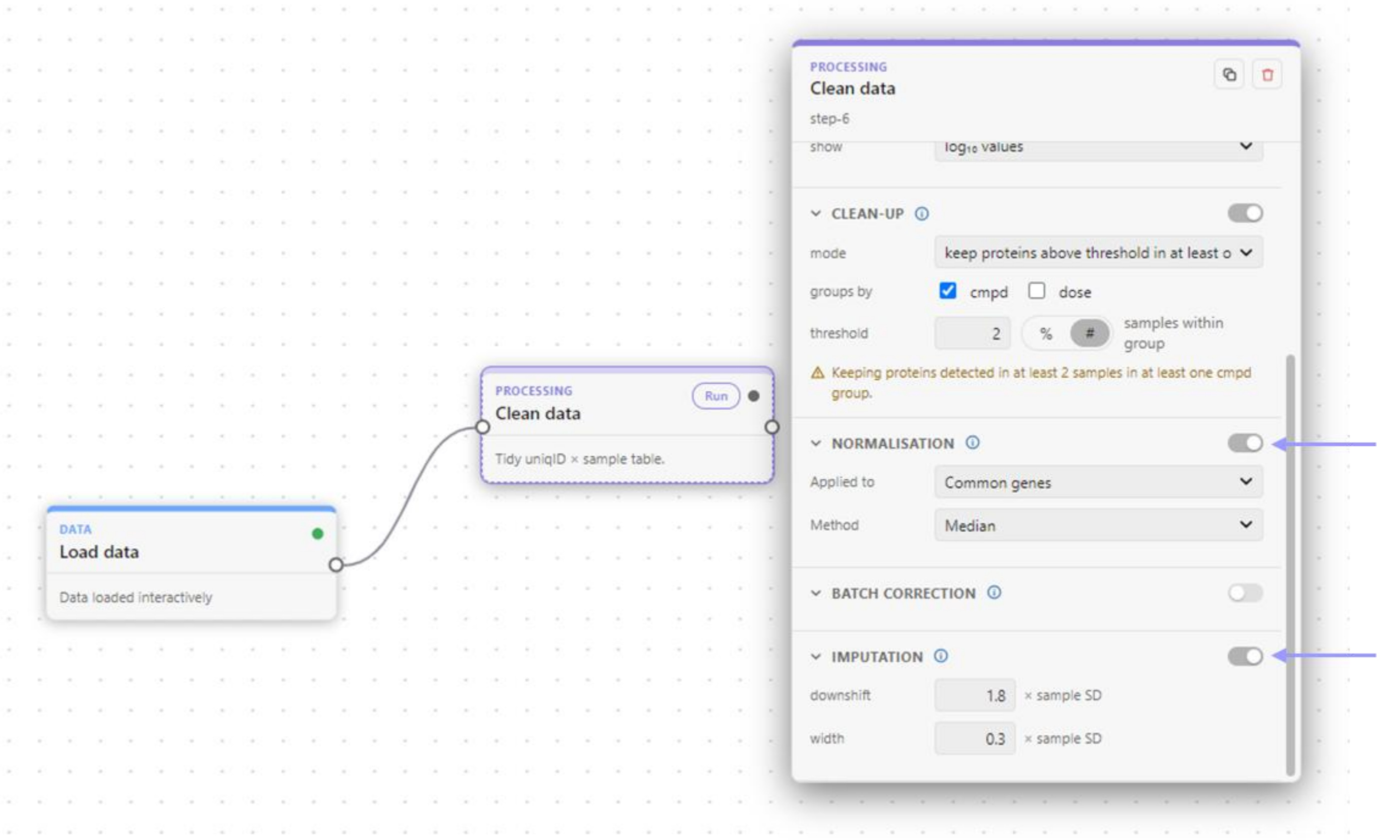


After all options for data cleaning are selected, click “Run” on the top right corner of the node to normalize the data and impute missing values. As before, each task panel will report on the changes made to the data.

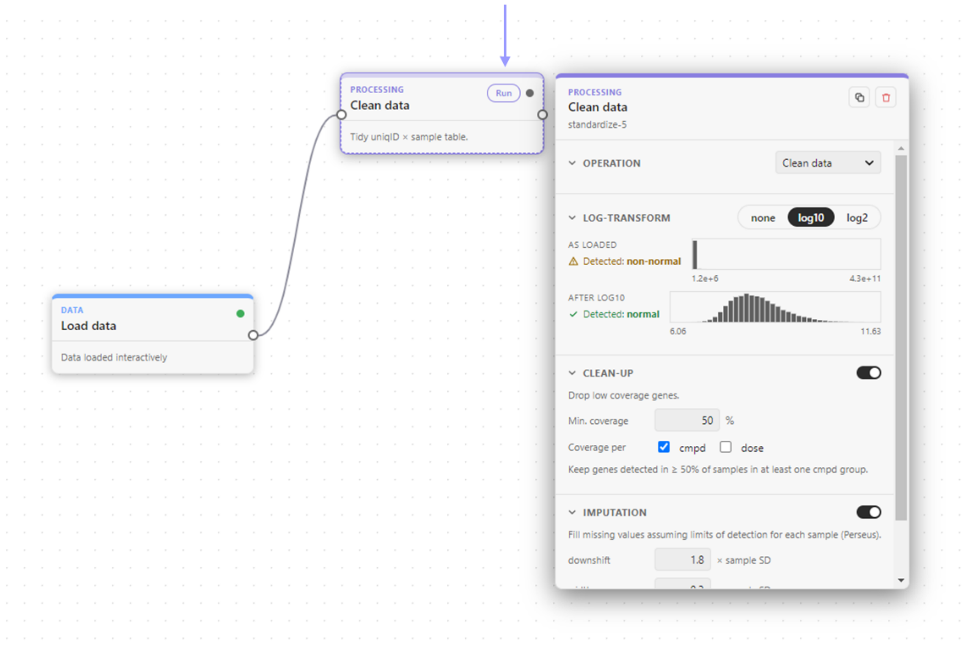

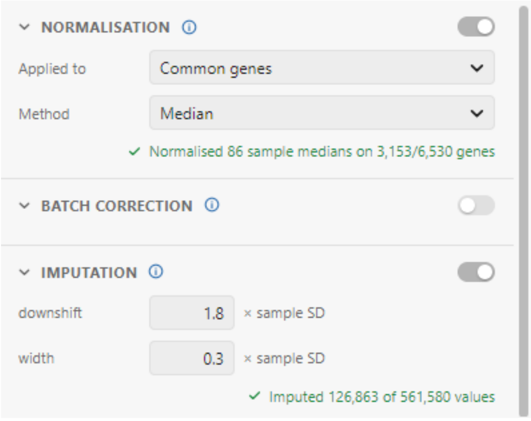


The grey dot on the corner of the node will flash yellow while the operation is running. You will notice it will turn green when the processing was successfully completed. This should only take a few seconds. You will also notice that the connections between the nodes will turn green when completed successfully.

**Before:**

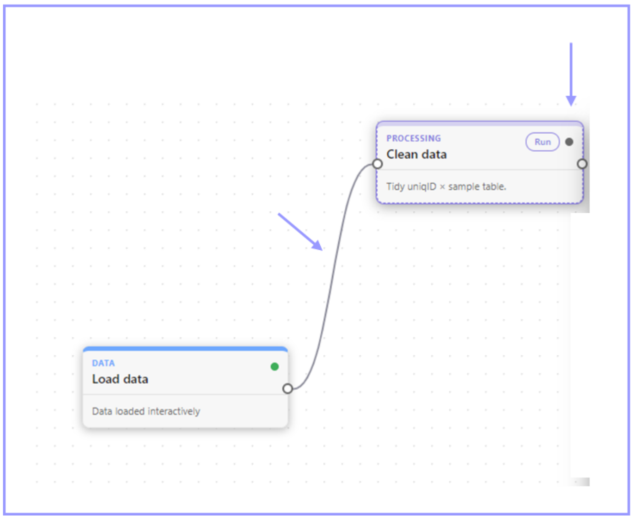


**After:**

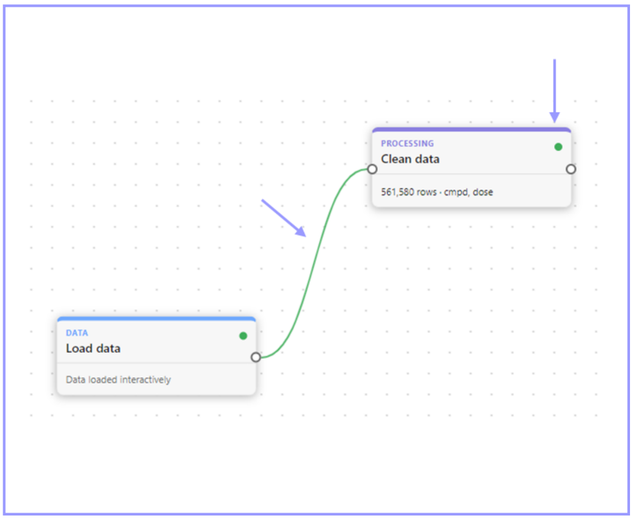


As your node tree grows, it may become difficult to organize and differentiate certain nodes, especially if multiple datasets are loaded or if multiple branching processing trees are being run. You can rename each node just by clicking the name in the node. Let’s rename the Processing Node to “Log-Clean-Imputed”.

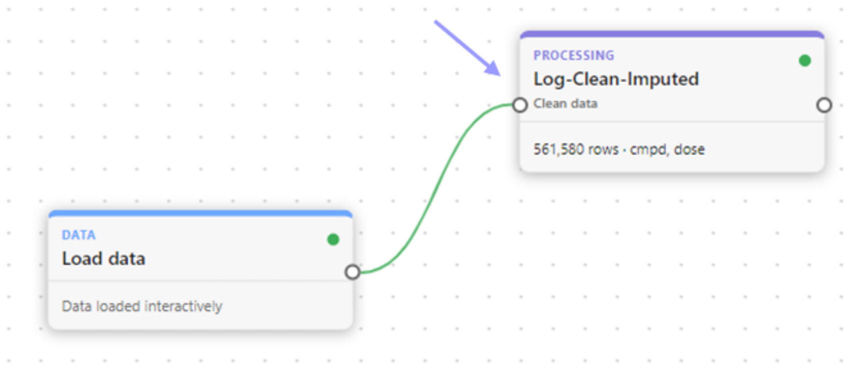


#### 5.2. Processing – Comparison

Adding a new node from the Processing node where data was cleaned will offer two options, another processing node and a visualization node.

Creating a visualization node here will allow you to QC your data and create plots like PCA. We will discuss these visualizations in chapter 6. For now, lets create an additional Processing node. A few different options will show up.

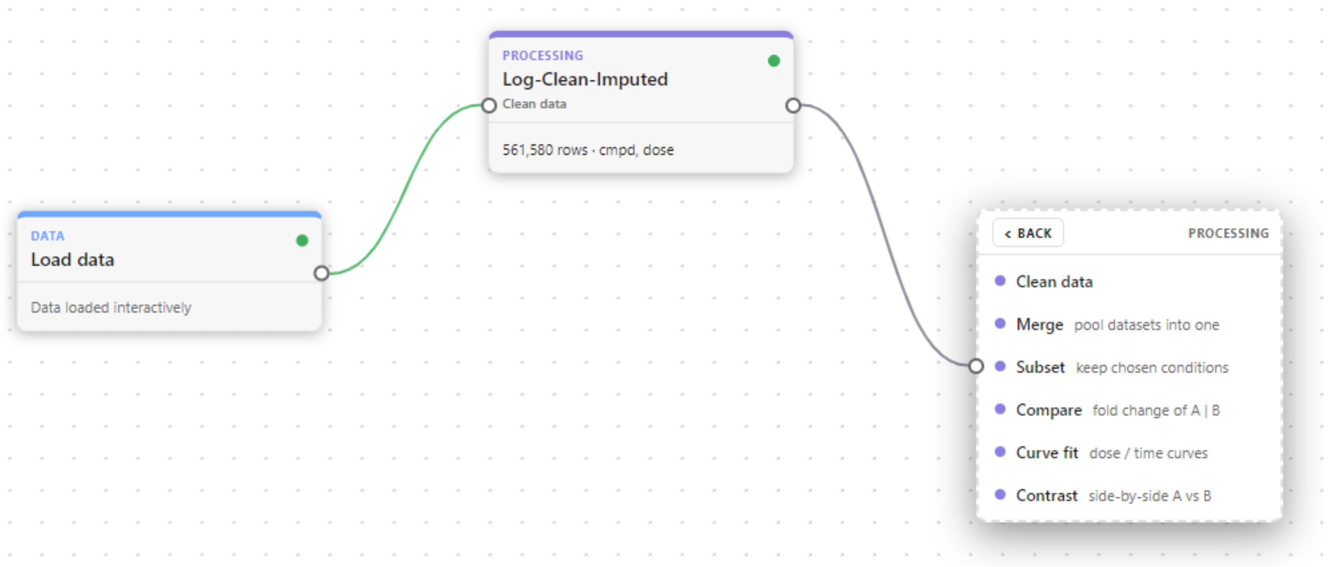


We want to do differential analysis so select “Compare” to create a Comparison node. Then click on the node to configure the comparison(s). A new pop-up window should open.

We want to start by comparing the treatment using the compounds with the DMSO controls. Let’s chose “t-test” (should be selected as default) and click “Configure”.

A comparison configuration window will show up.

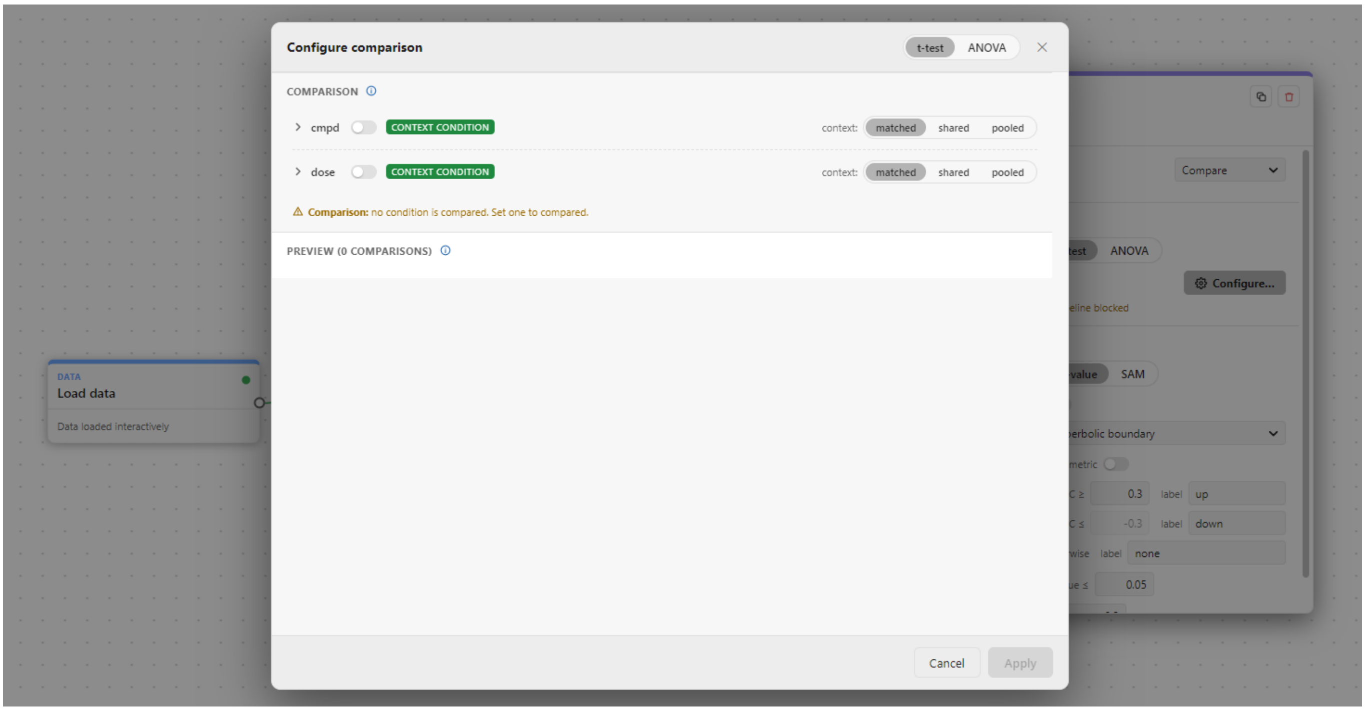


We need to select the condition to test. Select “cmpd”, then select the compounds as “numerators” and “DMSO” as the denominator.

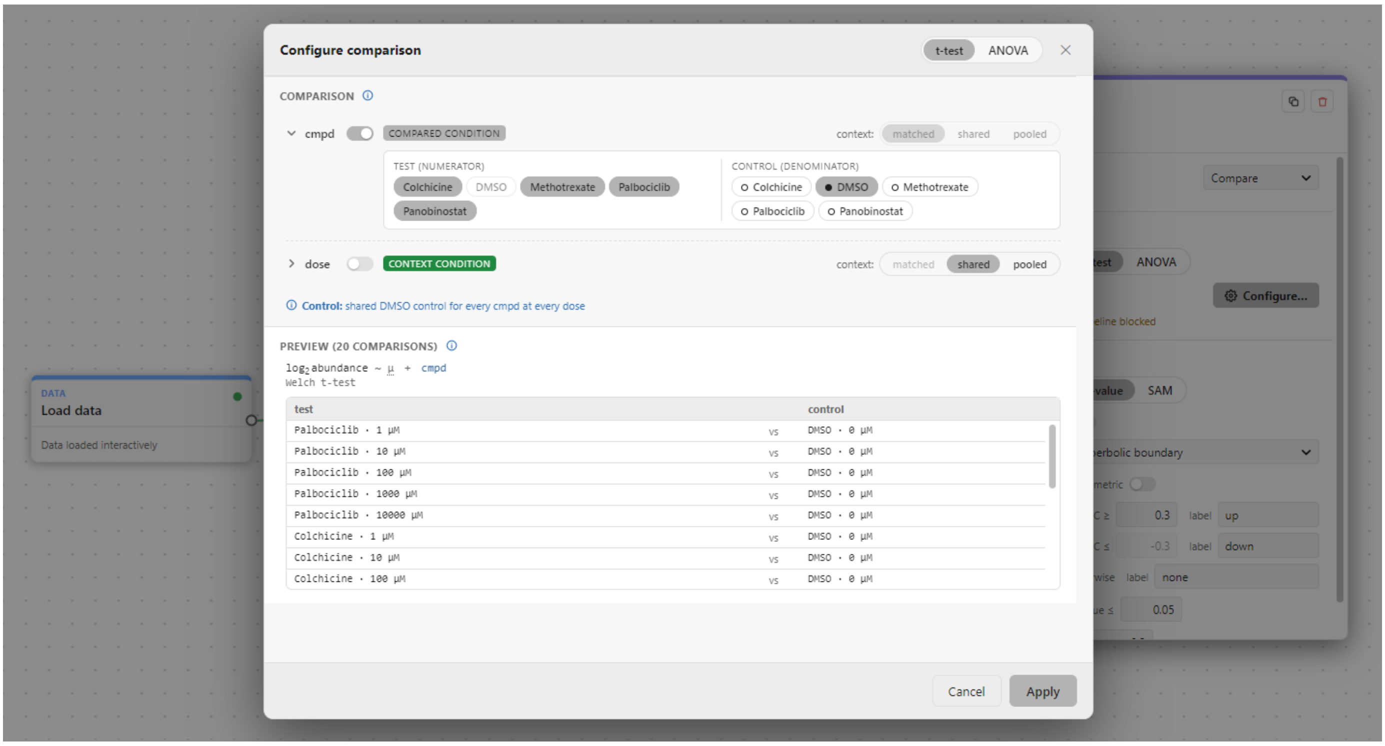

Since we do not click on dose, it will be labelled “context condition”. The software will automatically report one comparison per dose and per compound. If two compounds were to be compared, the doses would be paired rationally too.

The current settings will create 20 comparisons, 4 compounds x 5 doses. Click “Apply”.

There are additional options for statistical methods to use, significance cutoff values, colours for the eventual plots, among other options. For now, we’ll leave these as their default values.

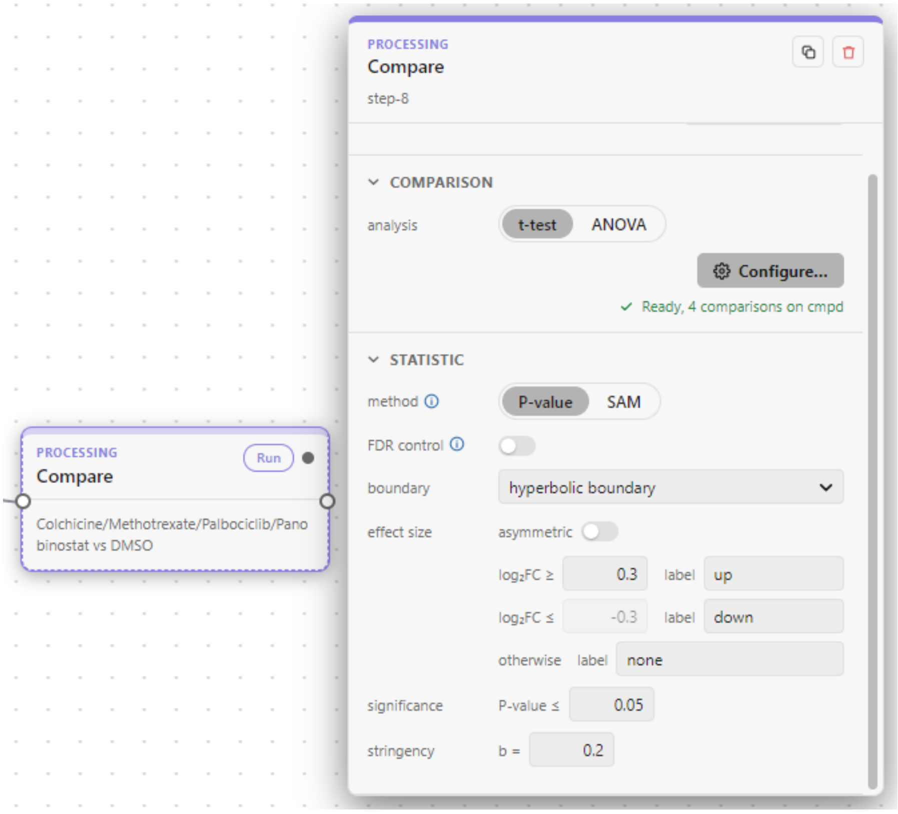


Like before, click “Run” on the top right corner of the node. The dot will go from grey to flashing yellow and then green when the action is complete. Your node tree should look like this now:

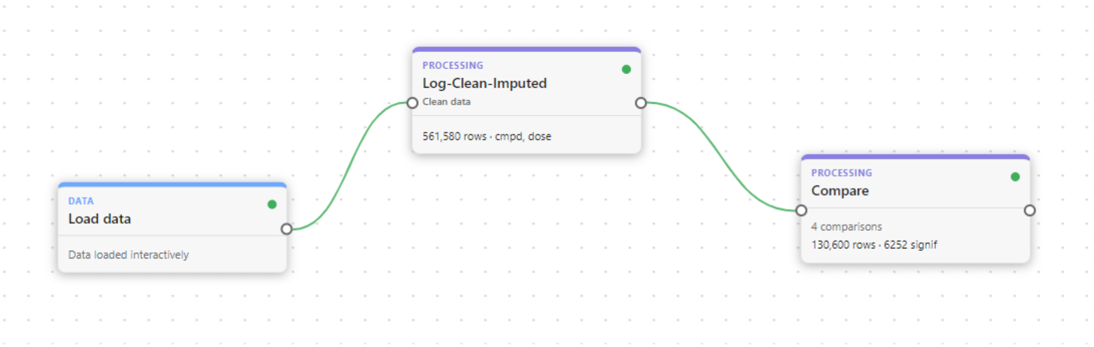

You can already see a note on the Compare node indicating the number of significant events found in the comparisons.

Next, we will see how we can create visualizations for our data, both QC visualizations generated from the “Log-clean-imputed” node or result plots generated from the “Processing -> Compare” node.

### 6. Visualization Nodes

ProteomeFlow offers numerous options for visualizations. The discussion of these will be divided in two parts, the QC visualizations created from the “Processing – Clean Data” node, and the comparison visualizations created from the “Processing – Compare” node.

#### 6.1. QC Visualizations

Start by dragging a node from the Processing – Clean Data (now named “Log-Clean-Imputed” if following the tutorial). This time, instead of choosing a new processing node, chose a visualization node.

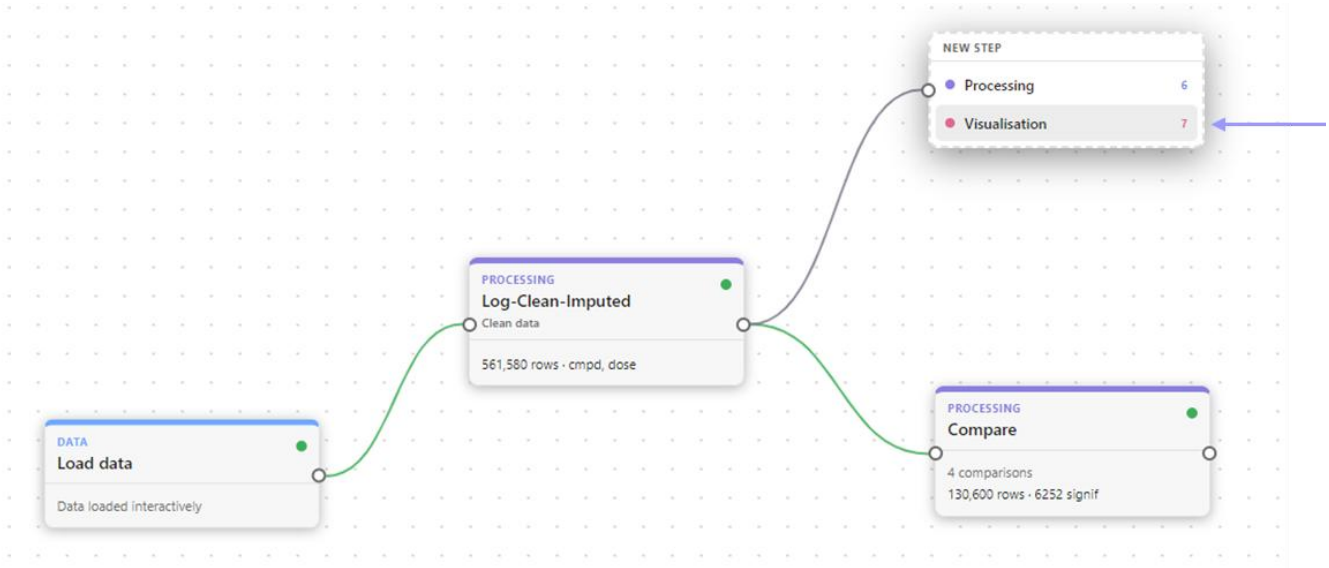



By creating a visualization node, you will be able to select from several different types of graphs which will be specific to the type of node that you dragged from.

In this case you will see options like “QC”, “Heatmap”, “Cluster”, etc. If this new node had been dragged from a Compare node you would see other options like “Volcano Plot”, as we’ll see below. For now, select all the visualizations and confirm by clicking “Add 7 visualizations as a group”.

The node will start running immediately. As the plots are generated, the circles before each plot will turn green. Plots currently running with flash yellow.

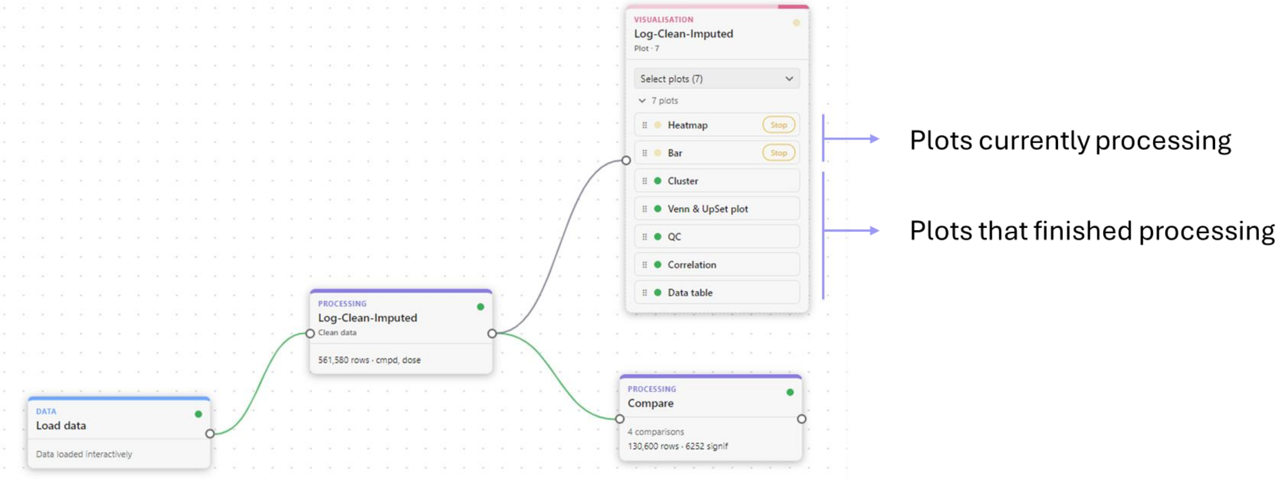


The plots are generated with default parameters. You can quickly access them in two different ways:

1. Click the “Results” button on the top right of the workflow dashboard to go into the results workspace, then navigate to the specific results page;
2. Click the “Open this plot’s tab in Results” in the top right corner of the visualization node to go directly to this node’s specific results page.

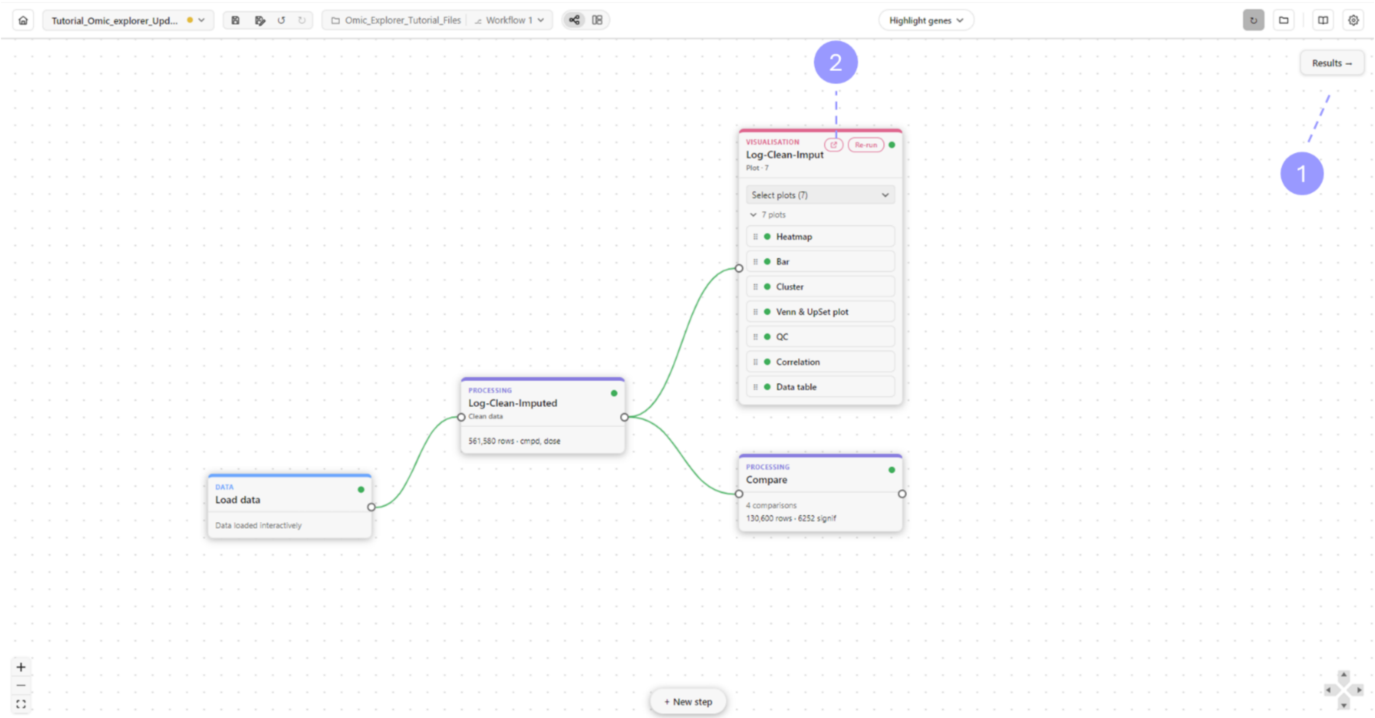


Importantly, each plot has its own parameters and customization options that can be adjusted. These can be accessed directly on the plot (as we’ll see later) or in the node tree by clicking each plot tile in the visualization node. See below the different options for the bar graph.

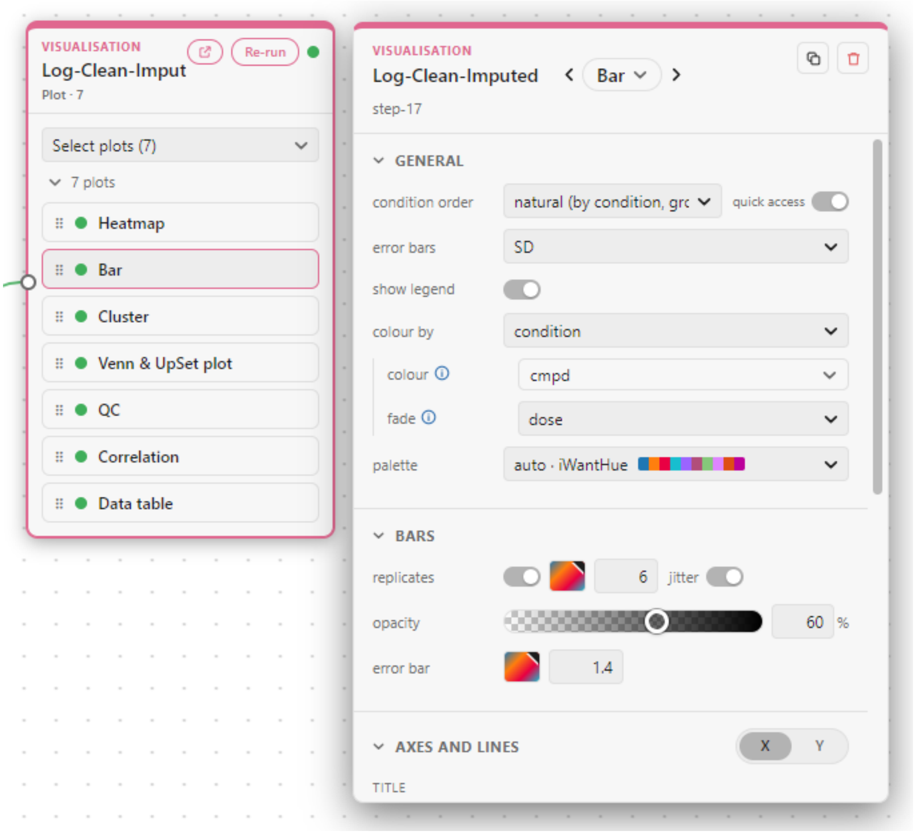


An overview of the QC results plots is shown below.

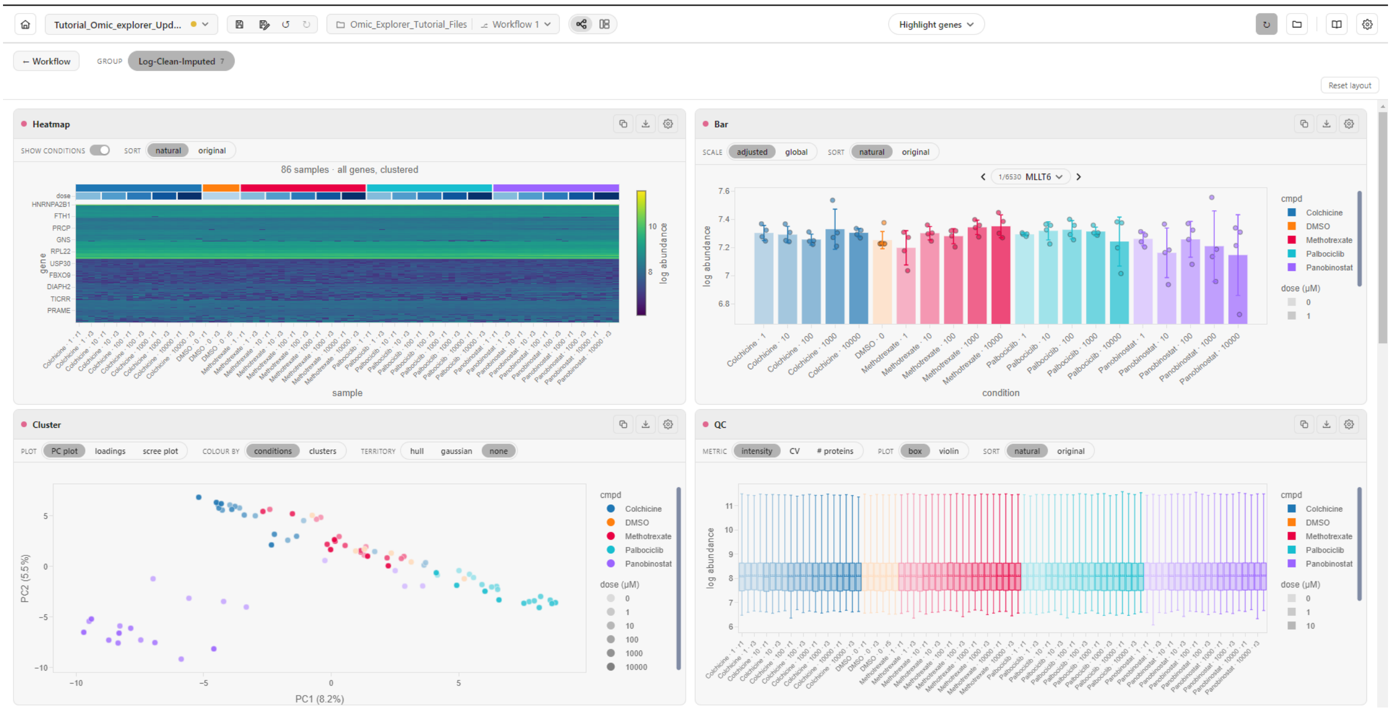

##### 6.1.1. Visualizing the plots

Now that we’ve set up our QC plots, let’s have a look at them. Shift the ProteomeFlow work area into the Results page by clicking on the “Results ->” button on the top right as indicated below.

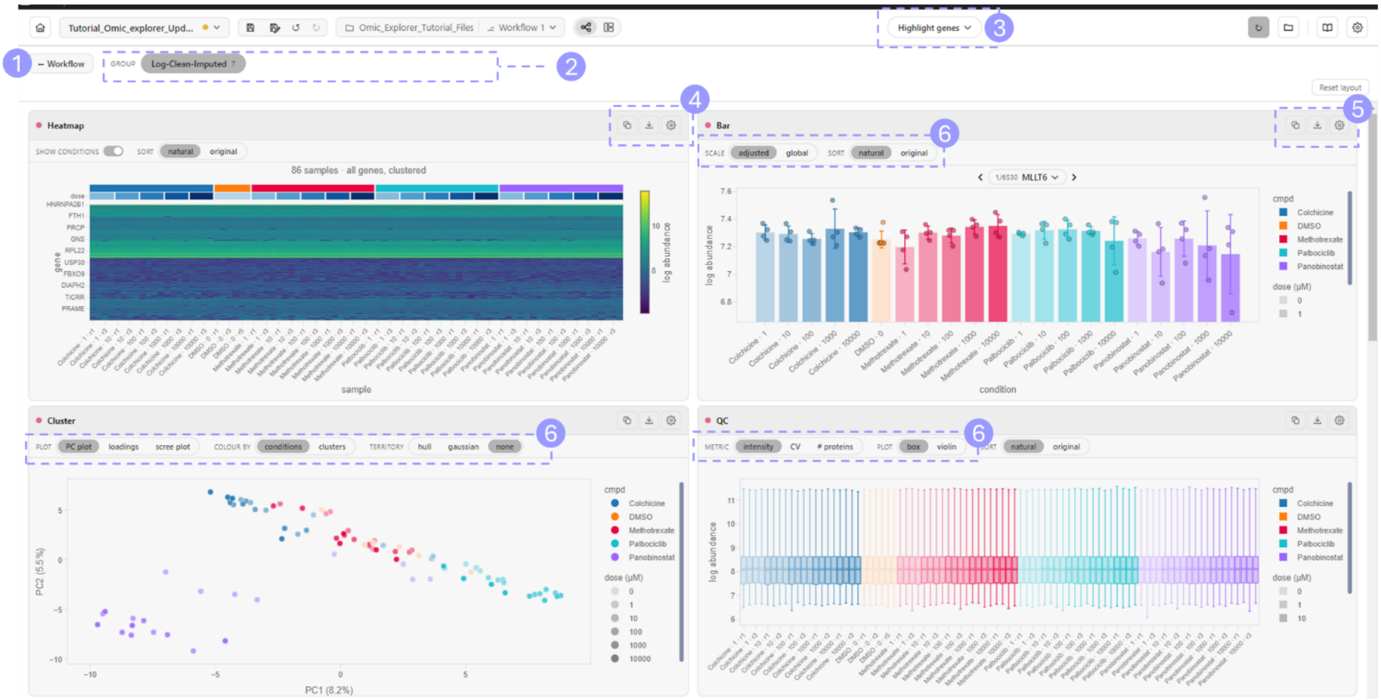



1. Workflow button. Click this button to go back to the node tree workspace.

2. Depending on your node tree, you may have multiple visualization nodes. You can chose which visualizations are being shown by clicking the buttons on the menu in the top left.

3. Highlight Genes. Use this tool to select proteins of interest that will be highlighted in your plots. A full description of this tool can be found in chapter 8.

4. Copy and download options; settings and customization options.

5. Plot-specific options.

When generating our plots we left all options on their default values. We will now see how to tweak these visualizations directly on a few plots. Let’s take the bar graph for example. This is how it currently looks (here, specifically, we’re looking at the protein MLLT6).

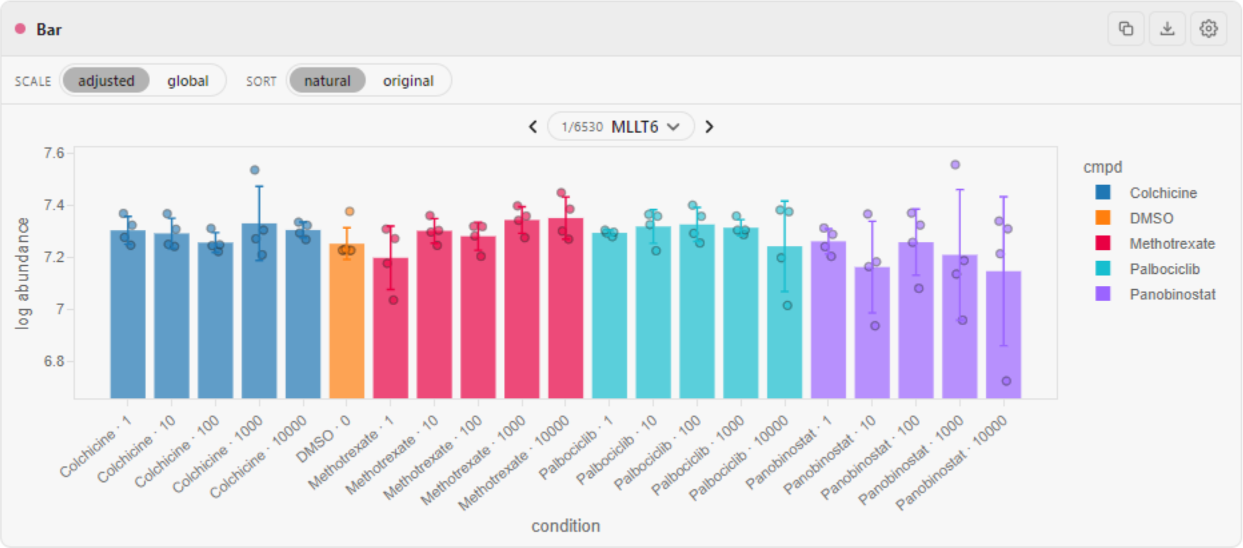


Click the settings button in the upper right corner of the bar graph section. A settings pop-up should show up. Let’s select a “fade” option for dose. Click apply.

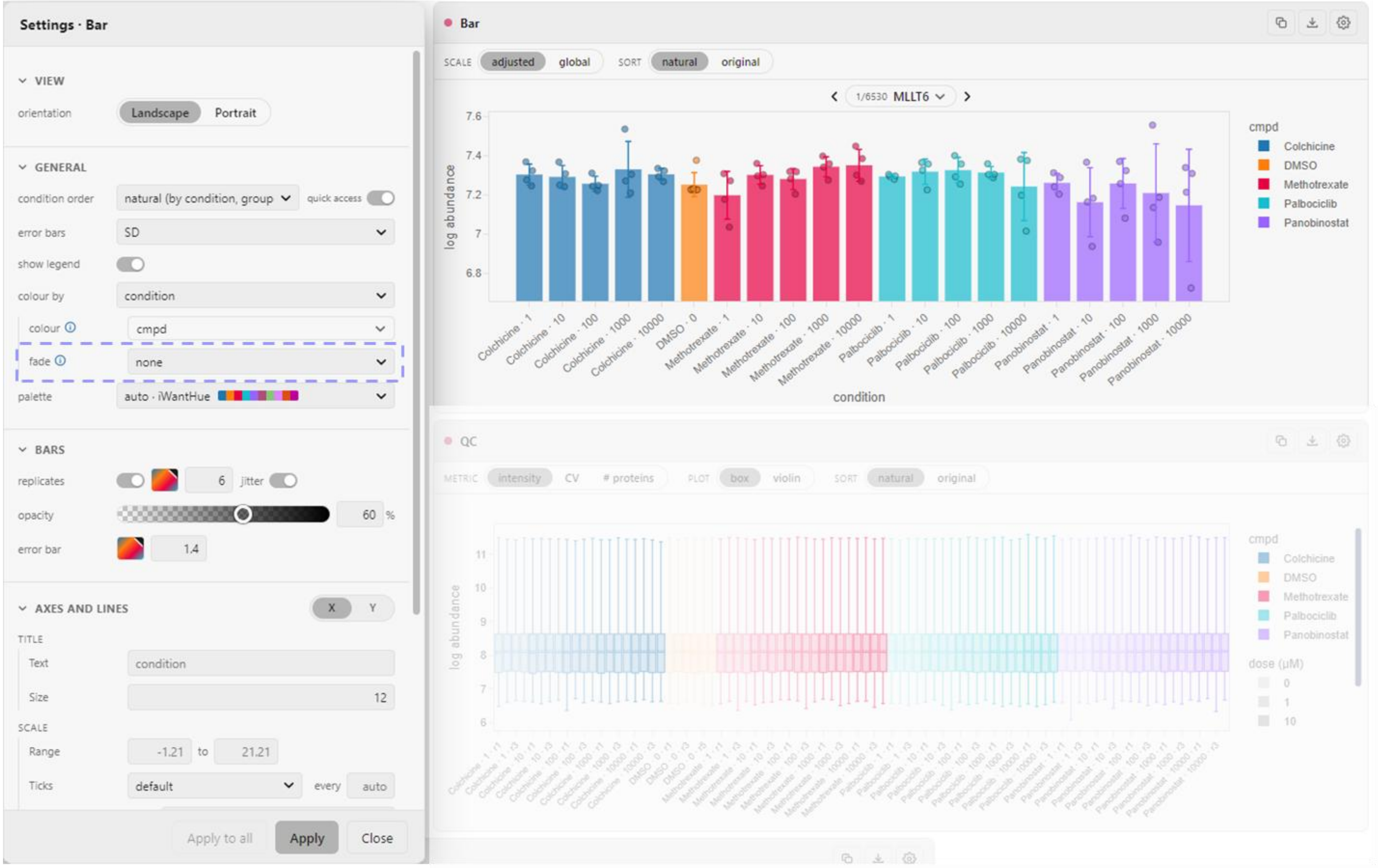


The graph will change dynamically and now include different shades of the selected colors in accordance with the specific dose for that bar in the graph, offering a more intuitive look into how dosage affects the data.

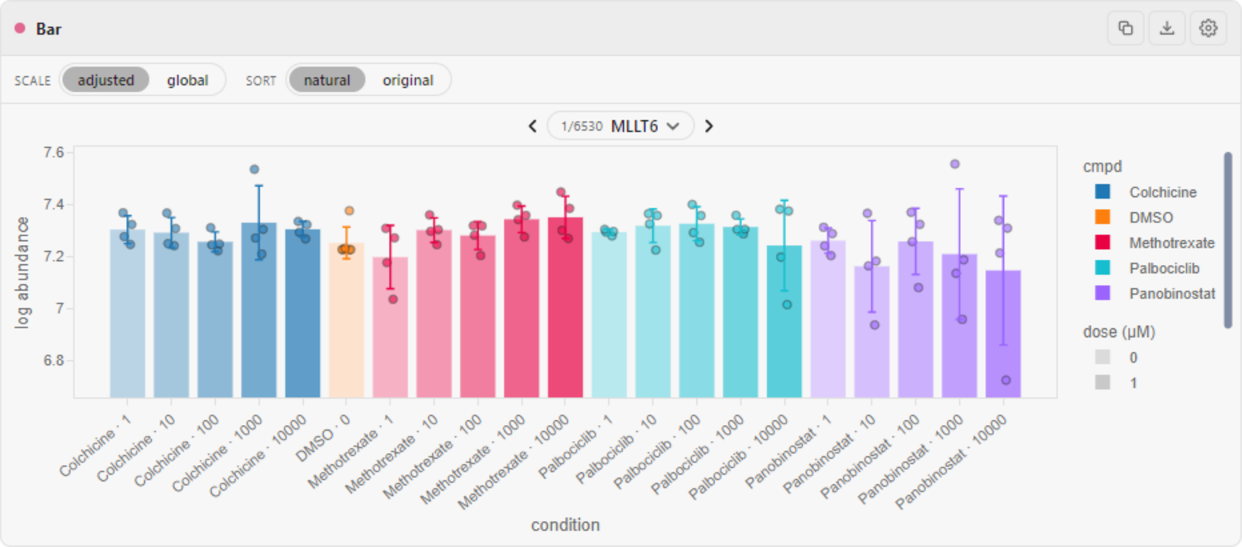



We’ve looked at the bar graph, now let’s look at the PCA. The default graph will show each sample as a dot and plot each replicate.

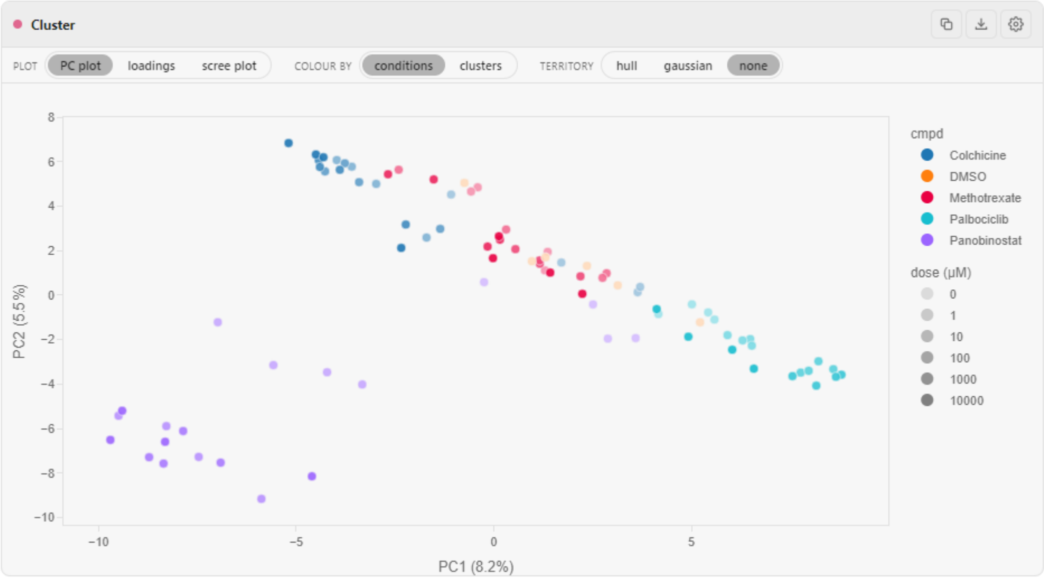



The PCA has a lot of options for customization data processing. One popular option is to delimit the different conditions with a filled circle area encompassing the different samples in a cluster. Change the “Territory” option from “none” to “gaussian” and in the settings change to “color by cmpd”.

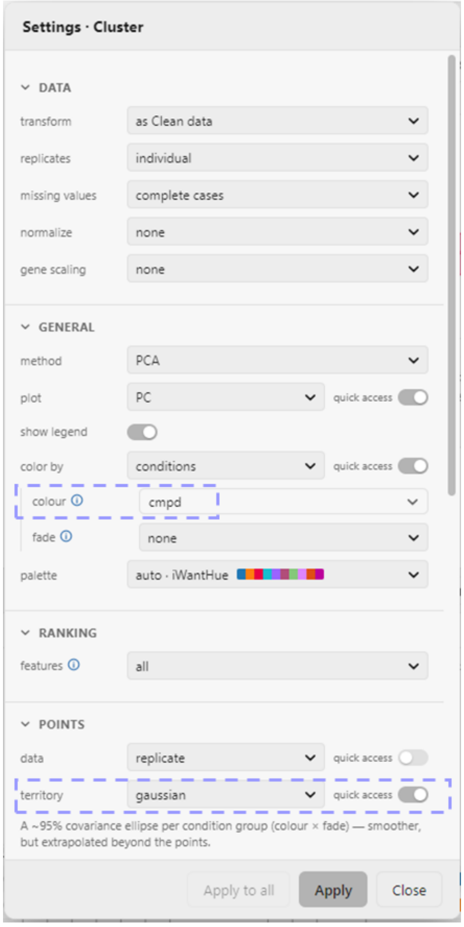


Each compound will now be represented by a colored area.

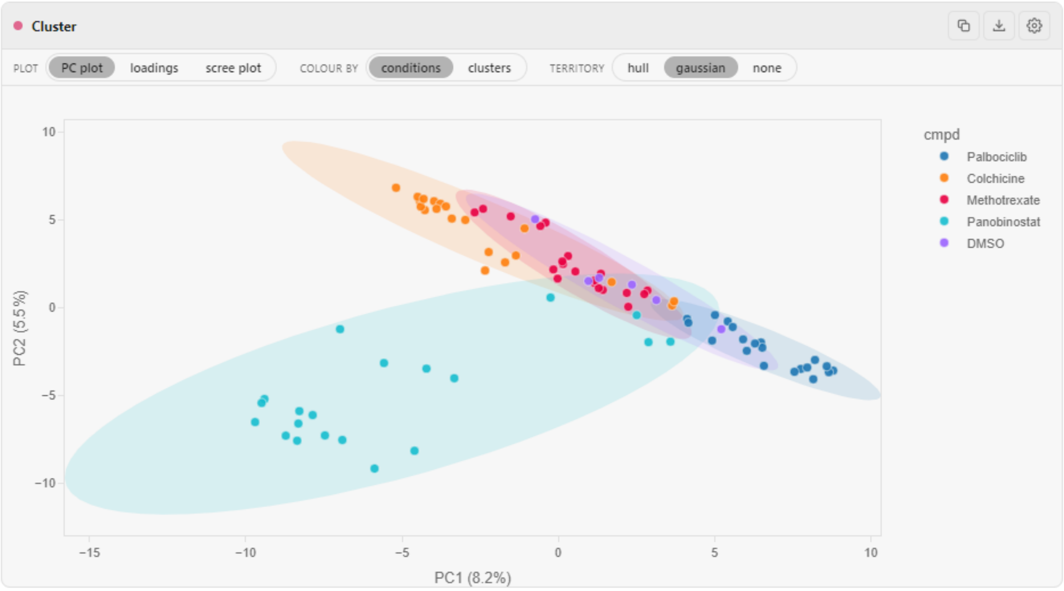

The QC plot will give you a quick lool at how some important metrics vary across your experiment. You can get an overview of the overall intensity of the runs.

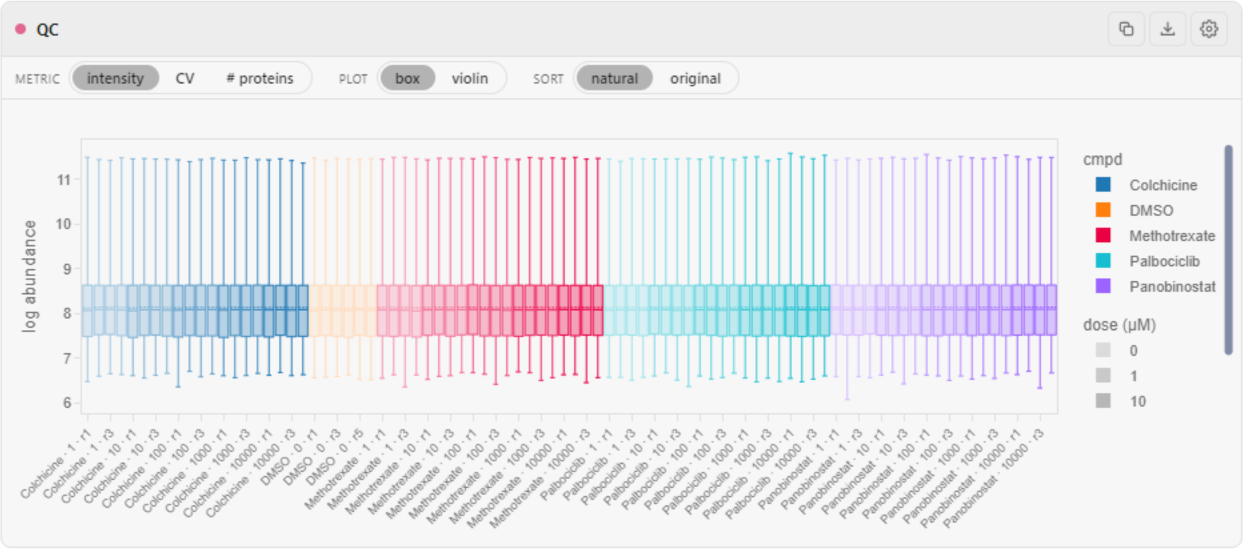



You can see the CVs for each condition.

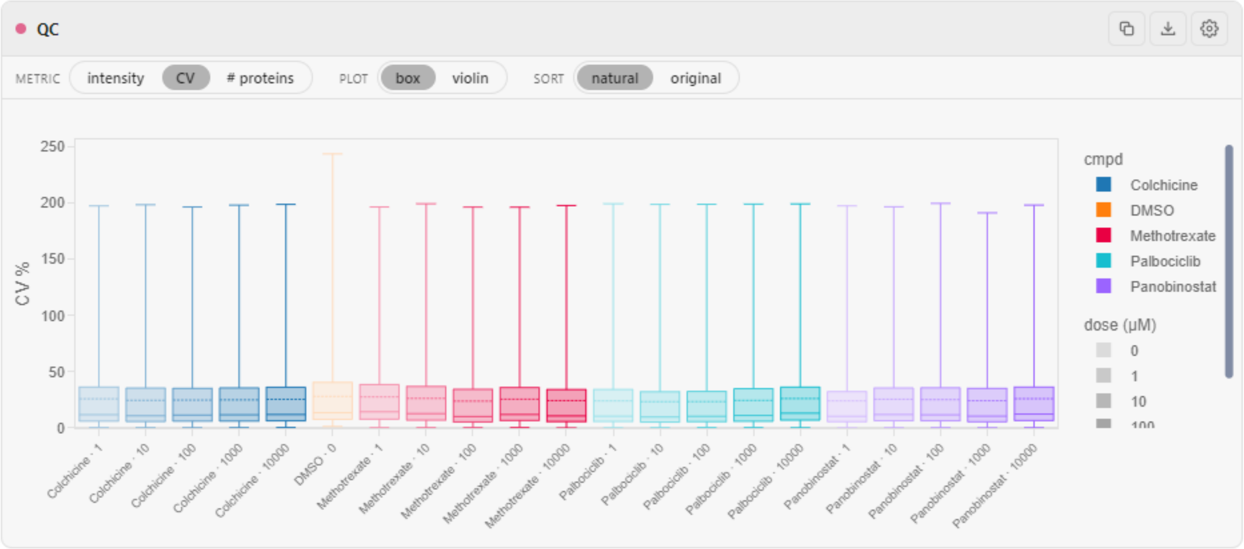

Which can also be changed to a violin pot.

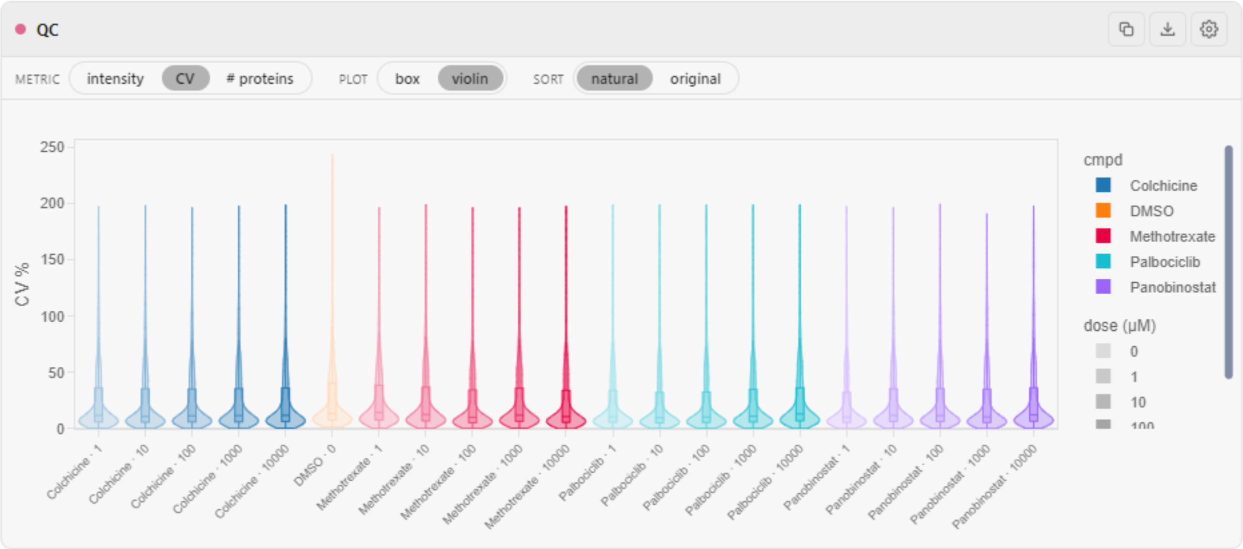


And also see how the number of identified proteins varies across the samples. It will even differentiate between imputed and non imputed data, which is relevant in our case. This can be toggled by clicking the legend (measured versus imputed).

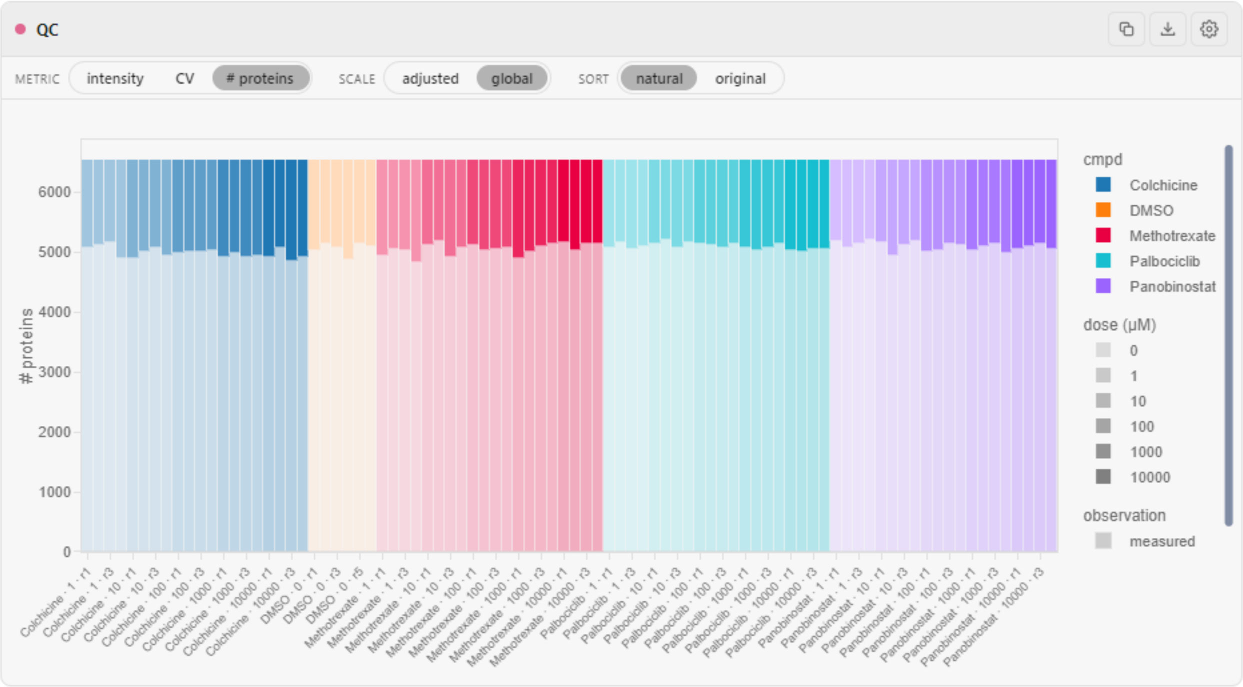

It is worth mentioning in this section is that you can customize your workspace to your liking by dragging and resizing every plot. In our case, we have a lot of samples, so we could use a longer heatmap, but the PCA doesn’t need to be as big as it is. We can easily resize them by dragging from the edges to achieve something like this:

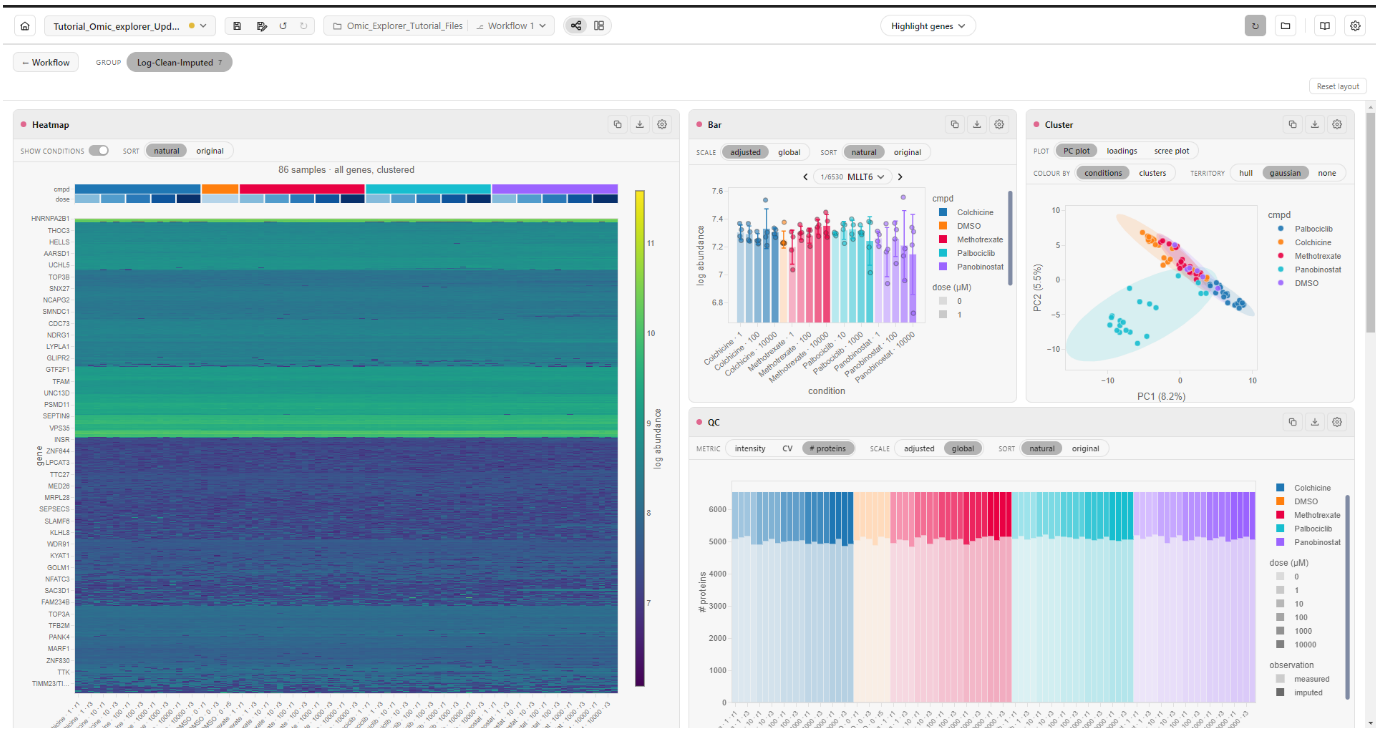



The different plots will adapt dynamically to your resizing action to avoid overlapping.

When you are happy with your visualizations you can directly copy and paste into an external document by clicking the “copy” button in the top right corner of each plot. In addition to this, you can use the download button to save the plot into your computer.

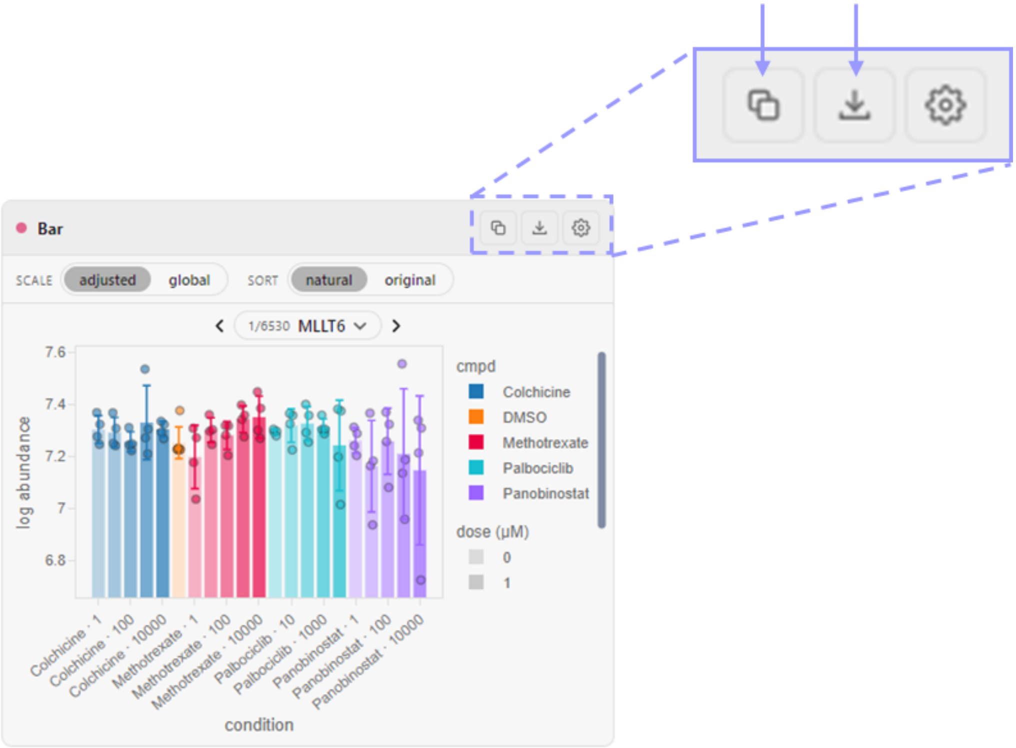


The following sections will showcase the available visualizations resulting from the “clean data” node.

##### 6.1.2. Heatmap

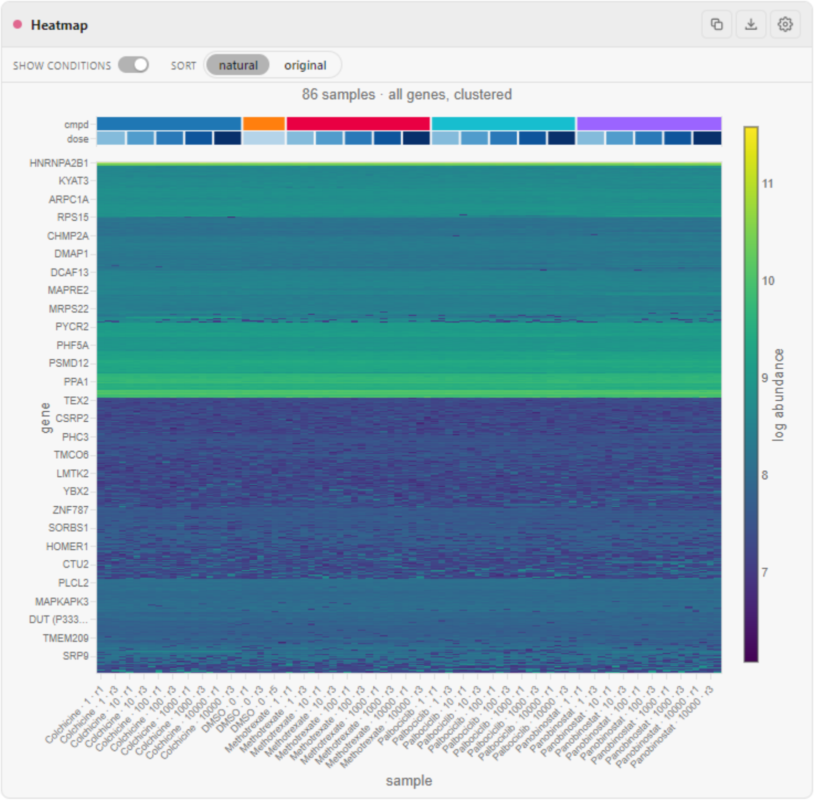

##### 6.1.3. Bar

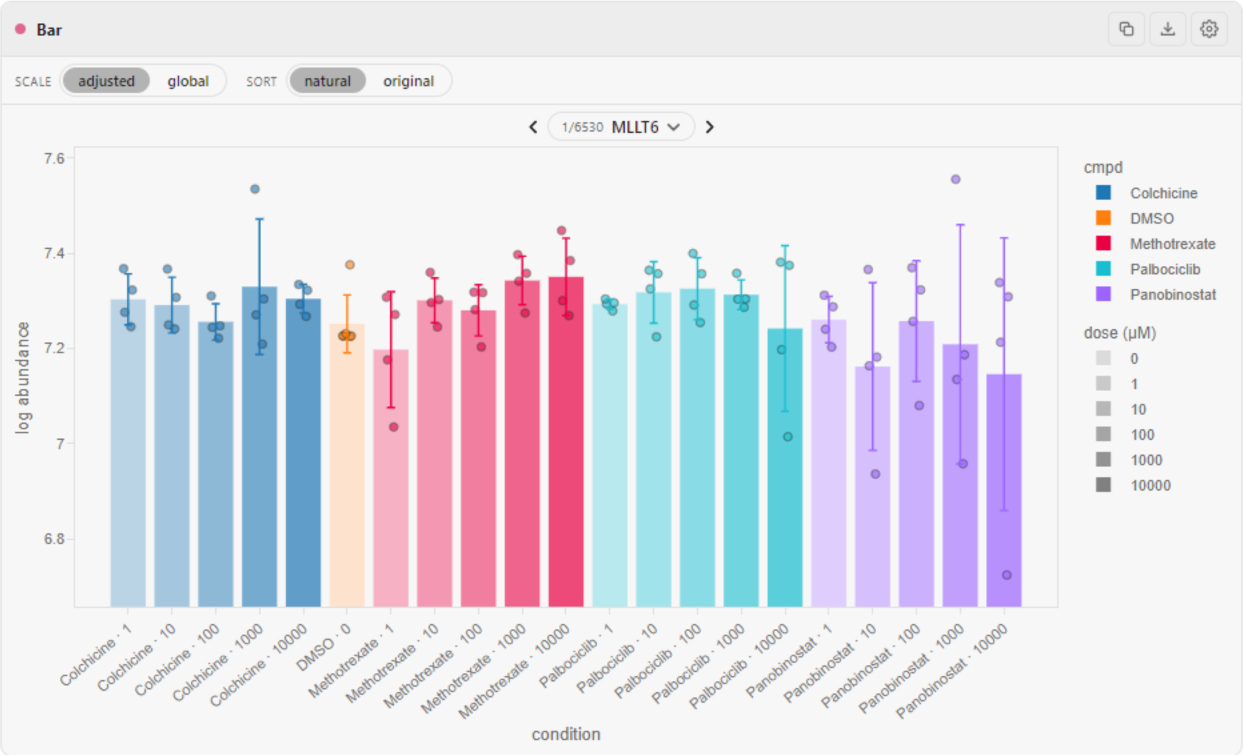


##### 6.1.4. Cluster (PCA)

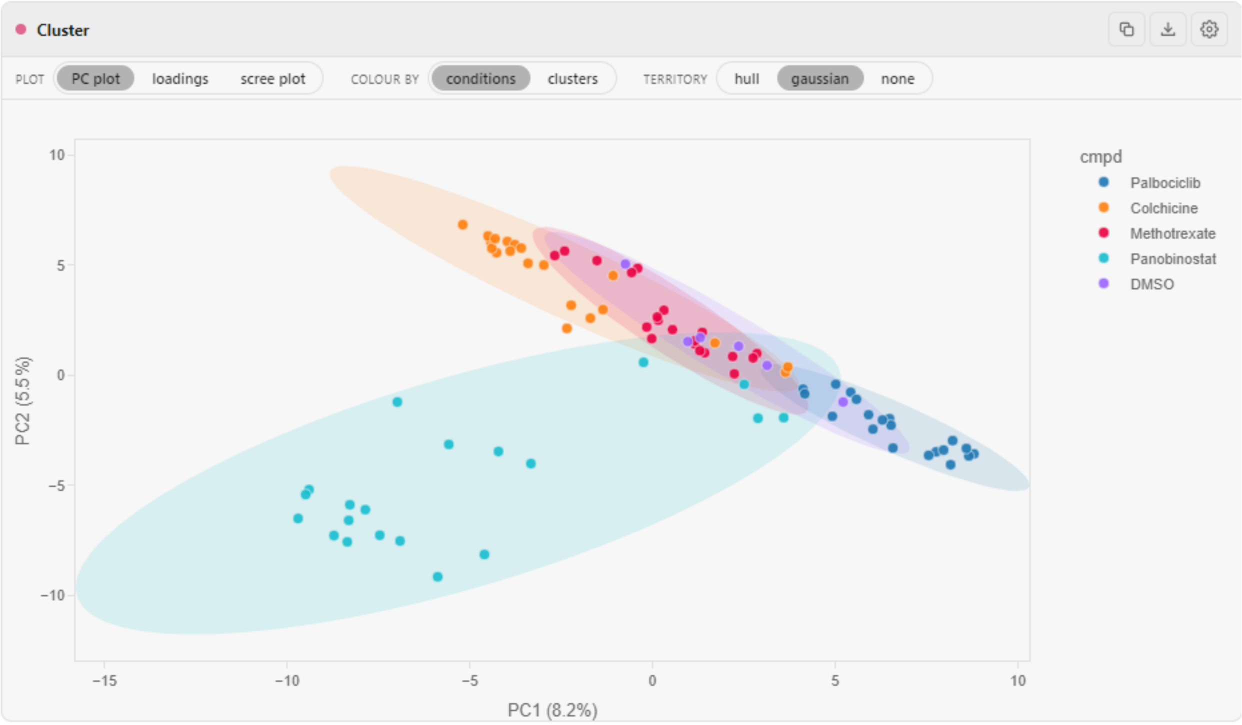

### 6.1.5. QC

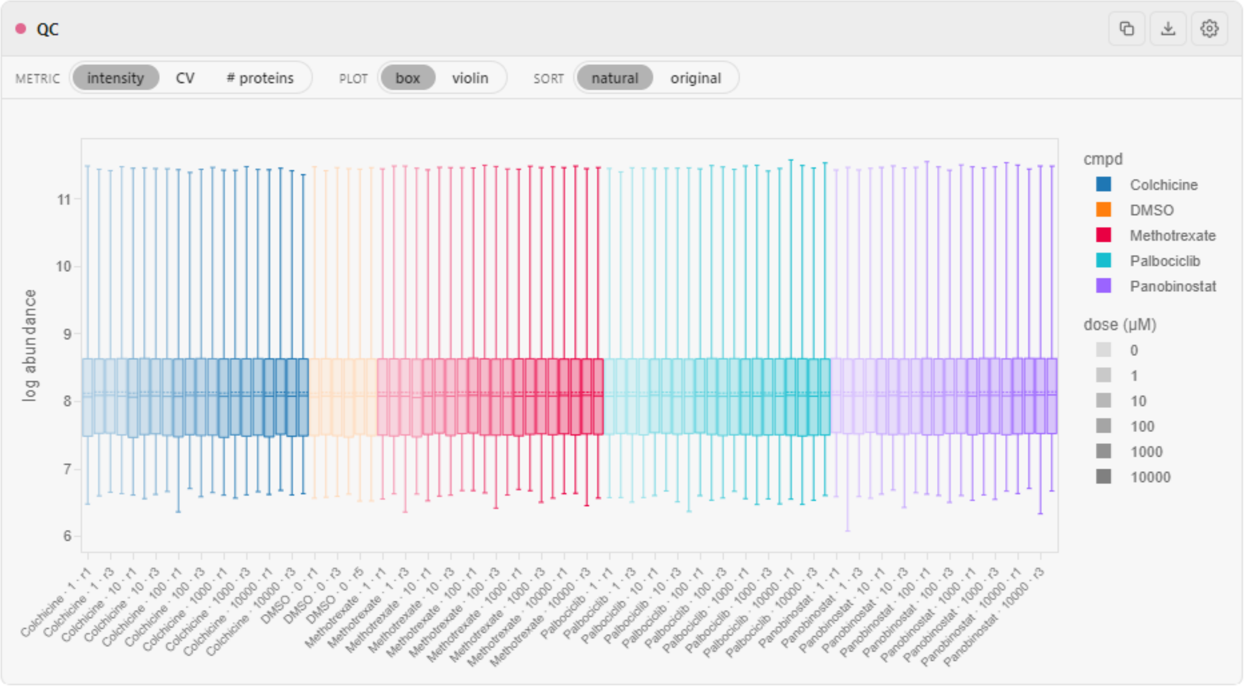


##### 6.1.6. Correlation

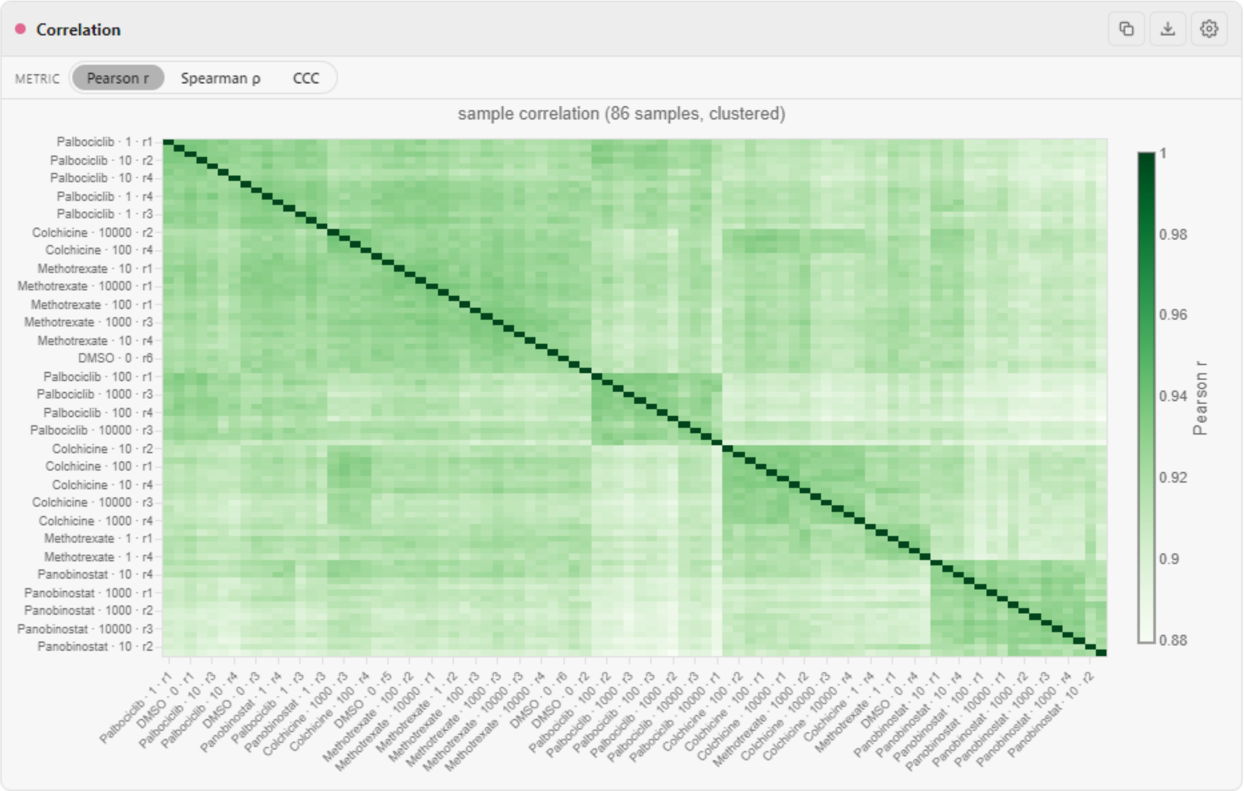

##### 6.1.7. Venn Diagram and UpSet Plot

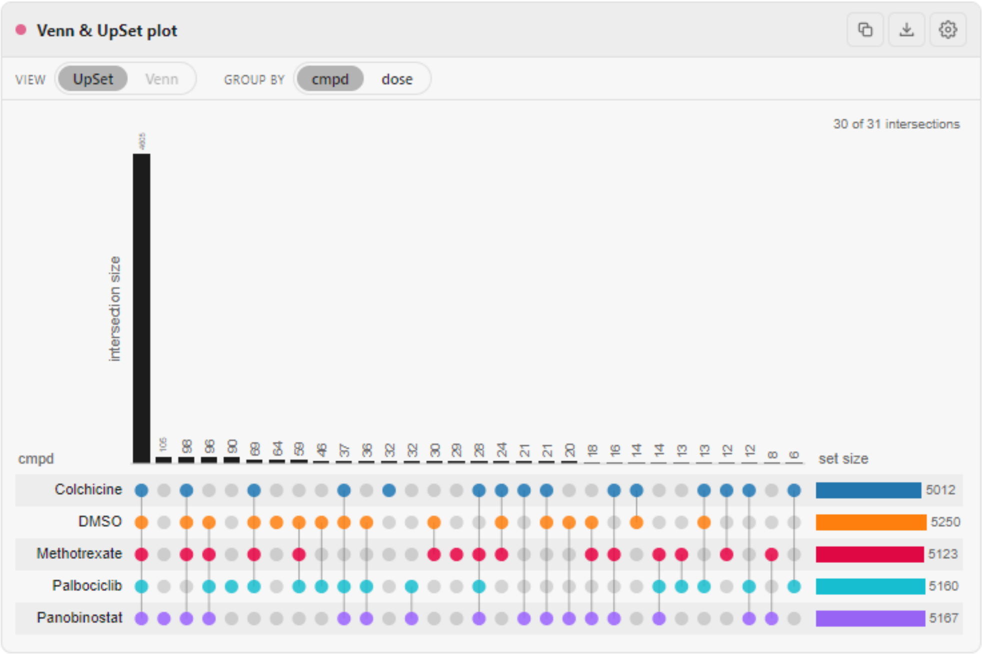



##### 6.1.8. Data Table

**Data table**

VIEW Matrix Long QC COLOUR

Search all columns... Reset

| uniqID | gene | cmpd **Palbociclib**<br>dose **1**<br>rep **1** | cmpd **Palbociclib**<br>dose **10**<br>rep **1** | cmpd **Palbociclib**<br>dose **100**<br>rep **1** | cmpd **Palbociclib**<br>dose **1000**<br>rep **1** | cmpd **Palbociclib**<br>dose **10000**<br>rep **1** | cmpd [illegible]<br>dose [illegible]<br>rep [illegible] |
|---|---|---|---|---|---|---|---|
| Q6DN90 | IQSEC1 | 7.129 | 7.489 | 7.601 | 7.442 | 7.458 | |
| Q9NVN8 | GNL3L | 8.330 | 8.337 | 8.337 | 8.255 | 8.135 | |
| Q9NRB3 | CHST12 | 7.645 | 7.820 | 7.861 | 7.793 | 7.756 | |
| O60573 | EIF4E2 | 7.775 | 7.871 | 7.767 | 7.739 | 7.735 | |
| P06746 | POLB | 8.374 | 8.427 | 8.413 | 8.373 | 8.387 | |
| Q969Q5 | RAB24 | 7.603 | 7.458 | 7.576 | 7.550 | 7.669 | |
| O43566 | RGS14 | 8.329 | 8.429 | 8.389 | 8.399 | 8.348 | |
| P23025 | XPA | 7.177 | 7.088 | 7.364 | 7.422 | 7.739 | |

6,530 rows

#### 6.2. Comparison Visualizations

Click on the “<- Workflow” button on the top left of the workspace to go back to the node tree.

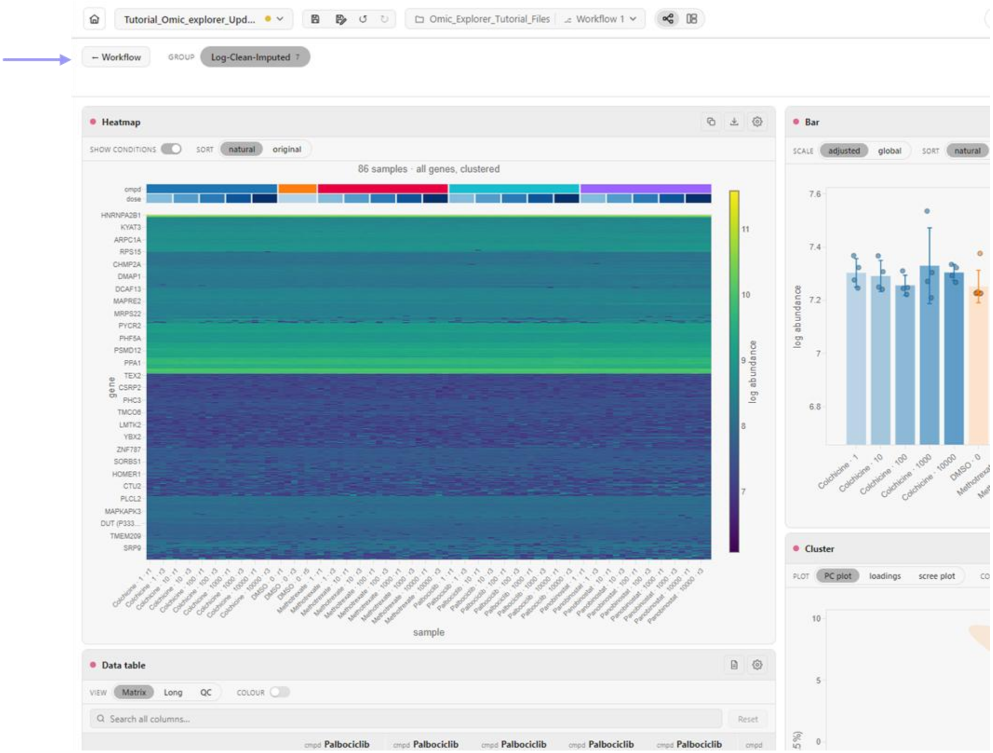


Now let’s add a visualization node dragged from the “Processing – Compare” node created earlier. You will notice the available visualizations will different. Like before, let’s select all of them.

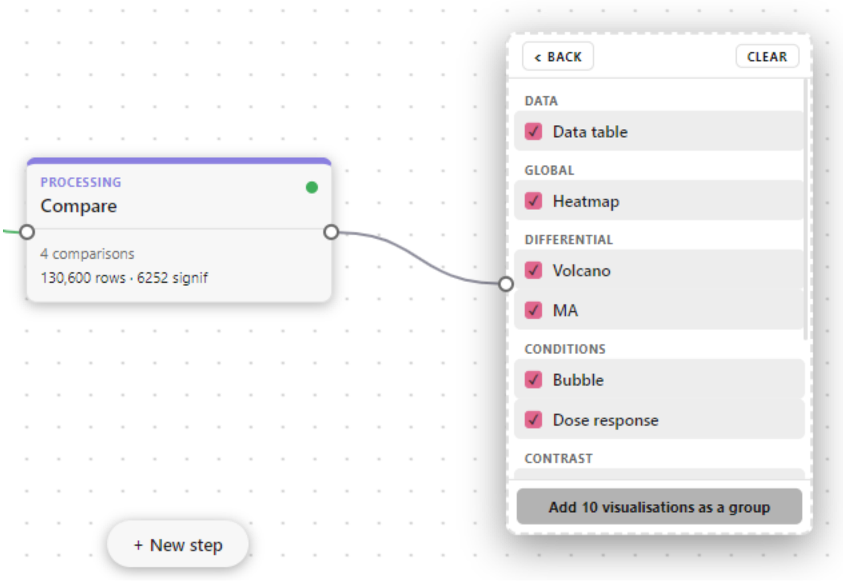

Also, like before, you can go one by one and select some presets of interest. We will again leave these at their default values for the purpose of this tutorial and change some of them later directly on the Results workspace. Again, you will notice that the dots on the left of each plot will gradually change to pulsing yellow while running, followed by turning green when finished. Note that some plots like the “Enrichment” and “STRING network” may take a bit longer to process (up to 1-2 minutes depending on data complexity).

Our current node tree should look like this:

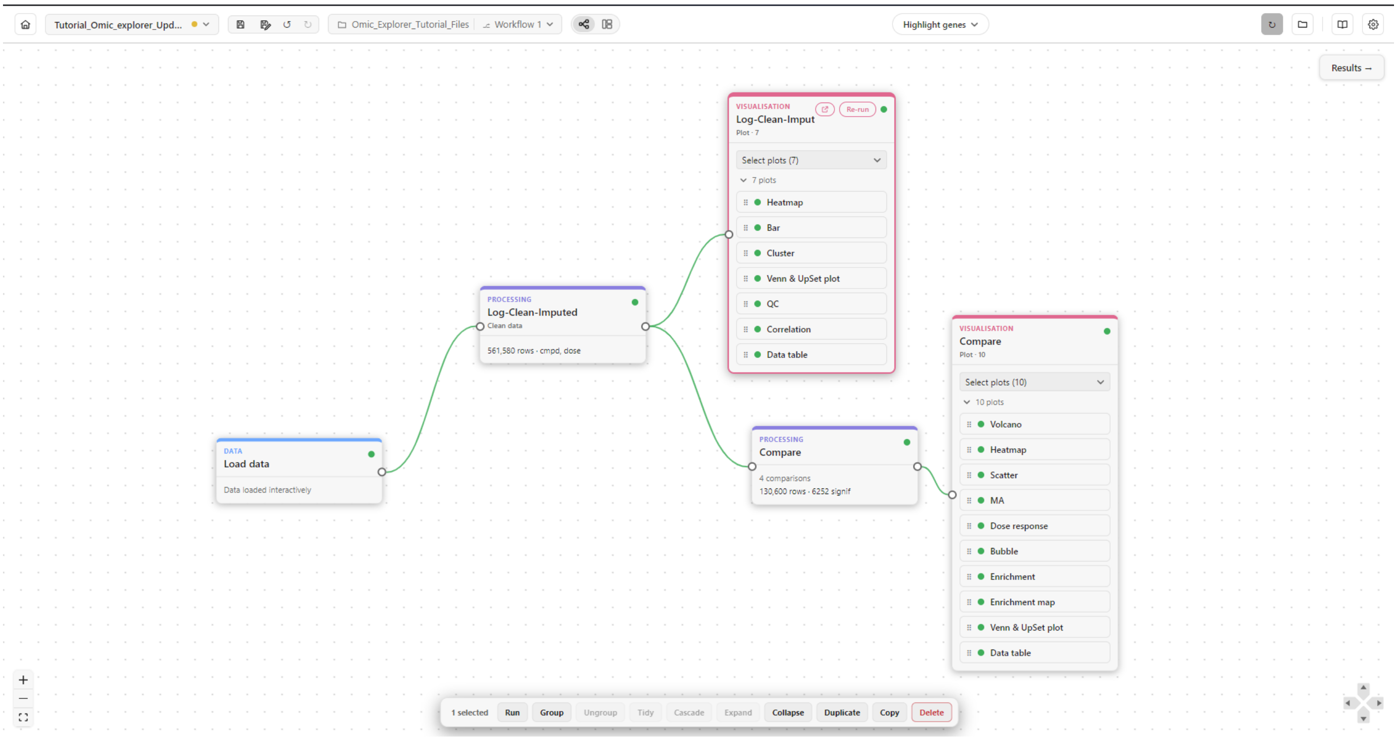



Change back to the “Results” page and let’s look at each of these plots individually. You may land on the QC/Clean Data Visualization page. Change to the Compare page in the top menu bar as indicated below.

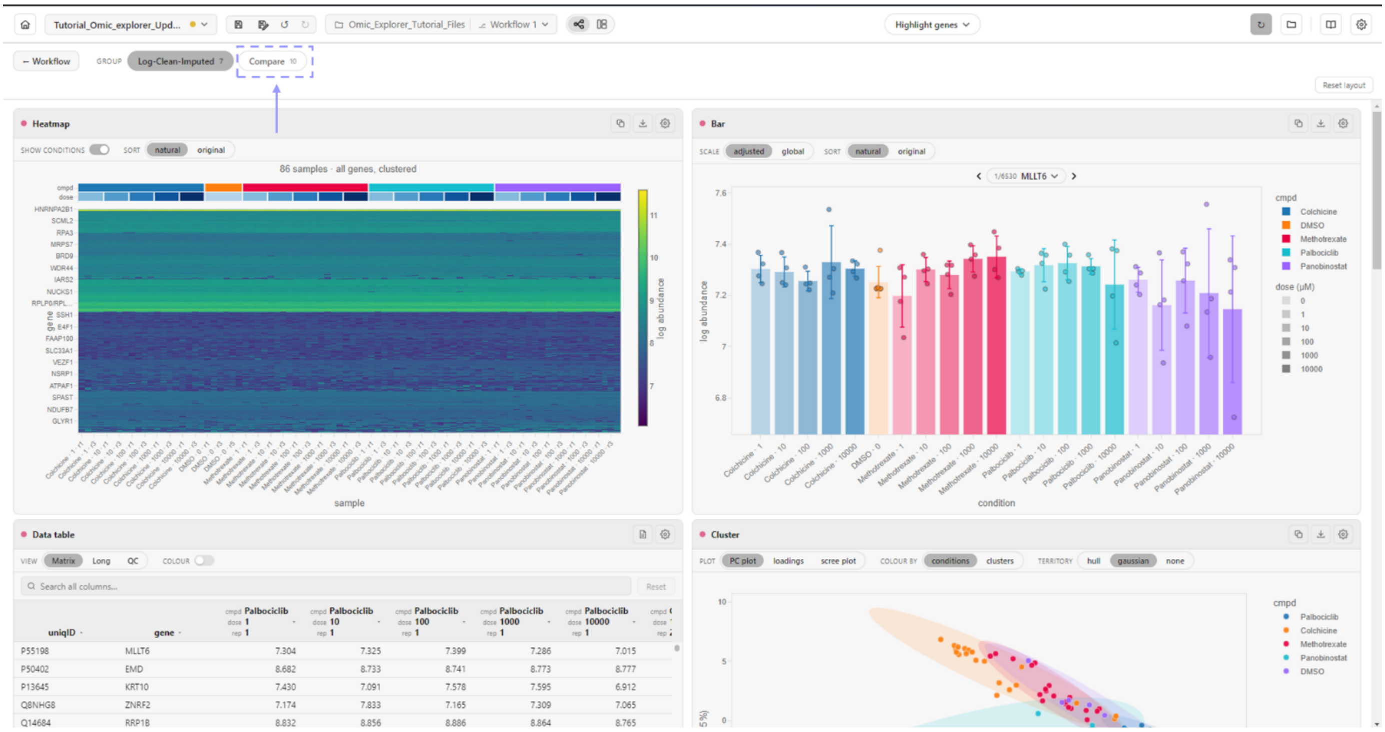



| uniqID | gene | cmpd Palbociclib<br>dose 1<br>rep 1 | cmpd Palbociclib<br>dose 10<br>rep 1 | cmpd Palbociclib<br>dose 100<br>rep 1 | cmpd Palbociclib<br>dose 1000<br>rep 1 | cmpd Palbociclib<br>dose 10000<br>rep 1 | cmpd [illegible]<br>dose [illegible]<br>rep [illegible] |
|---|---|---|---|---|---|---|---|
| P55198 | MLLT6 | 7.304 | 7.325 | 7.399 | 7.286 | 7.015 | |
| P50402 | EMD | 8.682 | 8.733 | 8.741 | 8.773 | 8.777 | |
| P13645 | KRT10 | 7.430 | 7.091 | 7.578 | 7.595 | 6.912 | |
| Q8NHG8 | ZNRF2 | 7.174 | 7.833 | 7.165 | 7.309 | 7.065 | |
| Q14684 | RRP1B | 8.832 | 8.856 | 8.886 | 8.864 | 8.765 | |

You should then see something like this:

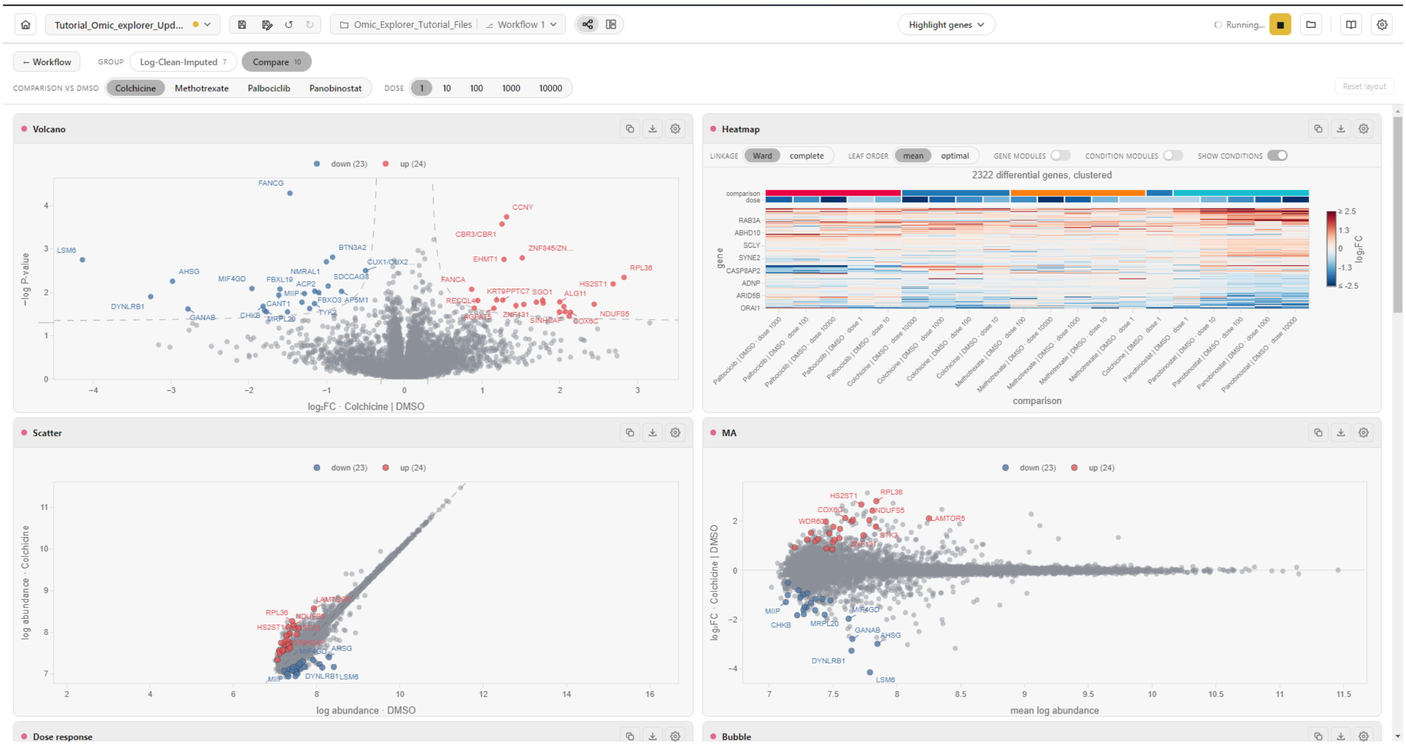



Importantly, remember that we have up to 20 comparisons if considering doses different conditions. You will by default see only the first one. You can explore the other comparisons by using the top panel highlighted below.

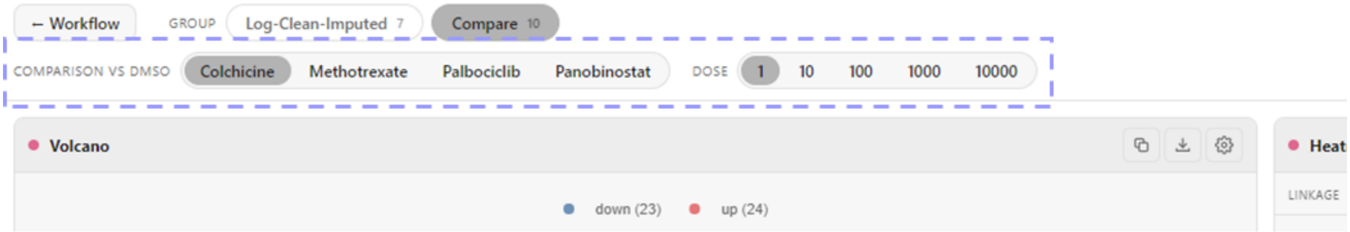


Let’s now look at all a few of the plots that we generated.

##### 6.2.1. Volcano

The volcano plot is one of the most popular plots in proteomics to display proteins that are significantly increased or decreased between two conditions. Our volcano plot is fully customizable, allowing dynamic adjustment of threshold limits, both in the settings or by dragging the dashed limits, as well as providing full control over the labelling of significant proteins and a diverse array of styling options, with possibility of customizing the dots in each significance area differently. The threshold limits can be changed to hyperbolic boundaries as shown below.

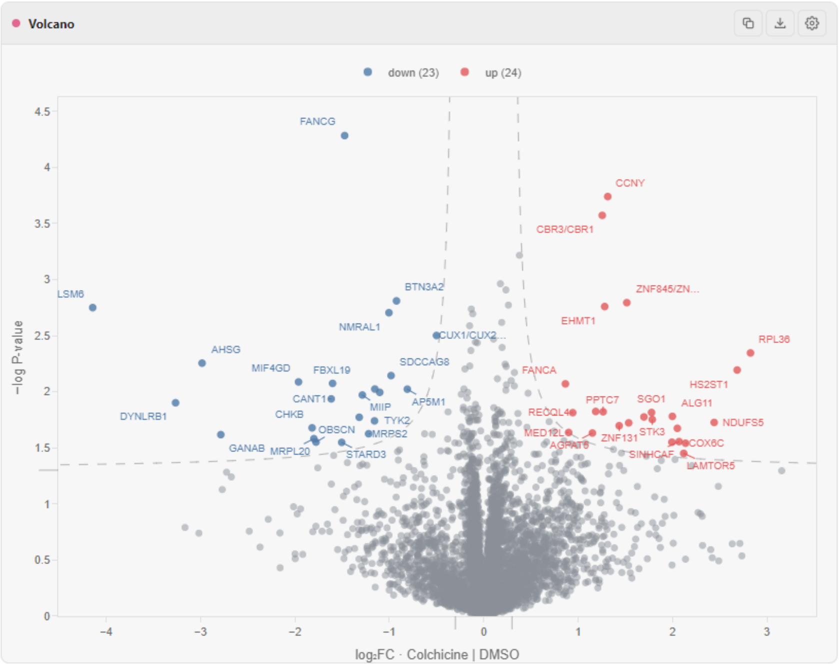

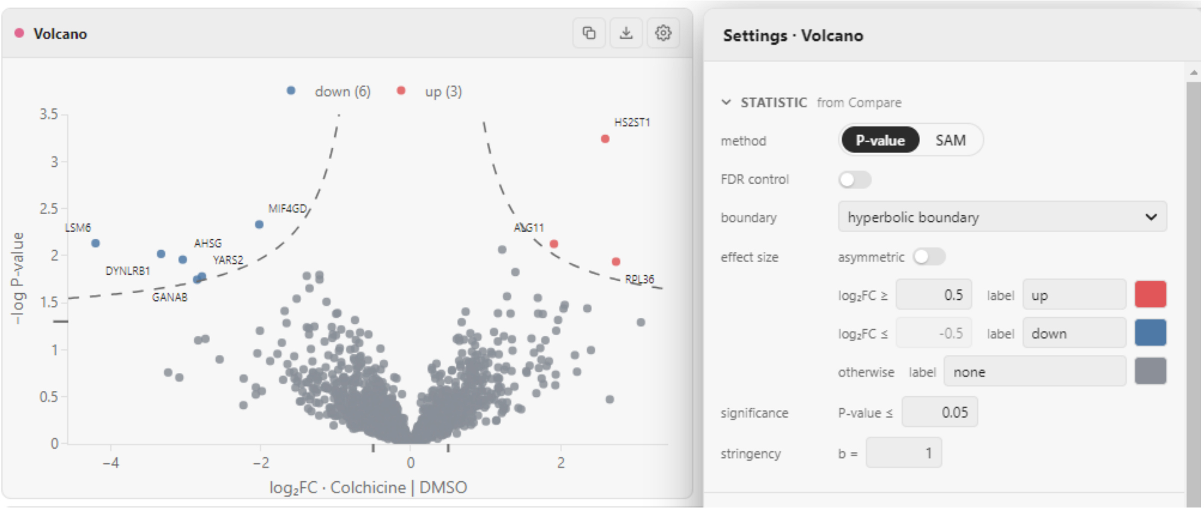

Volcano
down (6)
up (3)
−log P-value
3.5
3
2.5
2
1.5
1
0.5
0
−4
−2
0
2
$\log_2$FC · Colchicine | DMSO
LSM6
DYNLRB1
AHSG
MIF4GD
YARS2
GANAB
HS2ST1
ALG11
RPL36
Settings · Volcano
STATISTIC from Compare
method P-value SAM
FDR control
boundary hyperbolic boundary
effect size asymmetric
$\log_2$FC ≥ 0.5 label up
$\log_2$FC ≤ -0.5 label down
otherwise label none
significance P-value ≤ 0.05
stringency b = 1

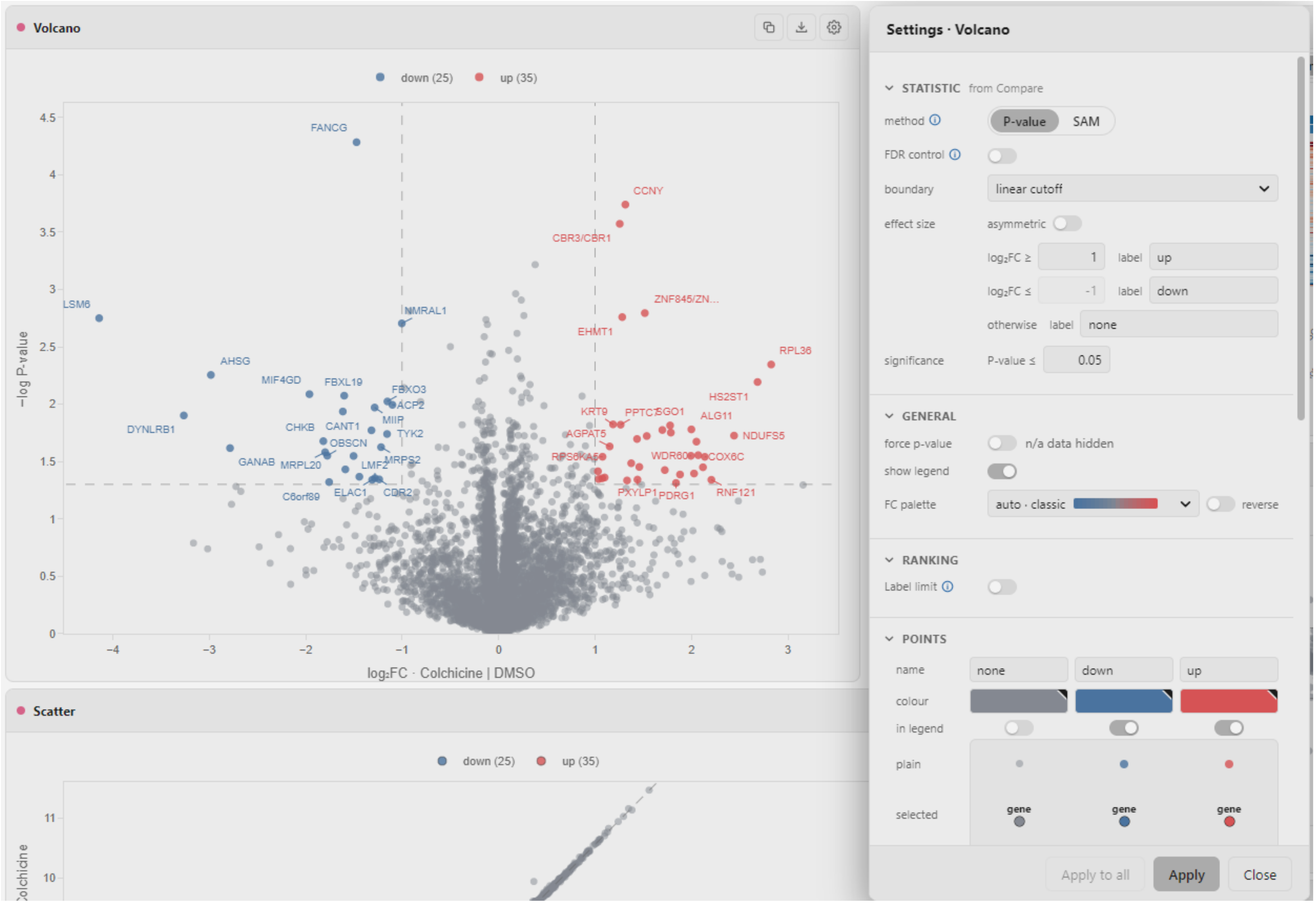

Volcano
down (25)
up (35)
−log P-value
4.5
4
3.5
3
2.5
2
1.5
1
0.5
0
−4
−3
−2
−1
0
1
2
3
$\log_2$FC · Colchicine | DMSO
FANCG
LSM6
NMRAL1
AHSG
MIF4GD
FBXL19
FBXO3
ACP2
DYNLRB1
CHKB
CANT1
MIIP
TYK2
OBSCN
GANAB
MRPL20
LMF2
MRPS2
C6orf89
ELAC1
CDR2
CCNY
CBR3/CBR1
ZNF845/ZN...
EHMT1
RPL36
HS2ST1
KRT9
PPTC7
SGO1
ALG11
AGPAT5
NDUFS5
RPS6KA5
WDR60
COX6C
PXYLP1
PDRG1
RNF121
Scatter
down (25)
up (35)
Colchidine
11
10
Settings · Volcano
STATISTIC from Compare
method P-value SAM
FDR control
boundary linear cutoff
effect size asymmetric
$\log_2$FC ≥ 1 label up
$\log_2$FC ≤ -1 label down
otherwise label none
significance P-value ≤ 0.05
GENERAL
force p-value n/a data hidden
show legend
FC palette auto · classic reverse
RANKING
Label limit
POINTS
name none down up
colour
in legend
plain
selected gene gene gene
Apply to all
Apply
Close

##### 6.2.2. Heatmap

The Heatmap offers a few customization options, mostly visual. Some recommended adjustments could be increasing the size of the plot in the workspace and limiting the number of genes to show to get a graph that is easier to interpret. With careful adjustment you may go from something like this (the default):

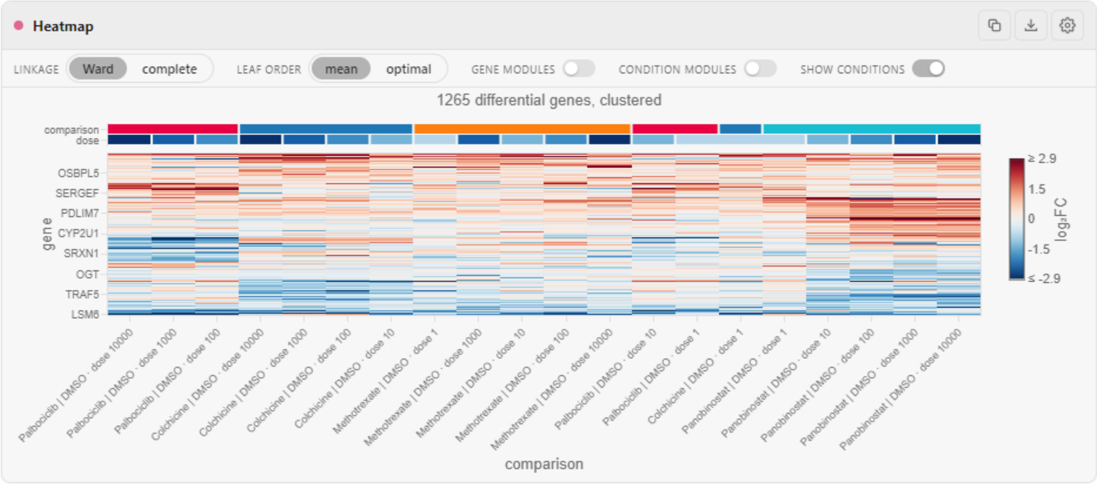


To something like this (increased size of plot by dragging from the edge and limited the visualization to the top 50 genes):

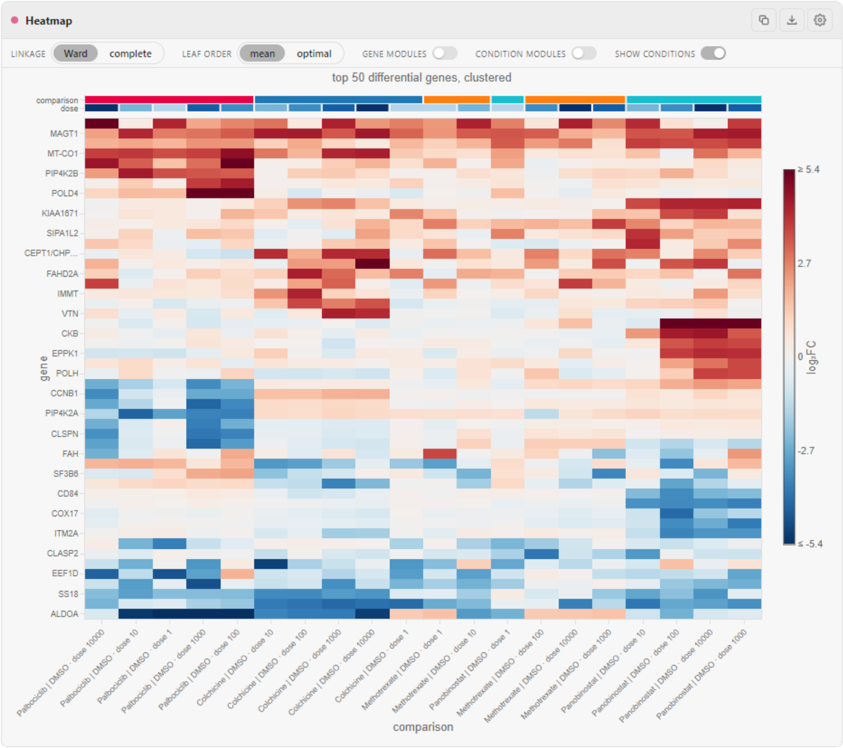

##### 6.2.3. Scatter

The Scatter plot offers a different way to look at the differential abundance of proteins between two samples, with similar customization options as other plots.

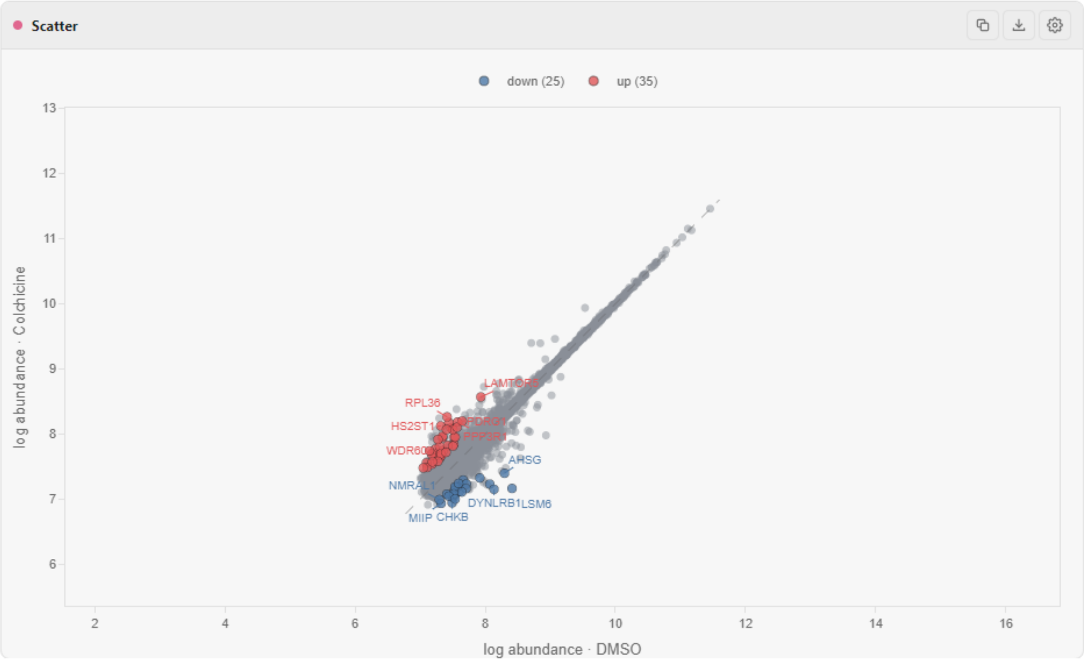


##### 6.2.4. MA Plot

The MA plot will show you the relationship between log2FC and the mean log abundance, with similar customization options as shown before. Significance thresholds will be inherited from the comparison definition as for the Scatter plot.

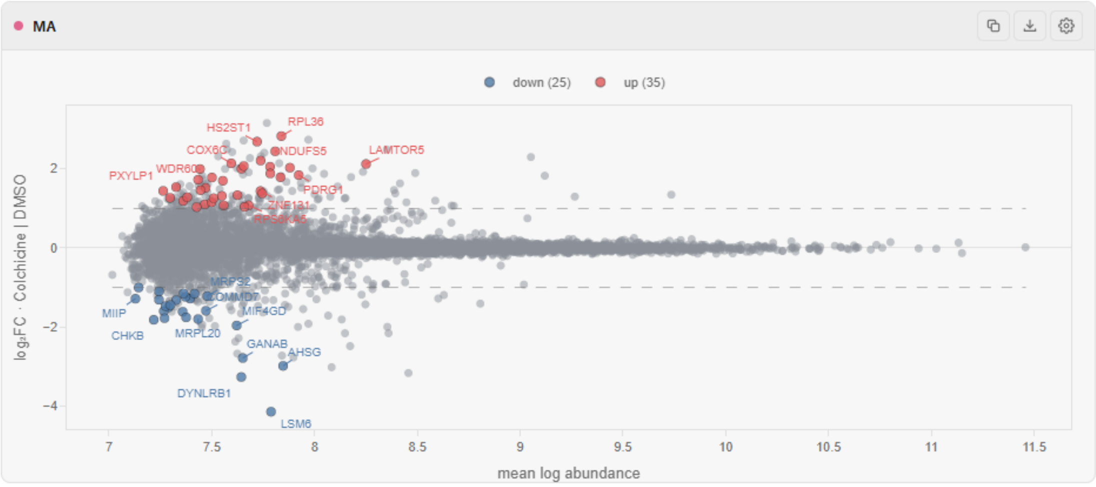

##### 6.2.5. Dose-response

Since our data contains different doses per compound, we’re able to plot some dose-response plots to visualize any concentration-dependent effects. These lines can be viewed globally, as shown below, where an n number of proteins will be highlighted, something which can be changed in the plot-specific settings. By default, it will highlight the top 10 genes. There is an additional processing node that performs curve fitting in CurveCurator’s style and calculated curve parameters.

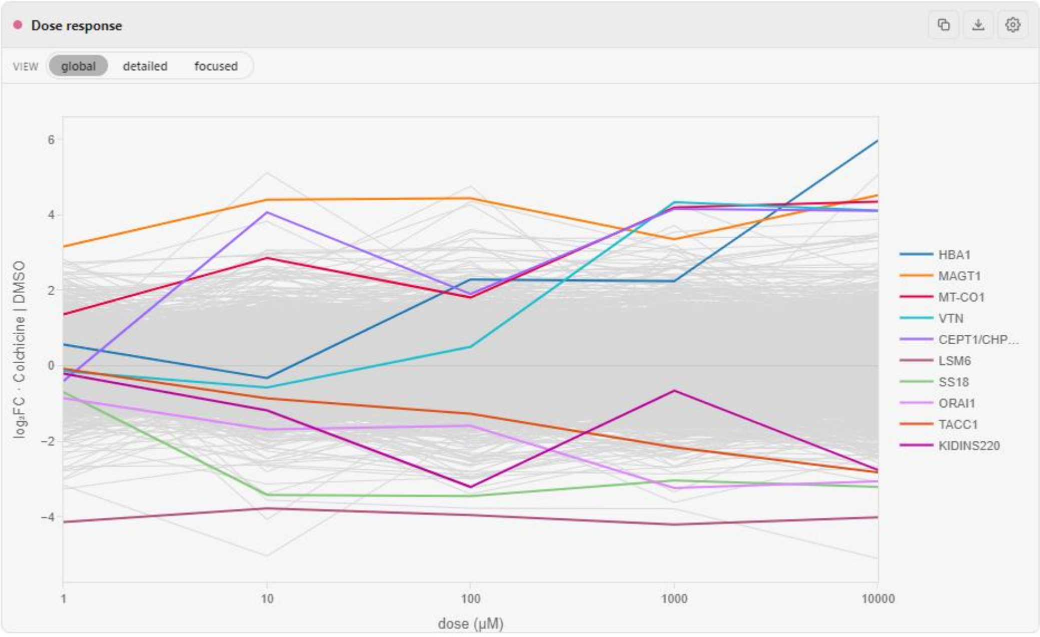


One cool feature of ProteomeFlow is that plots are interconnected and dynamically react to your actions when highlighting a protein. If you try highlighting one dose response curve by hovering over one of the vertices of the curves, that protein will be highlighted in the surrounding plots as shown below with the protein ORAI1. Likewise, hovering over a dot in the scatter plot or the MA plot will highlight the dose-response curve of that protein in the Dose-response graph (you may need to click the protein/dot).

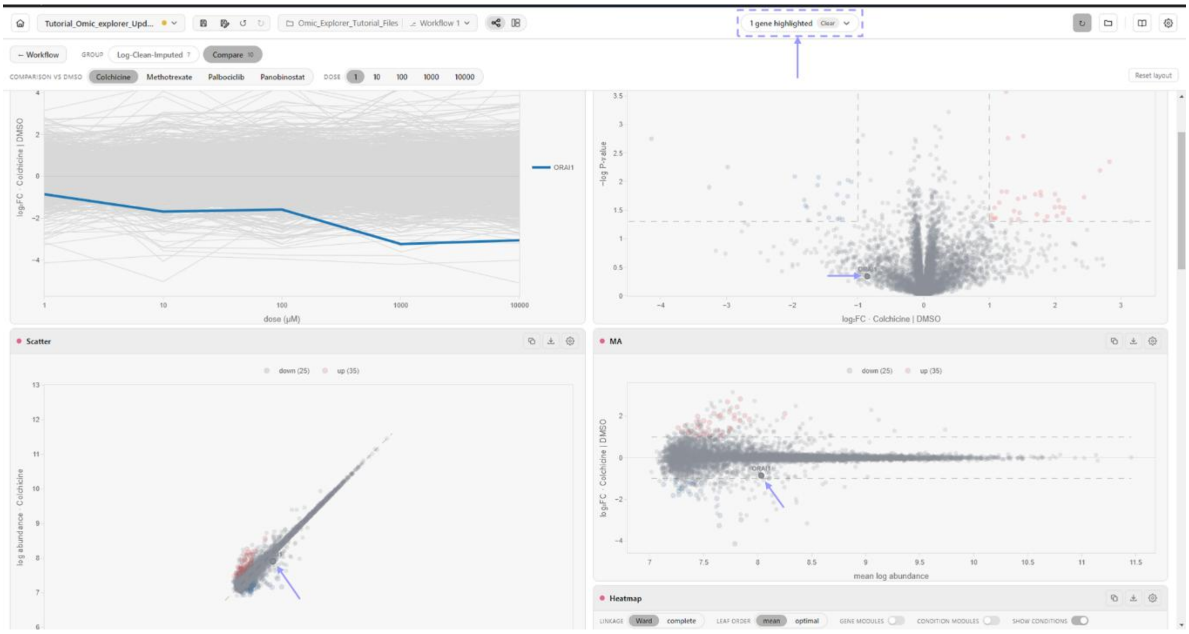


You can select multiple proteins by clicking dots in sequence. These proteins will be dynamically highlighted in the other plots, when relevant.

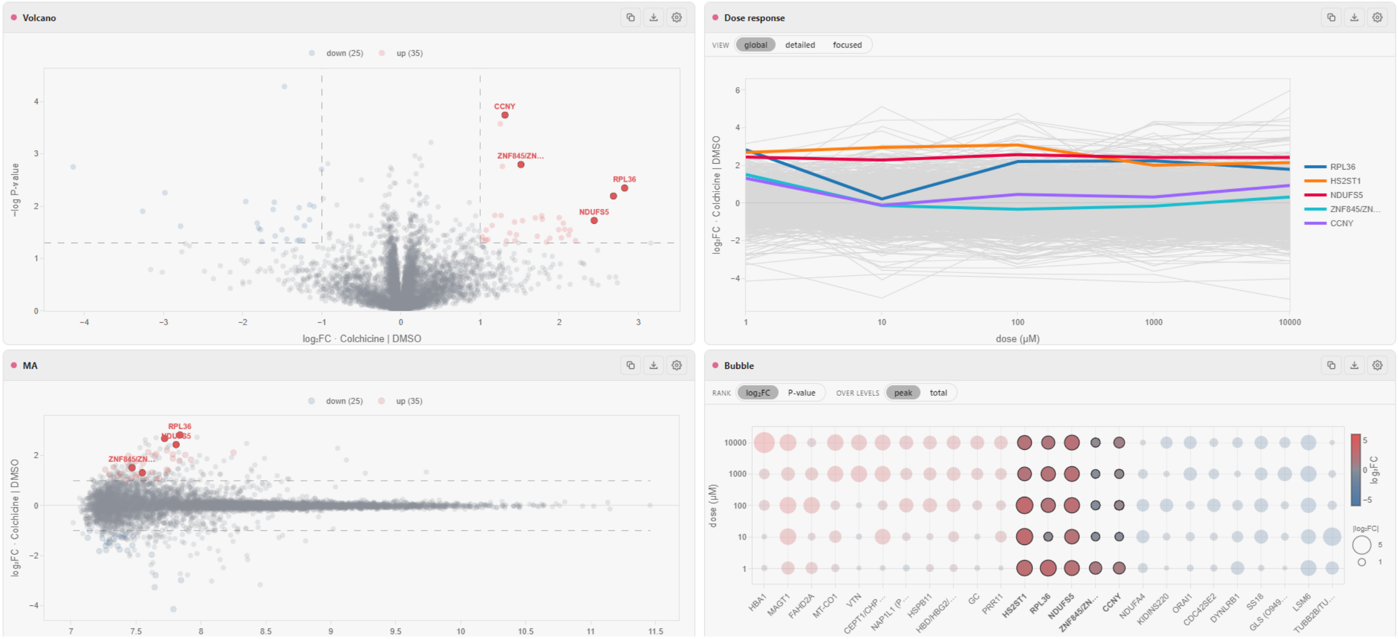


Notice that you currently have a selection of 5 proteins indicated in the “highlighted genes” function near the top of the workspace (see below).

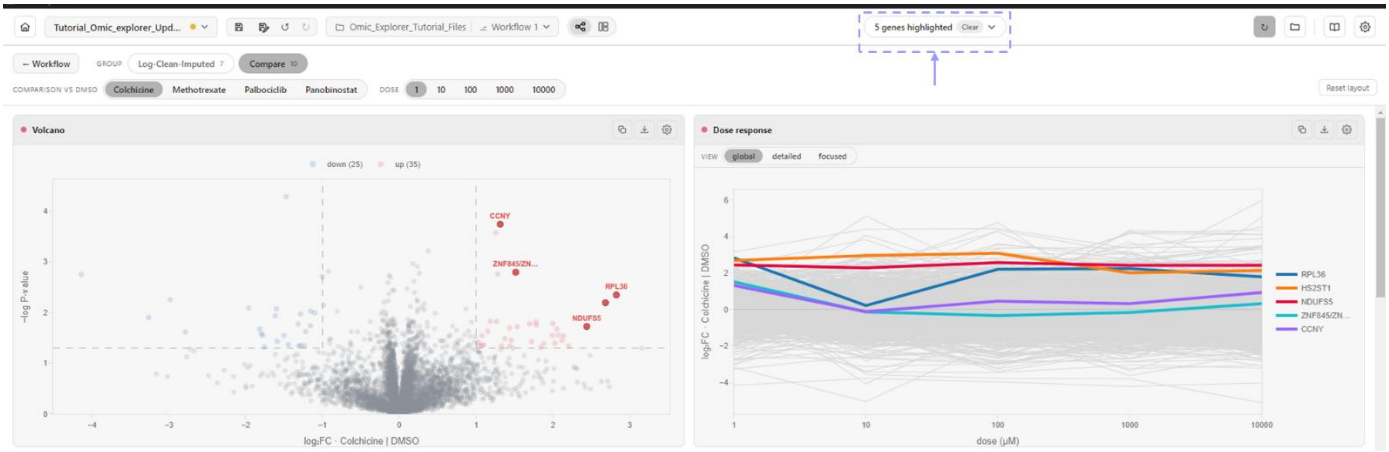


You can save this selection of genes as a group for highlighting purposes and even create different groups which will be highlighted differently. We will dive deeper into this function in chapter 8.

In addition to the global view of dose-response, you can select a focused mode where individual graphs will be shown per protein.

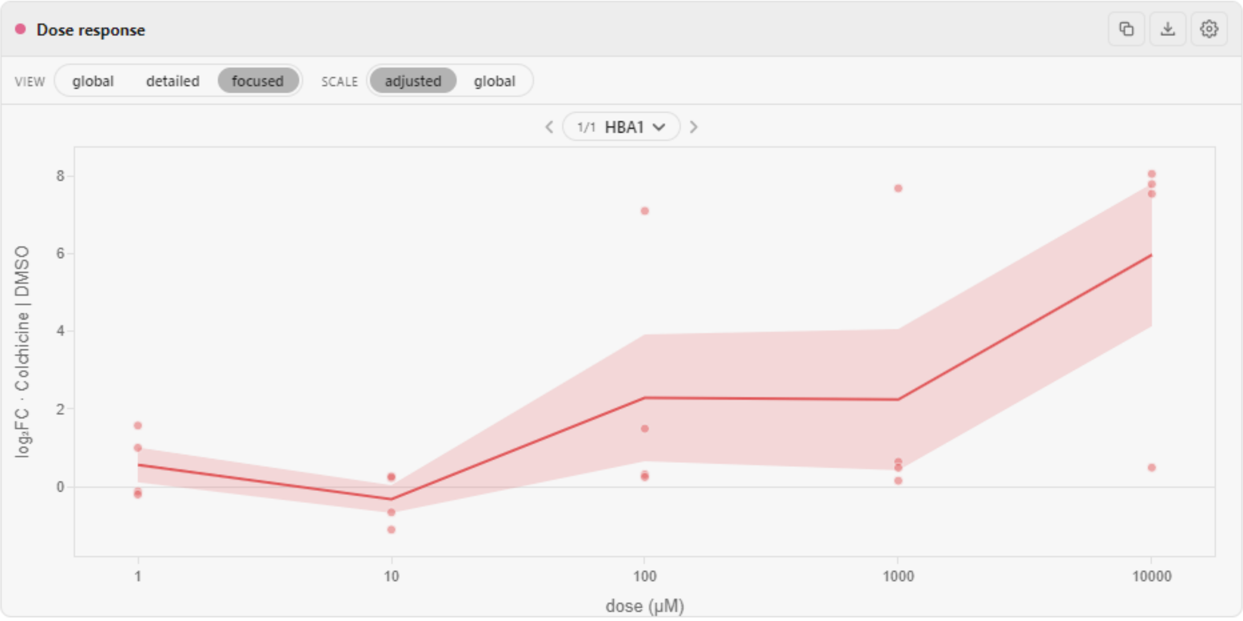


##### 6.2.6. Bubble

The bubble plot offers an alternative way to visualize dose-response, with similar customization options as shown before.

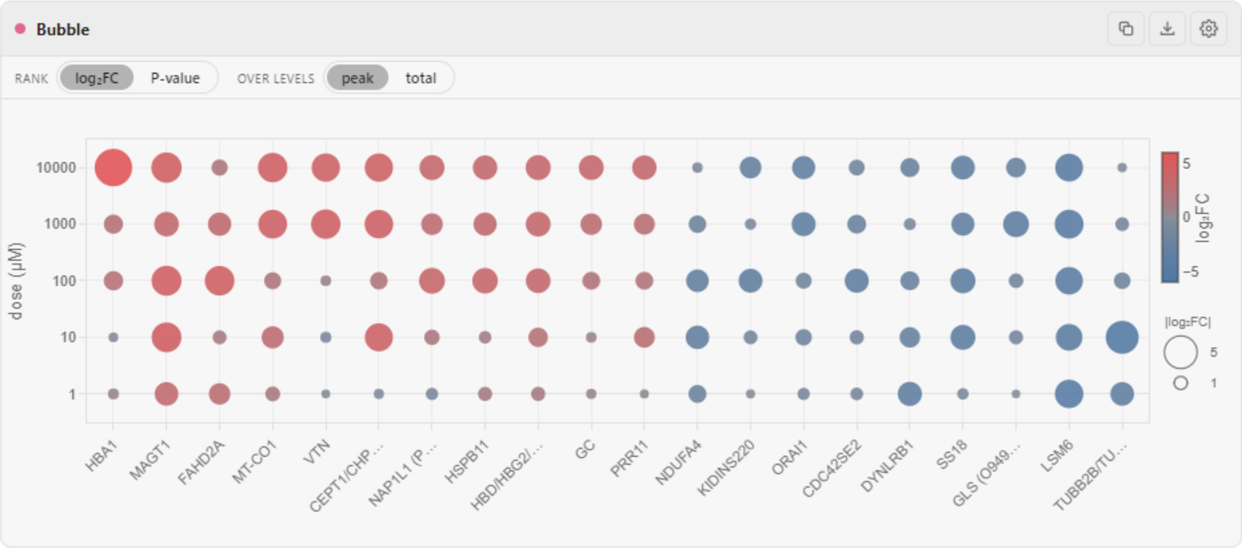


##### 6.2.7. Enrichment and Enrichment Map

The enrichment plots will show you categories that are enriched in your data depending on the annotations you have. An example of “Go” annotation that can be achieved is shown below.

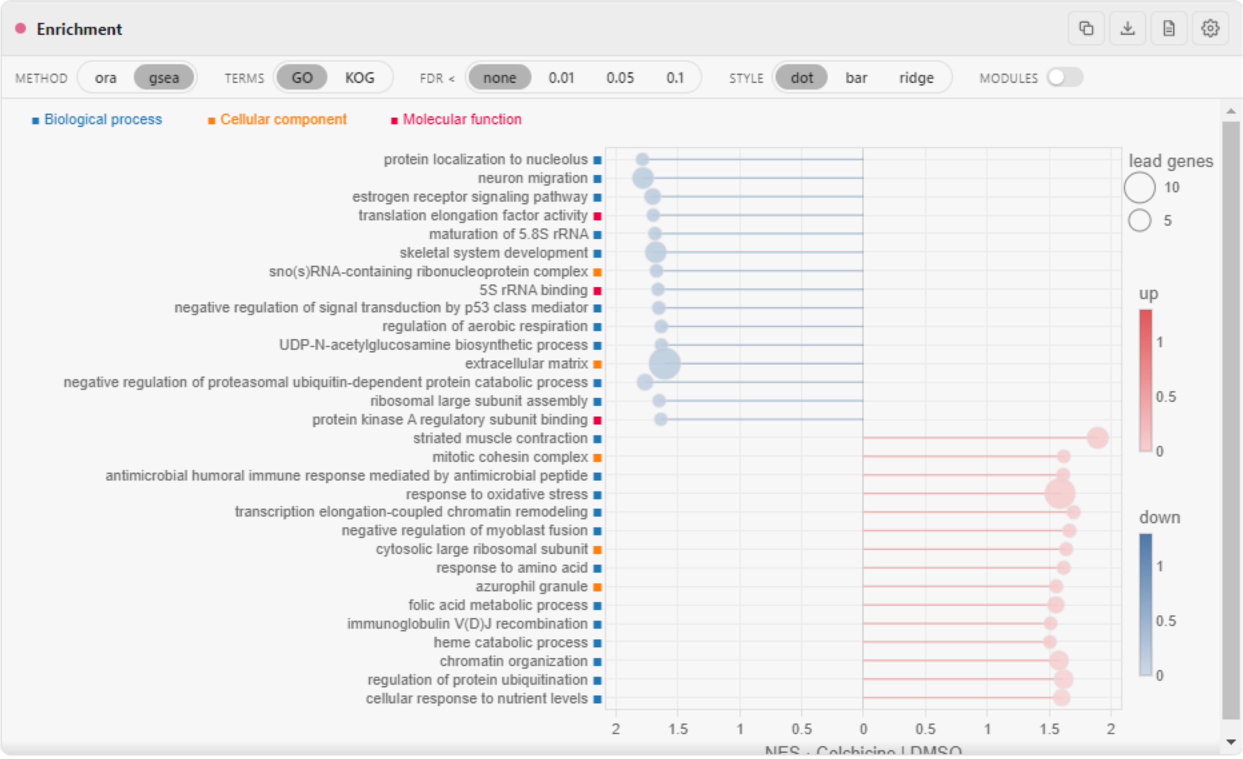


An alternative plot for this kind of analysis is the Enrichment map.

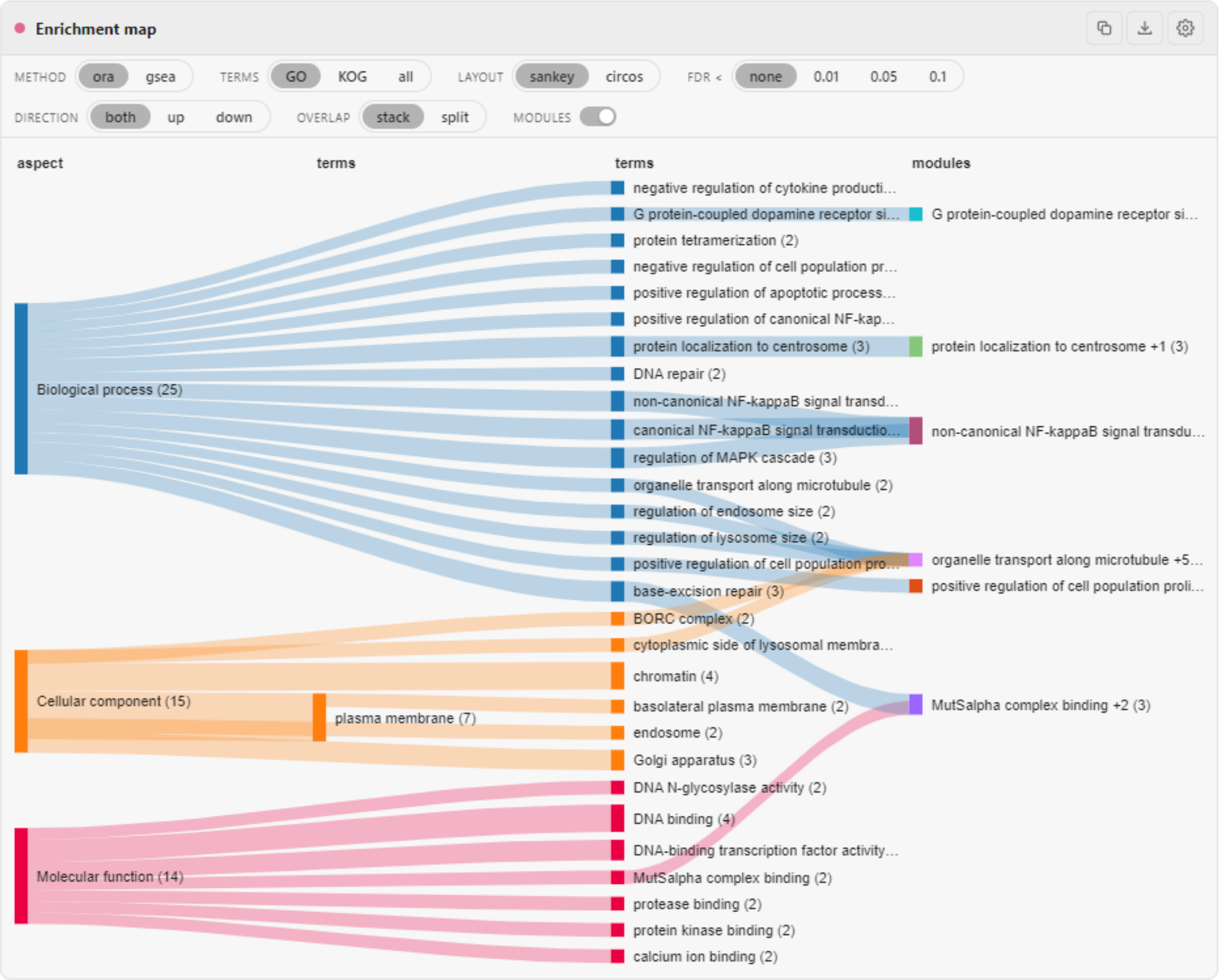


Multiple different options and settings are available for the different annotations offered.

##### 6.2.8. Venn Diagram and UpSet Plot

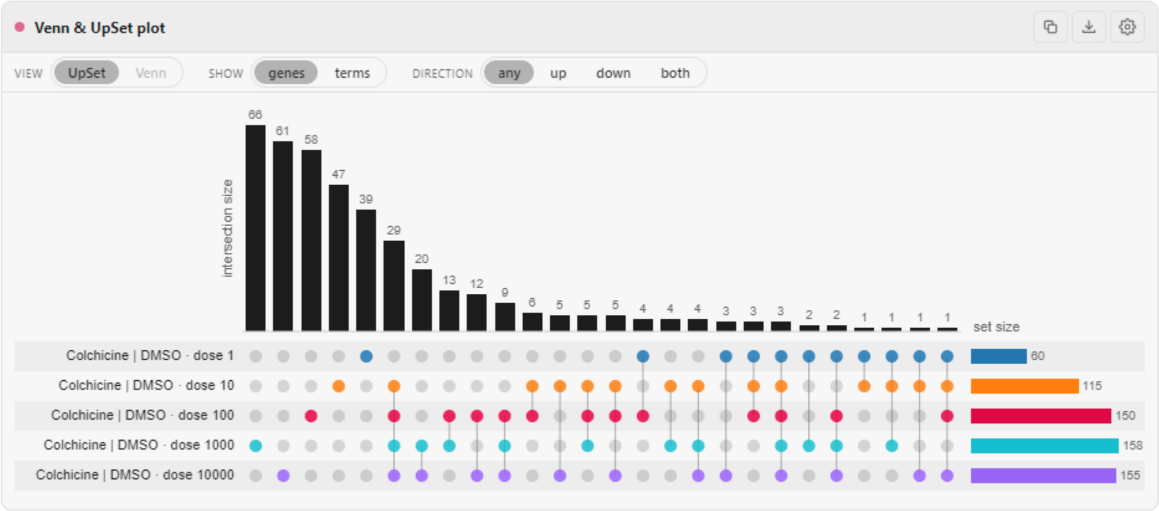

##### 6.2.9. STRING Network

If you collected STRING network information during sample loading, you’ll be able to visualize protein interactions in this plot. This is meant to give you a quick overview of possible PPIs but not extensive information, which can be consulted in the actual STRING website.

An example of a possible output is shown below.

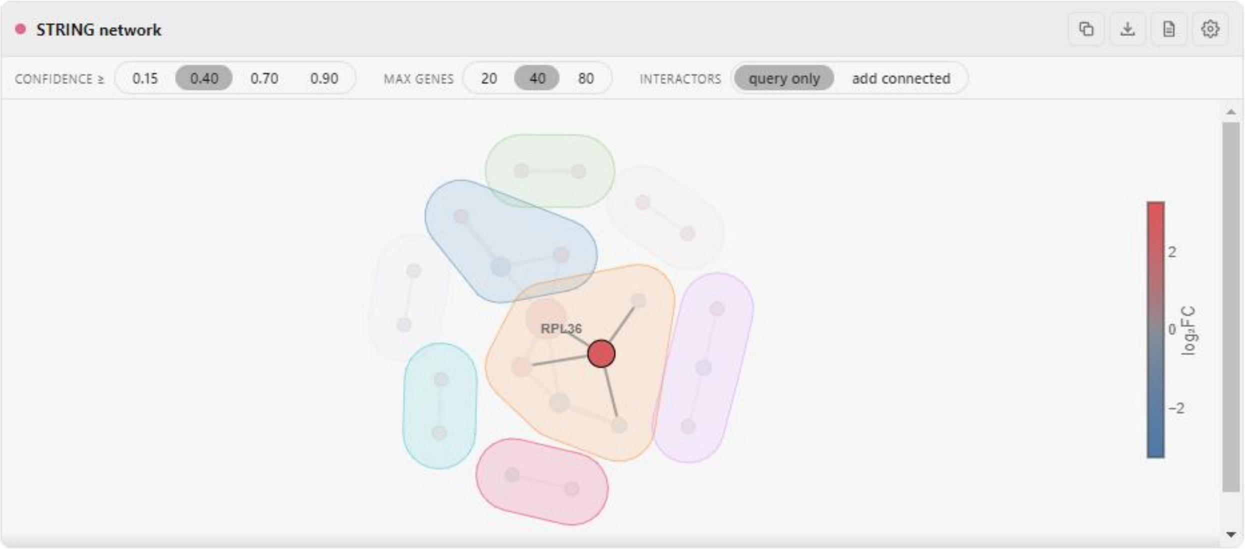


##### 6.2.10. Data table

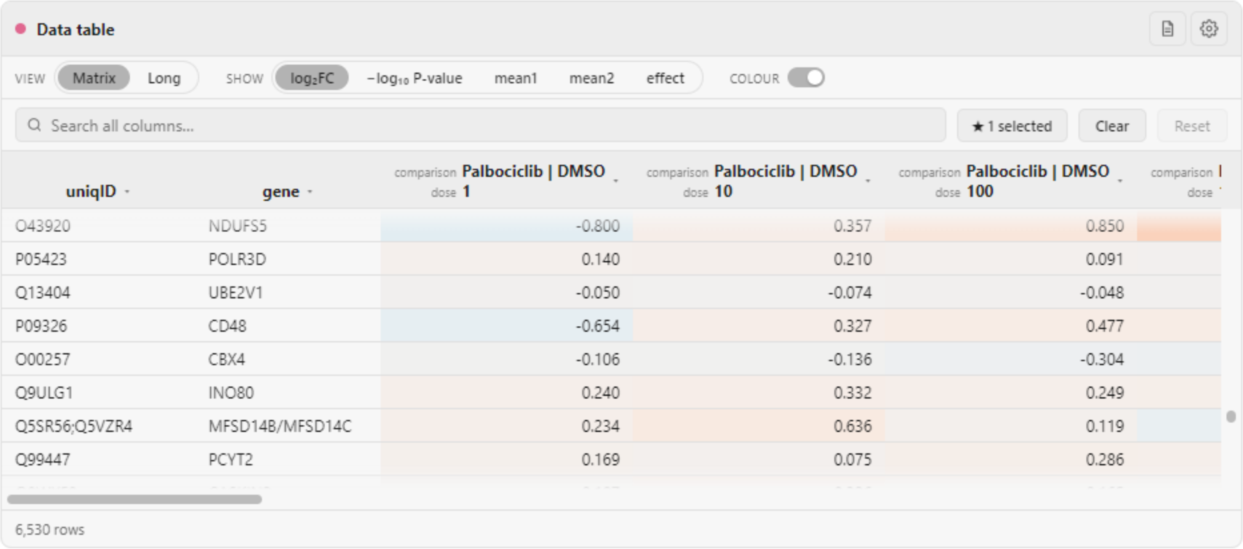

Data table

VIEW Matrix Long SHOW $log_2FC$ $-log_{10}$ P-value mean1 mean2 effect COLOUR

Search all columns... ★ 1 selected Clear Reset

| uniqID | gene | comparison **Palbociclib \| DMSO**<br>dose **1** | comparison **Palbociclib \| DMSO**<br>dose **10** | comparison **Palbociclib \| DMSO**<br>dose **100** | comparison [illegible]<br>dose [illegible] |
| --- | --- | --- | --- | --- | --- |
| O43920 | NDUFS5 | -0.800 | 0.357 | 0.850 | |
| P05423 | POLR3D | 0.140 | 0.210 | 0.091 | |
| Q13404 | UBE2V1 | -0.050 | -0.074 | -0.048 | |
| P09326 | CD48 | -0.654 | 0.327 | 0.477 | |
| O00257 | CBX4 | -0.106 | -0.136 | -0.304 | |
| Q9ULG1 | INO80 | 0.240 | 0.332 | 0.249 | |
| Q5SR56;Q5VZR4 | MFSD14B/MFSD14C | 0.234 | 0.636 | 0.119 | |
| Q99447 | PCYT2 | 0.169 | 0.075 | 0.286 | |
| [illegible] | [illegible] | [illegible] | [illegible] | [illegible] | |

6,530 rows

### 7. Contrasts

#### 7.1. Contrasts – Processing Node

An additional option in the processing node is to create a contrast node. This type of node allows you to compare values between two conditions directly. Specifically, you can plot the abundances of proteins in two conditions against each other, one in the x axis and one in the y axis, or you can also compare dose-response curves for a protein between two treatments, among other options. A contrast node can be created after a clean data node (comparing abundances) or after a compare node (comparing fold changes).

Let’s add a contrast node after the clean data node.

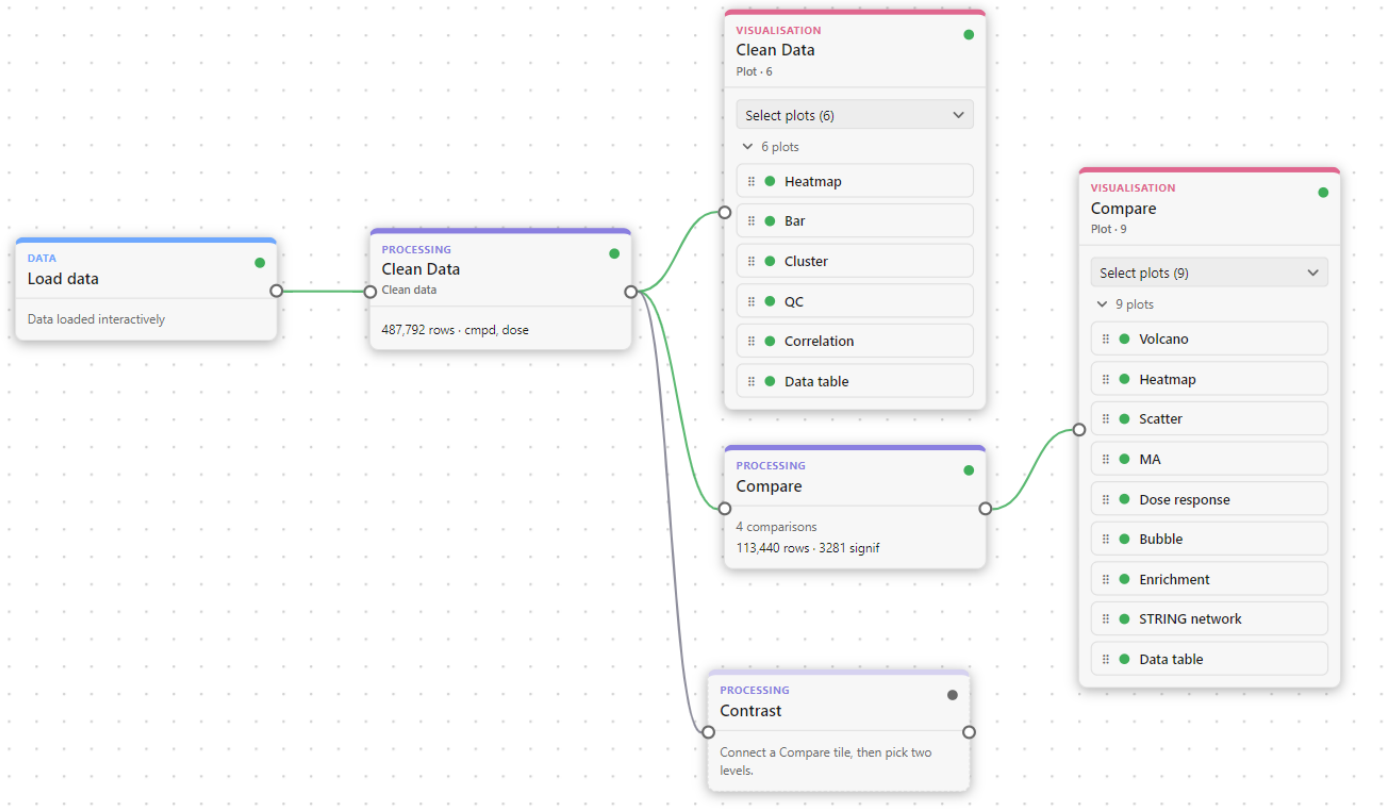


Click on the node to see the options available. Then click on “Configure…”.

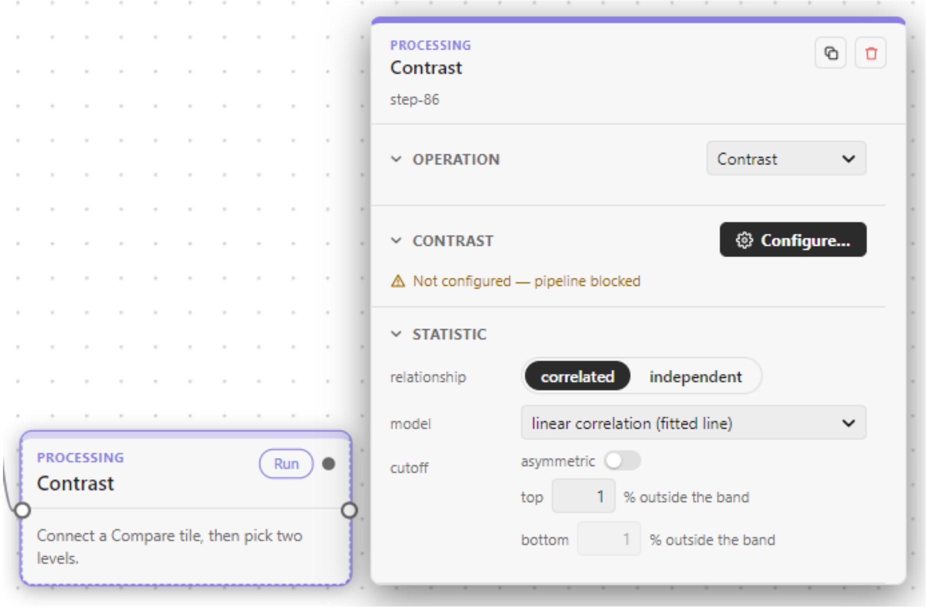


Following on the example suggested above, let’s contrast on compounds (toggle the cmpd selection on) and then select two compounds, Colchicine and Methotrexate. We’ll leave the dose as a matched condition.

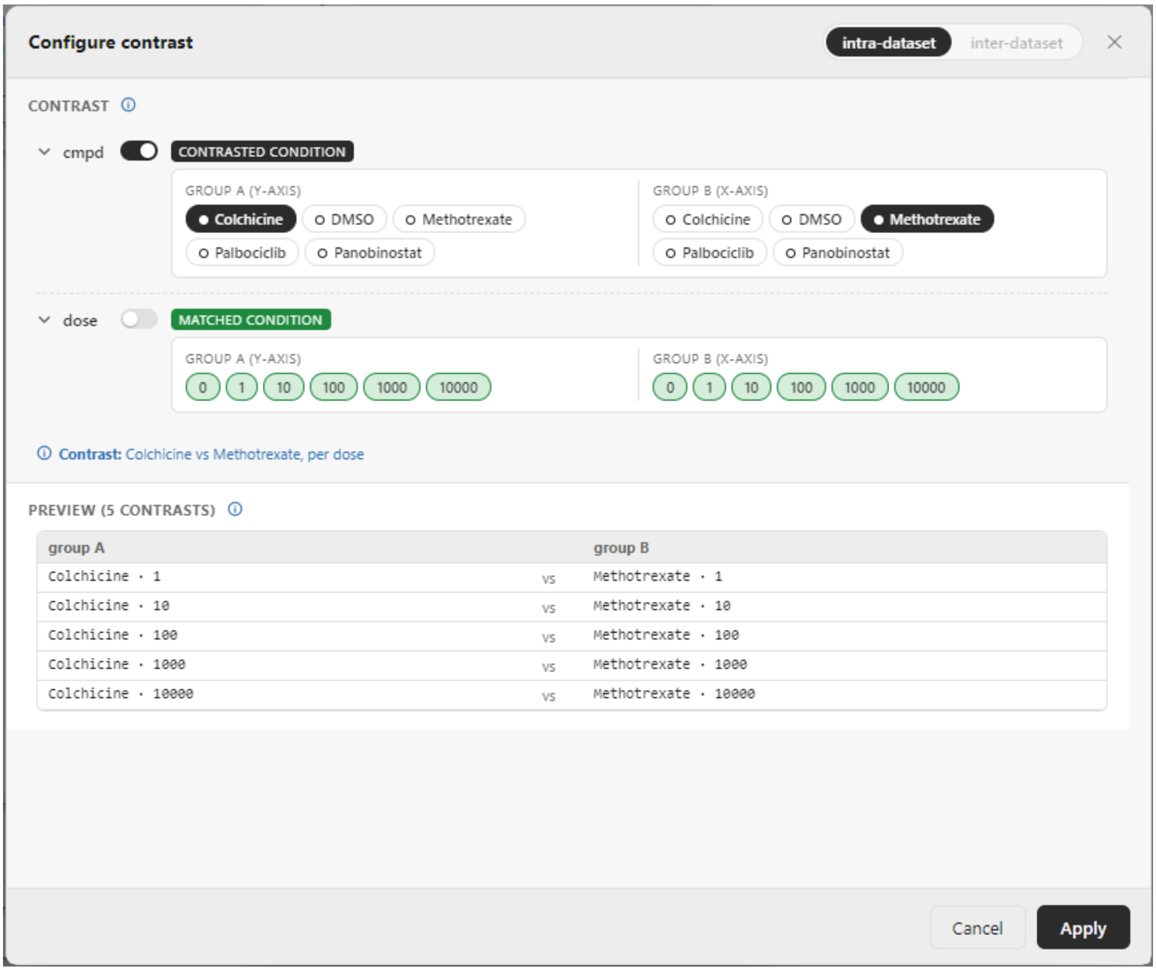

Run the node and then add a visualization node from it. By dragging a node from a contrast node it automatically becomes a visualization node since that is the only option. You’ll have four plots available: data table, dose response, scatter and dumbbell. We’ll add all of them and run the node. Let’s click the top right button on the node to bring us to the results workspace.

#### 7.2. Contrasts – Visualization Node

##### 7.2.1. Scatter

The Scatter plot can give a quick glance to proteins where the abundance if significantly different between the two conditions chosen.

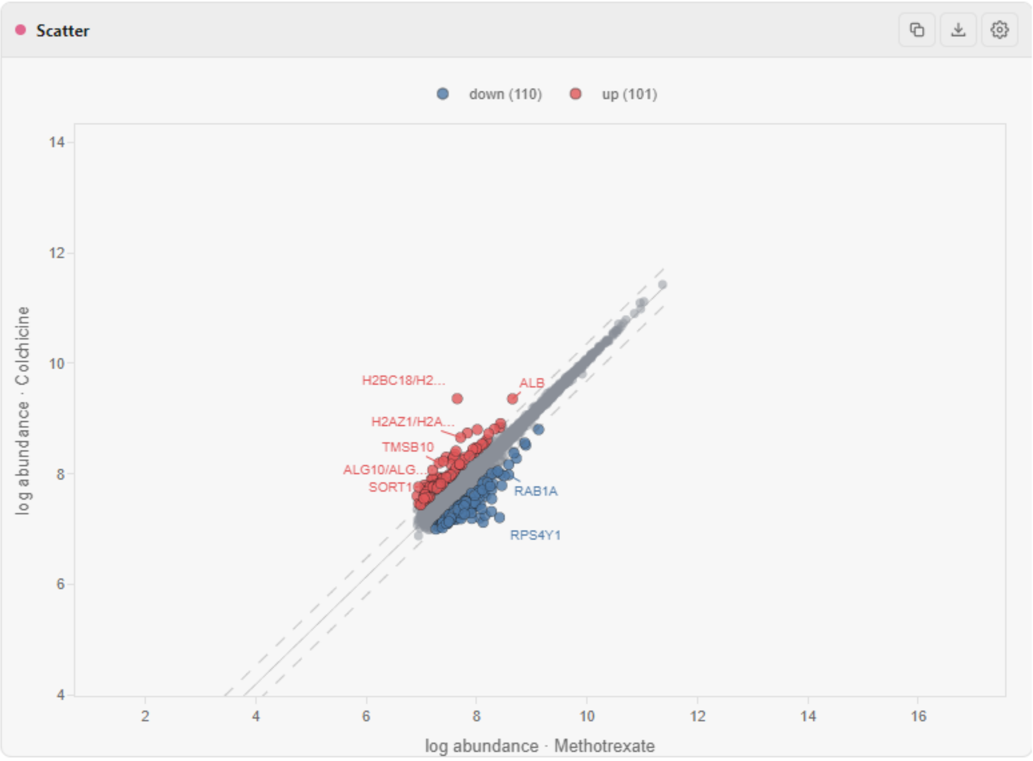


##### 7.2.2. Dose-response

The dose response will plot the log abundance for a specific protein in each comparison in the same plot.

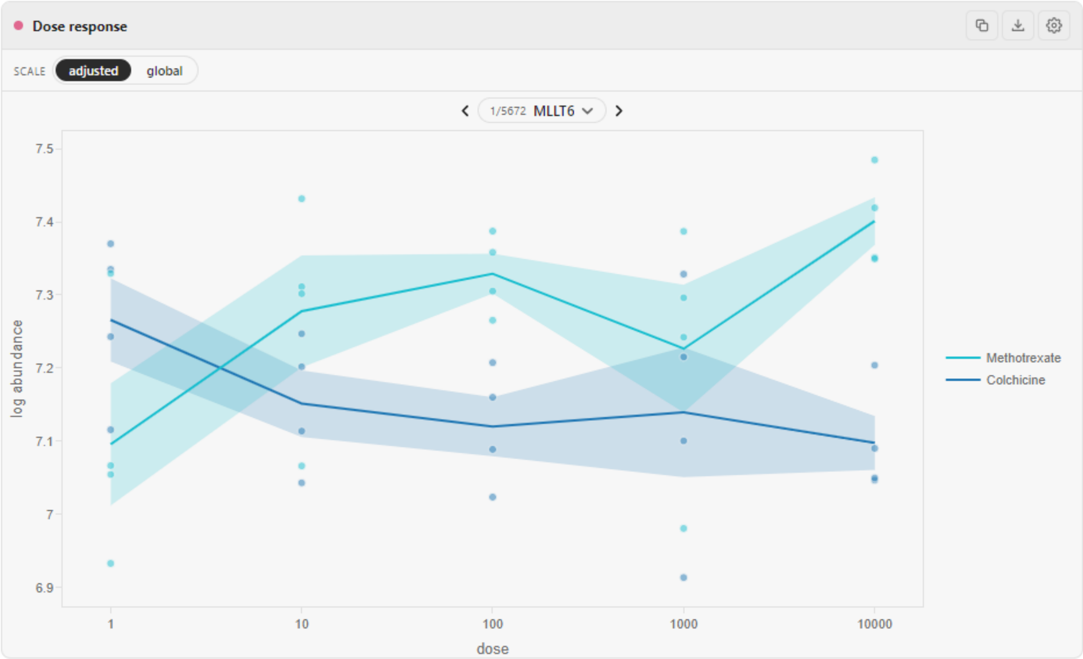


##### 7.2.3. Dumbbell

The dumbbell plot is an alternative visualization of the differences in log abundance between two treatments.

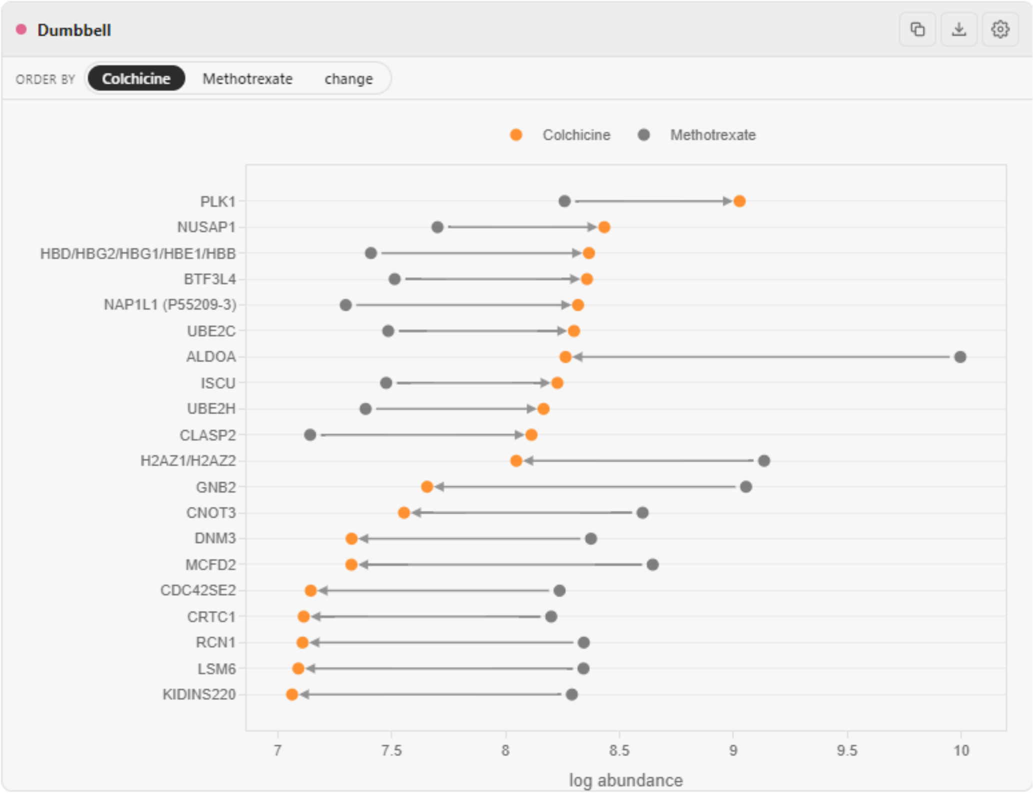

##### 7.2.4. Data table

The data table is analogous to the ones previously discussed here, with a few specific contrast parameters added.

**Data table**

VIEW **Matrix** Long SHOW **FCdiff** FC1 FC2 effect COLOUR

Search all columns... Reset

| uniqID | gene | dose 1 | dose 10 | dose 100 | dose 1000 | dose 10000 |
|---|---|---|---|---|---|---|
| P55198 | MLLT6 | 0.170 | -0.126 | -0.209 | -0.087 | -0.303 |
| P50402 | EMD | 0.047 | -0.156 | -0.261 | -0.126 | -0.270 |
| P13645 | KRT10 | 0.152 | -0.024 | 0.152 | 0.365 | 0.065 |
| Q14684 | RRP1B | 0.073 | -0.238 | -0.295 | -0.227 | -0.411 |
| O14497 | ARID1A | 0.056 | -0.095 | -0.141 | -0.027 | -0.199 |
| P23368 | ME2 | 0.077 | -0.052 | -0.144 | -0.047 | -0.235 |
| Q9UGU0 | TCF20 | 0.120 | -0.142 | -0.200 | -0.162 | -0.272 |
| Q14C86 | GAPVD1 | 0.037 | -0.135 | -0.201 | -0.080 | -0.262 |
| Q9ULV3 | CIZ1 | 0.039 | -0.131 | -0.138 | -0.026 | -0.203 |
| Q96GS4 | BORCS6 | 0.080 | -0.130 | -0.134 | -0.048 | -0.194 |

5,672 rows

### 8. Highlight Genes

When dealing with proteomics data we often want to highlight certain proteins of interest to make it easier to identify them amongst complex datasets. This can be as simple as highlighting one single protein of interest, a family of related proteins or a group of co-localized proteins like the mitochondrial proteome.

ProteomeFlow has a dedicated tool to create protein groups to highlight in visualizations. You can find it in the top right area of the workspace, in a dropdown menu containing the text “Highlight genes”.

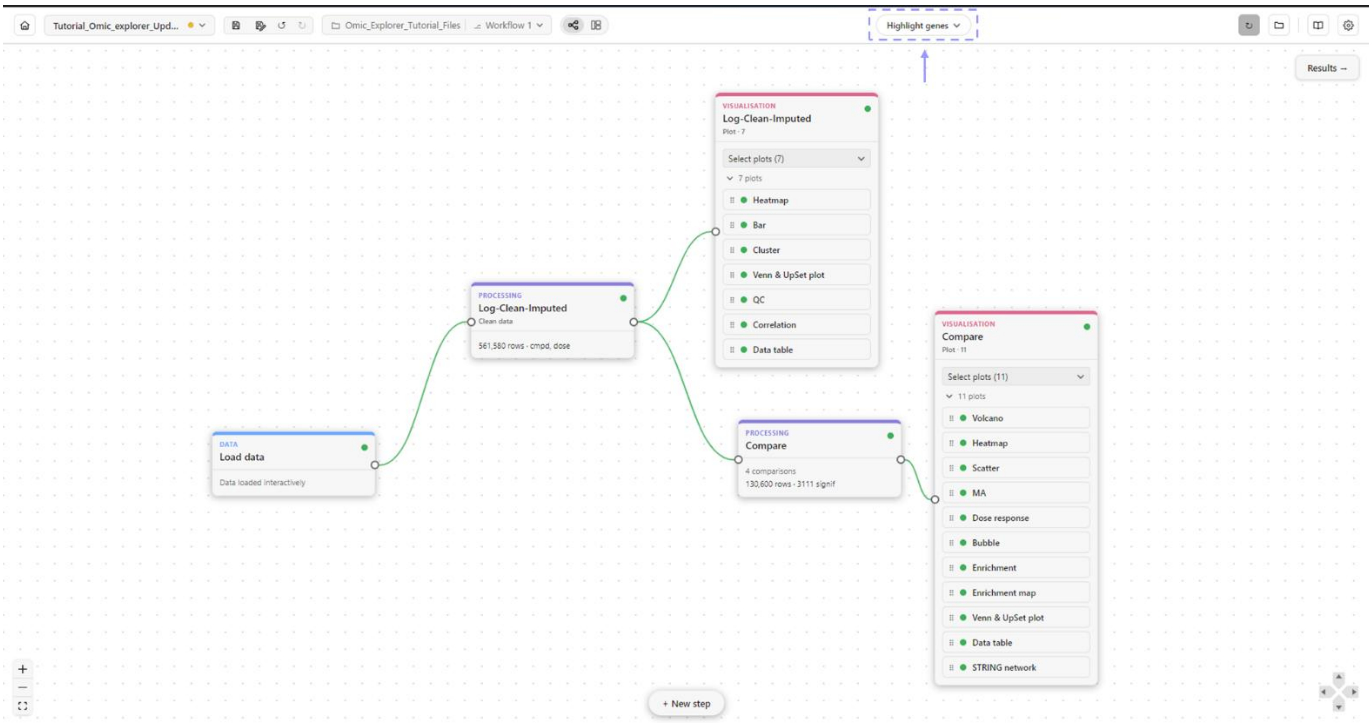


There are a few ways you can use this function, and this section will describe them briefly.

### 8.1. Directly type your proteins of interest

Let’s imagine we’re interested in the protein MSL1. Click the “Highlight genes” button and type “MSL1” in the text box. Tick the box corresponding to the protein. This simple task has created a selection of one protein containing MSL1. You will notice that every annotation related with MSL1 will also show up highlighted.

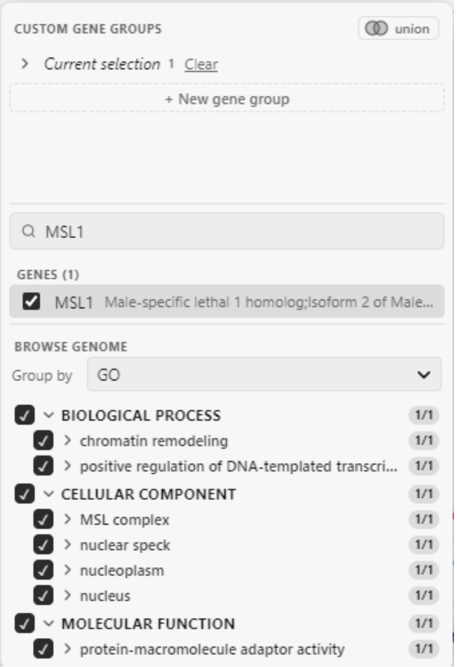



Let’s go to the Results page and take a look at our QC visualizations. If we take a closer look at the Bar plot, you will see that the bars are currently showing the log abundance specific to MSL1.

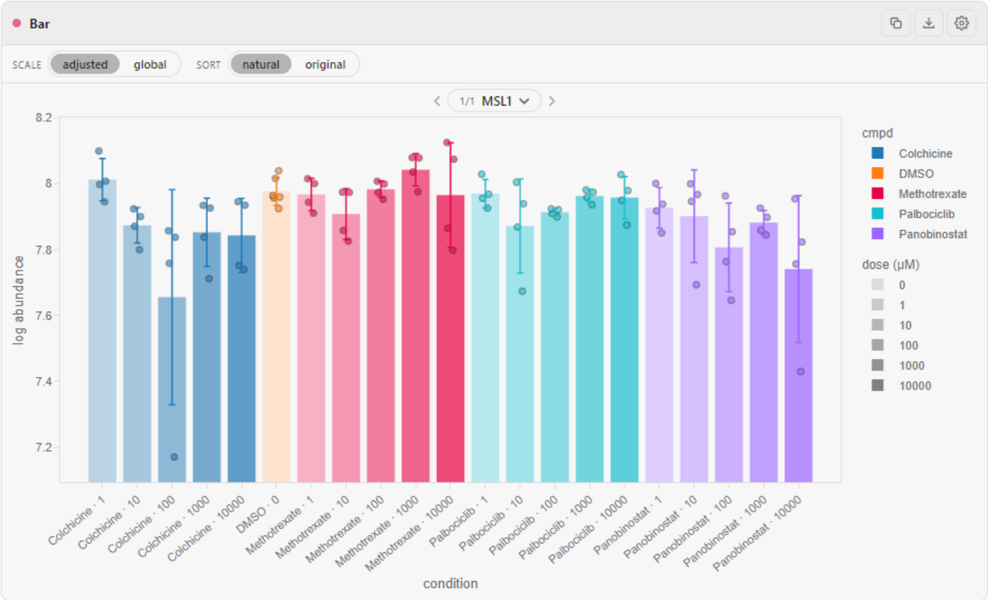

If we change to our Comparison visualizations we will see MSL1 highlighted in most plots. It doesn’t seem to be significantly altered in this comparison.

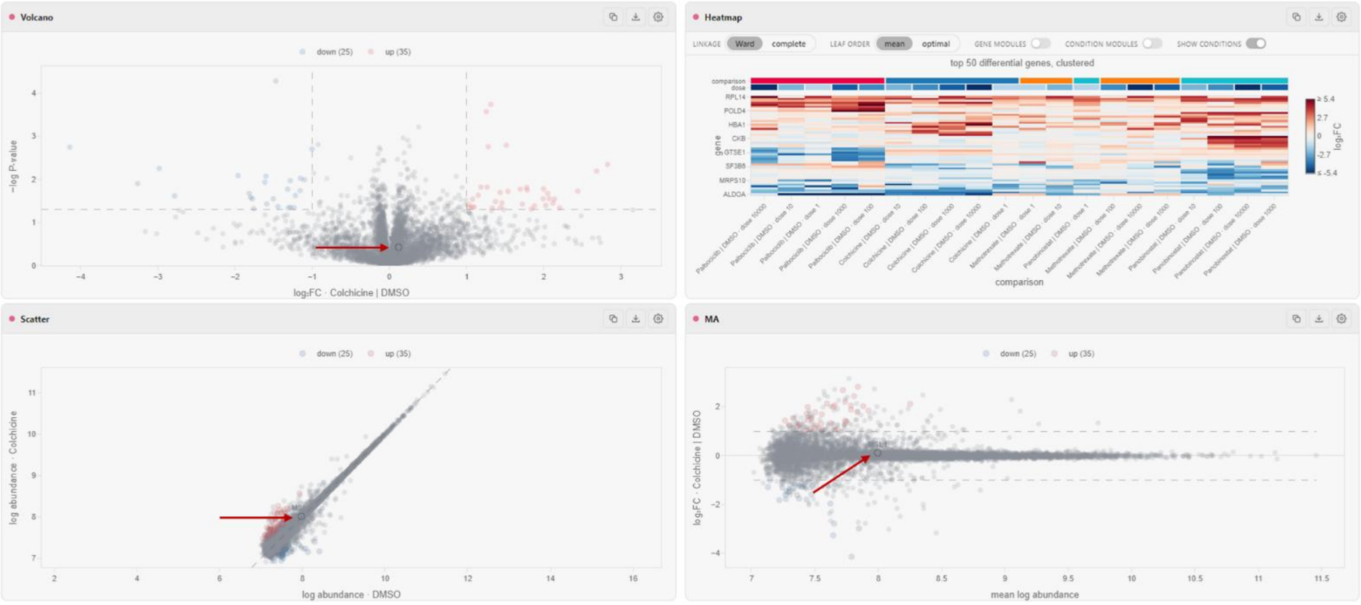


Now let’s imagine we are also interested in the related proteins MSL2 and MSL3. Once again click the Highlight gene button, type the names of those proteins and tick their boxes. We now have 3 genes highlighted.

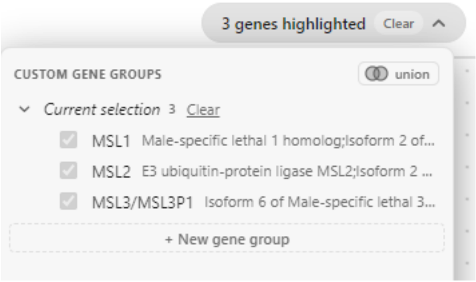


Let’s look back at our visualizations. Our bar plot is still showing MSL1 but notice that it now appears labelled as 1/3 in the top left corner and you have the option to cycle between all three proteins.

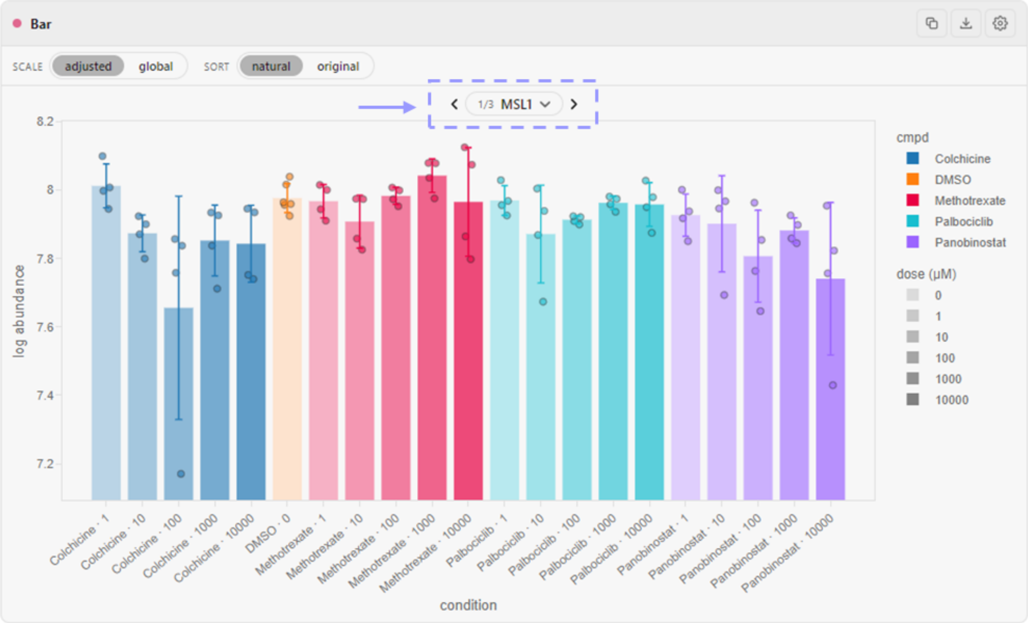


Let’s click it and look at MSL2.

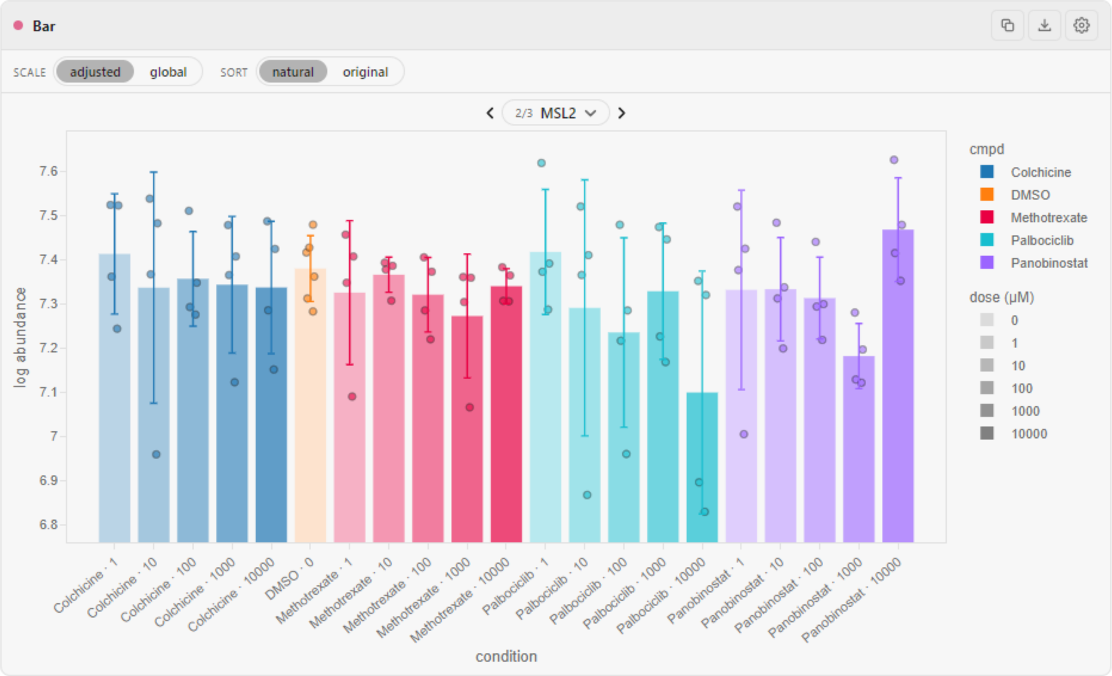

And now a look back at our comparison visualizations. All three proteins are now simultaneously highlighted in the plots. Again, they don’t seem to be significantly changed in this particular comparison.

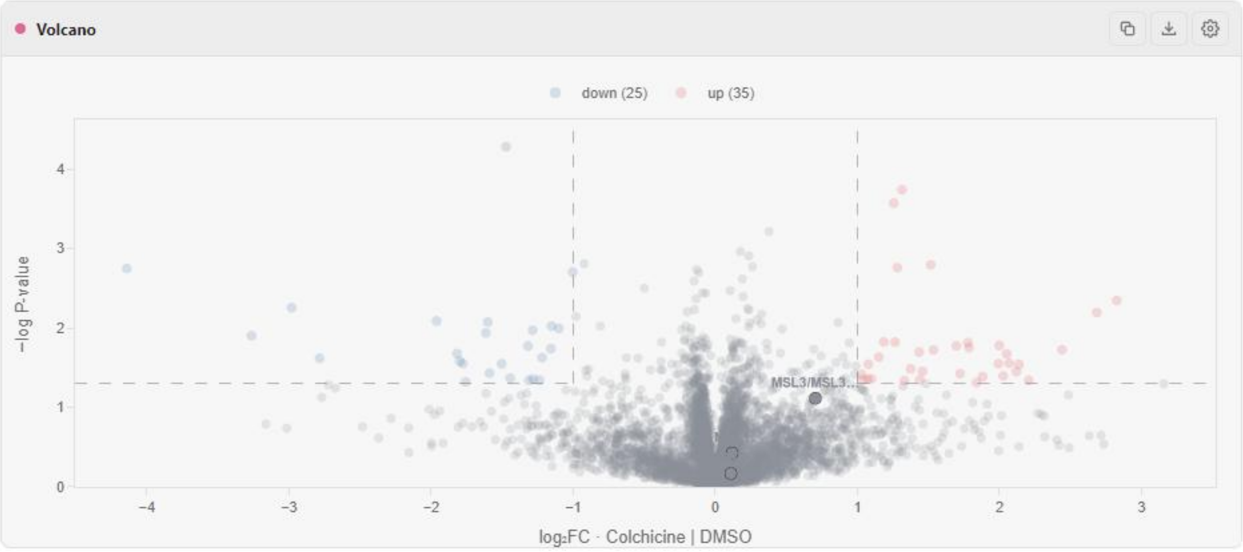


Notice how our current customization settings for selected proteins don’t really highlight our selection. In the plot settings change the text colour to black and increase the outline of the dots. This will make the selected proteins more easily visible.

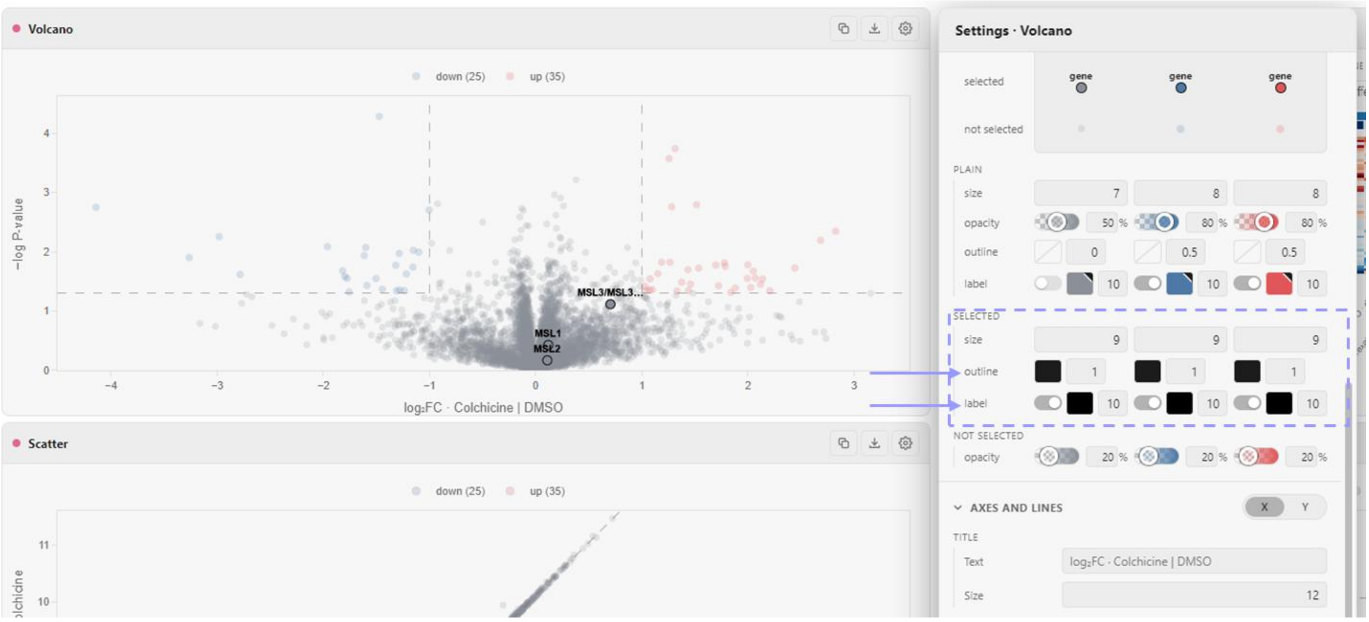


Now, we would like to take a look at some other proteins but want to save the MSL group of proteins for future use. We can save a selection as a gene group for highlighting. We already have the 3 proteins selected. Now click in the “Save as new gene group” in the top right corner of the “Highlight genes” tool “MSLs”. Note that the current selection is still on. You can clear it in the clear button.

If you want to create a special highlight, you can give a specific color to a group by clicking the square next to the protein group name. Let’s pick a blue tone for the MSL group of proteins.

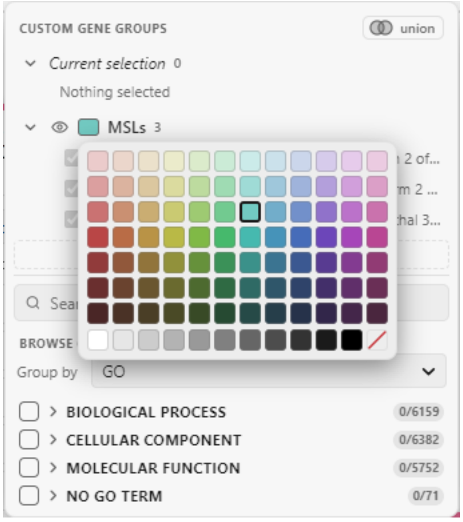


The MSL proteins will now be highlighted in blue when you select their gene group.

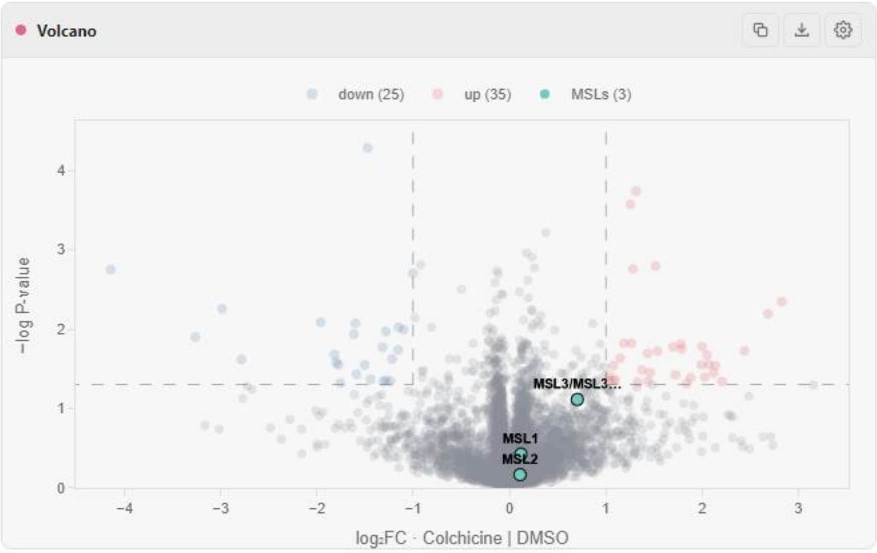


#### 8.2. Picking directly from a plot

As we’ve seen before, we can click directly on proteins in different plots to select them and highlight them in other plots. What we didn’t discuss before was that by doing this we are creating a selection in the Highlight genes tool.

As an example, in the Methotrexate/DMSO comparison, let’s select five of the proteins that have the highest fold change in the volcano plot, but don’t pass the significance threshold. You’ll notice we now have 5 genes highlighted, the 5 we manually selected.

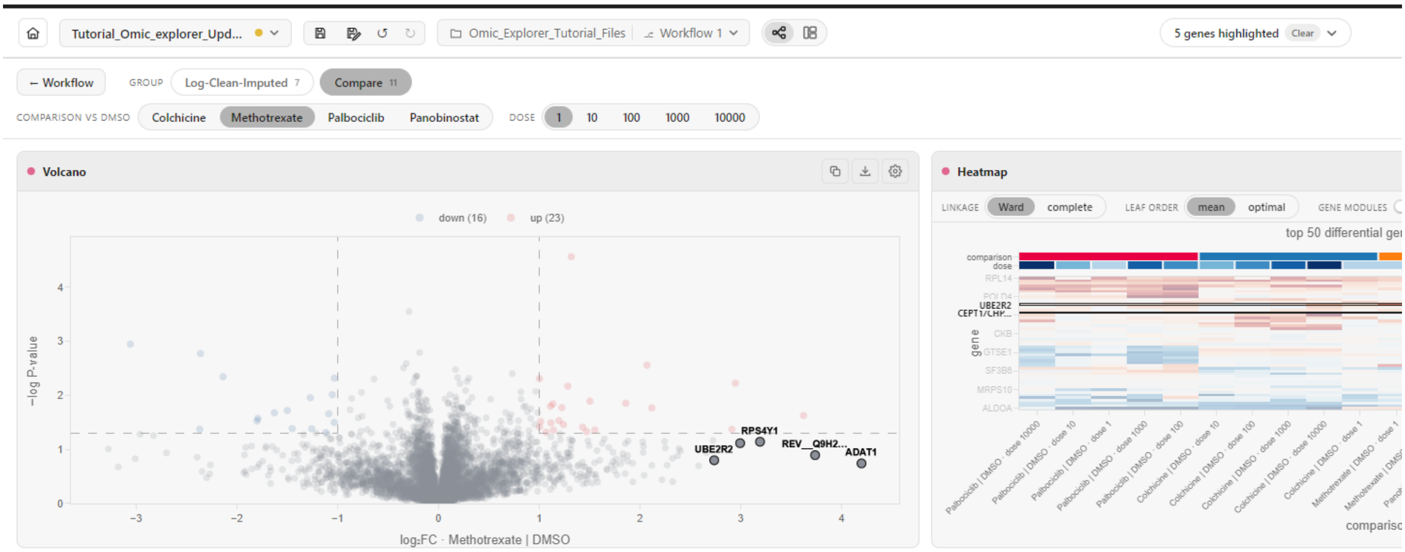


Like before, save this group as a new gene group, give it a new name (highLogFC) and select an orange color for it.

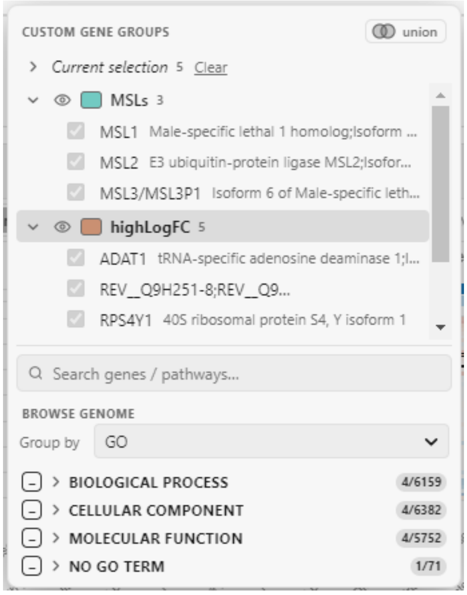


Remember to always clear the “current selection” before creating new groups, to avoid including previously selected proteins.

We now have two groups, the MSL group with 3 proteins and the highLogFC group with 5 proteins. These are coloured differently. One important feature is that we can highlight both simultaneously. Select both groups by clicking them (you can deselect by clicking again or toggle their visibility by clicking the eye next to the color square).

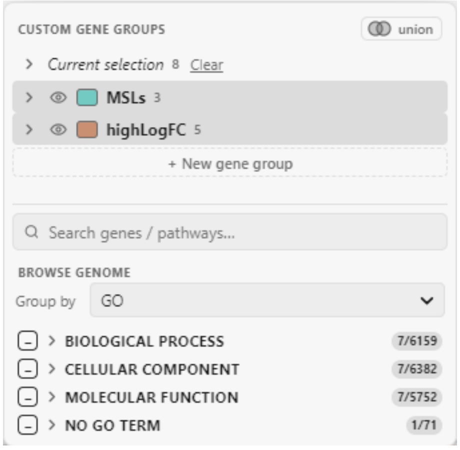


You will now see both groups of proteins highlighted in different colors.

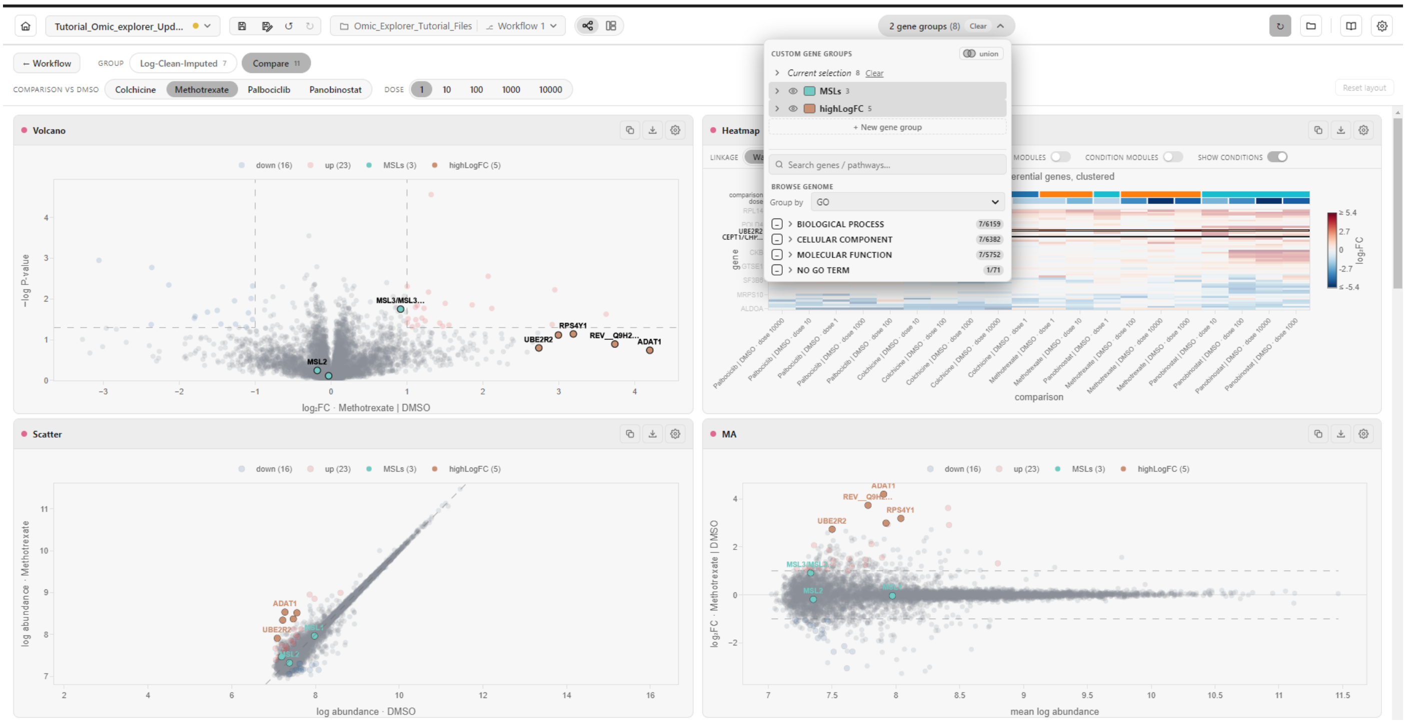


In the image above, the volcano plot highlights appear darker than the ones in other plots because we previously increased the thickness of the text for selected proteins in that plot. You can reverse this by going back into the volcano plot specific settings for selected proteins.

If we change the dosage in the top options from 1 to 10000 you will see that some one of the proteins (UBE2R2) that didn’t cross the threshold before is now considered significantly enriched at the higher concentration.

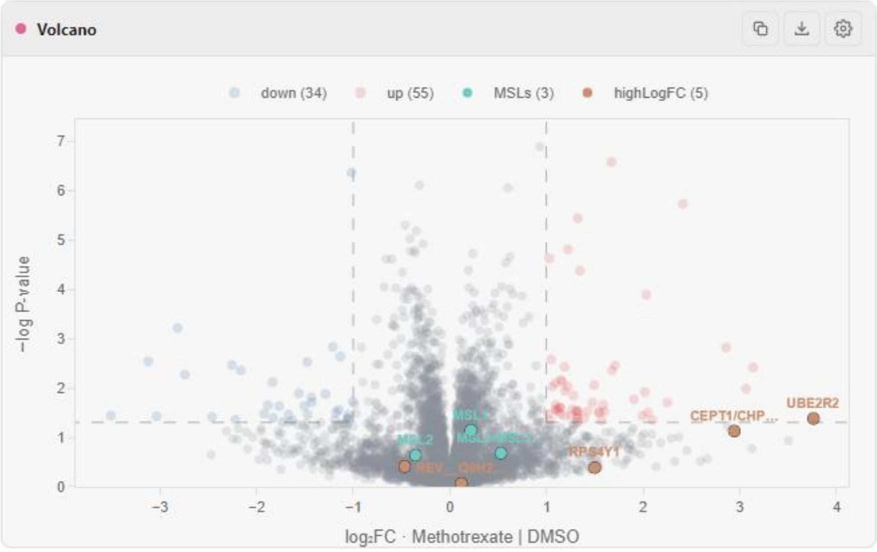


#### 8.3. Selecting from Go terms

You may have noticed that while selecting genes you have an option to select by Go term. Let’s test it out. We’ll use Colchicine as an example. This compound inhibits microtubule polymerization. We would expect to see proteins associated with this process to be significantly downregulated in samples treated with Colchicine.

Let’s first click “Clear” on the Highlight gene button so we don’t add the MSLs and our 5 manually chosen proteins to the new group we’re going to create. Their saved groups will remain.

Let’s click the Highlight Gene button and select the go term “Microtubule-based process (GO:0007017)”. The search bar supports searching by pathway terms.

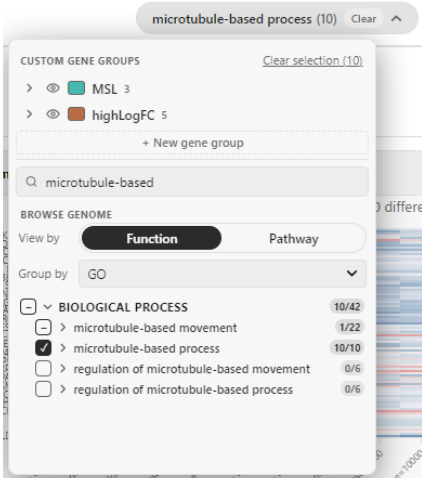

Now let’s create a new group with these proteins the same way we created the two previous groups. We’ll call the group “Microtubule-based” and use a yellow highlight.

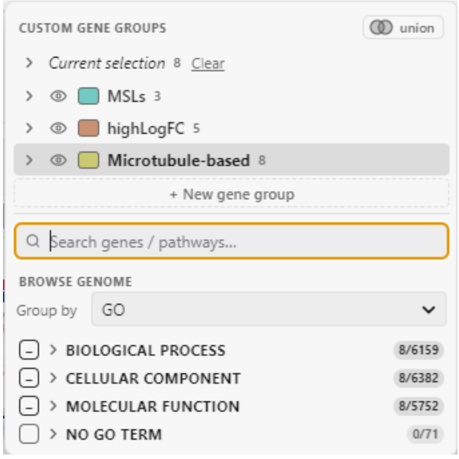


For the time being, let’s hide the other two groups by clicking the eye symbol next to their color selection boxes.

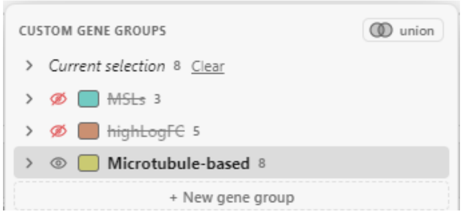


Now let’s look at the Colchicine comparisons, starting with the lowest dose. You can see the 8 proteins highlighted in yellow, with one having a low fold change that doesn’t reach the significance threshold.

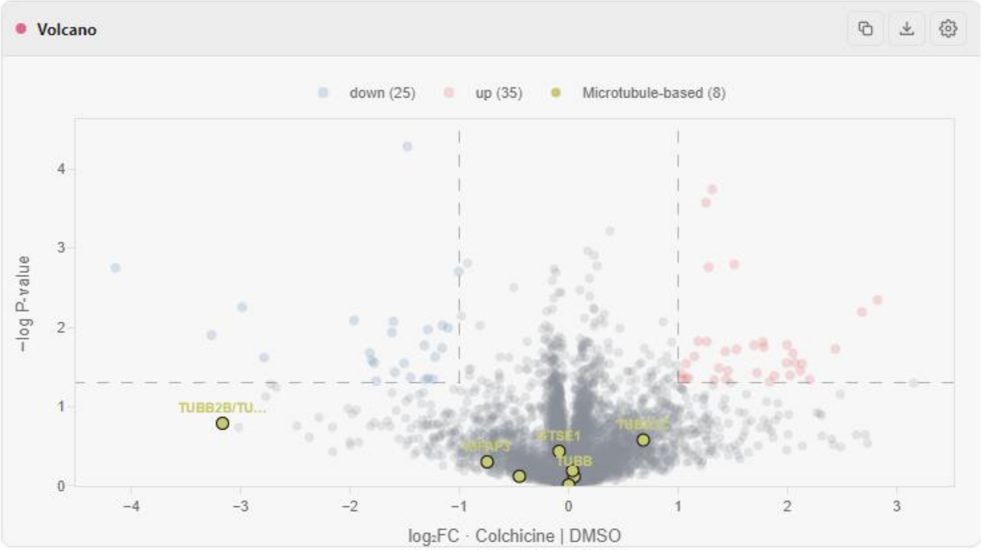


Now let’s increase the dose to 10. We can now see that there is a general tendency of the 10 proteins to show lower fold changes with one protein now sitting at a significantly highly downregulated intensity.

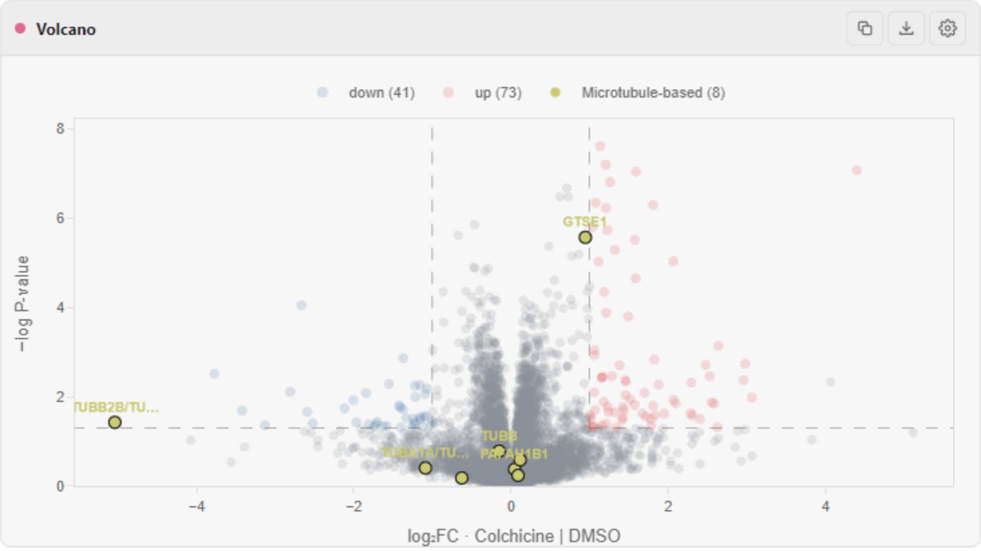


You can try the other concentrations. Interestingly, there doesn’t seem to be a stronger effect with increasing concentrations and even the downregulated protein at a concentration of 10 seems to recover at higher concentrations. You can use these highlighted groups to track changes to group of proteins across conditions in a dynamic way.

Now, to finish, let’s reactivate our two other highlighted groups. Remember you not only need to “toggle the eye”, but also click on the groups to select them. We now have our three groups of proteins highlighted in different colors across the different plots.

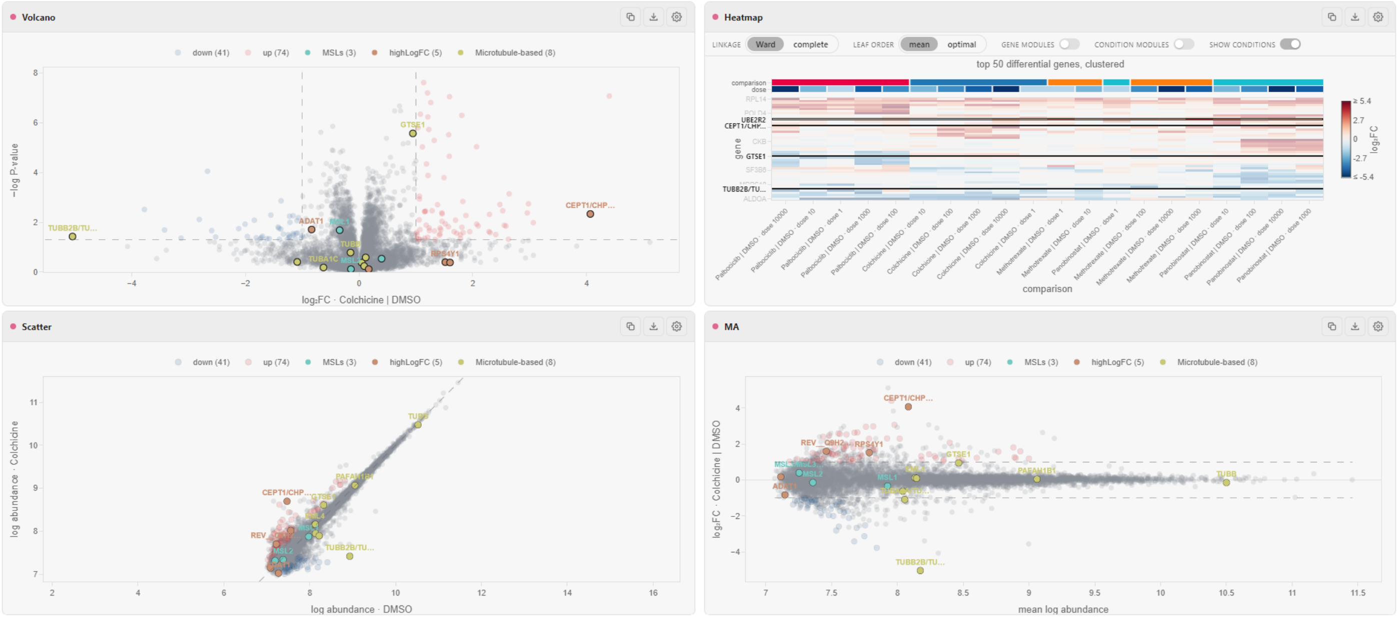



The options selected in ProteomeFlow often cause dynamic changes in other parts of the software. Let’s look back at the contrast visualizations. Our highlighted groups are also highlighted here. Specific plots also may take advantage of the selected groups. Note for example that the dumbbell plot has an option in its settings to show only highlighted genes.

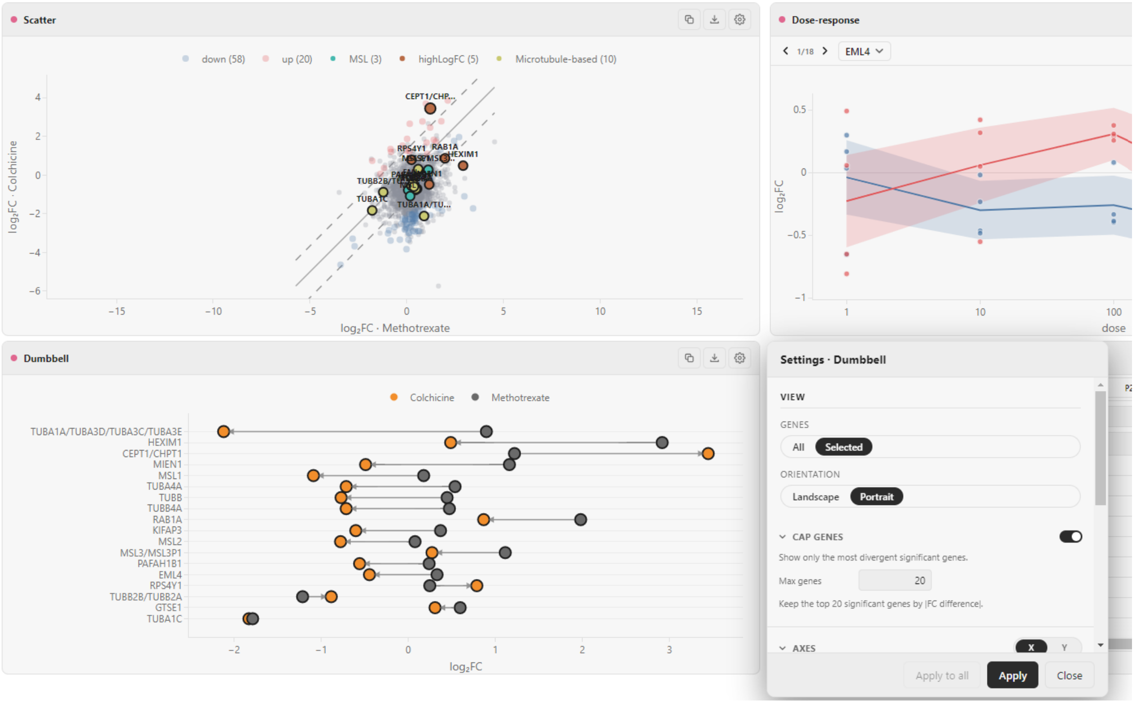

### 9. Additional Tools and Tips

#### 9.1. Alternative to Node-based Pipeline

ProteomeFlow uses a node-based processing pipeline builder inspired by Blender’s Geometry Nodes. This type of pipeline building may not be everyone’s favourite and for this reason we include an alternative “form-based” pipeline constructor. Importantly, these are interchangeable, and you can switch between both versions at any time without losing or having to change your pipeline.

Let’s look back at our currently pipeline.

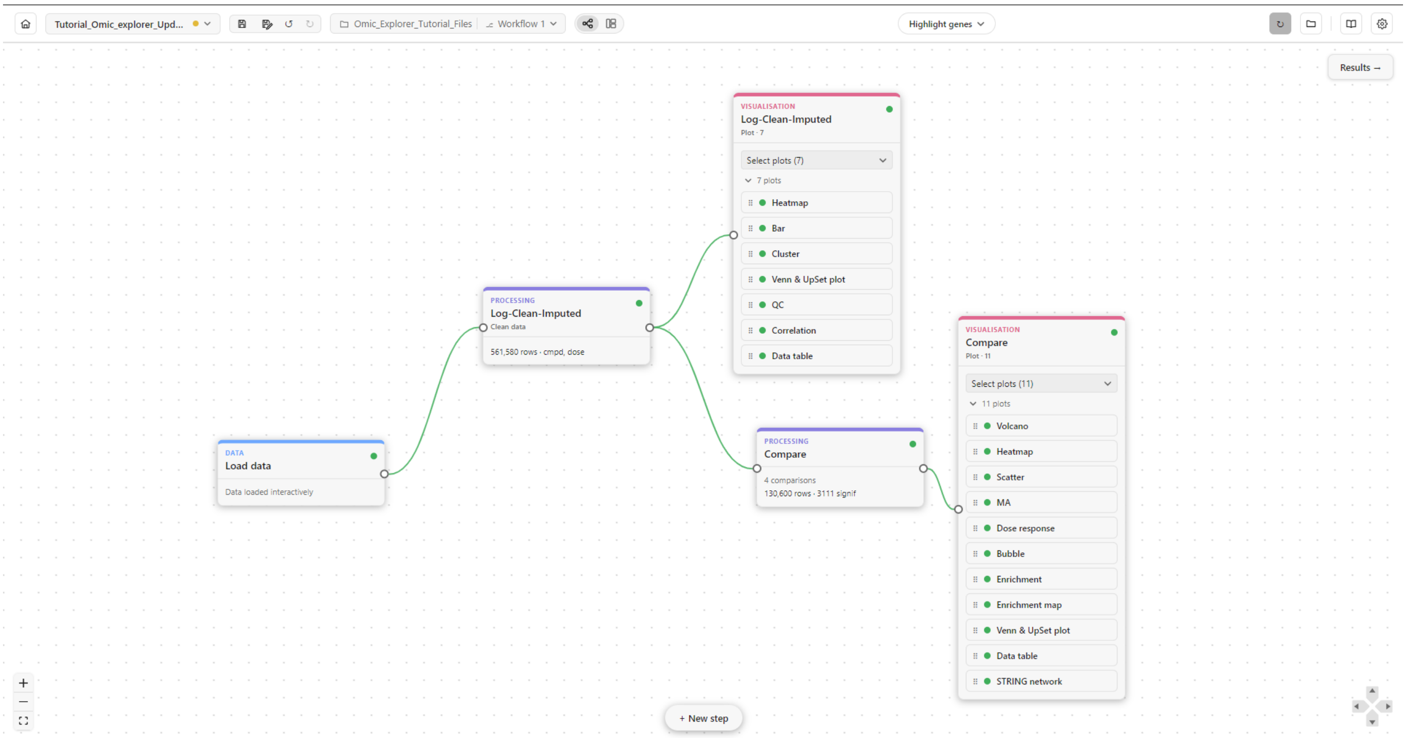



Now, click the settings button on the top right corner of the workspace.

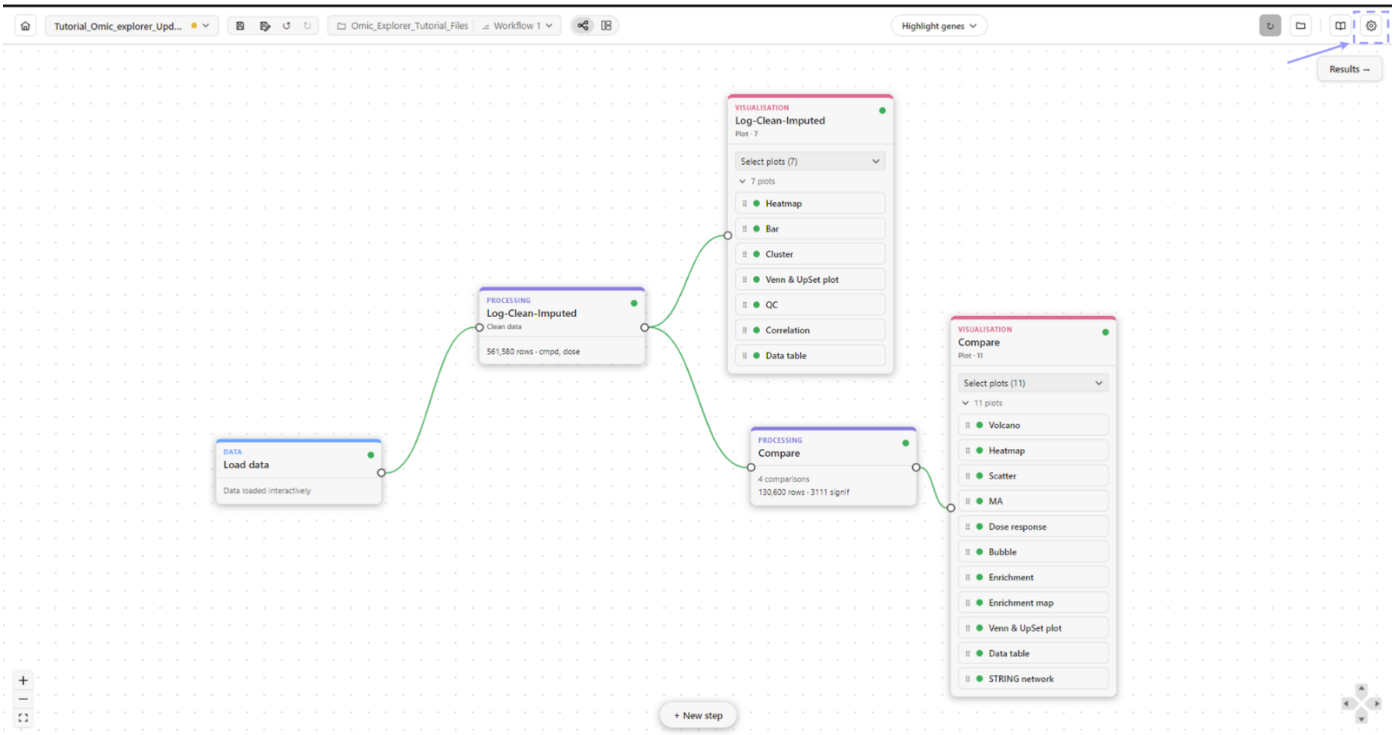


The settings window should appear. You can see in the layout options we’re currently using the “Flow” mode (node-based) and have the option to switch to form. Click the form option and close the settings window.

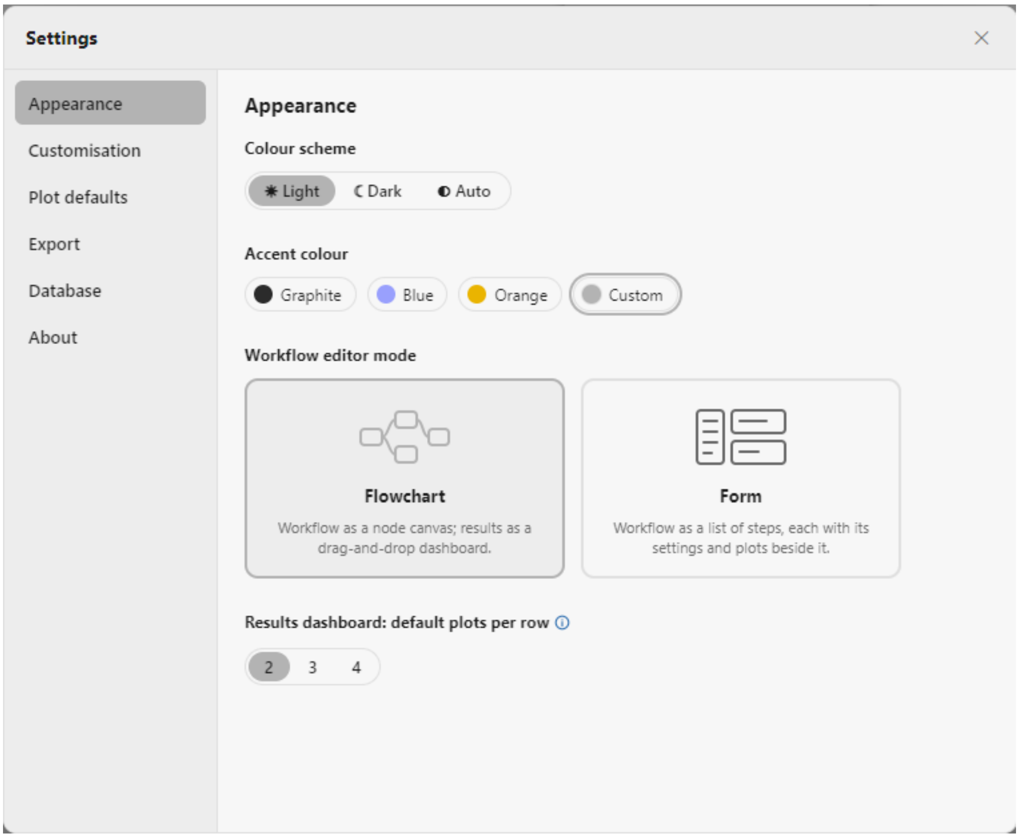

Our node-tree has become a “form”, with nodes converted into tiles in the left panel, node-specific options in the middle panel, and a large right panel for additional options. See below an example of the form corresponding to our previous node tree. The compare tile is selected, highlighting its options in the middle and right panels.

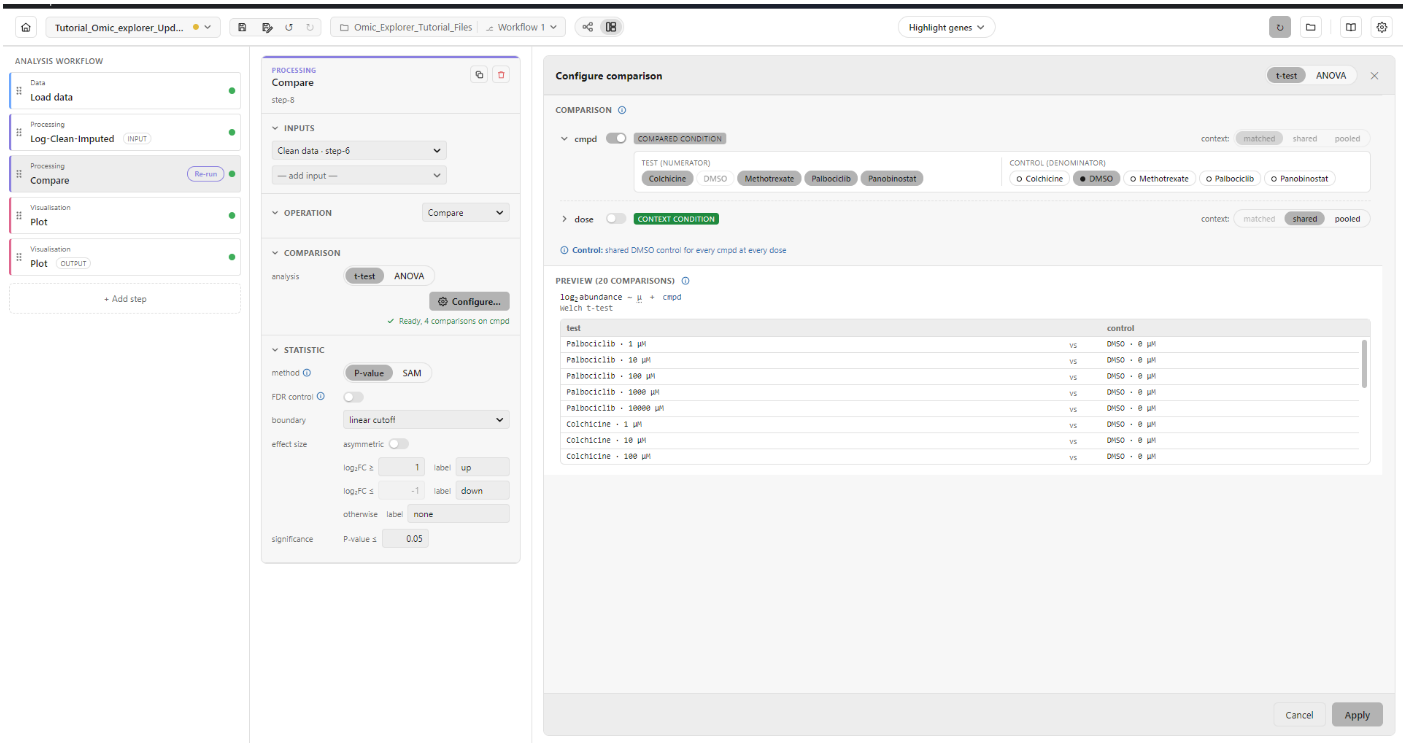


A more direct shortcut to switch between modes can also be found in the top middle section of the workspace.

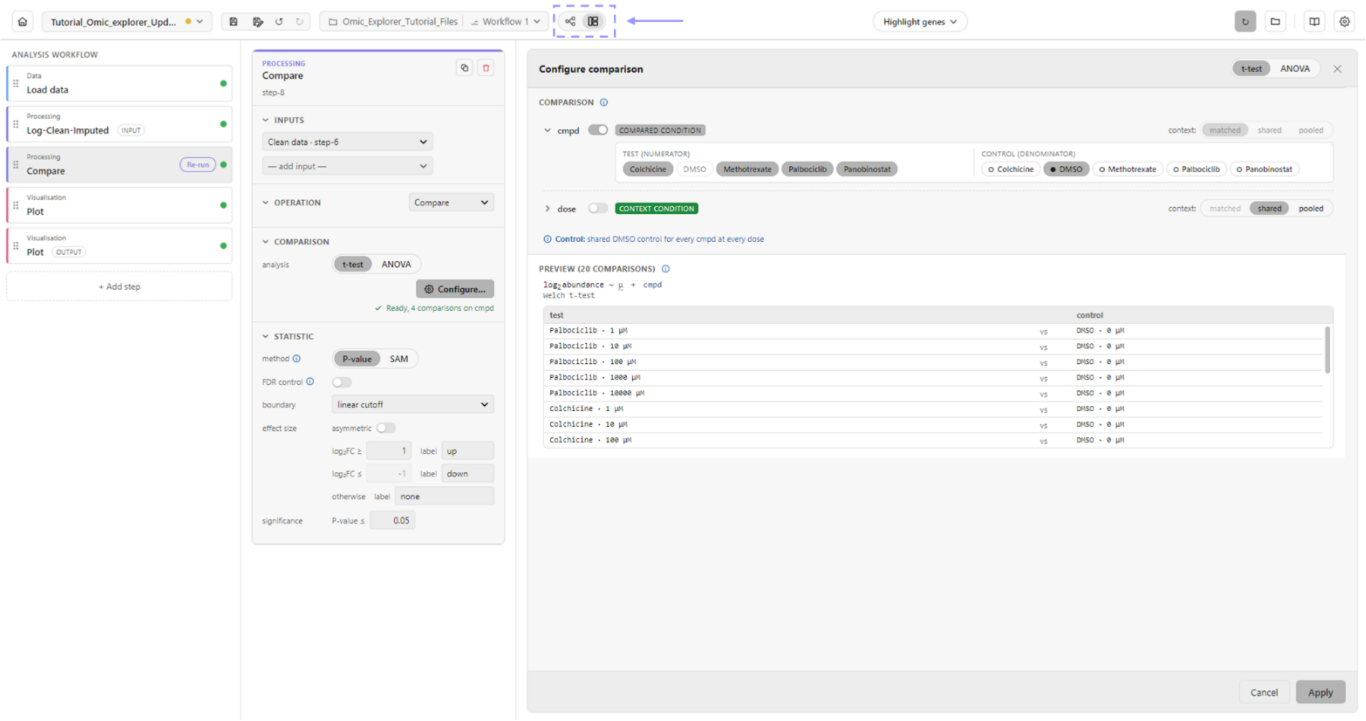

If you’ve followed the tutorial where we built the full node tree for loading data and creating a processing pipeline, building an analogous processing tree in form mode should be very intuitive. There are two important points to mention:

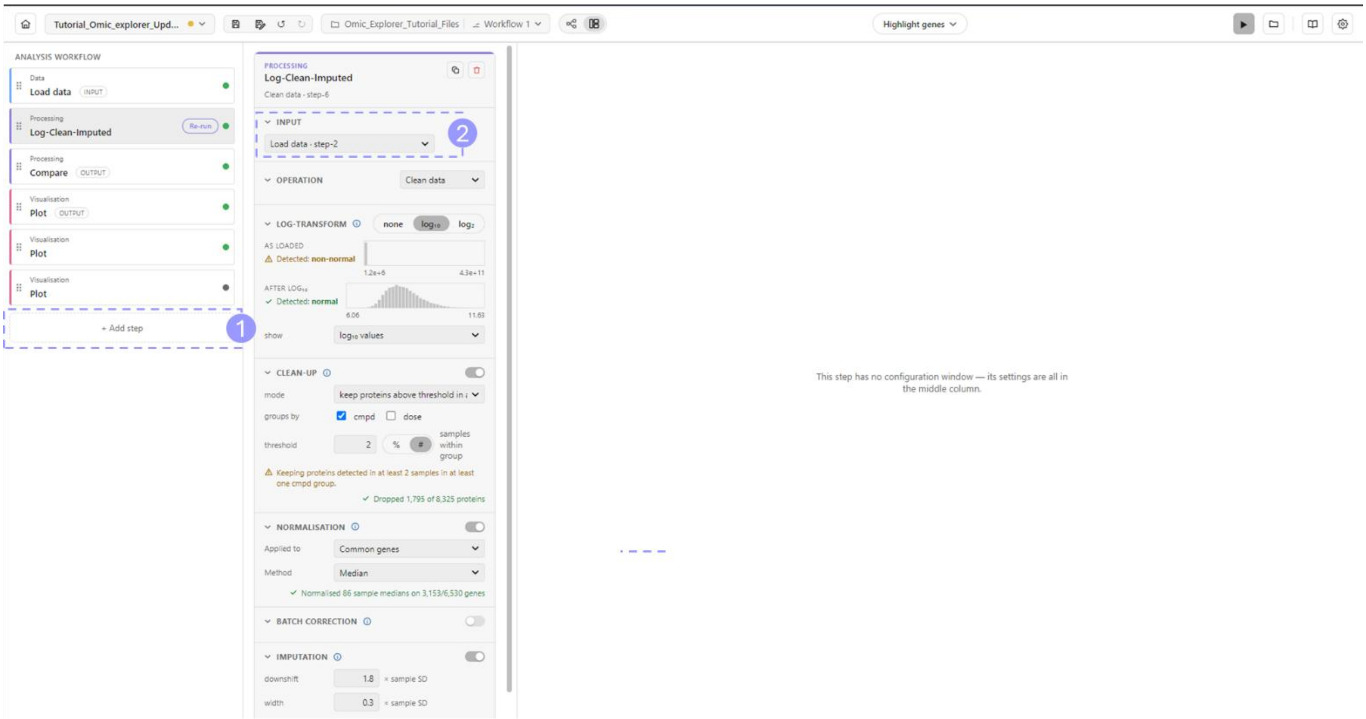



1. New tiles can be added just by clicking the “+ Add step” below the pile of tiles. You will be prompted to choose between the three types of tiles available (Data, Processing and Visualization).

2. In the node tree mode, by dragging new nodes from a previous node, the new node will know the input data comes from the node directly attached to it. In form mode there’s no such direct connection. For this reason, there is an additional input in some nodes where you will select the data input to be used. See below an example. If creating an additional visualization node for our current workflow, we need to define whether we want visualizations related with the Clean Data or with the Comparisons.

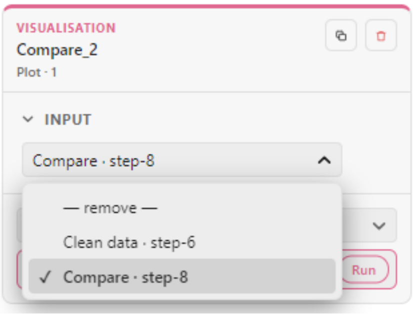

#### 9.2. Node Grouping and Workspace Tidying

When building long and branched node trees, sometimes your workspace may become cluttered and confusing. We included a few “quality-of-life” features to help organize the workspace. Start by selecting your node tree.

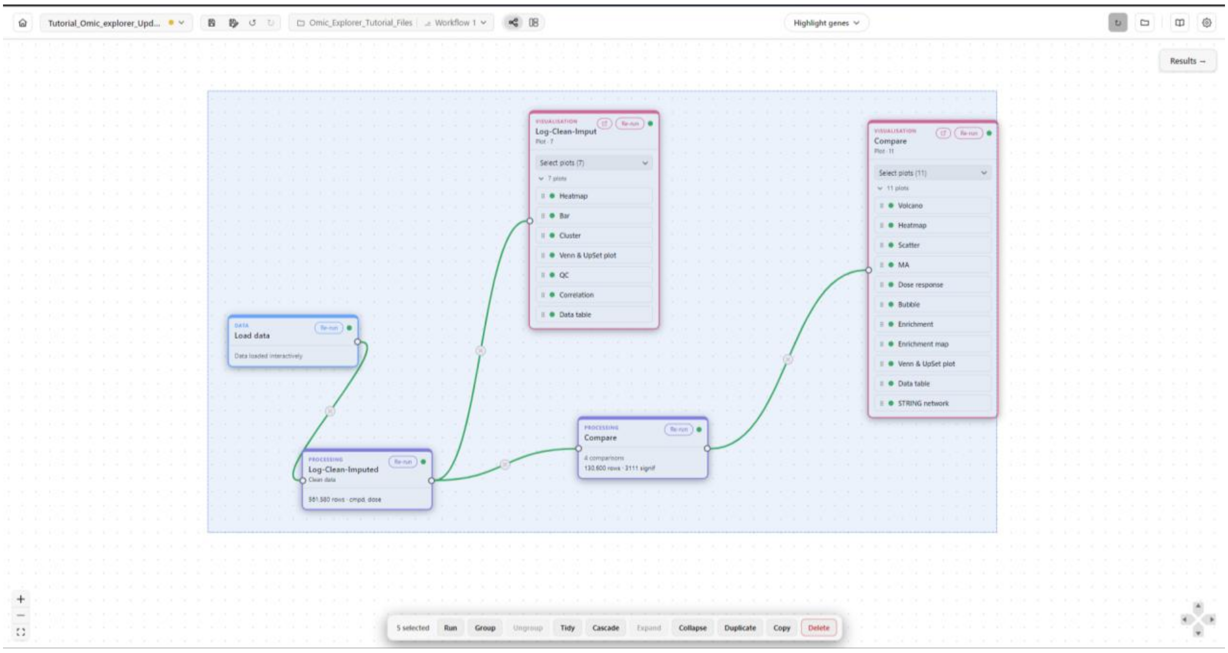


A toolbar will appear at the bottom of the screen, with several options.

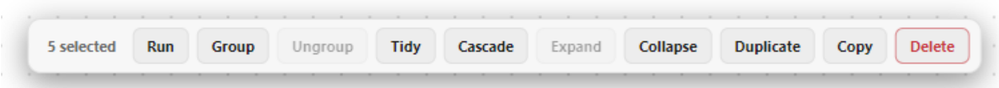


Start by clicking on “Tidy”. The node tree will be automatically organized.

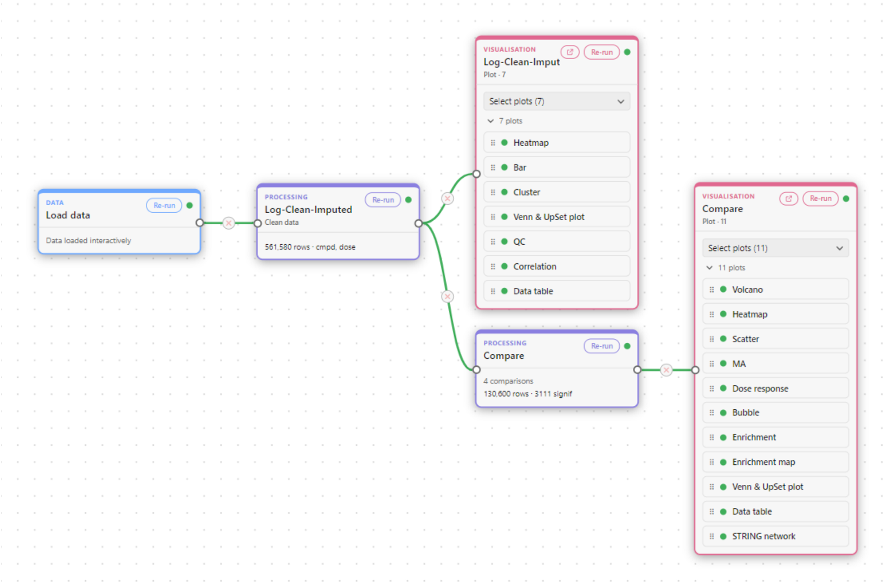


Selecting “cascade” will collapse the node tree into a small space.

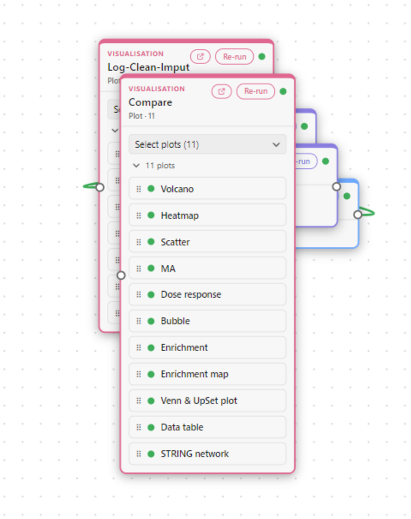


Now let’s look at node grouping. Imagine you would like to run the exact same processing pipeline for a different dataset within this experiment. Instead of rebuilding the same node tree we can make a node group and then duplicate it.

Start by selecting the full node tree and click “Group”. This creates a group of nodes. You can change its name in the top left corner by clicking the name.

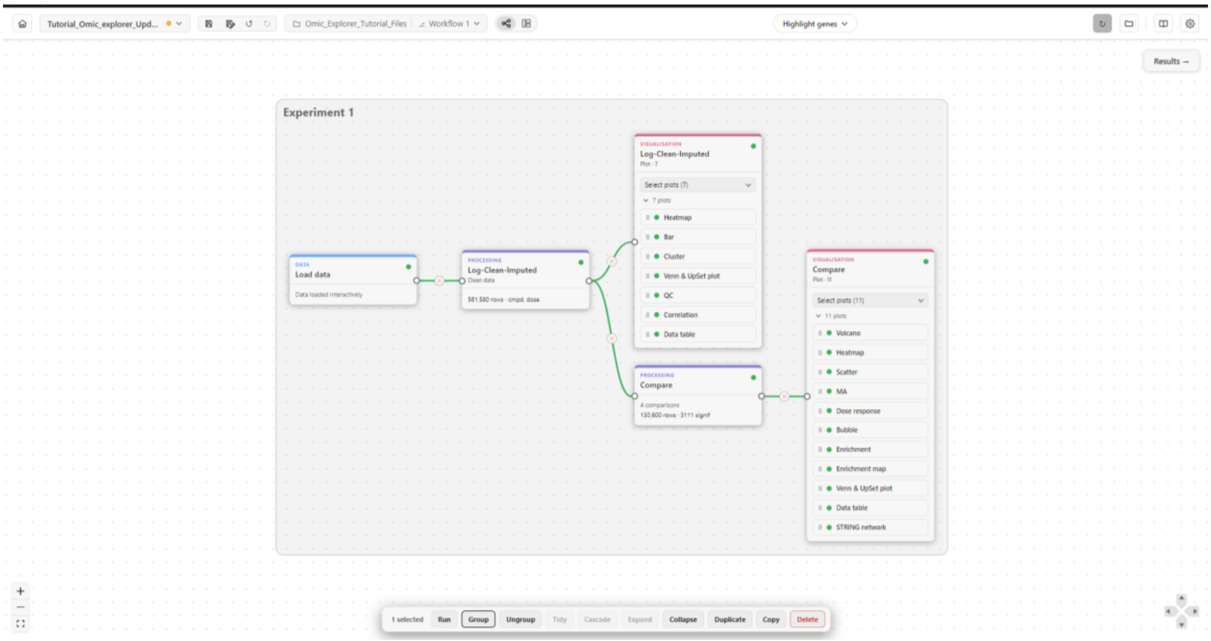


Try moving the grey box, the entire node tree will be moved.
Not click on duplicate (after clicking the node group).

Now click “duplicate”. The entire node group will be duplicated. Rename it accordingly.

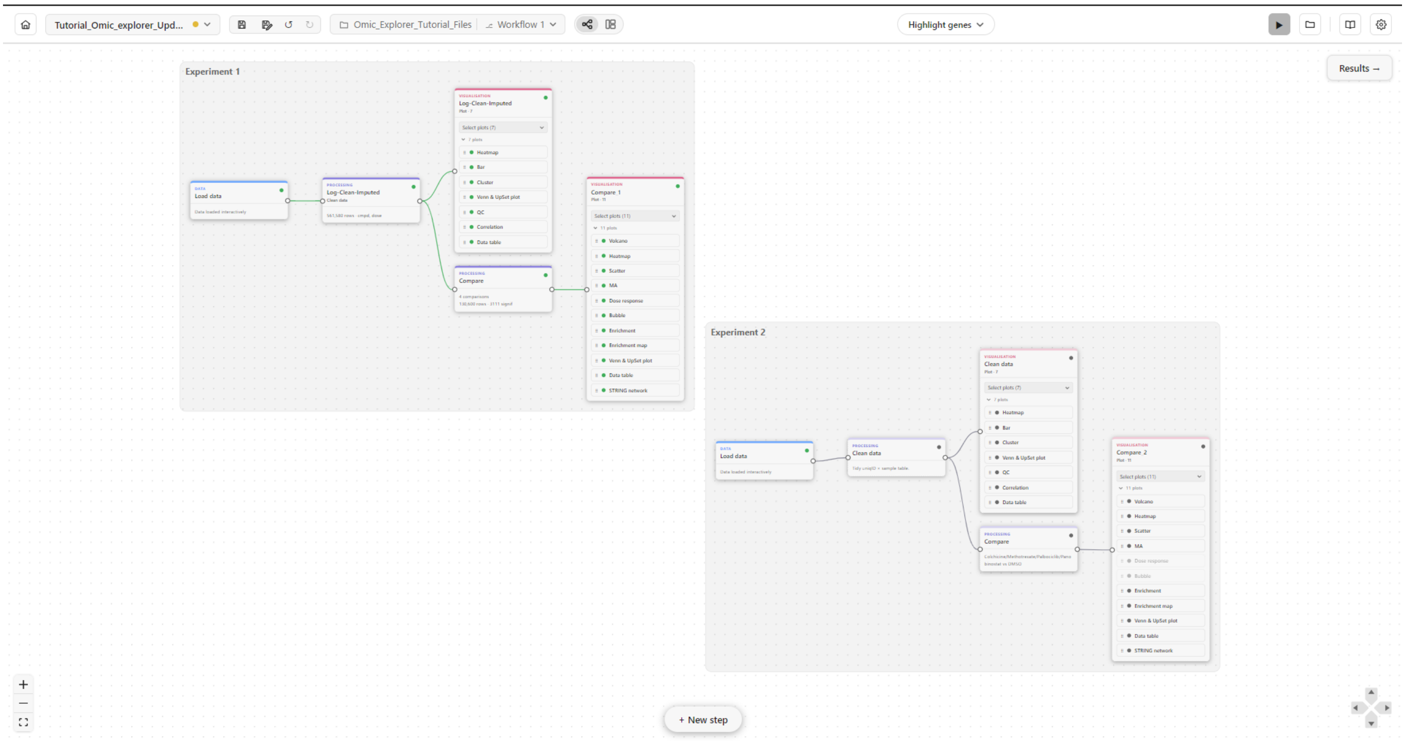

Grouping and duplicating nodes can help loading different datasets within the same experiment, organizing different outputs from the same data, testing different conditions like imputed versus non imputed data, among many other applications.

#### 9.3. Workspace Customization

There are a few customization options to change how ProteomeFlow looks. Click the settings button at the top right corner of the workspace.

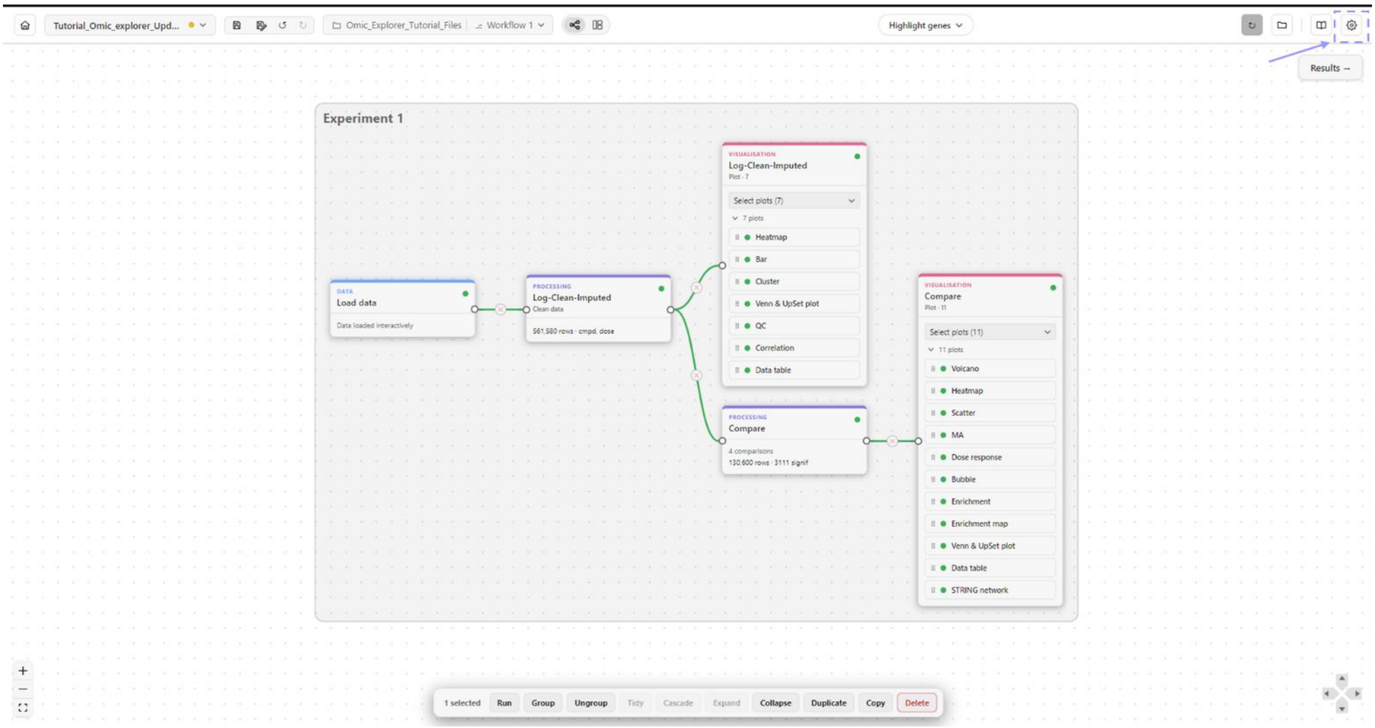


You will the settings window pop-up, which will immediately give you a few customization options, including accent colour and the previously described workflow editor mode.

Also note you can customize the default number of plots per row in the results windows. This may be useful depending on the screen size you’re working with.

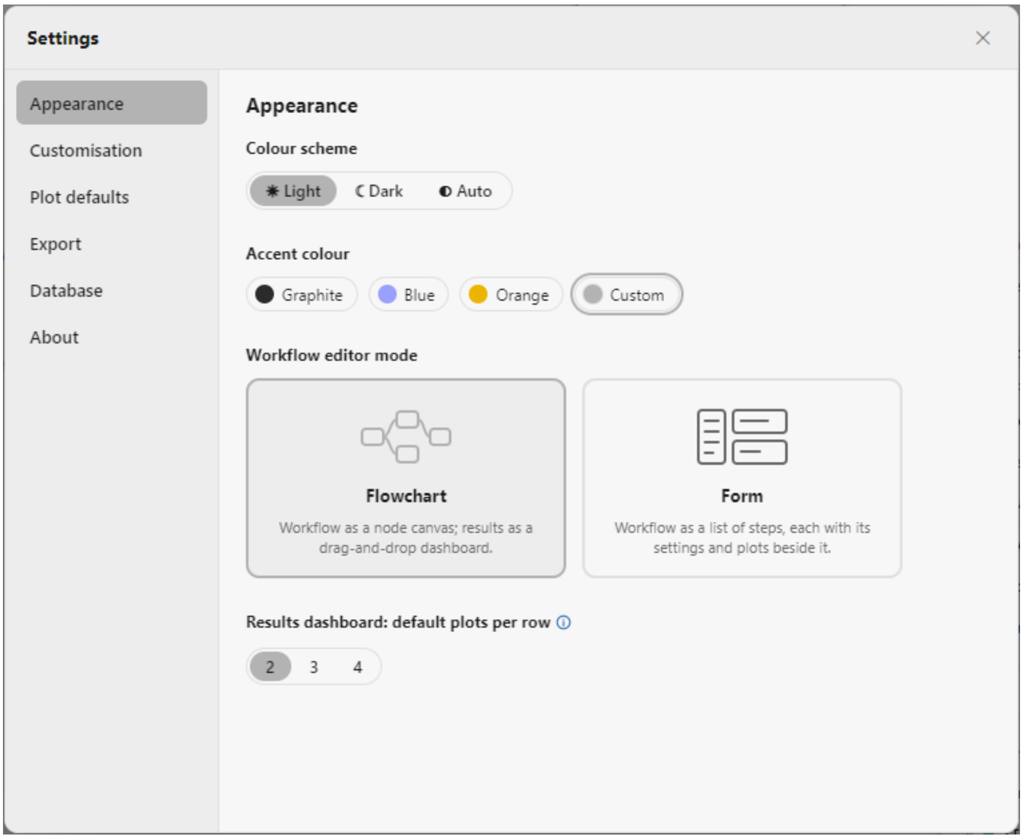


There is also an option to use dark mode or an “Auto” setting, which will follow your system settings.

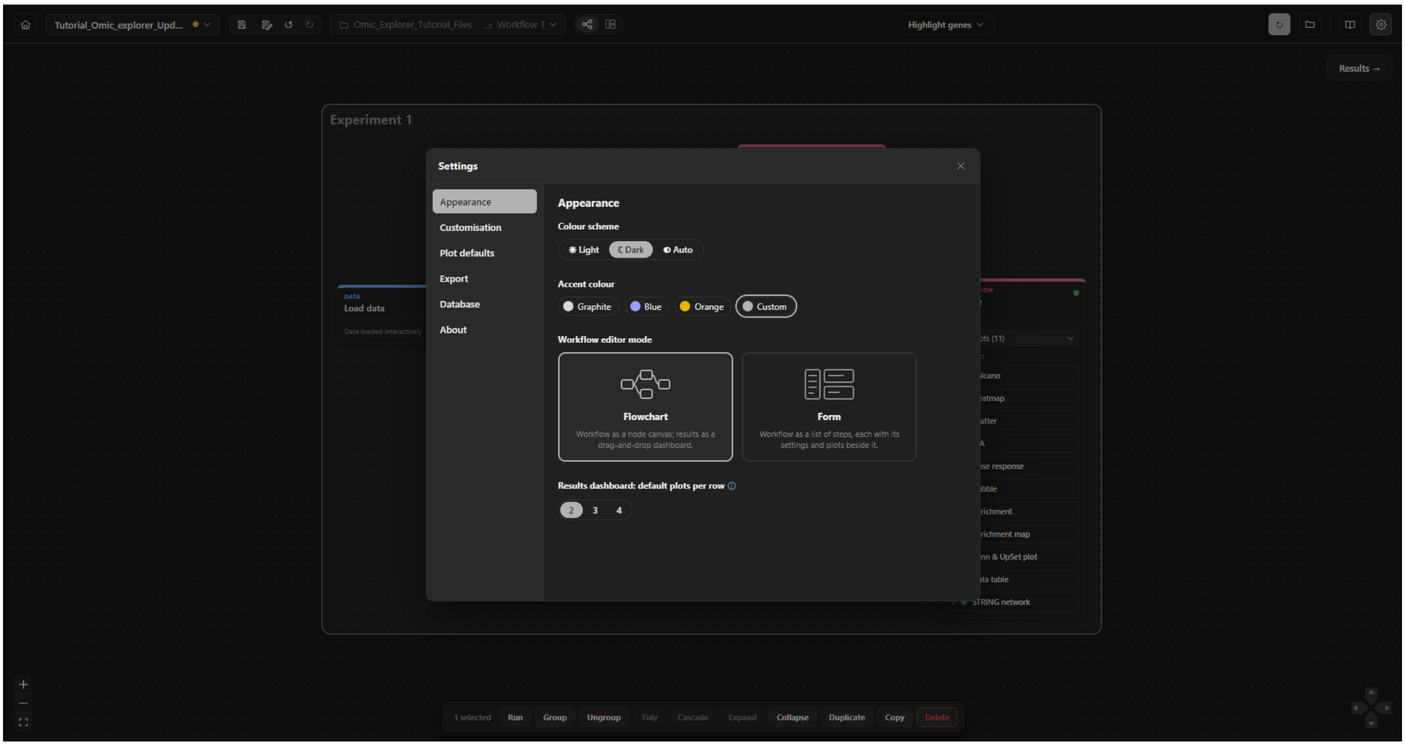

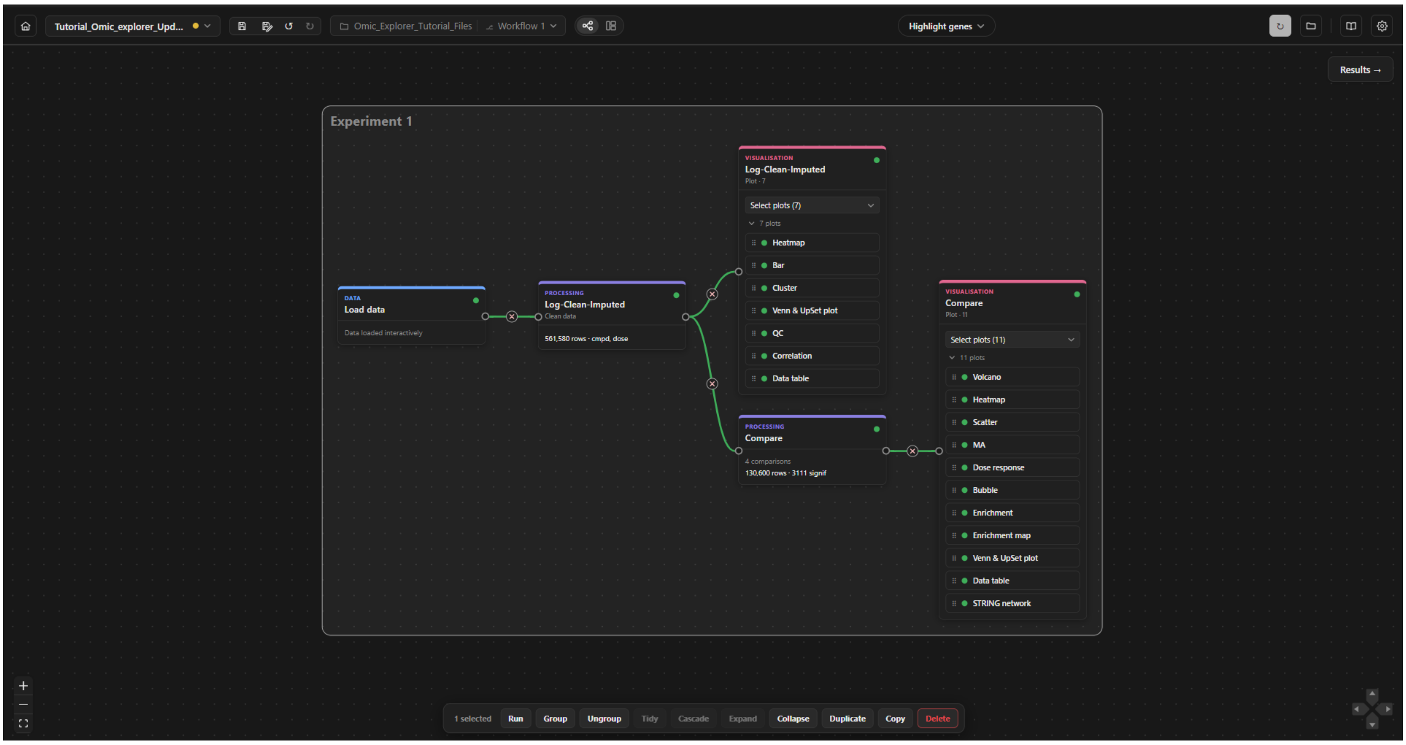



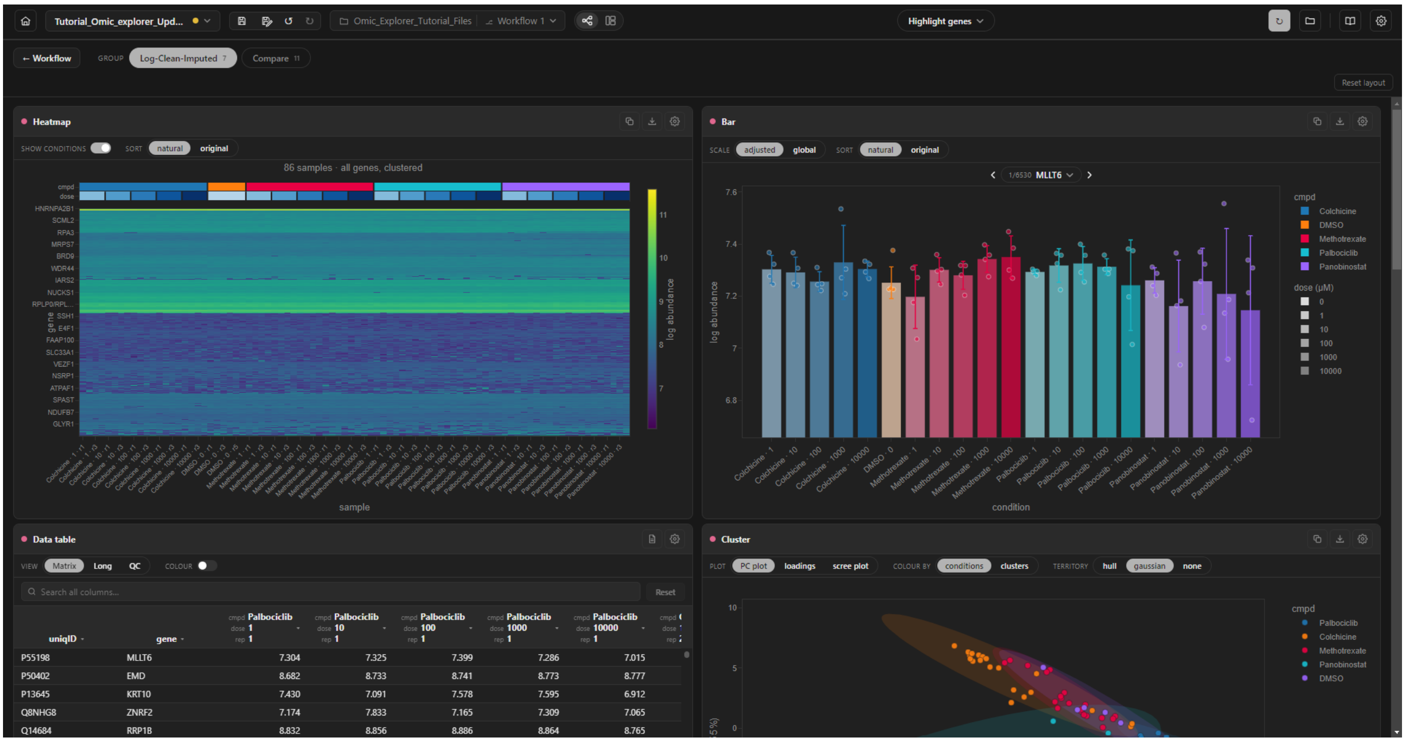



| uniqID | gene | cmpd Palbociclib<br>dose 1<br>rep 1 | cmpd Palbociclib<br>dose 10<br>rep 1 | cmpd Palbociclib<br>dose 100<br>rep 1 | cmpd Palbociclib<br>dose 1000<br>rep 1 | cmpd Palbociclib<br>dose 10000<br>rep 1 | cmpd [illegible]<br>dose [illegible]<br>rep [illegible] |
| --- | --- | --- | --- | --- | --- | --- | --- |
| P55198 | MLLT6 | 7.304 | 7.325 | 7.399 | 7.286 | 7.015 | |
| P50402 | EMD | 8.682 | 8.733 | 8.741 | 8.773 | 8.777 | |
| P13645 | KRT10 | 7.430 | 7.091 | 7.578 | 7.595 | 6.912 | |
| Q8NHG8 | ZNRF2 | 7.174 | 7.833 | 7.165 | 7.309 | 7.065 | |
| Q14684 | RRP1B | 8.832 | 8.856 | 8.886 | 8.864 | 8.765 | |

Importantly, despite the fact that the plots also adopt a dark mode, they will export in the usual white or transparent background.

In addition to dark mode, you can customize the accents of several buttons around the software. See below some of the options.

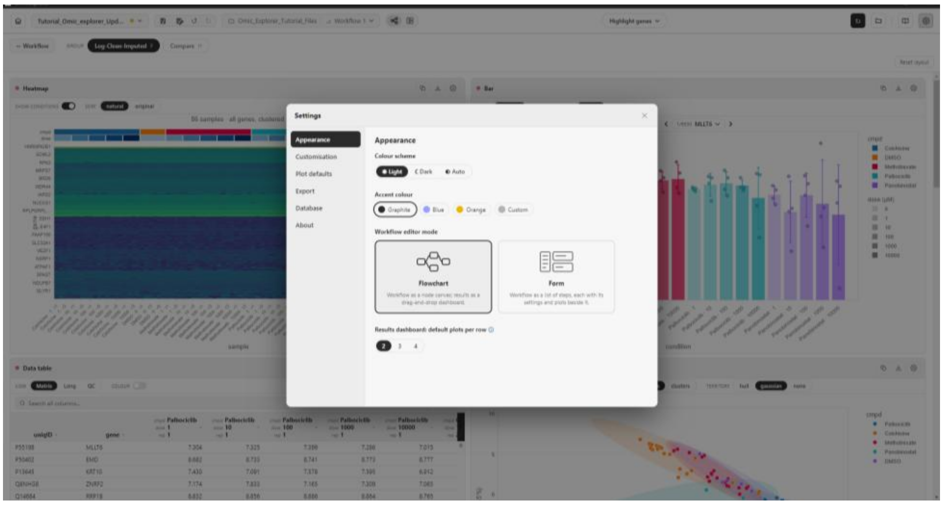


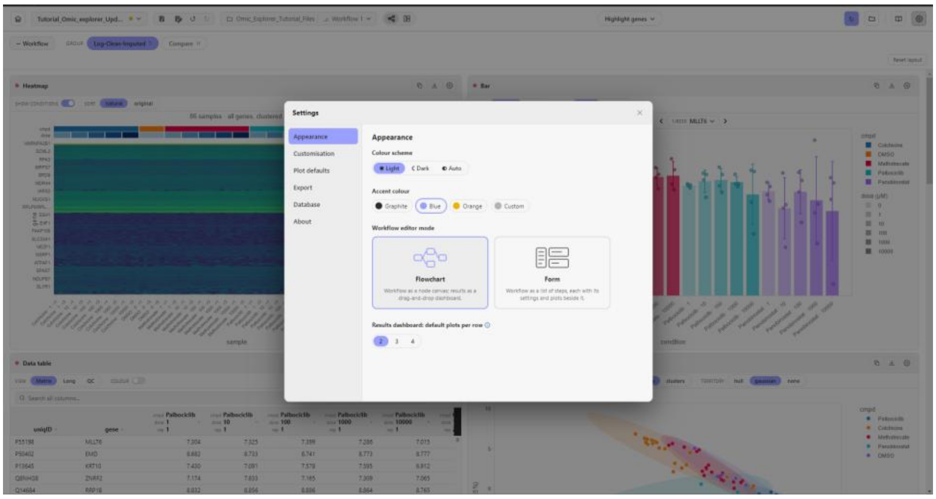


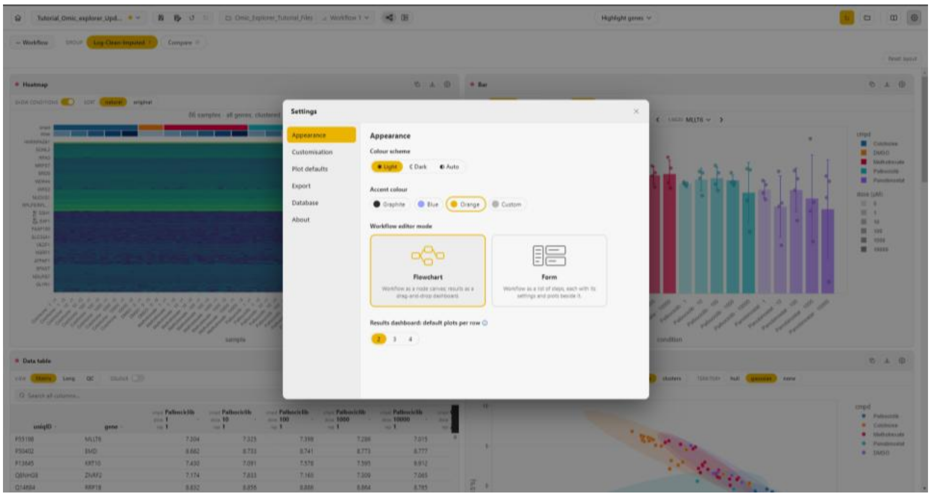

#### 9.4. Defining default customization for new plots

Default volcano plots usually are created with greyed out dots for non-significant proteins, red dots for significantly enriched proteins and blue dots for significantly decreased proteins. If you have a preferred colour scheme that is different from this one you can define this in the settings, and the software will use that as a default in future plots.

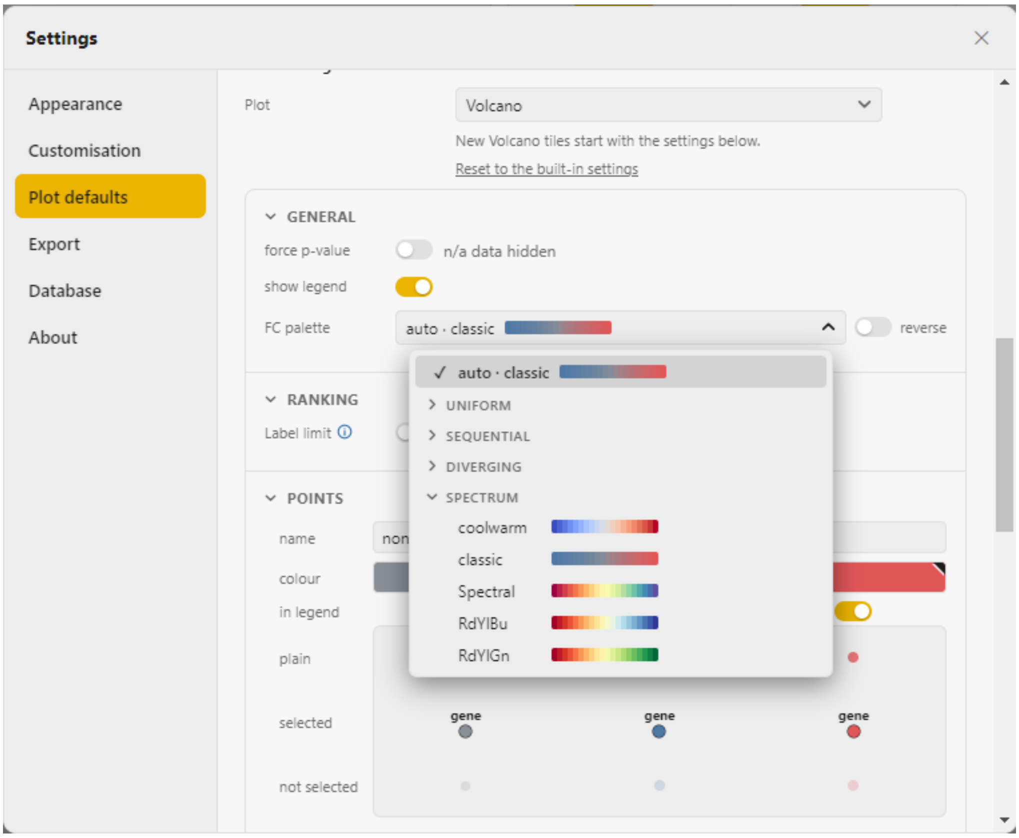



See an example below. Note that besides the colours, you can customize a lot of additional options for the different plots, which you can select from the dropdown menu at the beginning of the settings – plots window. Note that this will only apply for new plots and won’t retroactively change the plots already made (unless reprocessed).

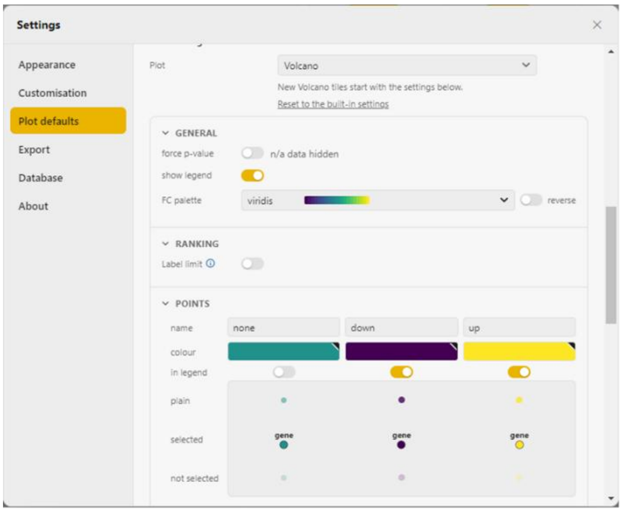


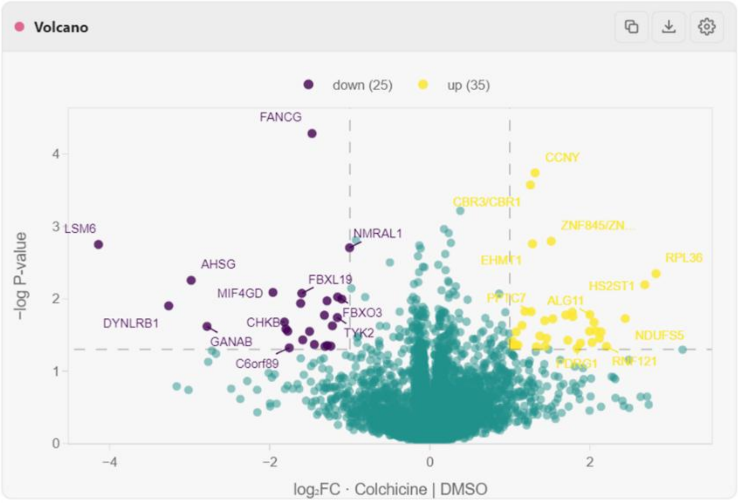


#### 9.5. User Guide

In addition to this long-form tutorial, there is a short user guide that can be consulted directly from the ProteomeFlow GUI. You will find a shortcut to it on the top right corner of the workspace.

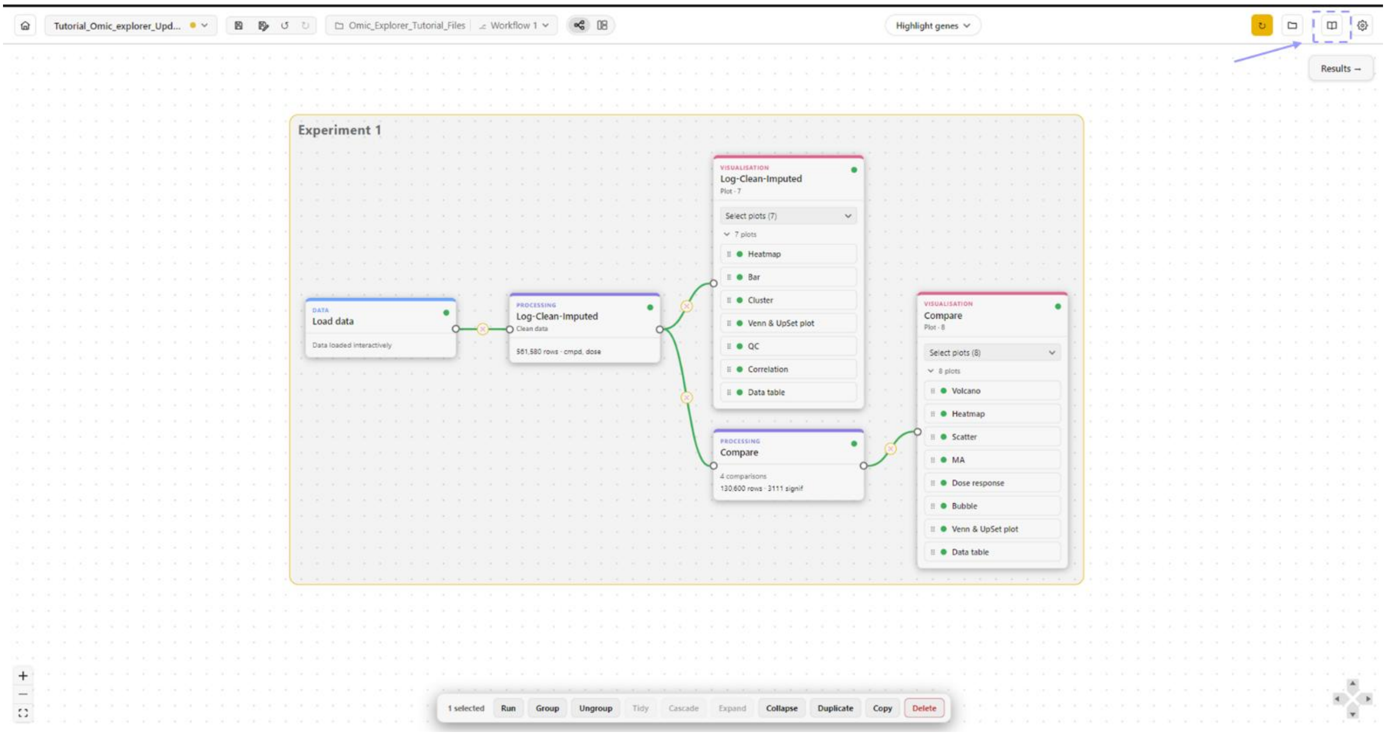

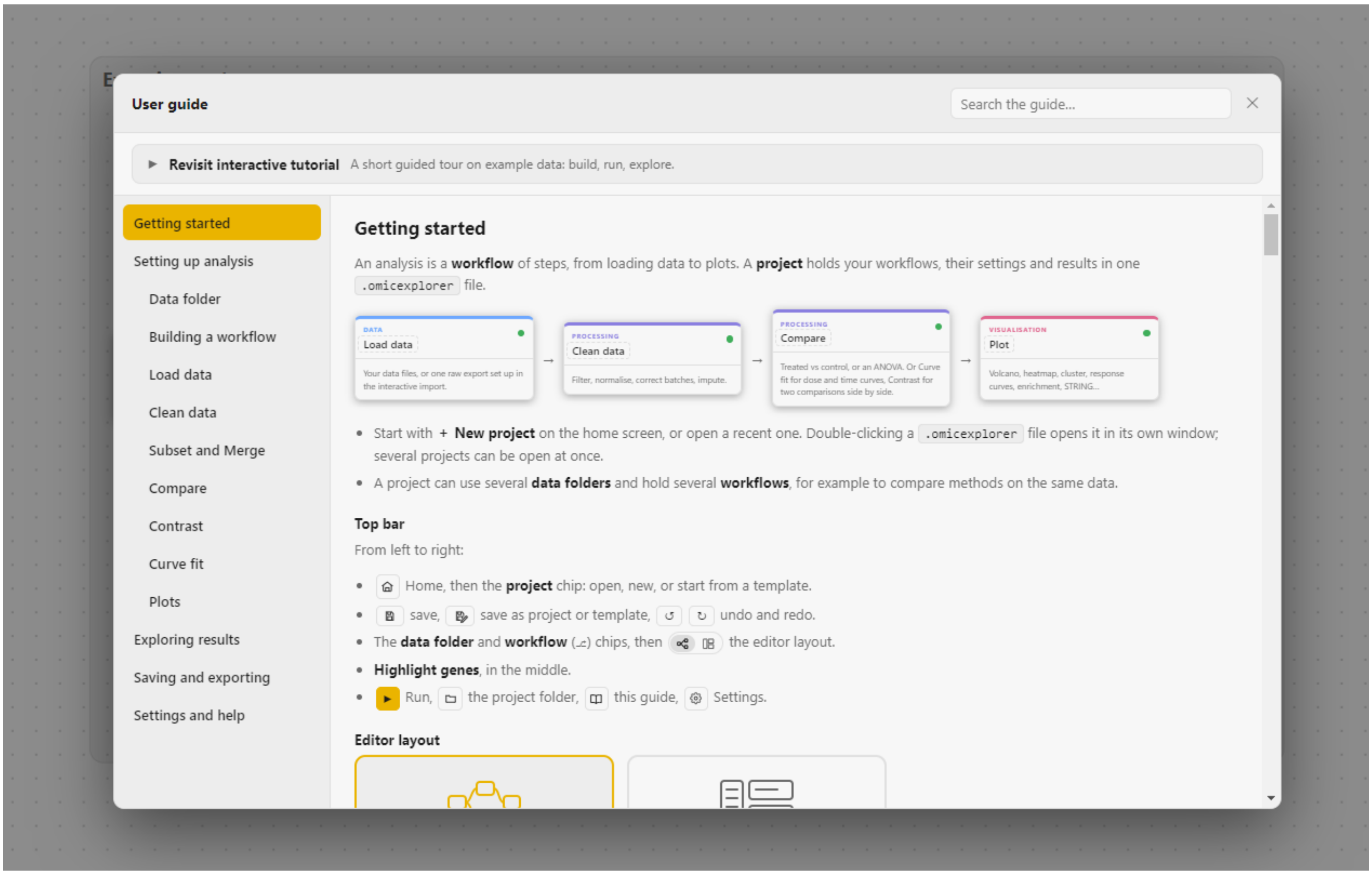


User guide
Search the guide...
▶ Revisit interactive tutorial A short guided tour on example data: build, run, explore.
Getting started
Setting up analysis
Data folder
Building a workflow
Load data
Clean data
Subset and Merge
Compare
Contrast
Curve fit
Plots
Exploring results
Saving and exporting
Settings and help
Getting started
An analysis is a **workflow** of steps, from loading data to plots. A **project** holds your workflows, their settings and results in one .omicexplorer file.
DATA
Load data
Your data files, or one raw export set up in the interactive import.
→
PROCESSING
Clean data
Filter, normalise, correct batches, impute.
→
PROCESSING
Compare
Treated vs control, or an ANOVA. Or Curve fit for dose and time curves, Contrast for two comparisons side by side.
→
VISUALISATION
Plot
Volcano, heatmap, cluster, response curves, enrichment, STRING...
• Start with **+ New project** on the home screen, or open a recent one. Double-clicking a .omicexplorer file opens it in its own window; several projects can be open at once.
• A project can use several **data folders** and hold several **workflows**, for example to compare methods on the same data.
Top bar
From left to right:
• Home, then the **project** chip: open, new, or start from a template.
• save, save as project or template, ↺ ↻ undo and redo.
• The **data folder** and **workflow** chips, then the editor layout.
• **Highlight genes**, in the middle.
• ▶ Run, the project folder, this guide, Settings.
Editor layout

#### 9.6. Interactive Tutorial

In addition to the present tutorial and the in-software user guide, there is a “quick start” interactive tutorial that will guide you through basic steps of using ProteomeFlow.

Open the user guide and click the option on top of the window (note your software may show a different message if it’s your first time using it).

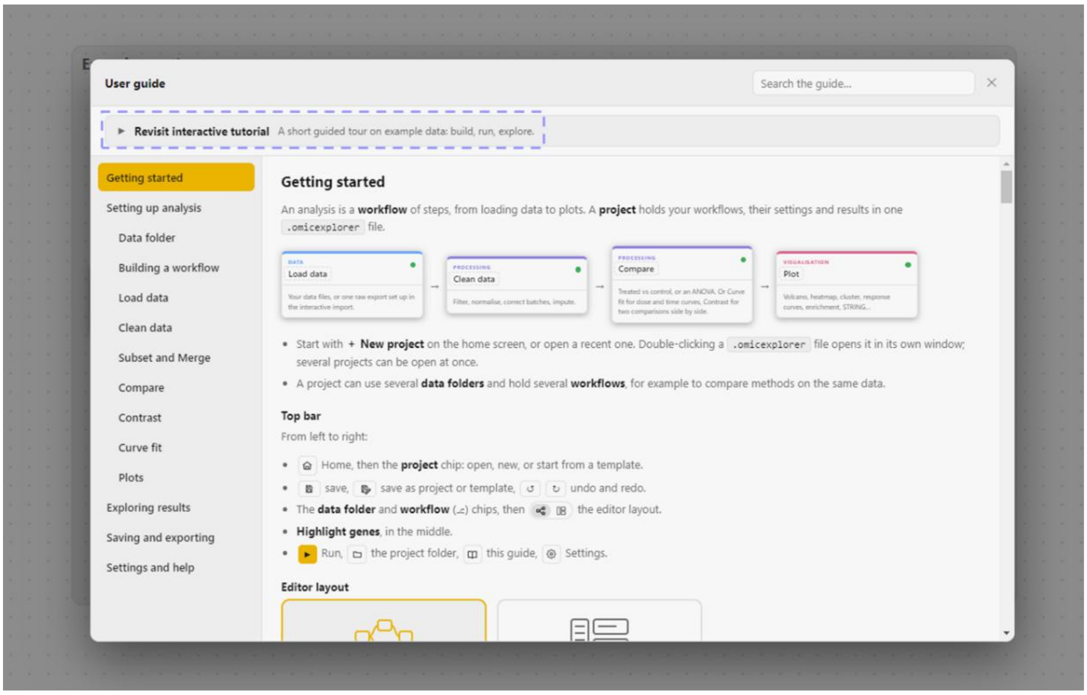

### 9.7. Export Settings

Like visualization settings, you can customize how your plots are exported from ProteomeFlow. There are separate options for cases where you are copying directly into slides and documents or when downloading the plots. You can also control image quality and the formats of data tables being exported.

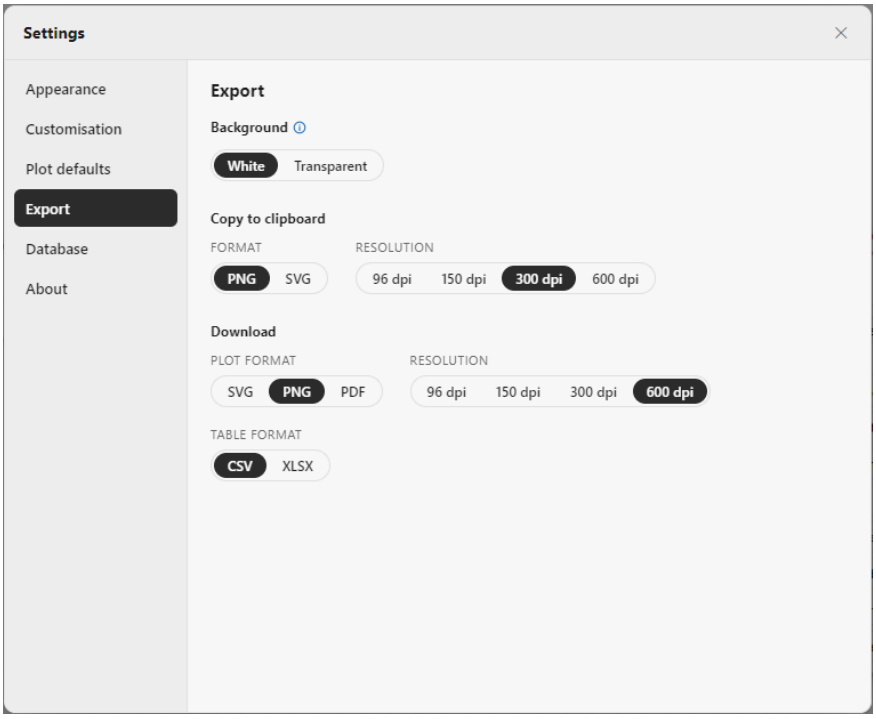

### 9.8. Keeping up with the latest version of ProteomeFlow

In the settings window, the last option, “About”, gives you information on the current version of the software, how to cite us if you use it in a publication and direct links to the ProteomeFlow Website and Github.

When a new version of ProteomeFlow comes out, there will be an indicator in the About section prompting you to update the software and giving you a direct link to do so. You will need to restart the software to start using the updated version. All previous sessions should be compatible with updates to the software.

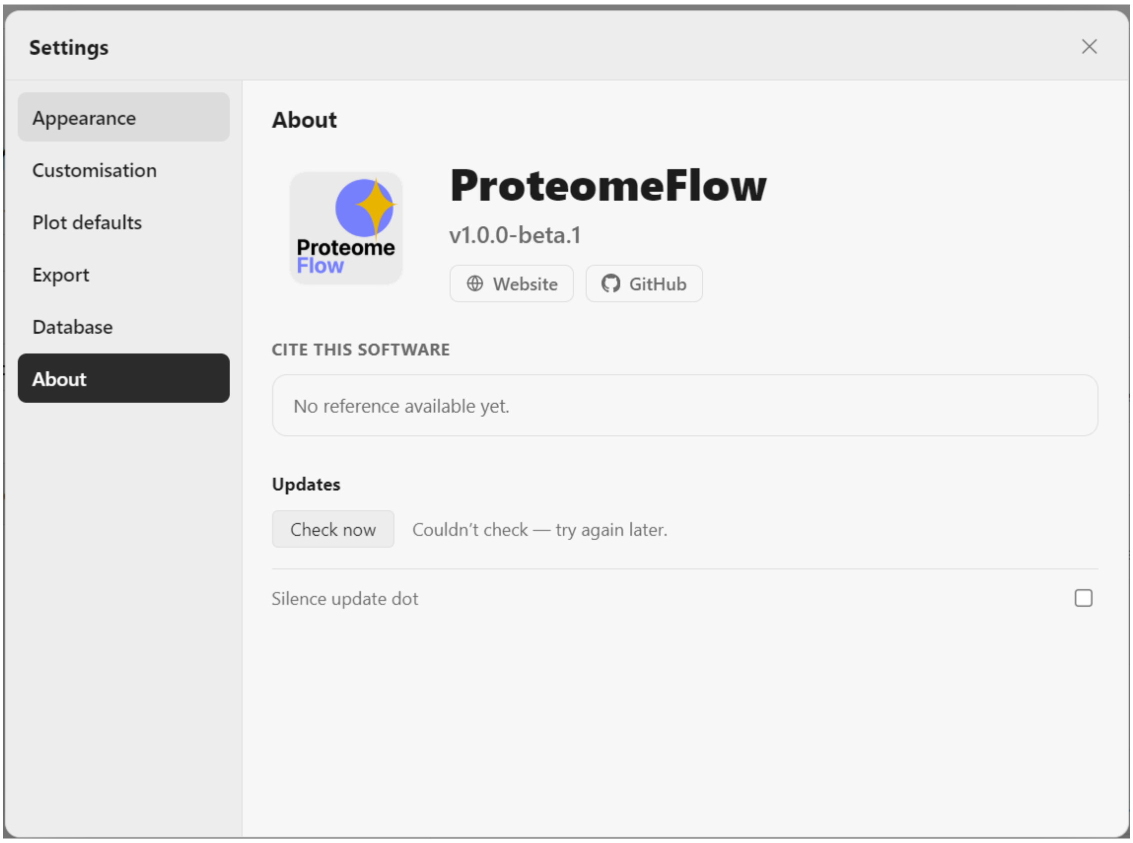
